# SpaceMarkers 2: Tissue based cell-cell communication inference from spatial transcriptomic data

**DOI:** 10.64898/2026.12.01.766586

**Authors:** Orian Stapleton, Dmitrijs Lvovs, Meredith Wetzel, Alexander Favorov, Demystifying Pancreatic Cancer Therapies TeamLab, Data Science TeamLab, Michael Ochs, Laura D Wood, Luciane T Kagohara, Elana J Fertig, Atul Deshpande

**Affiliations:** Department of Biomedical Engineering, Johns Hopkins University, Baltimore, MD; Department of Oncology, Johns Hopkins University School of Medicine, Baltimore, MD; Institute for Genome Sciences, University of Maryland School of Medicine, Baltimore, MD; Greenebaum Comprehensive Cancer Center, University of Maryland School of Medicine, Baltimore, MD; Department of Pathology, Johns Hopkins University, Baltimore, MD; Sidney Kimmel Comprehensive Cancer Center, Johns Hopkins University, Baltimore, MD; Department of Electrical & Computer Engineering, Johns Hopkins University, Baltimore, MD; Data Science & AI Institute, Johns Hopkins University, Baltimore, MD

## Abstract

Spatially resolved transcriptomics (ST) enables measurement of gene expression within native tissue context, creating opportunities to infer cell-cell communication. However, most communication methods were developed for dissociated singl boundaries from non-interacting regions. In SpaceMarkers 2.0, we streamline this pipeline through the SpaceMarkersExperiment object, a new S4 class that modifies the Bioconductor SpatialExperiment architecture to execute SpaceMarkers functions, store and access results. In addition, we define the original transcriptome-wide interaction-region versus non-interaction-region differential analysis as undirected mode, designed for lower-resolution spot-based platforms such as Visium. For near-single-cell platforms, such as VisiumHD, SpaceMarkers 2.0 introduces directed mode, which assigns source and target roles to cell-type pairs by evaluating how gene expression in one cell type changes with proximity and presence of another. Directed mode can also incorporate ligand/receptor (LR) databases to identify signaling mechanisms. A multi-sample module enables comparison of interaction programs across conditions, such as tumor versus normal adjacent tissue. We demonstrate the capabilities of SpaceMarkers 2.0 using data from pancreatic ductal adenocarcinoma and colorectal cancer. The undirected workflow on a single Visium sample completed in ∼12.4 minutes, and the directed LR workflow on a VisiumHD took ∼7.4 minutes on a MacOS M3 laptop. Compared to other methods, SpaceMarkers explicitly delineates interaction boundaries, and interaction-specific gene programs, elucidating cellular communication within tissue context across ST platforms.

## INTRODUCTION

Spatial transcriptomics (ST) measures gene expression while retaining tissue architecture, enabling analyses that connect molecular states with cellular organization^1^. A major opportunity with newer advances in ST is to move beyond describing which populations are near one another and determine whether their proximity is associated with localized changes in gene expression that may reflect cell-cell communication. Many existing cell–cell communication methods infer interactions by combining predefined ligand–receptor (LR) relationships with expression across cell populations^2–4^ whereas spatially aware methods often incorporate spatial LR co-expression^5^, distance or proximity constraints^6^. However, these methods do not directly test whether gene expression is specifically altered at the spatial interface between cellular populations. SpaceMarkers v1.0 addressed this gap by defining regions of cellular overlap and identifying transcriptome-wide gene programs enriched at these interaction boundaries relative to non-interacting regions from Visium data^7^. However, this version of SpaceMarkers does not assign interacting region associated gene expression changes to specific sender and receiver cell type populations.

Advances in ST have changed the data- subcellular ≤ 2µm bins or higher resolution imaging technologies from multi-cellular ≥ 55µm spots. Whereas previous spatial cell-cell interactions were limited to inferring changes in co-localized regions, these new technologies now provide the potential to distinguish the changes in specific cell populations that are receiving a signal. As these technologies are becoming more mainstay for profiling of large cohorts, further extensions are also needed to go beyond inferring cell to cell communication to also distinguishing whether relations between cells are reproducible across samples or specific biological conditions. Together, these advances expand the scope of cell-to-cell communication from identifying boundary-associated gene programs in lower cellular resolution tissues to resolving the direction, mechanism, and condition specificity of cellular interactions across spatial datasets. Several methods have been developed to infer molecular interactions in transcriptomic data^2–4,8–10^, but many were developed primarily for scRNA-seq and applied to single-cell or near-single-cell resolution spatial data. These methods all rely on *a priori* annotations of LR pairs and do not explicitly model spatial architecture from ST data to refine these estimates based on explicit cell or signal co-localization. A second class of methods incorporates spatial context directly including COMMOT^11^, SPIDER^12^, Giotto^6^, SpatialDM^5^, and CytoSignal^13^. These methods variously leverage spatial proximity, LR co-expression, spatial autocorrelation or optimal transport to infer potential cellular interactions.

SpaceMarkers differs from these approaches by treating tissue regions where spatially varying cellular features colocalize as the primary unit of inference. SpaceMarkers v1.0 was developed for standard Visium data. In SpaceMarkers v1.0 we define cell-type abundances, cell-state weights or other latent molecular features across spatial coordinates as spatial patterns. Locations where a spatial pattern is enriched above background are defined as hotspots, and interaction regions/boundaries are defined by the overlap of hotspots from two distinct spatial patterns. SpaceMarkers v1.0 defined transcriptome wide genes and pathways enriched within interaction regions relative to regions containing either pattern alone. In SpaceMarkers v2.0, this original workflow is formalized as undirected mode because it identifies molecular changes associated with spatial colocalization without assigning those changes being attributed to a specific source (sender of a molecular signal) or target cell type population (recipient of said signal).

The mixed-cell composition of standard Visium spots limits the ability to attribute boundary-associated expression changes to a particular cell population or infer the direction of an interaction. To leverage the higher cellular resolution of VisiumHD, SpaceMarkers v2.0 introduces directed mode, in which two spatial patterns are assigned ordered source and target roles. The influence region of a source is defined as the surrounding spatial neighborhood over which it may affect nearby cells, and target hotspots located inside this region are compared with target hotspots outside it. Directed mode thereby identifies gene-expression changes associated with a specific source-target relationship and integrates LR annotations to prioritize candidate signaling mechanisms (Fig. 1). Together undirected and directed mode enable discovery of boundary-associated molecular programs and subsequent resolution of which populations may be signaling or responding at those boundaries.

**Fig. 1:**
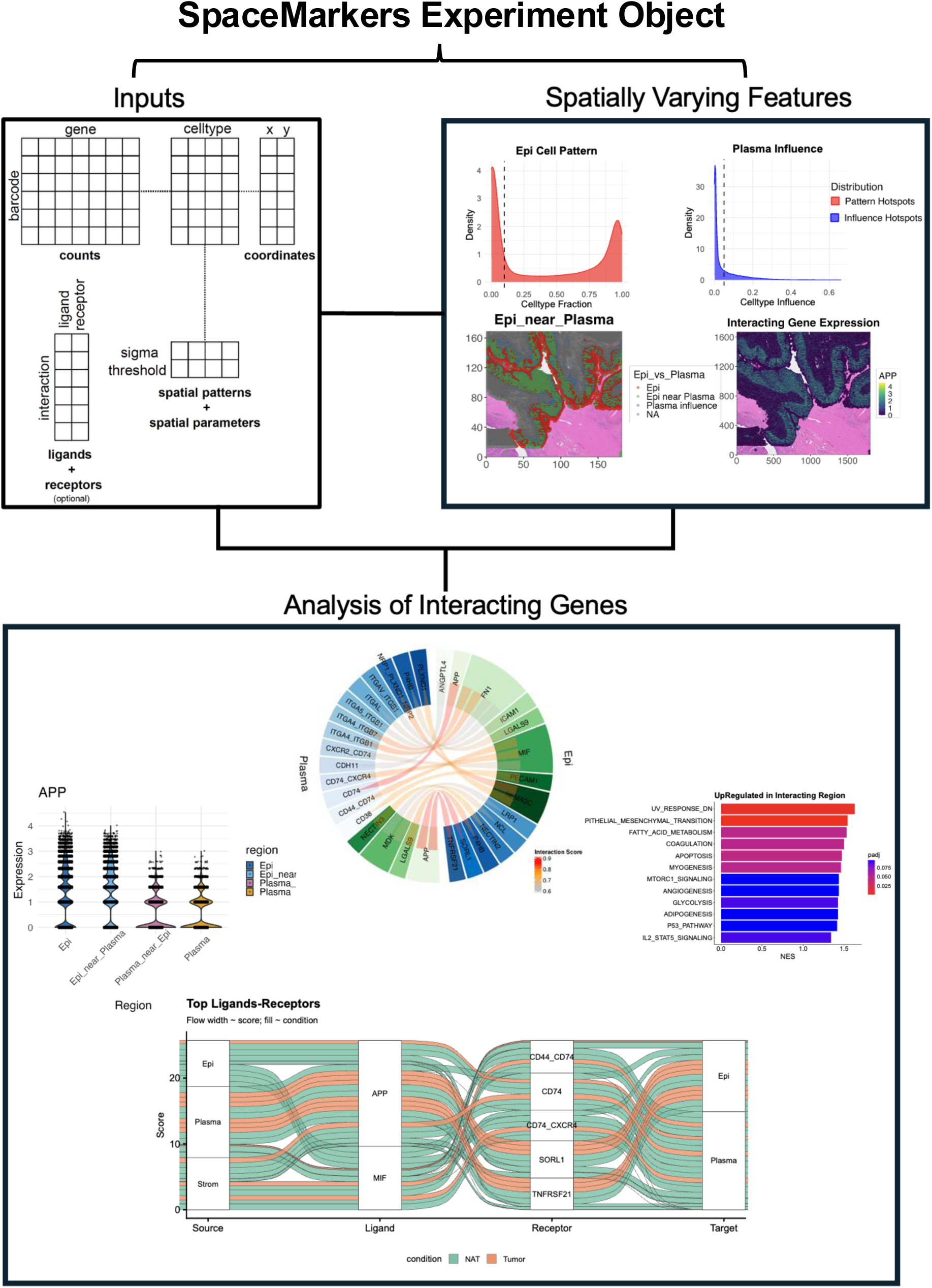
Overview of SpaceMarkers 2.0 Main Framework. *Top left –* Required inputs for SpaceMarkers including 1) a counts matrix of cell/spots by genes. Optionally genes can be restricted to ligands & receptors. 2) A data frame of spatial patterns, e.g. Cell type fractions or latent features. 3) Spatial parameters for each spatial pattern representing kernel width for smoothing and threshold for hotspot classification. 4) Spatial coordinates representing the location of each cell/spot typically scaled to the image resolution. *Top right – top*: Pattern weights and smoothed influences along with thresholds used to classify the respective hotspots. Bottom left: Pattern and influence hotspots overlayed onto the H&E image. *Bottom right:* Gene expression at the boundary where the cell types interact. *Bottom*: Example visualizations post SpaceMarkers analysis including cell-cell interaction assessment with both circos and alluvial plots. Violin plot of gene expression assessment at various cell-cell interfaces and GSEA bar plot of genes enriched at the boundaries of interaction between cell types.

In this protocol, we present six procedures for applying SpaceMarkers 2.0 to 10x Genomics Visium and VisiumHD data (Fig 2). Procedure 0 constructs the SpaceMarkersExperiment (SME) object from a 10x Space Ranger directory or an existing Seurat^14,15^, AnnData^16^ or SpatialExperiment^17^. Procedure 1 demonstrates undirected analysis of a single pancreatic ductal adenocarcinoma (PDAC) Visium sample^18^ to identify genes and pathways enriched where spatial hotspots overlap (Fig. 3). Procedure 2 applies directed analysis to 16µm bins in a VisiumHD PDAC sample^18^, evaluating source-target neighborhoods and integrating LR annotations to generate directional gene and interaction scores (Fig. 4). Procedure 3 complements Procedure 2 by applying the same directed framework to the segmented, single-cell resolved VisiumHD PDAC sample from Procedure 2 (Supplementary Figure 1). Here the cell type labels are treated as pattern hotspots, and a Gaussian kernel is used to smooth the pattern weights to define the cellular neighborhoods of the cell types, i.e., their influence (Supplementary Fig. 1.c). Procedure 4 demonstrates automated implementations of undirected and directed SpaceMarkers with Nextflow^19^. This containerized implementation also enables SpaceMarkers to operate within broader ST pipelines such as STAPLE^20^ which utilizes Squidpy^21^. Finally, Procedure 5 introduces a multi-sample framework applied to colorectal cancer (CRC) tumors and normal adjacent tissue (NAT) VisiumHD samples from various patients^22,23^. Here we use sample and condition level summaries to identify specific condition and patient enriched cellular and molecular interactions (Fig. 5). The procedures take advantage of an R/Bioconductor workflow centered on the SpaceMarkersExperiment (SME) data structure - a SpaceMarkers object extended from and compatible with SpatialExperiment^17^. This was developed to conveniently access and store the undirected as well as directed workflows. Like SpatialExperiment this object stores gene expression, spatial coordinates and cell/spot metadata. For SpaceMarkers specifically, the SME stores spatial patterns, hotspots, overlap metrics, spatial parameters, as well as gene/LR statistics and rankings at interaction boundaries (Fig.1).

**Fig. 2:**
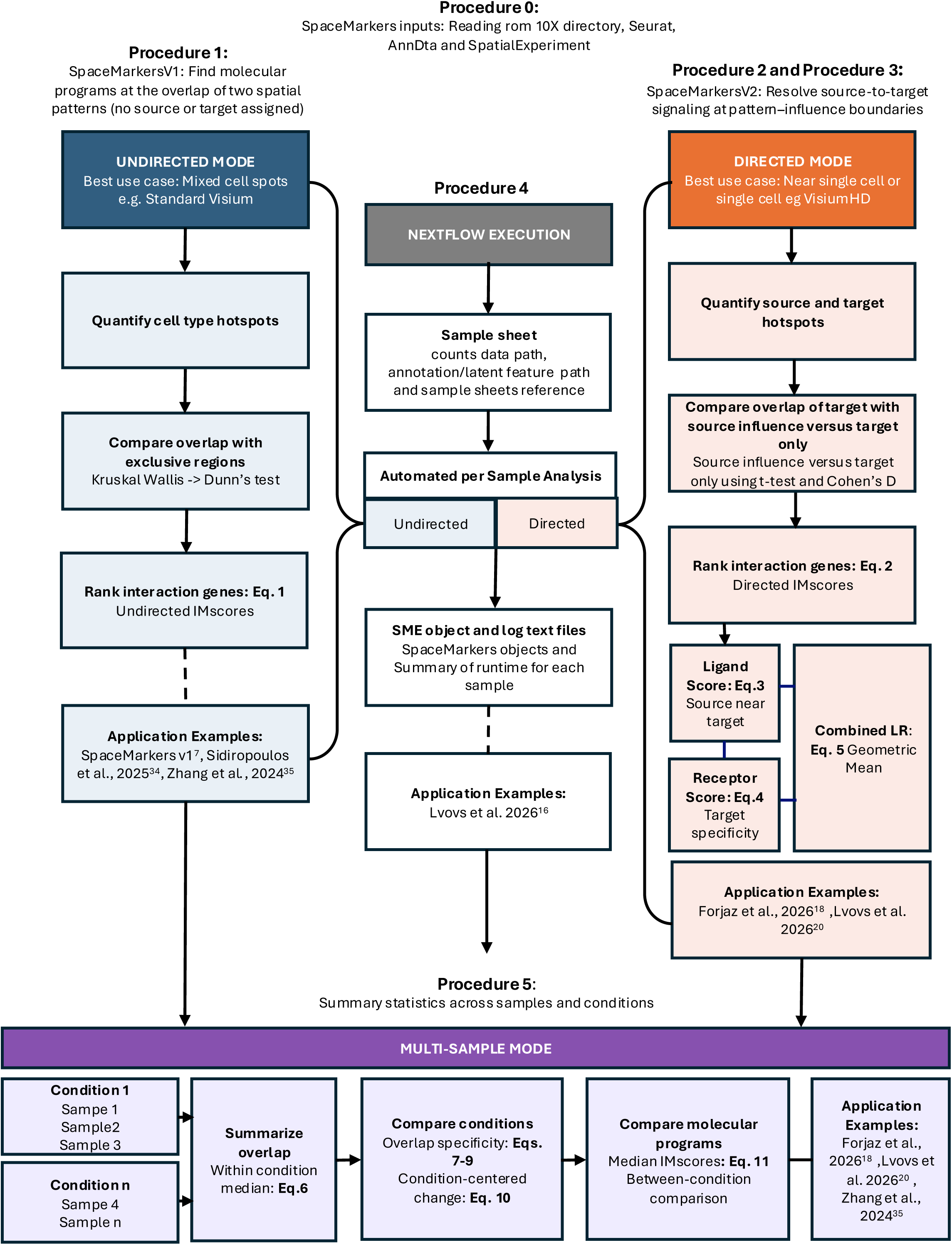
Overview of SpaceMarkers 2.0 Procedures, Modes and Applications. *Procedure 0*: SpaceMarkers’ Inputs. *Procedure 1*: Undirected SpaceMarkers. *Procedure 2/3*: Directed SpaceMarkers at bin/single-cell resolution. *Procedure 4:* Overview of how SpaceMarkers can be setup with Nextflow. *Procedure 5*: Overview of how to use outputs of Procedures’ 1 and 2 in a multi-sample framework.

**Fig. 3:**
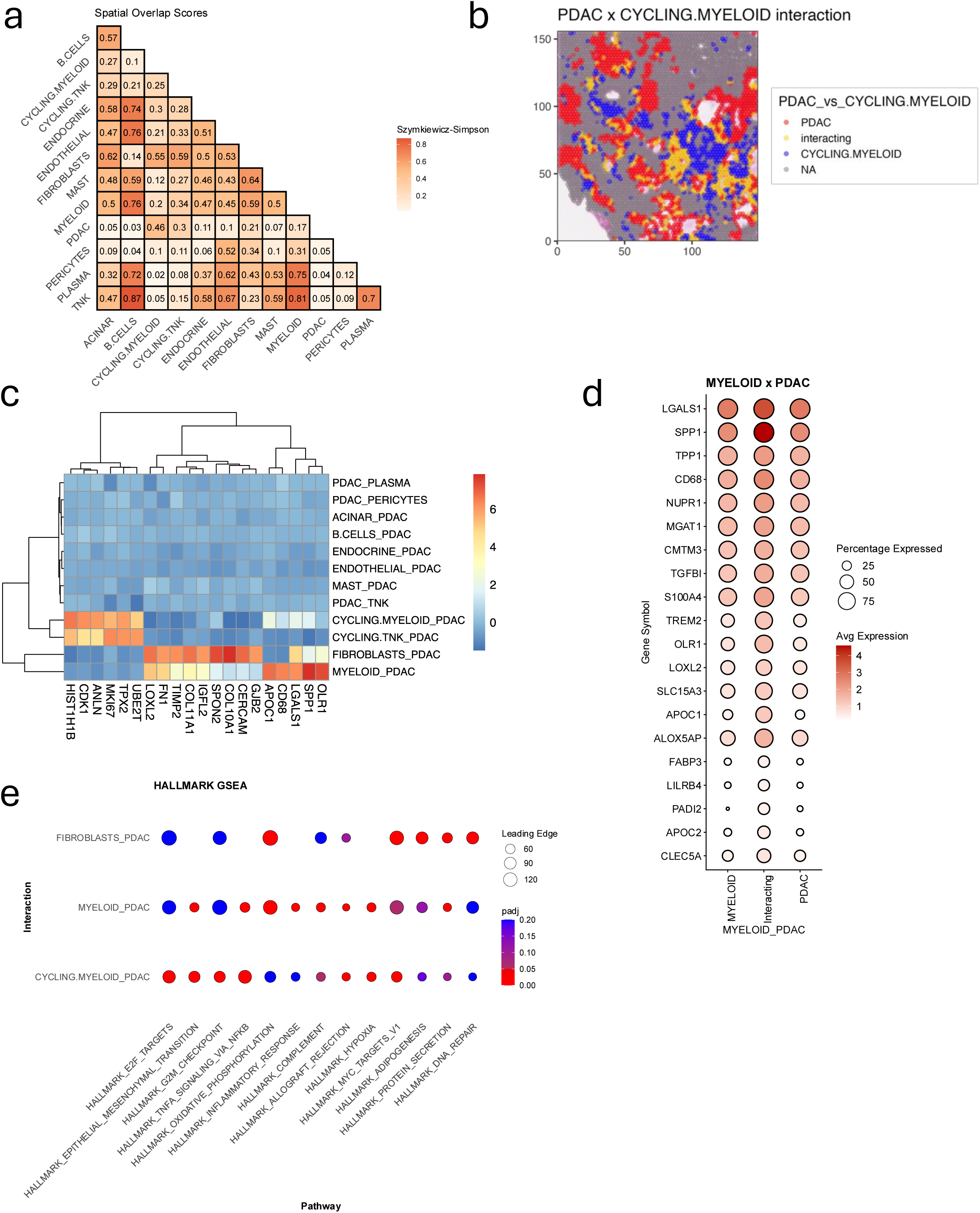
Overview of undirected SpaceMarkers using Visium from a PDAC sample treated with neoadjuvant chemotherapy. **a**, Cell type overlap scores given by Szymkiewicz-Simpson. **b**, spatial plot showing hotspots regions that are exclusive to PDAC, exclusive to Cycling myeloid and shared between PDAC and cycling myeloid, i.e., where PDAC and cycling myeloid interact. **c**, Genes with the top IMscores across all PDAC interactions. **d**, top 20 genes based on IMscores in regions where PDAC and myeloid overlap. **e**, GSEA of Hallmark pathways based on IMScore ranked genes where PDAC cells colocalize with Fibroblasts, myeloid and cycling myeloid cells.

**Fig. 4:**
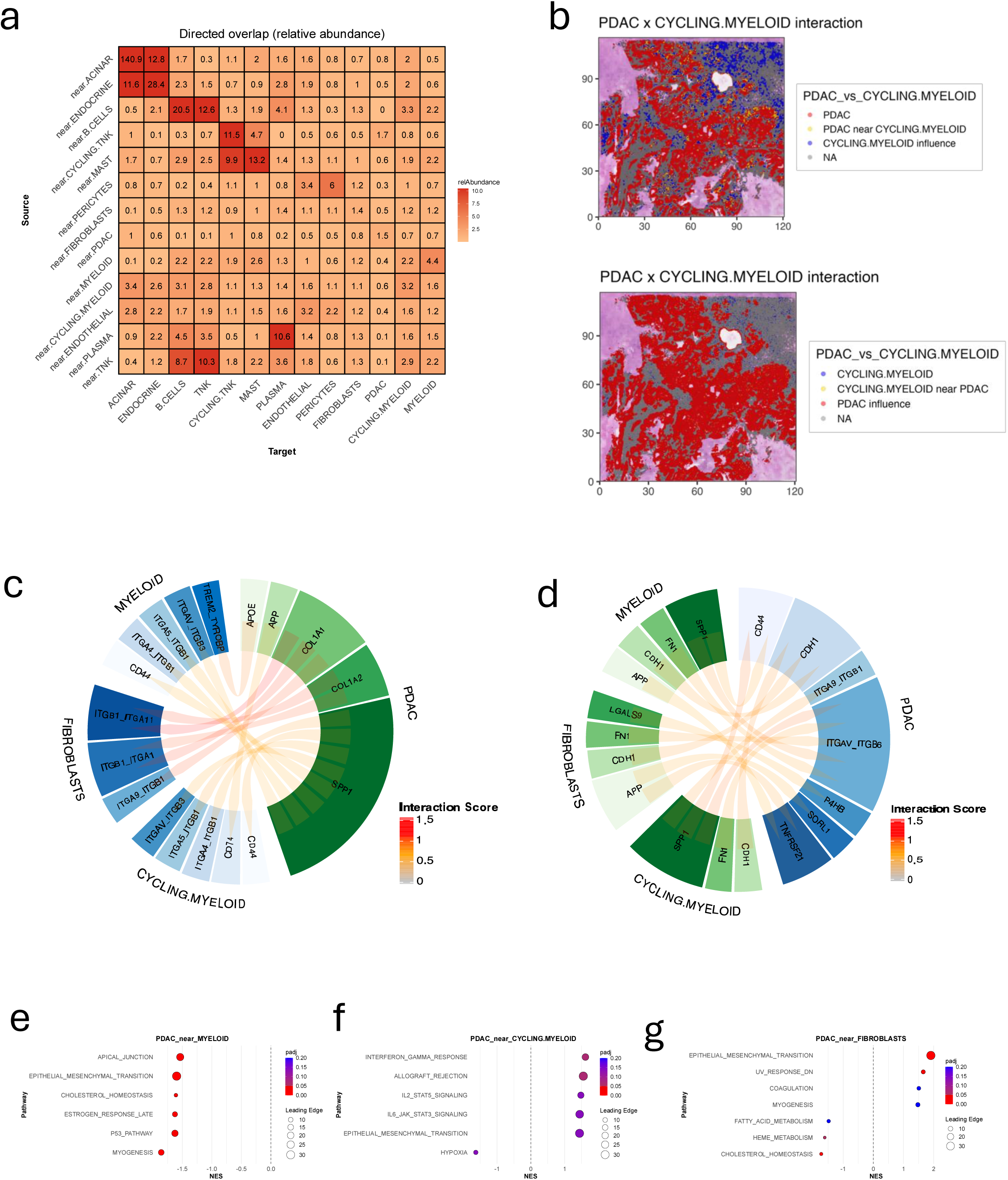
Overview of directed SpaceMarkers using VisiumHD from matched PDAC sample treated with neoadjuvant chemotherapy. **a**, Relative abundances of source cells (ligand producing cells) when they are near target cells (receptor producing cells). **b**, We assess the spatial co-localizations of top: the source cell type (PDAC) when it is near the target cell type (Cycling myeloid) as well as bottom: the target cell type (Cycling myeloid) when it is near the source cell type (PDAC) **c**, Likewise we directly assess cell-cell communication between the ligands produced by PDAC and corresponding receptors on Cycling myeloid, fibroblasts and myeloid cells. **d**, as well as the inverse where we look at how Cycling, myeloid, fibroblasts, and myeloid ligands interact with receptors on PDAC. **e-g,** GSEA of HALLMARK pathways enriched when PDAC is near and the target of Myeloid, cycling myeloid and fibroblast cell types where the background set of genes is limited to ligands and receptors.

**Fig. 5:**
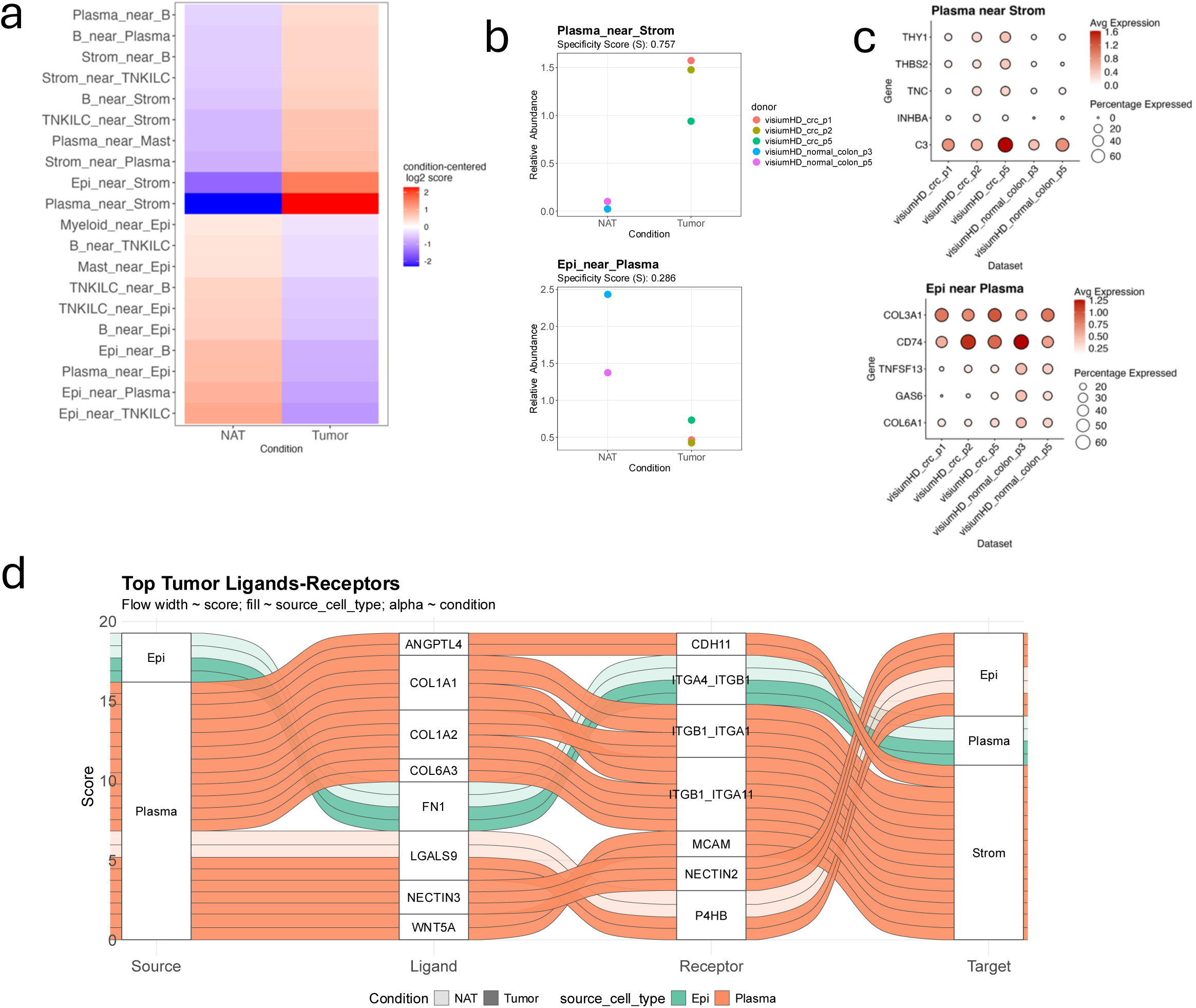
Multi-sample analysis of directed spatial interactions in colorectal cancer tumor and normal adjacent tissue. **a,** Condition-centered log_2_ contrasts in median directed relative abundance, highlighting interactions associated with Tumor or NAT. **b,** Sample-level relative abundance for Plasma near Stroma (top) and Epithelial cells near Plasma (bottom), with corresponding Shannon entropy-based specificity scores (S). **c**, Expression of the top five ligand/receptor genes selected by condition-associated IMscores for Plasma near Stroma in Tumor (top) and Epithelial cells near Plasma in NAT (bottom), shown within the corresponding interaction regions across all samples. Dot color indicates average expression, and dot size indicates the percentage of expressing bins. **d,** Candidate ligand–receptor interactions selected from the top-ranked Tumor interactions and displayed across both conditions. Flows connect source cell types, ligands, receptors and target cell types; flow width represents LR score, color denotes source cell type, and opacity distinguishes Tumor from NAT.

## DEVELOPMENT OF THE PROTOCOL

### Overview of SpaceMarkers and extension to single cell resolution technologies

Molecular interactions between spatially colocalized cells contribute to tumor progression, immune infiltration, and tissue regeneration^24–27^. SpaceMarkers v1.0 was developed to detect molecular programs associated with cellular interactions and was initially demonstrated using 10x Genomics Visium data from breast cancer, hepatocellular carcinoma, and PDAC^7^. As input, SpaceMarkers uses gene expression measurements together with spatial patterns and identifies overlapping cellular patterns or exclusive regions, then uses a non-parametric Kruskal-Wallis test followed by post hoc Dunn’s test to identify genes enriched in the regions of overlap. Standard Visium spots frequently contain mixtures of cell types, which may lead to the differences between regions reflecting changes in cellular composition rather than communication between specific cell types. Therefore, as part of SpaceMarkers v1.0, residual mode was developed to mitigate this potential confounding by reconstructing gene expression from the complete set of latent cellular patterns of interest. ^7^With residual mode, the original framework could determine that expression differed where two populations colocalized, but it could not attribute the change to a responding population or determine whether one population exerted spatial influence on another. These limitations became more consequential with the emergence of single-cell resolution ST platforms, for which the cellular origin and direction of localized expression changes can be more clearly resolved. To address these challenges, we developed SpaceMarkers v2.0, which preserves and standardizes the transcriptome-wide boundary analysis introduced in version 1.0 while adding directional source-target analysis, scalable hotspot detection, supervised LR prioritization and multi-sample comparison. These analytical components are unified through the SME object, allowing spatial measurements and analysis results to remain associated within a single Bioconductor-compatible framework.

### Undirected transcriptome-wide analysis for mixed-cell spots

In SpaceMarkers v2.0, the original analysis is formally standardized as undirected mode, where we explicitly rank genes by their expression in the interaction region from Dunn’s statistics with interaction marker scores (IMscores) (Eq. 1).

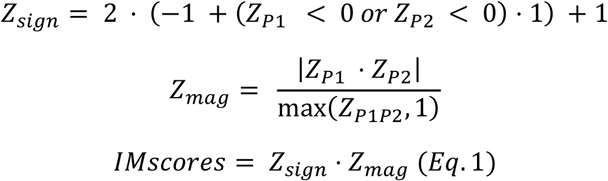

The Dunn’s Z-statistics Z_P1_ and Z_P2_ represent enrichment of the genes from each exclusive pattern relative to genes of the interaction region. Z_P1P2_ represents enrichment of the interaction region genes to both exclusive patterns. Negative z-statistics indicate that a gene has higher expression in the interaction region relative to one or both exclusive patterns. Z_sign_ is designed so that this upregulation in the interaction region is indicated by a +1, and a –1 otherwise. Z_mag_ is defined as the absolute product of the two z-statistics normalized by their maximum, which rewards genes with large and concordant enrichment across both contrasts, while penalizing genes that are strongly enriched in relative to only one exclusive region. The product Z_sign_ and Z_mag_ is the IMscore, where large positive IMscores are enriched in the interaction region relative to at least one exclusive region. Genes with larger positive IMscores are therefore consistently over-expressed in the interaction region relative to both exclusive regions, while genes with large negative scores are consistently depleted. Genes that differ between the two exclusive regions rather than in the interaction region receive scores near zero (Fig. 3c). This standardization retains the primary strength of SpaceMarkers v1.0 while enabling rank-based pathway-level interpretation without requiring an arbitrary gene-significance threshold as was done previously.

### Directed source-target analysis and scalable detection of spatial interaction boundaries

VisiumHD has near single cell resolution (2µm, 8µm and 16µm) bins and increases the dimensions of the data from several thousand spots to over 100000 bins. Therefore, we needed to implement a new set of statistics to evaluate cell type specific signaling and scale to the larger dataset size. Central to this idea is cell type influence, calculated by smoothing each spatial pattern with a Gaussian kernel whose width is matched to the physical spot or bin diameter after coordinating scaling to the resolution of the tissue image. In this implementation of SpaceMarkers we include a gaussian mixture model (GMM) to identify a threshold to discretize both the smoothed patterns and original deconvoluted patterns into influence hotspots and pattern hotspots respectively. The GMM approach improves scalability on higher-dimensional VisiumHD data by eliminating repeated null resampling as in the previous version of SpaceMarkers. For each pair of cell populations, we define one cell type as the source and assess the case where the cell types in a pair act as both the source and the target. To estimate directed gene expression, we calculate the IMscore based on the Cohen’s D effect size between expression of the gene in pattern hotspots of the target cells overlapping with influence hotspots of the source cells (Eq. 2):

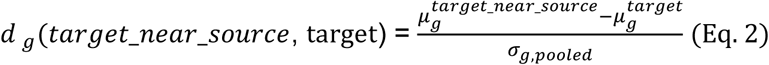

We define *μ^tar^*^g*et*_*near*_*source*^ as the mean expression of a gene, g in spots where target hotspots overlap with source influence. 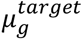 is the mean expression in target-exclusive spot and 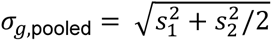 is pooled standard deviation across both groups. Positive directed IMscores indicate a gene is upregulated in the target cell type specifically when it is near the source cell type where this nearness is defined as the overlap of the target pattern hotspots with the source influence hotspots. Genes with directed scores close to zero are expressed similarly in the target regardless of proximity to source, suggesting their expression is independent of source spatial influence. Unlike the undirected IMscores, which requires concordant enrichment relative to two exclusive regions, the directed IMscore reflects enrichment in an asymmetric comparison where a gene need only be differentially expressed in the target when near the source. We call this new operating mode of SpaceMarkers the directed mode.

### Supervised ligand-receptor interactions between overlapping cell populations

The directed mode of SpaceMarkers can also utilize publicly available LR pairs from databases such as CellPhoneDB^2^ or CellChat^28^ to model cell-cell communication between cellular patterns (Fig. 4c and Fig. 4d). As before, we assess the LR-interactions in both directions of sender and receiver cells for a given pair of cell types. Two underlying assumptions are made to classify a cell as ligand-expressing (source) or the receptor expressing (target) cell type. The first assumption is that the source cell type expresses certain ligands when it’s near its target cell type versus when it is not near this target cell type. The second assumption is that the target has high and specific expression of the receptor gene regardless of spatial context.

LR interactions are quantified in three steps. First, for each ligand complex, L, the ligand score (Eq. 3) is a weighted form of the directed IMscore (Eq.2) that accounts for ligands shared across multiple complexes. This weighted mean is Cohen’s D across all genes g, belonging to the complex L at the interaction boundary of the source and target. Each gene is down weighted in proportion to the number of distinct complexes c_g_ in which it appears, preventing ligands shared across many complexes from dominating the score.

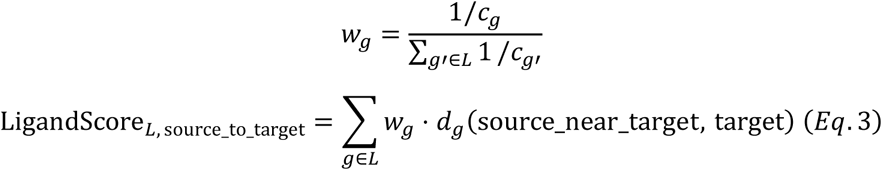

Second, for each receptor complex R, in a log normalized counts matrix E, the receptor score (Eq. 4) quantifies how specifically the target cell type expresses the receptor. For each receptor gene r, spots are divided into high abundance bins B_high_ = {i: Percentile_i_ > Quantile_0.8_} and low-abundance bins B_low_ = {i: Percentile_i_ < Quantile_0.2_} based on the target cell type deconvolution weights. A log fold change (LFC) between these bins is computed and sigmoid normalized relative to the median positive LFC across all receptor genes resulting in 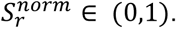 A Wilcoxon test on the same bins produces a Benjamin-Hochberg (BH) adjusted p-value 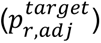 from which a sigmoid significance weight is derived that approaches 1 for statistically robust receptor specificity and 0 for genes near or above the 0.05 threshold. The per gene specificity score is 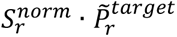 multiplied by the weighted mean as seen in Eq. 3.

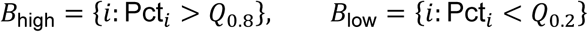

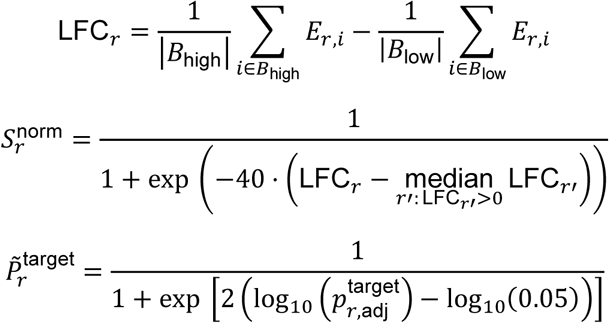

Third, the combined LR score (Eq. 5) is the geometric mean of the ligand and receptor scores, simultaneously capturing strong ligand enrichment and specific receptor gene expression.

Interactions where either score is weak are penalized by the geometric mean.

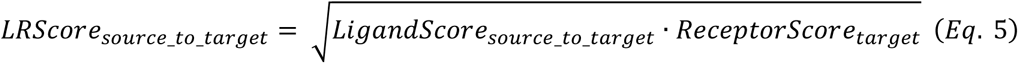

The LR scores serve as a confidence measure of the interaction strength between the source and target cell types and can be visualized as interaction scores on global or cell type specific Circos plots (Fig. 4c and Fig. 4d) or as an alluvial plot across samples and conditions (Fig. 5d). Keeping the LR database user-defined also allows investigators to select resources appropriate for their organism, tissue and desired level of complex annotation. For large VisiumHD datasets, restricting the expression matrix to genes represented in the selected LR resource reduces runtime and memory requirements while retaining the features necessary for mechanism-focused analysis.

### Comparing interaction programs across samples and conditions

An interaction detected in only a single tissue may reflect sampling-bias rather than a reproducible condition-associated program across multiple tissues. SpaceMarkers 2.0 therefore performs hotspot detection, directed-overlap analysis, gene scoring, and LR scoring independently before comparing the resulting sample-level scores across biological conditions (Fig. 5). Here a sample refers to one ST tissue section, whereas a condition refers to the biological group assigned to that sample, such as tumor or normal.

For an interaction *i*, let o_i,s_ denote its overlap score in sample s, and let S_c_ denote the set of samples assigned to condition c. Overlap scores can be quantified as the Jaccard index, Szymkiewicz-Simpson, Sorensen-Dice, Ochiai or absolute overlap between cell type hotspots in standard Visium (Fig. 3a). When incorporating cell type influence in VisiumHD, we assess overlap as the abundance of the discretized raw cell type weights relative to smoothed cellular weights from other cell types (Fig. 4a). High overlap scores are associated with a higher degree of colocalization between cell types (Supplementary Figure 2). The condition-level overlap score, 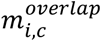 is calculated as the median across all samples within each condition:

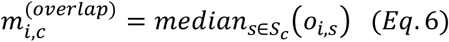

To quantify whether interaction *i* is broadly distributed or concentrated in one condition, the condition-level overlap scores are converted to proportions associated with each condition denoted as p_i,c_:

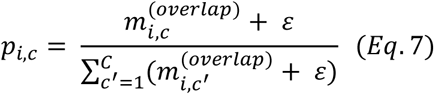

C is the total number of conditions, *c*^′^ indexes over these conditions, and *ε* = 10^−6^ is a pseudo count added for numerical stability. The normalized Shannon entropy is then calculated across the condition-level proportions:

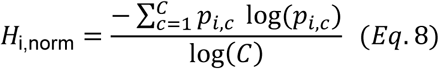

The specificity of interaction *i* across conditions is defined as:

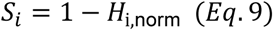

This specificity score is bounded by 0 ≤ *S_i_* ≤ 1. When *S_i_* approaches 0, the interaction is distributed more evenly across all conditions, indicating that the co-localization is condition-agnostic. When *S_i_* approaches 1, the overlap is concentrated within a single condition, indicating a condition-specific interaction (Fig. 5b). We use *S_i_* together with a condition centered log_2_ fold to indicate whether an interaction is enriched or depleted relative to other conditions. This condition centered score is calculated as:

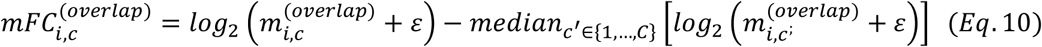

A positive 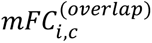 indicates that the median overlap of an interaction in the condition exceeds the cross-condition median, whereas a negative value indicates that it falls below this baseline (Fig. 5a). The interaction specificity score and median log fold change identify cell-cell interactions enriched in a particular condition across samples. These interactions can be prioritized for assessing molecular changes at these interaction boundaries with IMscores. If *I*_g,*i*,*s*_ is the IMscore for each gene, g, across each interaction, *i*, and sample s then the median IMscore is given by:

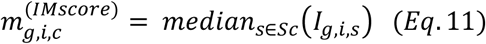

To determine whether the median IMscores for gene, g is enriched in condition, c, SpaceMarkers compares 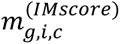 with the median of the corresponding condition-level IMscores across all other conditions:

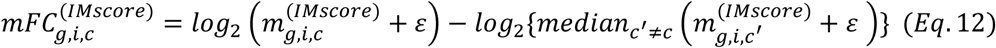

Here *c* ≠ *c*^′^ explicitly restricts the comparison to conditions other than the condition of interest, c. A positive value suggests stronger interaction-associated enrichment of the gene in condition, c compared to the remaining conditions. This one versus rest log fold change can be used to rank genes associated with each interaction and condition, after which their sample-level IMscores and gene expression within interaction regions can be examined across tissues (Fig. 5c).

Collectively, this framework reduces the effect of sample-specific variability and extends SpaceMarkers v1.0 from identifying interactions within individual tissue sections to assessing their consistency across samples, enrichment in specific biological conditions and association with particular genes or LR pairs (Fig 5. c, d).

### Data structures and software package

The expanded analytical scope of SpaceMarkers v2.0 required a software architecture capable of consistently managing heterogeneous inputs, required spatial parameters, intermediate representations, and multiple classes of interaction scores. We therefore developed the SME, an S4 class that extends Bioconductor’s SpatialExperiment infrastructure and serves as the central data container throughout the workflow. Gene-expression measurements are stored as assays; coordinates are managed through the SpatialExperiment coordinate infrastructure; and spatial patterns as well as analysis outputs are stored and retrieved through dedicated accessors. Influence maps, hotspots, overlap statistics, undirected and directed IMscores, LR scores and multi-sample summaries can therefore remain associated with the dataset from which they were generated rather than being distributed across separate matrices and data frames.

The minimum analytical inputs are a gene-expression matrix, matched spatial coordinates, and a spatial-pattern matrix. In addition, the Gaussian kernel width must be specified or derived from the physical capture-unit diameter and the coordinate scaling used for the tissue image (Fig. 1-top). Treating this spatial scale as an explicit input is important because it links influence to the physical resolution of the assay and ensures that directed interactions are interpreted over comparable biological distances.

SpaceMarkers v2.0 supports construction of SME objects directly from 10x Genomics Space Ranger directories as well as from commonly used Seurat, AnnData and SpatialExperiment objects. The generalized input design also separates SpaceMarkers from any single upstream annotation, deconvolution, segmentation, or dimensionality-reduction method. Although SpaceMarkers v1.0 was initially demonstrated using CoGAPS-derived latent patterns – based on non-negative matrix factorization^29,30^ - version 2.0 can use reference-based cell-type proportions from methods such as RCTD^31^ or BayesTME^32^, latent molecular programs, image-derived classifications such as CODA^33^, or other spatially indexed quantitative representations. Users can therefore select the representation best aligned with their assay resolution and biological question while retaining a consistent framework for boundary detection and interaction scoring.

The full workflow can be executed through modular functions or through a wrapper function, and Nextflow implementations that standardize the dependencies and execution of sample outputs. All outputs retain a common structure, and so the results generated through these different interfaces remain compatible with the same visualization, pathway-analysis and interpretation functions (Fig. 1-bottom). This design makes SpaceMarkers extensible across changing ST technologies while preserving the spatial scale, sample identity and analytical provenance required to interpret cell–cell communication reproducibly.

Together, these methodological and software developments enable SpaceMarkers to be applied beyond its original use in individual 55 µm Visium spots. As part of figure 2, we also highlight previous biological applications of SpaceMarkers that are in line with the formally defined frameworks and procedures presented in this protocol. These range from identifying treatment-associated tumor–immune and stromal programs^7,34^, distinguishing interaction-specific signals from compositional effects^7^, connecting patient tissues with mechanistic spatial simulations^35^ and prioritizing directional signaling associated with therapeutic response and resistance^18^. We summarize the modes, procedures, and potential applications of SpaceMarkers 2.0 in figure. 2.

## LIMITATIONS

Some of the limitations of SpaceMarkers are listed below:

- SpaceMarkers requires cell type identification or deconvolution prior to its execution. These steps add additional computation time to the overall analysis and must be validated independently. However, this version of SpaceMarkers offers flexibility as any deconvolution method can be used alongside SpaceMarkers if there is a matrix where row names are spatial barcodes, and column names are the deconvolution for each spatially variable feature. If the spot/cell identities have already been defined in another way, the analysis can also begin at the point of cell-cell communication inferences.
- SpaceMarkers currently calculates pairwise interactions between cellular patterns. However, visualizations with Circos plots as well as Alluvial plots can highlight the commonalities and differences between multiple pairwise interactions.
- SpaceMarkers does not have a built-in LR database. Therefore, these must be extracted from other resources such as CellChat or CellPhoneDB. SpaceMarkers only requires one column of ligands and one column of receptors in a data frame and uses these to score LR pairs.
- VisiumHD for the whole transcriptome is computationally intensive, so for directed analyses we recommend restricting the counts matrix to genes in an established ligand–receptor database or highly variable genes if you chose to do undirected mode to reduce both runtime and memory footprint.

## EXPERIMENTAL DESIGN

### Obtaining spatial inputs

#### Input representation and SpaceMarkersExperiment (SME) object construction

SpaceMarkers requires a gene-by-location expression matrix, spatial coordinates, and one or more spatial patterns. The function *load10X()* reads the expression matrix and tissue coordinates from a Space Ranger output directory, imports spatial patterns supplied as a barcode-by-feature CSV, estimates spatial parameters from the scale-factor metadata, and returns an SME (Fig. 1). Standard Visium coordinates are read from a tissue-position CSV, whereas VisiumHD coordinates are read from a parquet file. Procedure 0 Sections 2-3 demonstrate this route with a CRC Visium sample and a VisiumHD sample; Sections 4-5 show how equivalent information can be transferred from Seurat, AnnData, and SpatialExperiment objects. Procedure 0 Section 6 constructs the PDAC Visium SME used for undirected analysis, which Procedure 1 Step 1. A reconstructs. Procedure 2 Step 1 constructs an independent SME from the binned PDAC VisiumHD data. Procedure 3 Steps 1-2 instead construct an SME from a segmented, annotated Seurat object using per-cell expression, coordinates, metadata, and labels. Procedure 5 Step 1 applies load10X() across the five CRC/NAT VisiumHD samples

##### Gene filtering

Genes with sparse expression should be removed before hotspot-associated expression testing so that excess zeros do not dominate the comparisons. The notebooks require expression in at least three spots for standard Visium and at least 10 bins for VisiumHD, which contains many more spatial locations. Barcodes with missing spatial-pattern values should also be removed before analysis (Procedure 1 Step 1. A; Procedure 2 Step 1; Procedure 5 Step 1. A). The undirected analysis on standard Visium datasets in Procedure 1 retains the transcriptome-wide expression matrix. For the VisiumHD directed analyses, an external database (CellChat v2.2.0) is used to restrict expression to the ligand and receptor genes which reduces runtime and memory use (Procedure 2 Steps 2.A-B; Procedure 3 Step 2.A; Procedure 5 Step 1.B). SpaceMarkers does not require a built-in database: any data frame with ligand and receptor columns and row identifiers for LR interactions can be supplied.

###### Defining spatial patterns and influence neighborhoods

SpaceMarkers represents each cell type, cell state, or latent feature as a spatial pattern. A pattern hotspot marks a location where that feature is present or enriched, whereas an influence hotspot marks a surrounding neighborhood over which the feature may affect nearby locations. The construction of these representations differs between continuous bin-level inputs and discrete single-cell annotations.

##### Bin-level influence

Procedures 1, 2, and 4 begin with continuous cell-type fractions or other spatial-pattern weights. For standard Visium, *find_all_hotspots()* applies Gaussian smoothing and a null-distribution threshold to identify undirected hotspots (Procedure 1 Step 2.C). For binned VisiumHD, *find_hotspots_gmm()* first thresholds the unsmoothed pattern weights, *calculate_influence()* smooths each pattern across space, and a second GMM threshold defines influence hotspots (Procedure 2 Steps 2.D and 3; Procedure 5 Step 2). The Gaussian kernel width must use the same coordinate system as the spatial locations; for Space Ranger inputs, *load10X()* derives it from the physical spot diameter and selected image scale and stores it in *spatial_params(sme)*. Raw weights, influence maps, and hotspots should be inspected over the tissue image before downstream testing.

##### Segmented single-cell influence

Procedure 3 begins with one cell-type label per segmented cell, so the labels themselves define one-hot pattern hotspots (Step 2.B). The calculate_influence() function converts these discrete labels into a continuous, distance-weighted influence map by Gaussian-kernel smoothing the presence of neighboring cell types (Step 3.B). The coordinate columns and kernel bandwidth must be used in the same units. The worked example uses coordinates in microns and lets ‘calculate_influence()’ select the kernel bandwidth automatically from the spatial distribution of the points (‘optParams = NULL’) rather than fixing a value, then thresholds the weights at 0.1 to define influence hotspots (Step 3.E). These maps are attached to the SME, allowing the remaining directed functions to operate on segmented cells exactly as they do on the binned VisiumHD representation.

###### Defining hotspots and quantifying overlap

For undirected analysis, *calculate_overlap_undirected()* measures the overlap between two pattern hotspots. The Szymkiewicz-Simpson coefficient is used in Procedure 1 because it remains informative when one pattern is smaller or embedded within another (Step 2.D; Fig. 3a). The resulting interaction region, together with the two pattern-exclusive regions, should be checked against the tissue image (Step 2.E; Fig. 3b). For directed analysis, *calculate_overlap_directed(method = “relative-abundance”)* measures whether target-pattern hotspots are enriched inside a source-pattern influence region relative to their background frequency. Values greater than 1 indicate enrichment; values near 1 indicate no enrichment, and values below 1 indicate depletion. Procedure 2 Step 3 demonstrates this calculation and visualizes both orientations of a pair (Fig. 4a-b); Procedure 3 Step 4 applies the same calculation to segmented cells (Supplementary Fig. 1b and e-f). Procedure 5 Step 2 repeats the directed calculation independently for each sample before cross-sample aggregation in Step 3 (Fig. 5a-b).

###### Scoring genes in undirected interaction mode

Once interacting and exclusive regions are defined, *get_pairwise_interacting_genes()* performs a Kruskal-Wallis test followed by post hoc Dunn tests for each gene and pattern pair. Results are stored in *interactions(sme)* and summarized by *get_im_scores()* as a gene-by-interaction IMscore matrix in *undirected_scores(sme)* (Procedure 1 Steps 2-3). A large positive IMscore indicates that a gene is consistently more highly expressed in the overlap than in both pattern-exclusive regions. The protocol uses the heatmap in Fig. 3c to compare leading genes across interactions and the dot plot in Fig. 3d to inspect their expression and detection frequency across the interacting and exclusive regions. In Procedure 1 Step 4, *get_enriched_pathways(method = “undirected”)* uses these ranked IMScores for GSEA, identifying pathways enriched or depleted at each interaction boundary (Fig. 3e).

###### Scoring genes and ligand-receptor pairs in directed mode

Directed scoring is performed separately for each ordered pattern-influence relationship. The *calculate_gene_scores_directed()* function uses Cohen’s D to estimate the effect size for comparing gene expression in a cell type pattern hotspot inside versus outside the other cell type pattern (Procedure 2 Step 4; Procedure 3 Step 5). Unlike undirected SpaceMarkers where we use a non-parametric Kruskal Wallis and post hoc Dunn’s test to assess statistical significance, we use a t-test here since the large number of visiumHD cells/bins improves the normality approximation required for a t-test. *calculate_gene_set_score()* aggregates directed effect sizes across genes in each ligand complex; with *weighted = TRUE*, genes appearing in multiple complexes are down-weighted (Procedure 2 Step 5; Procedure 3 Step 6). *calculate_gene_set_specificity()* scores receptor complexes using expression specificity in the candidate receiver population (Procedure 2 Step 6; Procedure 3 Step 7). The combined LR score is calculated as the geometric mean of the ligand and receptor scores and stored in *lr_scores(sme)* (Procedure 2 Step 7; Procedure 3 Step 8). *create_lr_dataframe()* then combines the ligand, receptor, and LR matrices with explicit source and target labels for ranking and Circos visualization (Procedure 2 Step 8, Fig. 4c-d; Procedure 3 Step 9, Supplementary Fig. 1g-h). Finally, the directed Cohen’s d rankings are used for GSEA in Procedure 2 Step 9 (Fig. 4e-g) and Procedure 3 Step 10.

###### Comparing samples and biological conditions

The multi-sample analysis preserves each tissue as an independent SME and performs hotspot and scoring calculations per sample before aggregation. Procedure 5 Step 2 applies the same directed workflow to each member of a named SME list. In Step 3, *get_multi_sample_overlaps()* assembles the per-sample relative-abundance scores, and *summarize_overlaps()* calculates the median for each condition, a condition-centered log2 score, and a Shannon entropy-based specificity score. These statistics separate interactions shared across CRC tumor and NAT samples from those enriched in one condition (Fig. 5a-b). Step 4 uses *run_imscores_one()* and *get_multigene_scores()* to combine per-sample directed gene scores, rank condition-enriched genes, and quantify their expression within selected interaction regions (Fig. 5c). Step 5 uses *generate_sample_lr_scores()* and *create_lr_dataframe_multi()* to assemble per-sample ligand, receptor, and LR scores. The top condition-associated LR pairs are then summarized with alluvial and sample-level score plots (Fig. 5d).

###### Automating execution with Nextflow

Procedure 4 provides command-line execution of the single workflows. The input is a CSV sample sheet with *sample*, *data_dir*, and *annotation_file* columns. Step 1 creates a one-row sheet, and Step 2 checks Java and Nextflow before running *main.nf* for a single Visium sample. Step 3 constructs a five-row VisiumHD sheet for the CRC and NAT cohort, and Step 4 runs *main_hd.nf*. When the Docker profile is selected, software dependencies are supplied through containers rather than the user’s interactive R installation. Step 5 lists the files written to each output directory, so completion can be verified. The resulting SpaceMarkers objects and score files can be returned to the downstream R workflows in Procedures 1-3 and Procedure 5 (Fig. 2).

## MATERIALS

### Software

- R installation of version 4.4.0 or later
- SpaceMarkers package (https://github.com/DeshpandeLab/SpaceMarkers)

### Hardware

- Windows, Linux or Mac OS 64-bit systems
- Internet connection for installing packages

### Input Data

SpaceMarkers requires three inputs: a gene expression matrix, spatial coordinates, and spatially varying features. When working with 10x Genomics SpaceRanger output directories, all three are provided via a single call to *load10X()*. For other input types, the same information must be accessible within a Seurat, AnnData, or SpatialExperiment object as described below.

#### 10x SpaceRanger output directory (visiumDir)

The visiumDir argument of load10X() should point to a standard SpaceRanger output directory with the following structure:

- filtered_feature_bc_matrix.h5 — the sparse gene expression matrix in HDF5 format, read by load10XExpr(). Expression values are log2(1 + count)-normalized on loading.
- spatial/ — a subdirectory containing:

- scalefactors_json.json — tissue image scale factors, used to derive the spot kernel width (sigmaOpt) and to rescale coordinates to the chosen image resolution (“fullres”, “lowres”, or “hires” via the resolution argument).
- A tissue positions file whose name depends on the SpaceRanger version specified via the version argument: tissue_positions_list.csv (version “1.0”), tissue_positions.csv (version “2.0”), or tissue_positions.parquet (version “HD” for VisiumHD). If version is not supplied, load10X() infers it by checking for probe_set.csv or a .parquet file. For version “2.0” data, probe_set.csv should also be present in the spatial/ directory to enable correct tissue image plotting.

The features argument accepts either a path to a CSV file (with method = “CSV”) or a supported R object, pointing to the spatially varying features (e.g., RCTD cell-type fraction outputs). The CSV should have spot barcodes as row names and cell-type or feature names as column names, matching the barcodes in the expression matrix.

#### Seurat objects (Procedure 0 Section 4)

A Seurat object containing a Visium spatial assay can be coerced to an SME via *as(as.SingleCellExperiment(seurat_object), “SpaceMarkersExperiment”)*. The spatially varying features are stored in a named assay (e.g., a “deconv” assay) or in the object metadata and are assigned via *spatial_patterns(sme) <- t(seurat_object@assays$deconv@data)*. The kernel width and threshold are computed from the spot diameter and scale factor stored in *seurat_object@images$* and assigned via *spatial_params(sme) <-optParams*.

#### AnnData objects (Procedure 0 Section 5)

An AnnData .h5ad file can be loaded directly with *load_anndata()*, which depends on the Bioconductor packages zellkonverter or anndataR (either works). Scale factors required for optParams construction are expected in *metadata(sme)$spatial$sample1$scalefactors*, with spot_diameter_fullres and tissue_lowres_scalef fields used to derive sigmaOpt. Spatial features and *spatial_params* are then assigned in the same way as for Seurat objects above.

#### SpatialExperiment objects

Any SpatialExperiment object can be coerced directly to an SME and spatial patterns added via *spatial_patterns(sme)*. Scale factors for optParams are retrieved from the object’s metadata in the same manner as for AnnData objects.

### Example data

Procedure 0 Sections 2 and 4-5 use a sub-sampled colorectal cancer (CRC) Visium sample (Patient 2) to demonstrate SME construction from 10x SpaceRanger directories, Seurat objects, and AnnData files^22^. Procedure 0 Section 6 and Procedure 1 use a PDAC non-responder Visium sample for the undirected analysis, and a PDAC VisiumHD sample (16 µm bin resolution) for the directed analysis in procedures 2 and 3. The CRC Visium data are available at https://www.10xgenomics.com/platforms/visium/product-family/dataset-human-crc. Procedure 5 uses a cohort of five VisiumHD samples from the same publication and portal: three CRC tumor samples (visiumHD_crc_p1, visiumHD_crc_p2, visiumHD_crc_p5) and two normal adjacent tissue samples (visiumHD_normal_colon_p3, visiumHD_normal_colon_p5), all at 16 µm bin resolution. Procedure 4 uses the CRC Visium Patient 2 sample for the single sample Nextflow run and all five VisiumHD samples for the multi-sample run.

### Data download

The CRC data can be downloaded in the following way from within R:

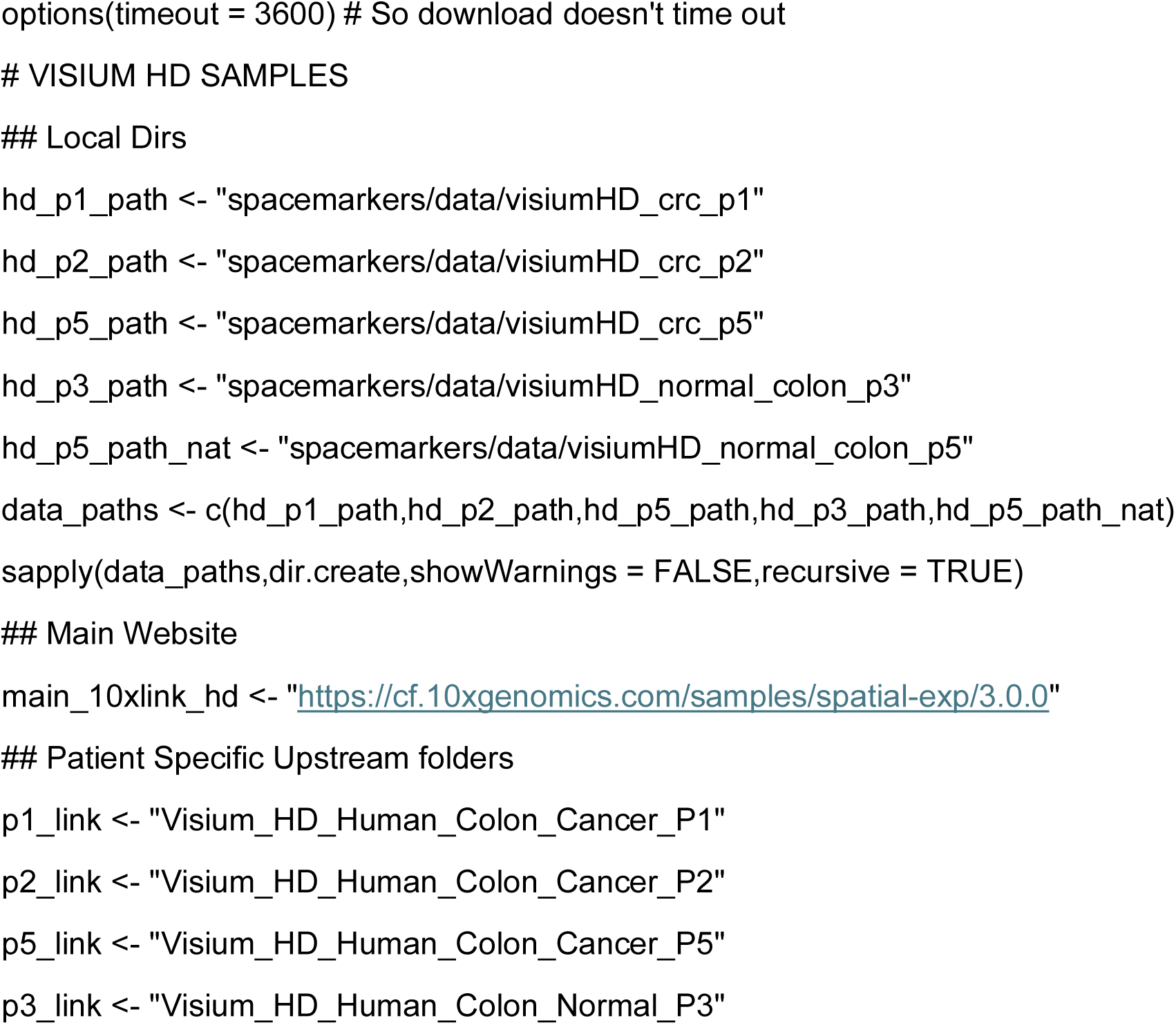
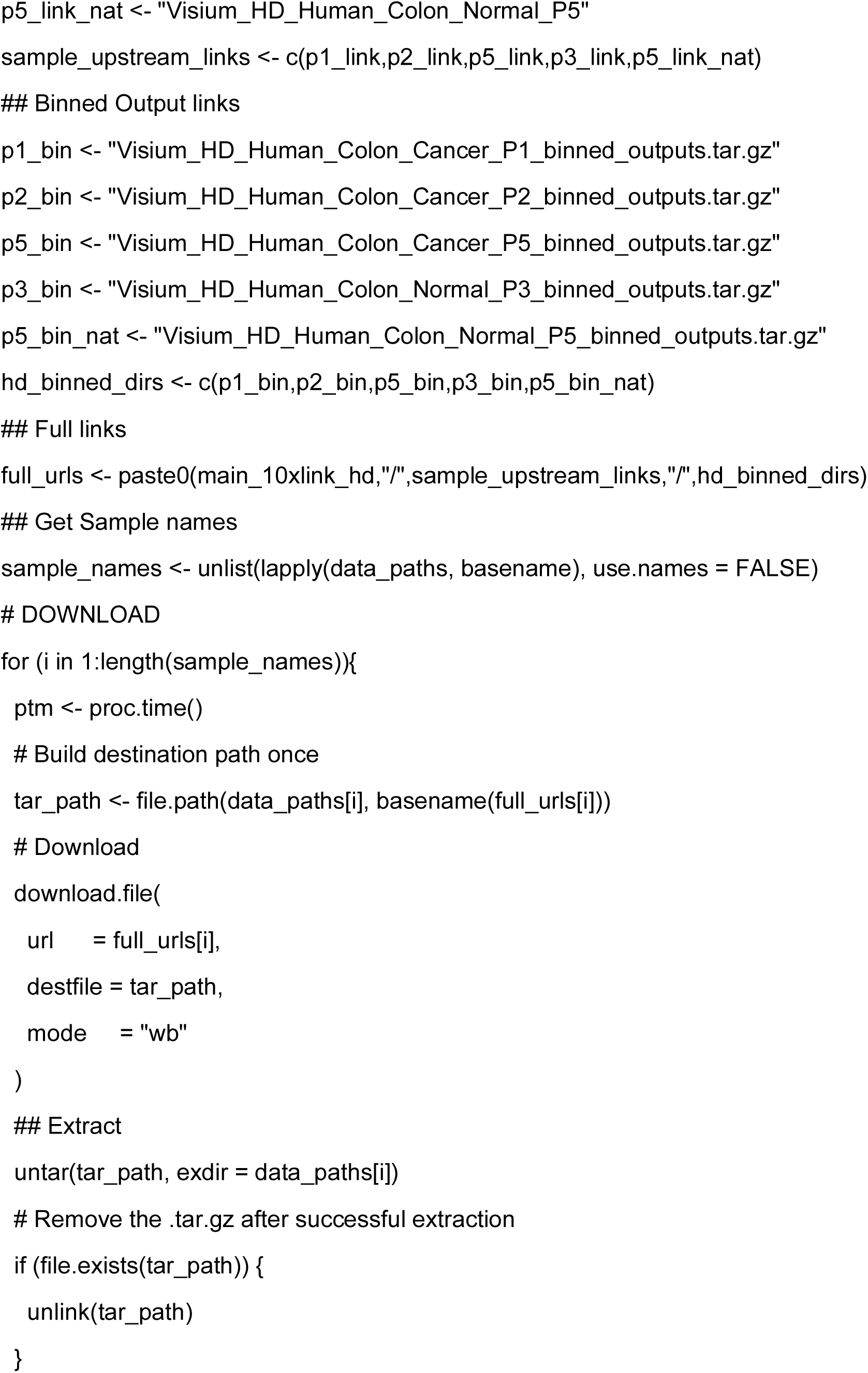
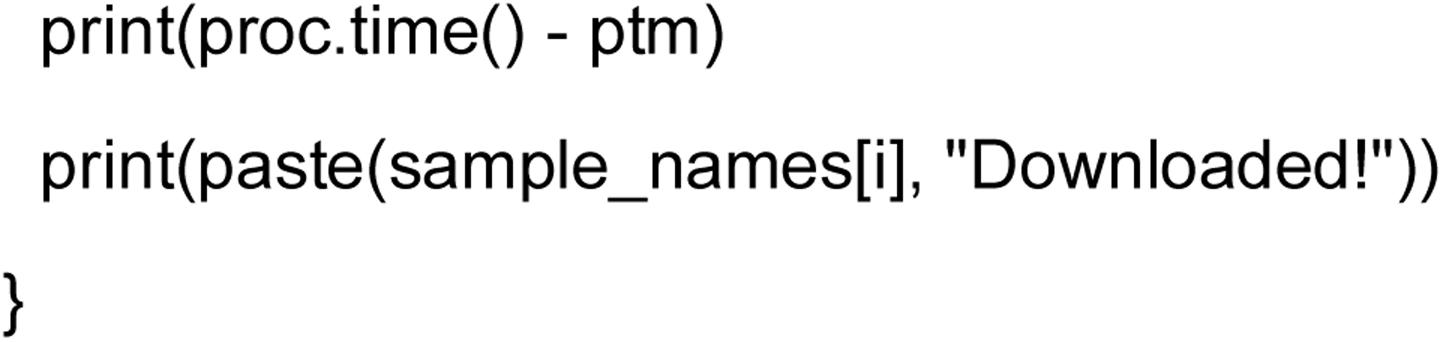

## EQUIPMENT SETUP

### Installation

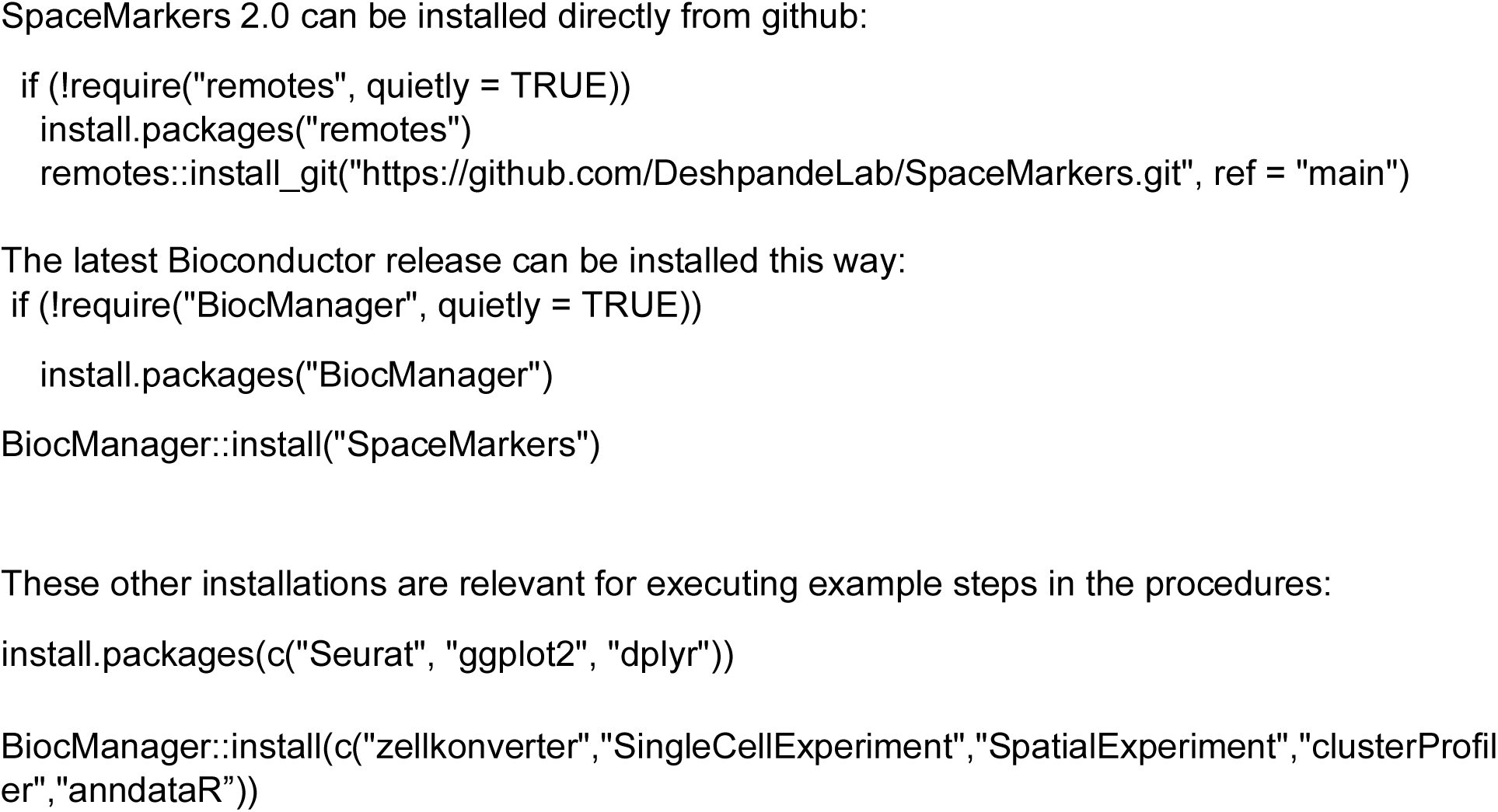

### Imports

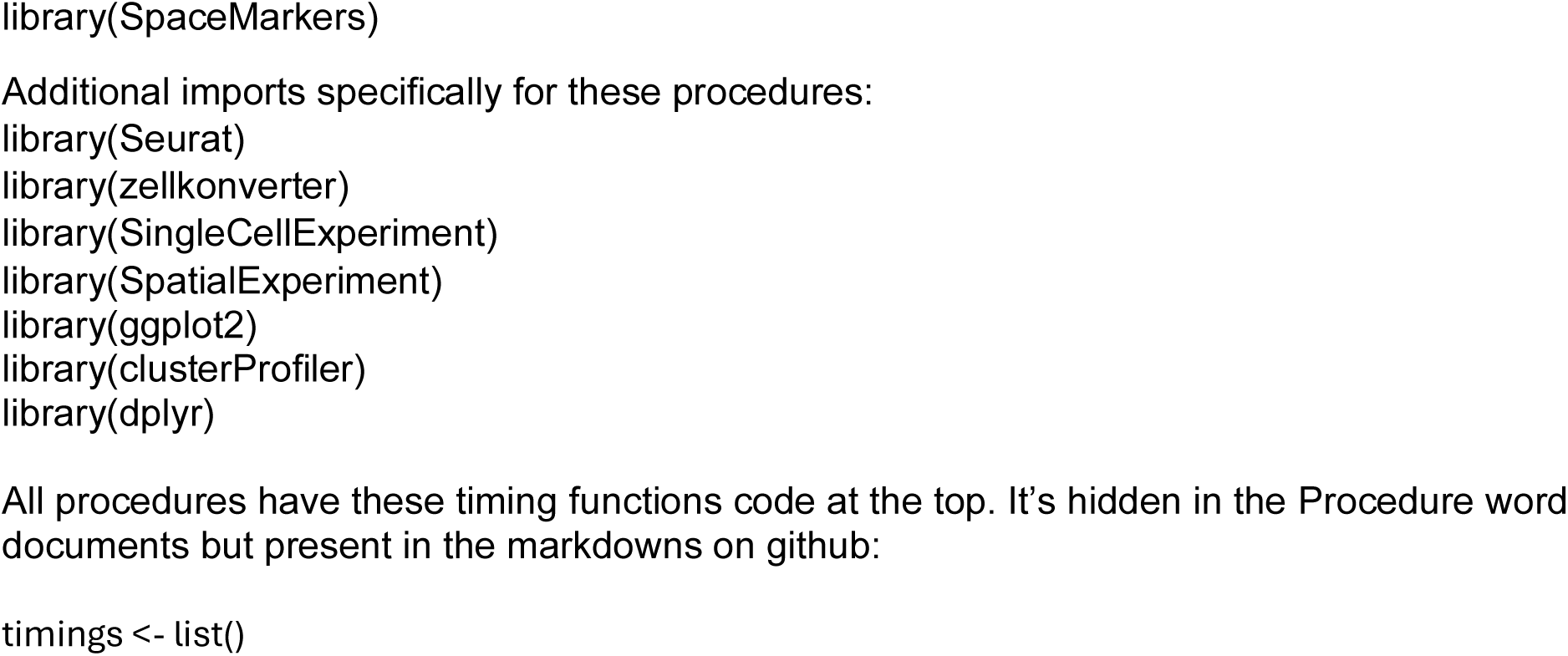
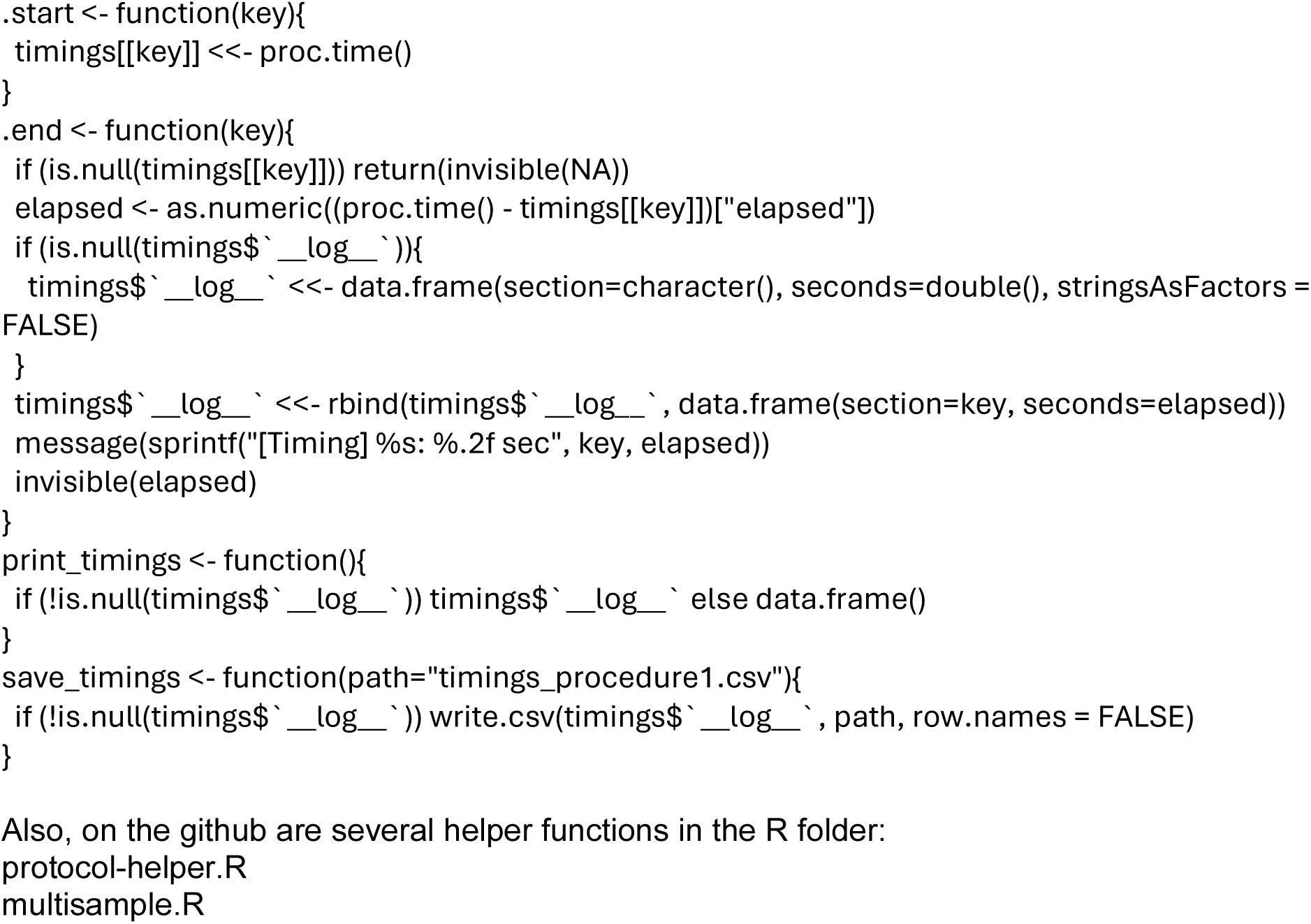

## PROCEDURES

### Procedure 0: Constructing SpaceMarkers Inputs

#### About this notebook

This is **Procedure 0** of a six-part SpaceMarkers protocol series:

1. **Procedure 0 (this notebook)** – constructing the SpaceMarkersExperiment (SME) object SpaceMarkers needs as input, from a 10x Space Ranger output directory (standard Visium or VisiumHD) or from an existing Seurat, AnnData, or SpatialExperiment object.
2. **Procedure 1** – constructing an SME and running **undirected** SpaceMarkers, which assesses cell-cell colocalization and the genes that are differentially expressed in the overlap between two cell types’ spatial patterns.
3. **Procedure 2** – running **directed** SpaceMarkers on a VisiumHD sample, which restricts the analysis to ligand-receptor pairs and explicitly models which cell type is producing the ligand.
4. **Procedure 3** – running **directed** SpaceMarkers at single-cell resolution with segmented VisiumHD. It supplements Procedure 2.
5. **Procedure 4** – running the same pipeline through the SpaceMarkers Nextflow workflow instead of interactively in R.
6. **Procedure 5** – extending both analyses across *multiple* samples/ conditions.

This notebook is a reference for every supported way to build an SME, and is not itself a prerequisite you must re-run before each of Procedures 1-5 – each of those notebooks constructs its own SME independently, so you can treat this one purely as documentation for adapting SpaceMarkers to your own data. It walks through: the directory structure SpaceMarkers expects from a 10x Space Ranger output (Section 1), constructing an SME directly from that directory for standard Visium (Section 2) and VisiumHD (Section 3), and constructing an SME from an existing Seurat (Section 4), AnnData (Section 5), or SpatialExperiment object.

Undirected SpaceMarkers (Procedure 1) uses a Colorectal Cancer (CRC) Visium sample and a PDAC Visium sample, both demonstrated below; directed SpaceMarkers (Procedures 2-3) uses its own VisiumHD sample, also demonstrated below, and does not depend on any object created in this notebook.

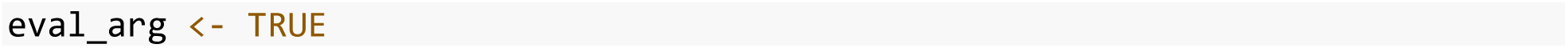

#### Equipment Setup

##### Installation

The Bioconductor release of SpaceMarkers can be installed in the following way:

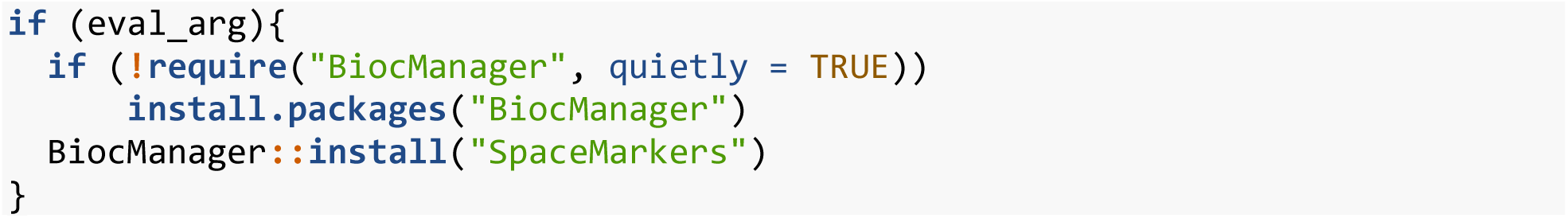

The latest version of SpaceMarkers can be installed from GitHub:

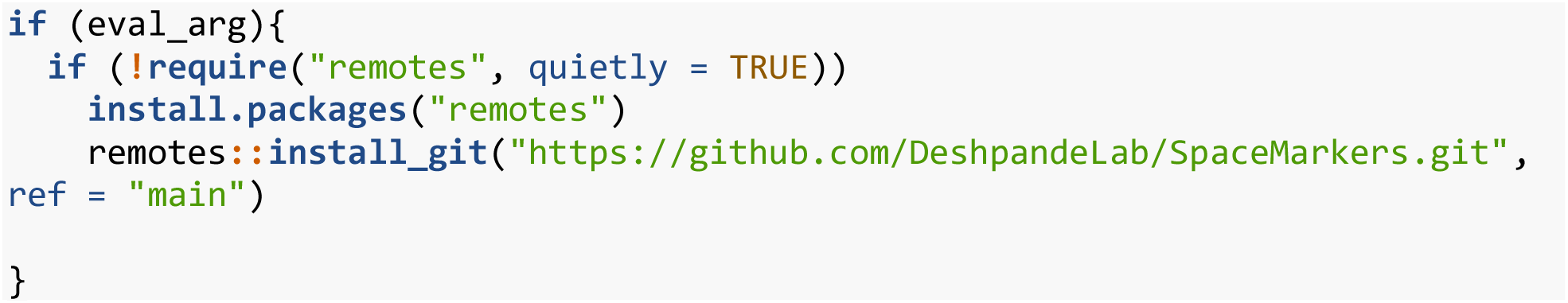

##### Load Package

The following packages can be used to better facilitate analyses with SpaceMarkers

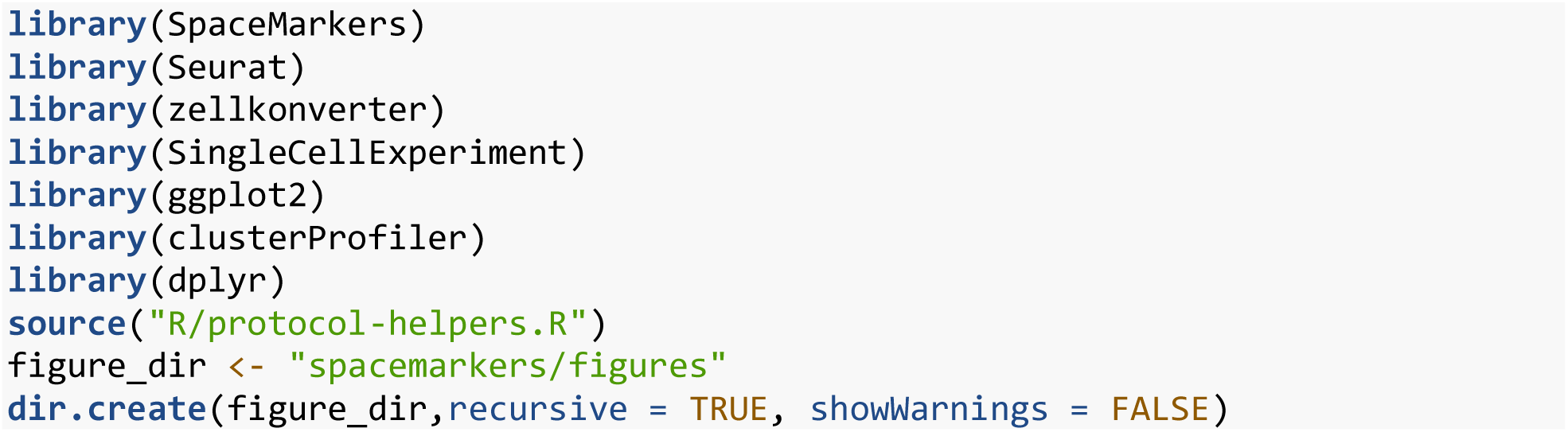

This next function allows us to time each step in the protocol and save it to a file

### Procedure 0

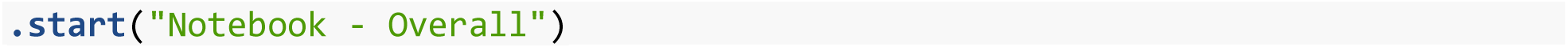

#### 1. Expected 10x Directory Structure

The SpaceMarkersExperiment (SME) object can be constructed directly from the 10x Space Ranger output directory (visiumDir below). load10X() collapses counts data, coordinates, and spatially varying features into a single call. It also internally calls spatial_params(), which extracts the spot radius and a threshold for hotspot detection – what we refer to as optParams.

Whatever 10x product generated your data (standard Visium or VisiumHD), visiumDir is expected to contain a counts matrix and a spatial/ subdirectory with the supporting coordinate/image files:

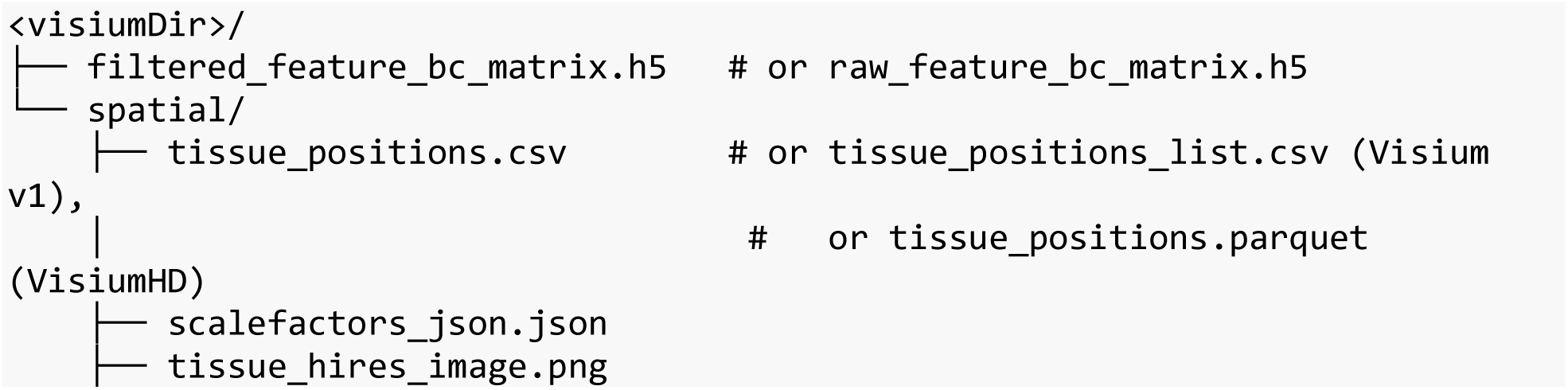
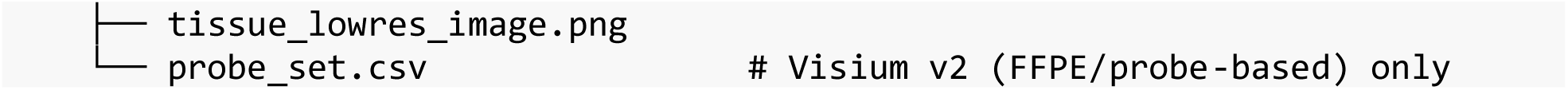

The two things most likely to differ from this layout in practice:

- **Visium v1 vs. v2.** probe_set.csv (downloadable from the 10x Visium website) is what SpaceMarkers uses to distinguish v1 from v2 chemistry. For a v2 sample, make sure probe_set.csv is present in spatial/ alongside the other files – its absence is a common cause of reading/plotting issues.
- **Standard Visium vs. VisiumHD.** VisiumHD’s spatial/ folder ships tissue_positions.parquet instead of a tissue_positions.csv/ tissue_positions_list.csv – load10X() handles both, but if you are writing your own loader against one of these directories, check which format is actually present rather than assuming.

**? TROUBLESHOOTING** If you don’t have standard 10x Visium or VisiumHD inputs, you may have to take a different approach constructing the SpaceMarkersExperiment object. The expected structure of the visiumDir folder is a .h5 file containing the raw counts matrix and a ./spatial folder containing a tissue positions .csv or .parquet for HD.

Below we show how to construct an SME directly from a 10x directory for standard Visium (Section 2) and VisiumHD (Section 3), and from an existing Seurat, AnnData, or SpatialExperiment object (Sections 4-5).

#### 2. SME from a Standard Visium Directory

Here we are using the Patient 2 sample of Colorectal Cancer spatial expression data^9^ to demonstrate getting inputs for SpaceMarkers. <u>10x Genomics Datasets</u>

Then for the analysis in Section 6, we will be using a PDAC Non-responder samples from Forjaz, A. et al 2026^30^.

##### A. SpaceMarkersExperiment object

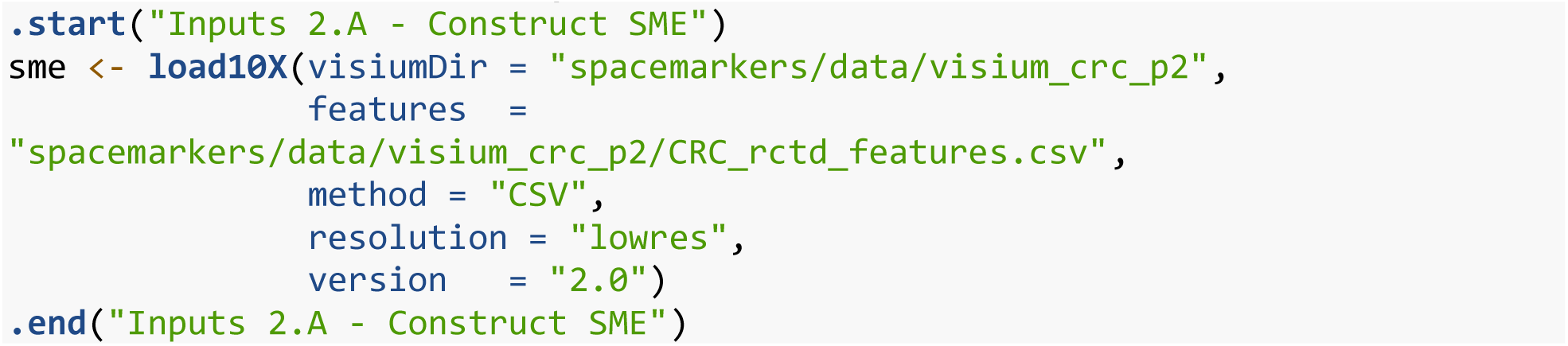

**? TROUBLESHOOTING** The probe_set.csv is what we use to distinguish between version 1 and version 2 of Visium. For version 2 of Visium, ensure that probe_set.csv from the 10X Visium website is also present in the **data directory** to prevent issues with reading/plotting data.

#### 3. SME from a VisiumHD Directory

VisiumHD bins are much smaller and far more numerous than standard Visium spots (often >100k bins per sample versus a few thousand spots), so there are two practical differences from Section 2 above: load10X() is pointed at the square_016um/ (or similar bin-size) subdirectory of the VisiumHD output rather than the top-level directory, and good_gene_threshold (the minimum number of non-zero spots/bins a gene must have to be kept – see the **CRITICAL STEP** note in Section 4 below) is raised accordingly, since a gene with the same absolute number of non-zero bins is relatively rarer across a much larger bin count. This exact call is reused as-is to build the directed-SpaceMarkers SME in Procedure 2.

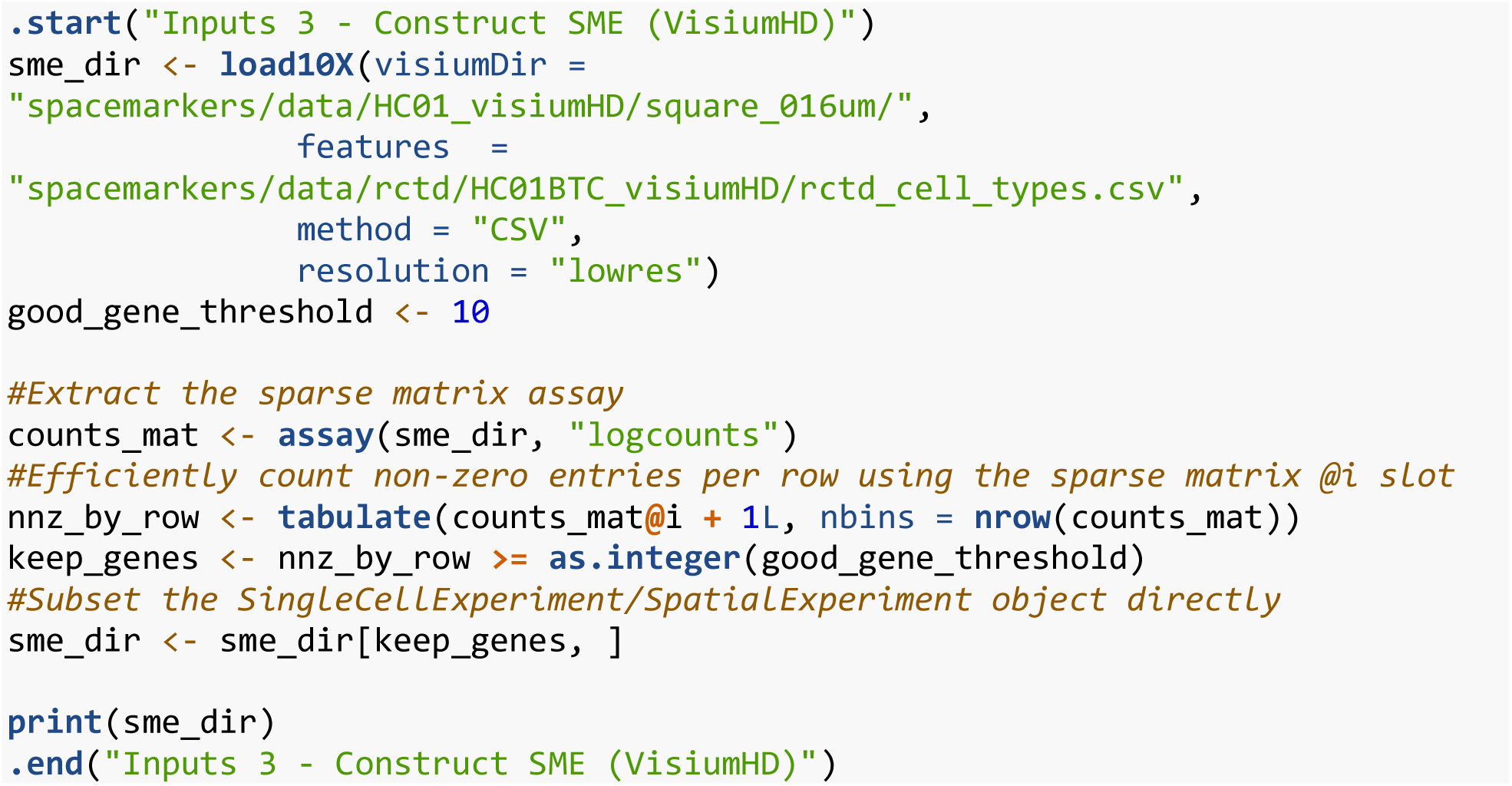

**NOTE** This is the same VisiumHD sample and construction logic Procedure 2 uses (and Procedure 3 builds on, via the segmented representation) – it’s repeated here purely as a second, concrete example of the directory structure and load10X() call for VisiumHD specifically.

**? TROUBLESHOOTING** If you dont have standard 10x Visium or Visium HD inputs, you may have to take a different approach constructing the SpaceMarkersExperiment object. The expected structure of the visiumDir folder is a .h5 file containing the raw counts matrix and ./spatial folder containing a tissue positions .csv or .parquet for HD.

Below we show how to create an SME from Seurat, Anndata and SpatialExperiment

#### 4. SME from Seurat

##### A. SpaceMarkersExperiment object

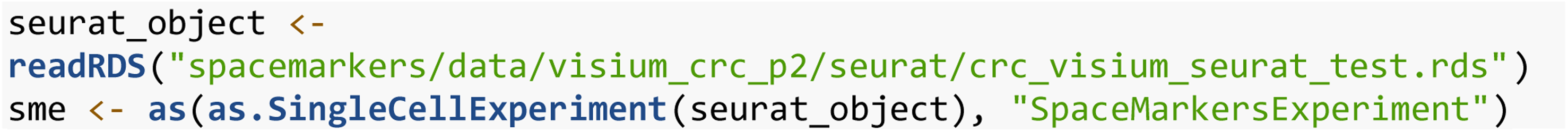

##### B. Spatial Features from Seurat

The spatially varying features or spatial patterns as we call it are descriptions of the cellular state/cell type content per barcode and can come from dimensionality reduction methods,image segmentation or spot deconvolution.

The spatial patterns for Seurat may be stored in the metadata or in an assay.

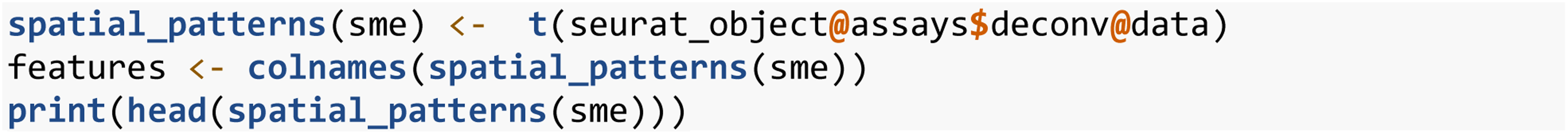

##### C. optParams from Seurat

For each of the cellular representations highlighted in 4.B, a matrix is constructed called optParams which includes: - Spot radius/kernel width to determine the extent of smoothing based on a gaussian kernel to capture spatial influences - Threshold to estimate the outliers of a cellular pattern or influence from the mean of the gaussin kernal plus this threshold times the standard deviation

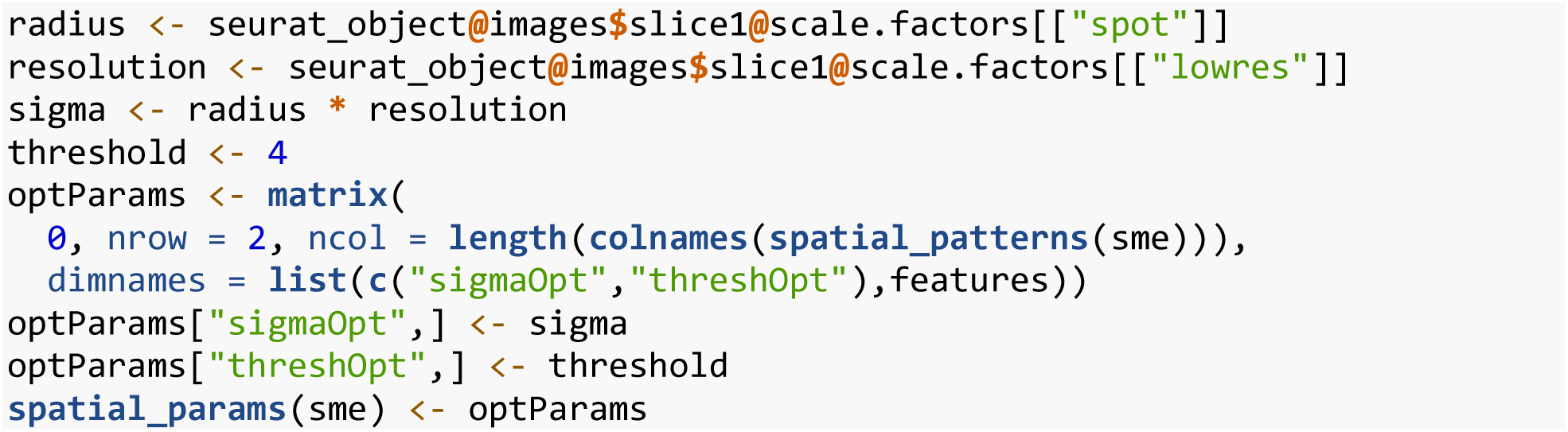

##### D. Spatial Coordinates and Image from Seurat

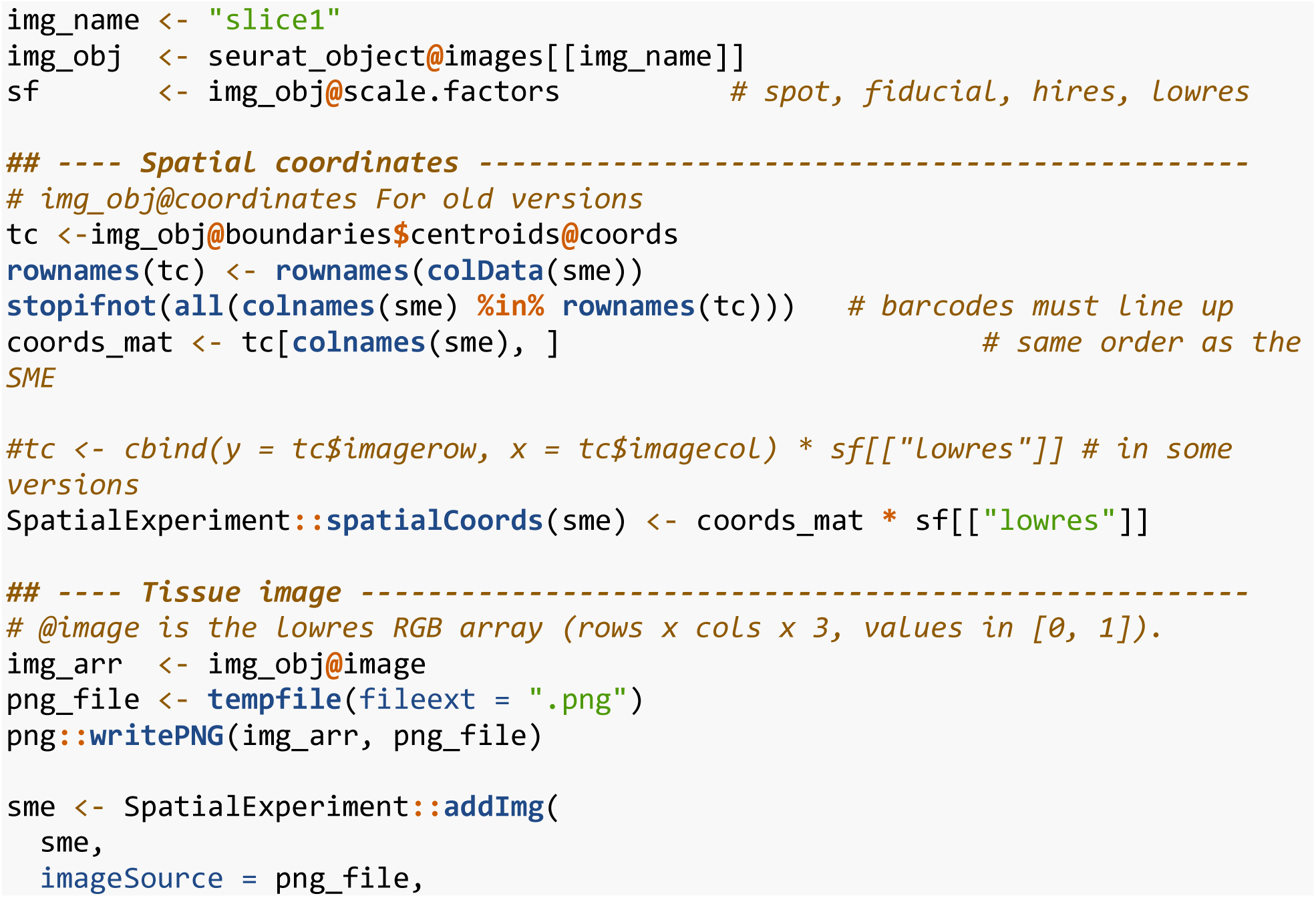
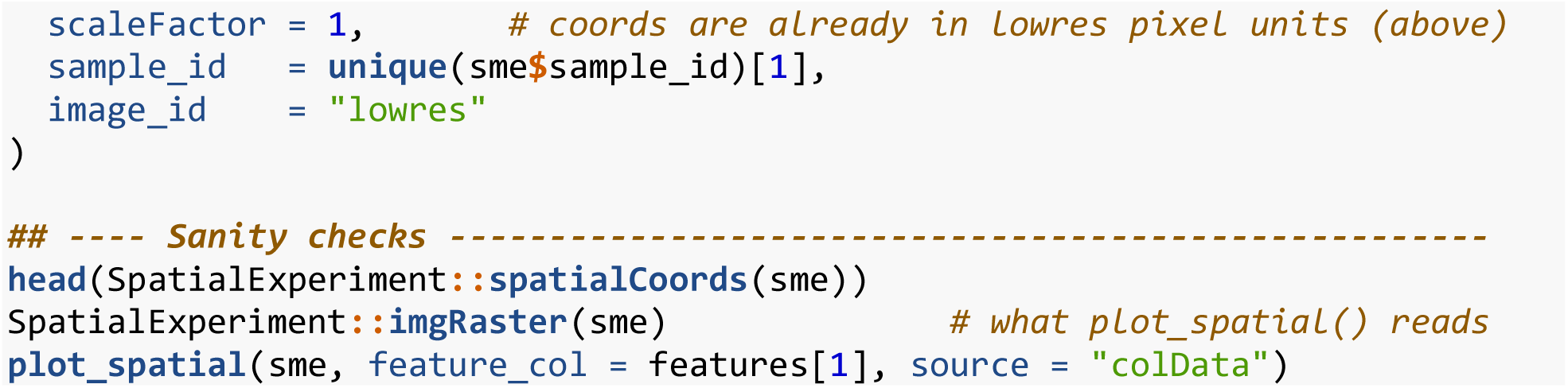

#### 5. SME from AnnData

##### A. SpaceMarkersExperiment object

We have a wrapper function that reads an anndata object and converts it into a SME object. It needs one of two reader packages:

- **anndataR + rhdf5 (recommended).** Pure R, no Python required. Install with BiocManager::install(“anndataR”) and BiocManager::install(“rhdf5”). Both are required: with anndataR alone, reading fails with HDF5AnnData requires the rhdf5 package.
- **zellkonverter.** Needs a working Python environment, which reticulate builds on first use. This can fail on machines without a compiler toolchain (for example HPC compute nodes), and the error message then suggests switching to anndataR.

By default (reader = “auto”) load_anndata() uses anndataR when it is installed and falls back to zellkonverter. Use load_anndata(file, reader = “anndataR”) to force it.

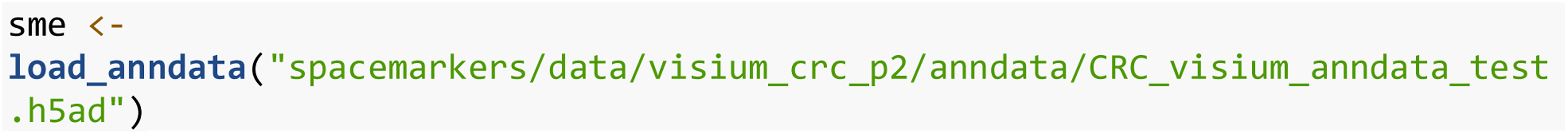

The test file holds expression, coordinates and scale factors but no cell-type patterns, so load_anndata() warns that it failed to add spot_diameter_fullres from the AnnData metadata. This is expected here: spatial parameters can only be built once patterns exist, and we set them in 5.B.

A file that carries its own patterns (stored in uns/cell_type_composition) is picked up automatically and needs neither the warning nor the next chunk. This matters for Procedure 4, which does not use the features CSV for .h5ad input, so an AnnData file given to the Nextflow workflow must contain its patterns. For this test file we attach the RCTD cell-type weights ourselves. All 400 spots are present in the features CSV.

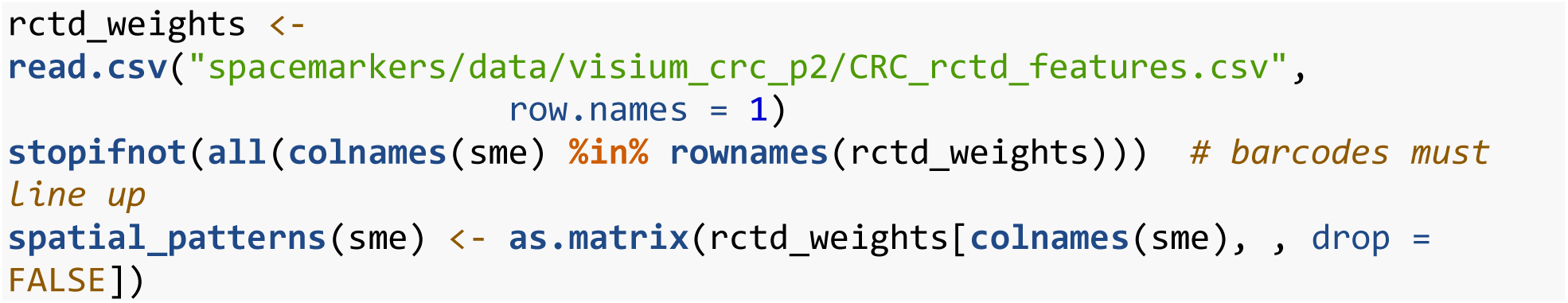
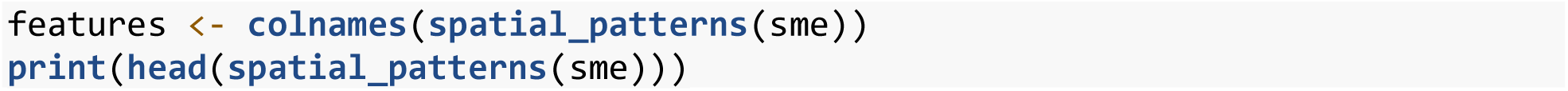

##### B. Spatial features and optParams

The spatial patterns were attached in 5.A (see 4.B above for the same step from a Seurat object). The optParams for this SpatialExperiment object is stored in the metadata.

**CRITICAL STEP** sigma is the width of the smoothing kernel and must be in the **same units as the spatial coordinates**. load_anndata() keeps the coordinates in full-resolution pixels, so sigma is the full-resolution spot diameter (spot_diameter_fullres) as is. Do not multiply it by tissue_lowres_scalef as in 4.C: that only applies when the coordinates have first been scaled to low-resolution pixels (4.D). Doing so here makes sigma about 127 times too small, smoothing is effectively switched off, and no error is raised. If you rescale the coordinates yourself, scale sigma by the same factor.

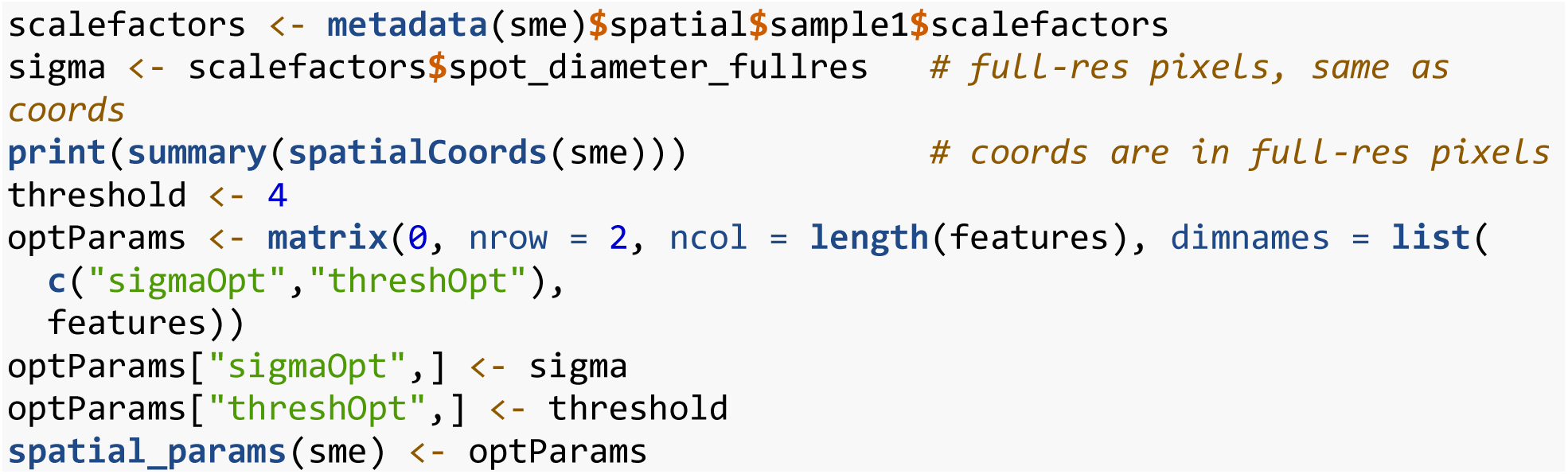

**NOTE** The above step and the one before it also double as a protocol for extracting SpaceMarkers’ inputs from a SpatialExperiment object, since a SpatialExperiment is converted to an AnnData object upon reading in.

#### 6. Load from Visium Directory, with Gene Filtering

**NOTE** Here we switch to a PDAC Non-responder sample^30^. PDAC is notoriously difficult to treat due to it’s immune cold tumor microenvironment (TME). SpaceMarkers will be used to identify the molcecular interactions underlying this lack of response to treatment.

**CRITICAL STEP** The good genes step is recommended to prevent excess zeros from skewing the interacting gene calculations

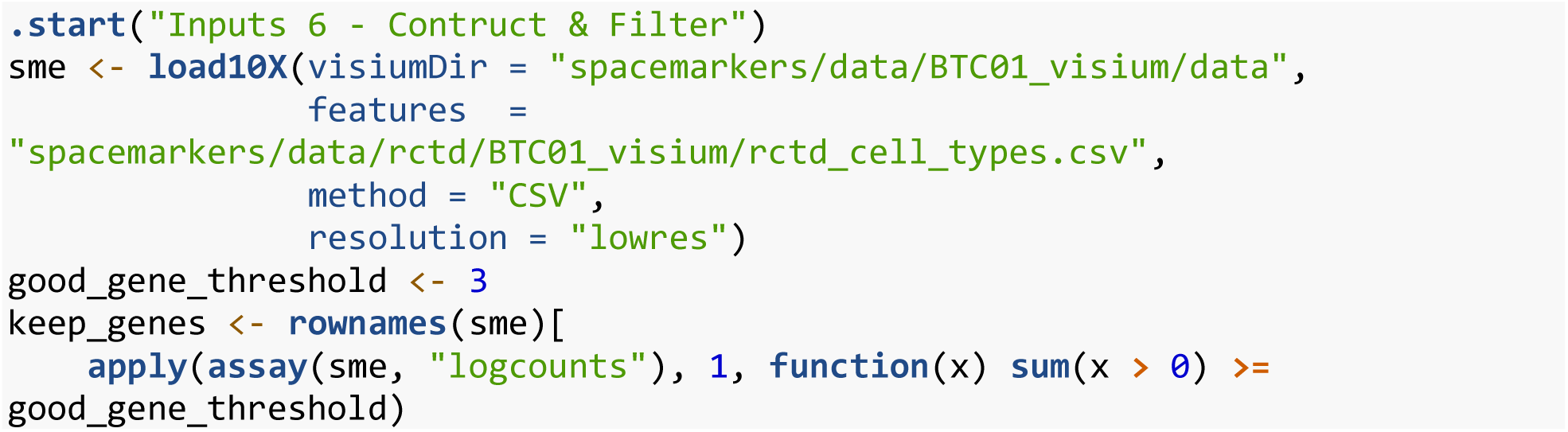
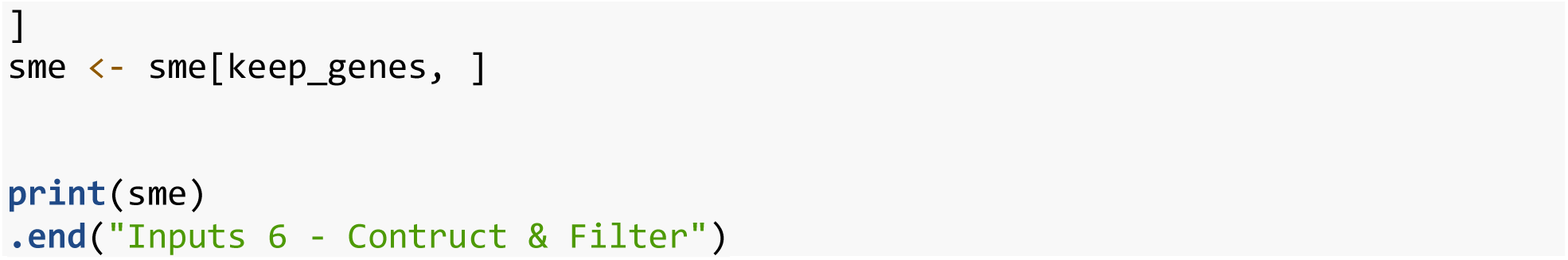

This sme is the PDAC SME that Procedure 1 continues with; see Procedure 1, Section 1 for the (much shorter) reconstruction step that picks up from here.

This completes the SpaceMarkers input-construction reference. Continue to **Procedure 1** for undirected SpaceMarkers.

### Timing Summary

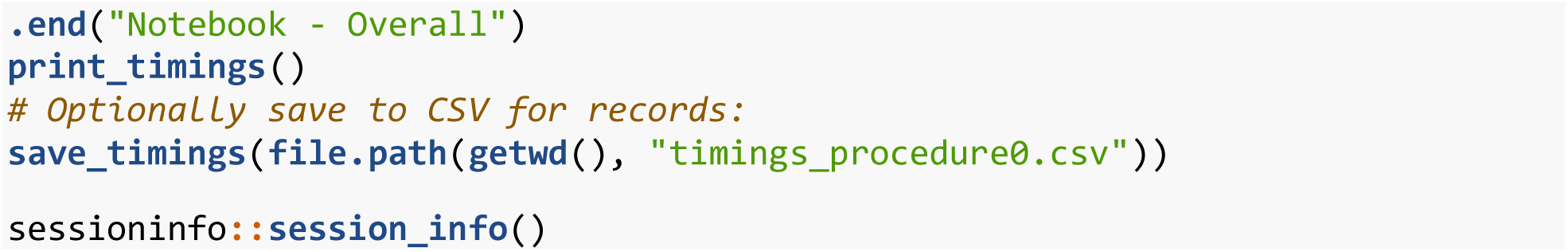

### Procedure 1: Undirected SpaceMarkers

#### About this notebook

This is **Procedure 1** of a six-part SpaceMarkers protocol series (see Procedure 0 for the full series overview and for a reference walkthrough of every way to construct a SpaceMarkersExperiment). Here we run **undirected** SpaceMarkers, which assesses cell-cell colocalization and the genes that are differentially expressed in the overlap between two cell types’ spatial patterns, on a PDAC Visium sample. Directed SpaceMarkers in Procedure 2 uses its own VisiumHD sample and does not depend on any object created here.

This notebook takes about 15 minutes to run end-to-end, dominated by the ∼11 minute undirected SpaceMarkers call in Section 2.A.ii. After running it once you can set eval_arg to FALSE to skip the time-intensive steps and read the saved output back from file instead.

**MEMORY REQUIREMENT** Plan for about **32 GB of RAM** when running Section 2.A.ii with workers = 5. On a 4,269-spot Visium sample the session peaked at about 29 GB, and memory grows with the number of workers because each forked worker holds its own copy of the data. Sections 2.A.i and 2.A.ii each run the full pipeline, and the object from 2.A.i stays in memory while 2.A.ii runs, so run only one of them or rm(sme_ud) between them. If the job is limited to 24 GB or less, the workers are killed without a clear message and R reports mccollect: 2 parallel jobs did not deliver results followed by wrong args for environment subassignment. This is an out-of-memory failure: request more memory or lower workers.

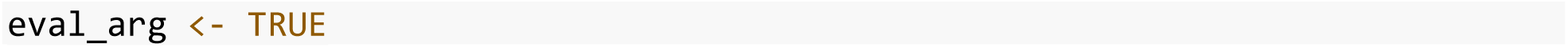

### Equipment Setup

#### Installation

The Bioconductor release of SpaceMarkers can be installed in the following way:

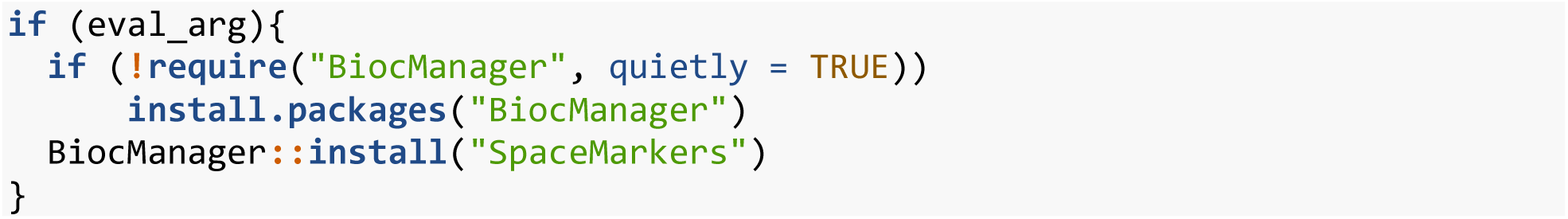

The latest version of SpaceMarkers can be installed from GitHub:

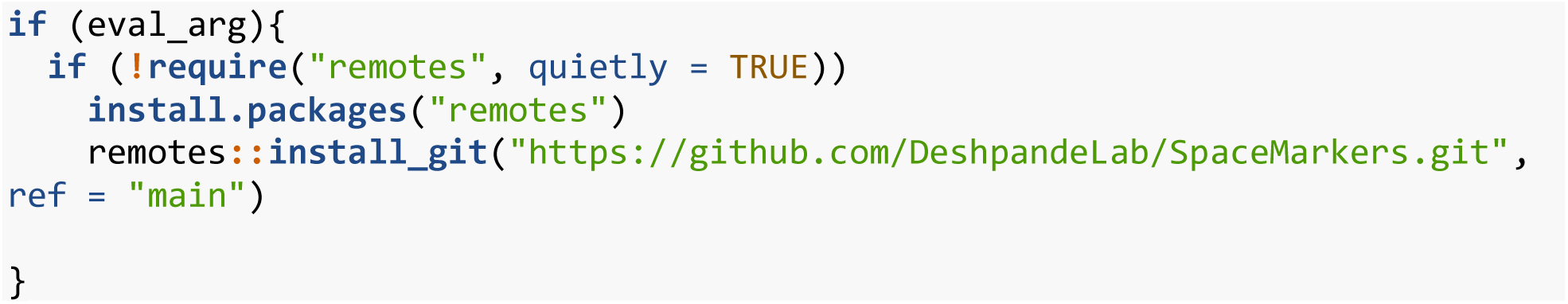

#### Load Package

The following packages can be used to better facilitate analyses with SpaceMarkers

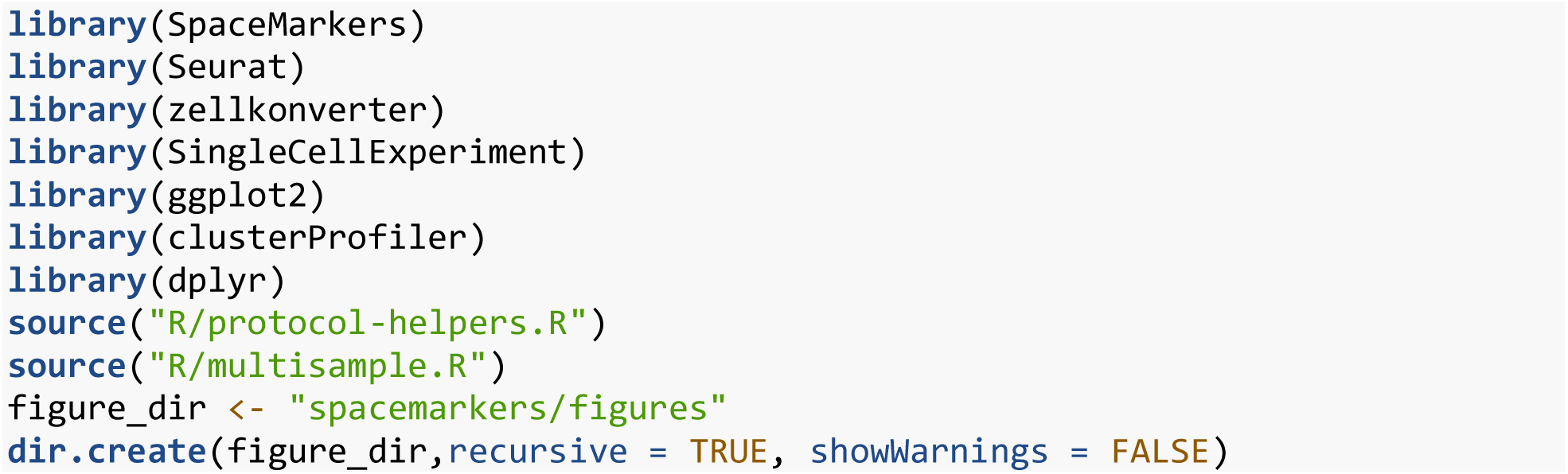

This next function allows us to time each step in the protocol and save it to a file

### Procedure 1

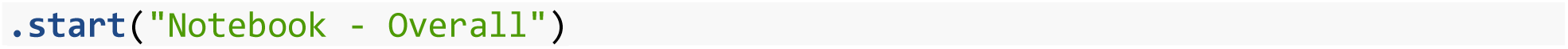

#### 1. SpaceMarkers Inputs

See **Procedure 0** for a full walkthrough of SpaceMarkers input construction – the expected 10x directory structure, and how to build a SpaceMarkersExperiment (SME) from a Visium or VisiumHD directory, or from an existing Seurat, AnnData, or SpatialExperiment object.

##### A. Reconstruct the PDAC SME

Here we just rebuild the PDAC SME that the rest of this notebook analyzes, using a PDAC Non-responder sample^9^ from Forjaz, A. et al 2026^30^.

**NOTE** PDAC is notoriously difficult to treat due to its immune cold tumor microenvironment (TME). SpaceMarkers will be used to identify the molecular interactions underlying this lack of response to treatment.

**CRITICAL STEP** The good genes step is recommended to prevent excess zeros from skewing the interacting gene calculations

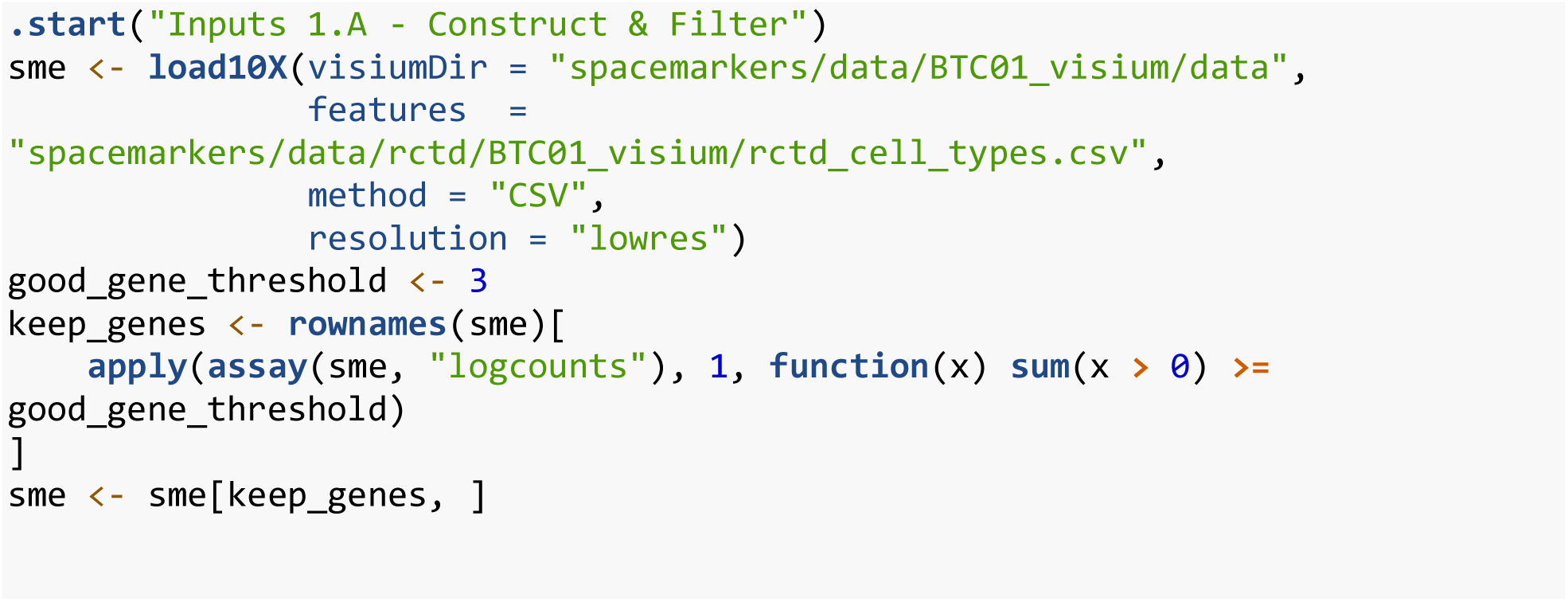

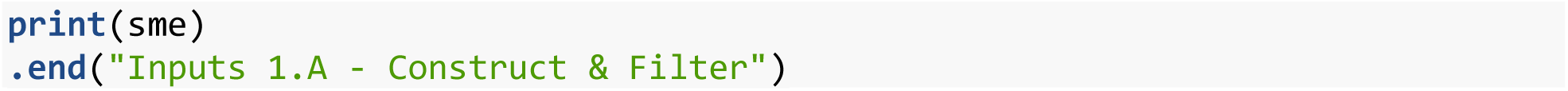

#### 2. Undirected SpaceMarkers

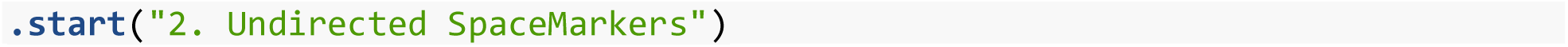

The entire SpaceMarkers workflow can be run in a single line of code from the SME object.

##### 2.A.i

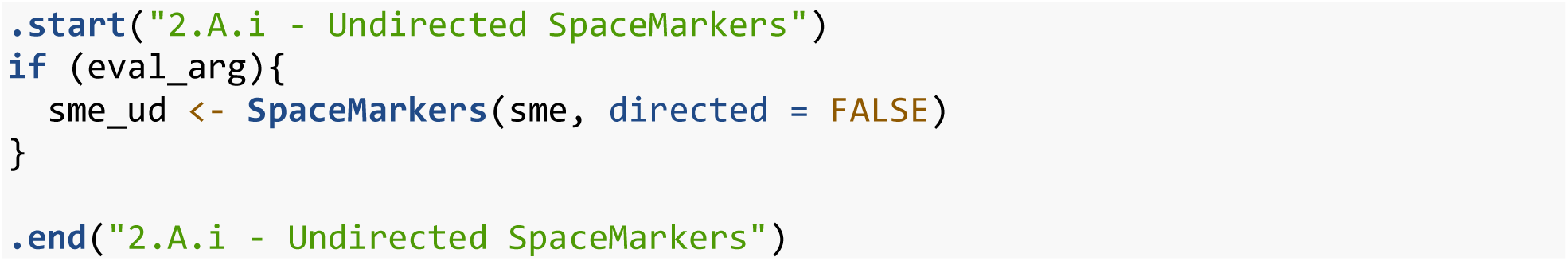

For more control of the parameters, the user can use the SME object to pipe each step of the pipeline in a single call.

##### 2.A.ii Undirected SpaceMarkers from SME

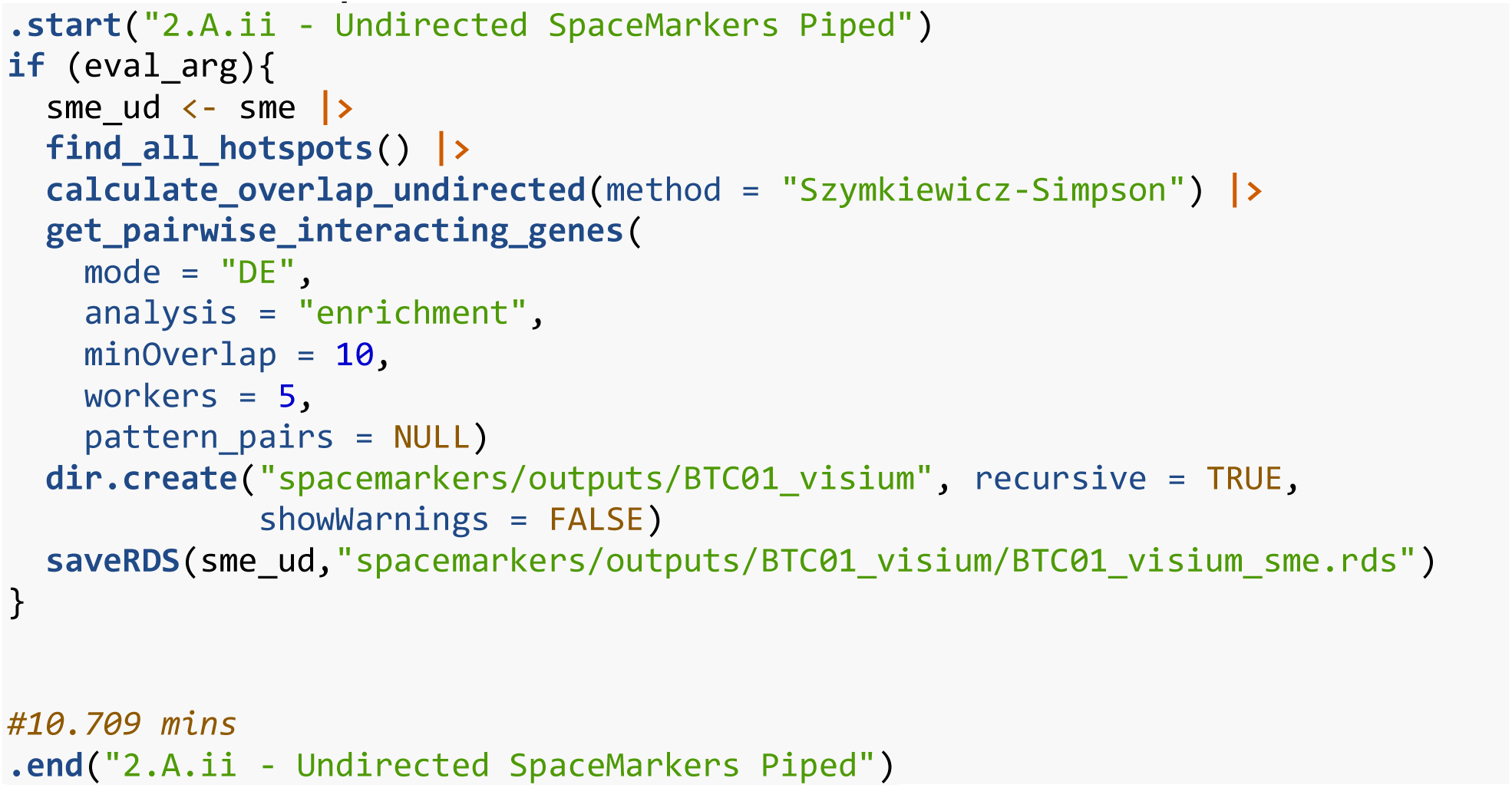

**PAUSE POINT** Due to the timing of this step, saving the output at this point is advised Now we will assess the SME structure

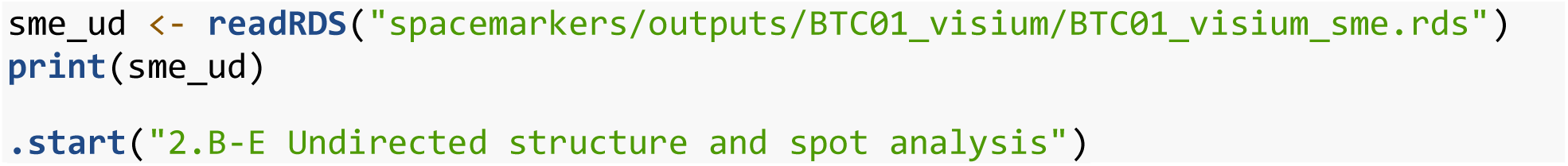

##### 2.B Undirected results summary

The interactions slot provides a spot level summary of patterns that overlap and a gene level summary of differential expression between overlapping (interaction) regions and exclusive regions. You can assess all putative cell-cell interactions below

###### 2.B.i. View pairwise interactions

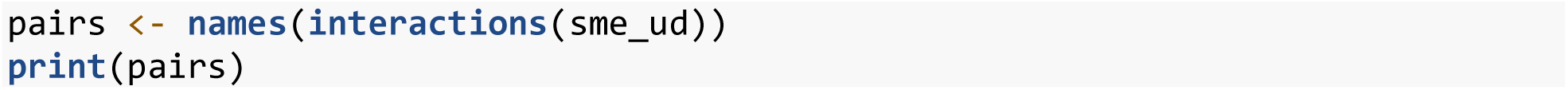

###### 2.B.ii interactions() call structure

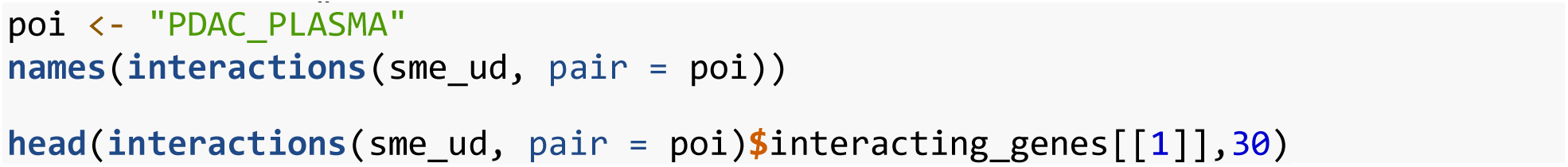

##### 2.C Pattern Hotspot detection

The find_all_hotspots() uses the cellular weights to identify spots where a cell type is both affecting it’s neighbors and abundant above background. Internally, the influence is calculated based on a Gaussian kernel smoothed by sigma from optParams. The hotspot is determined from the threshold entry of optParamas after null samples are generated based on the influence distribution.

###### i. Hotspot calling

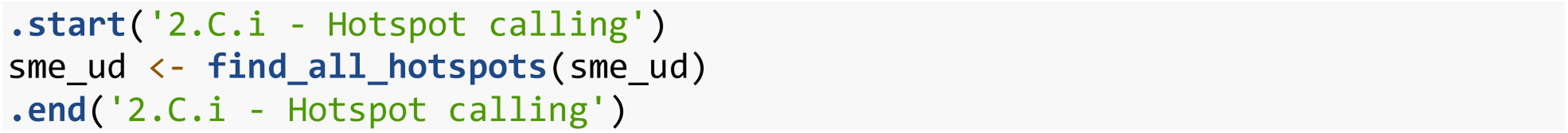

###### ii. View hotspot object

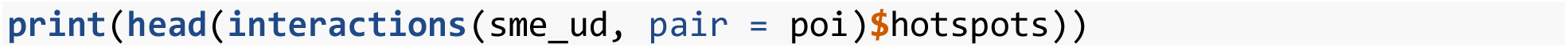

##### 2.D Quantifying overlap

The degree of overlap was calculated for each pair of hotspots from calculate_overlap_undirected. The specific method used to quantify overlap can be specified from the method parameter as seen in 2.A.ii. This can be visualized below:

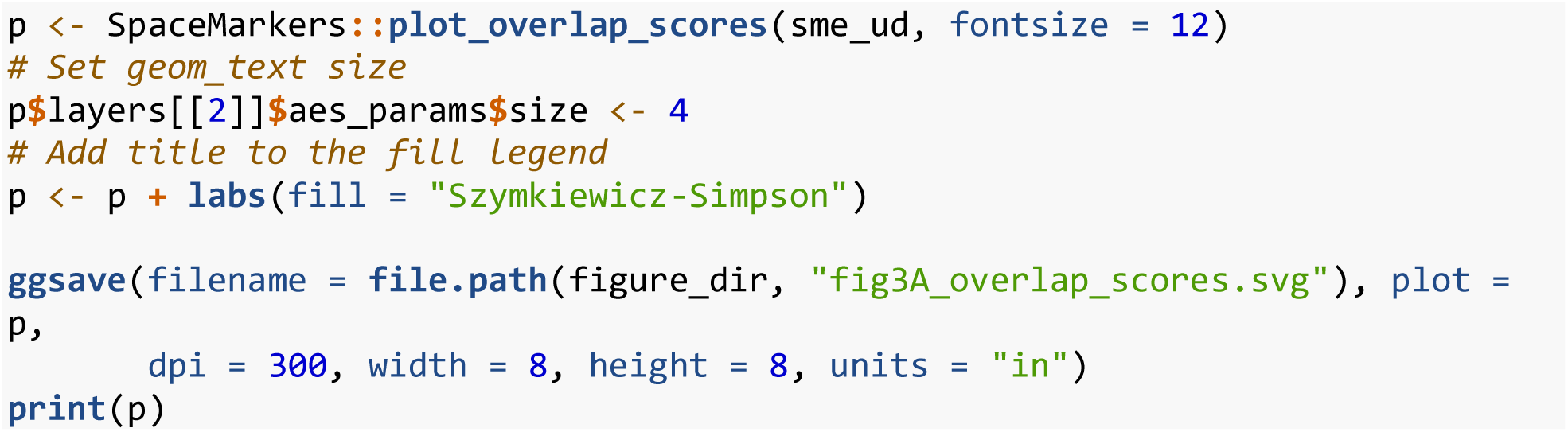

**Interpretation of Figure 3a: spatial overlap.** The overlap scores help prioritize cell-type pairs for gene-level analysis. In this PDAC non-responder section, PDAC has its highest pairwise overlap with cycling myeloid hotspots (Szymkiewicz-Simpson score = 0.46), compared with 0.30 for cycling T/NK, 0.21 for fibroblasts and 0.17 for myeloid hotspots. Thus, cycling myeloid is the most spatially overlapping partner of PDAC among the patterns shown, even though the overlap is incomplete. The score is the shared hotspot area relative to the smaller hotspot set; it is not the fraction of all PDAC cells in contact with cycling myeloid cells.

##### 2.E Visualize Hotspots

###### i. Visualize pattern weights

The pattern weights confirm that PDAC is abundant throughout the sample and can be visualized with the plot_spatial function

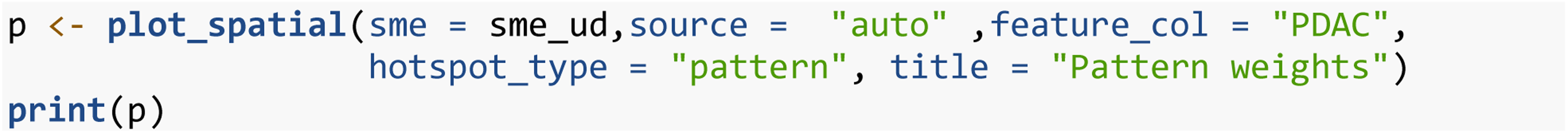

###### ii. Visualize pattern hotspots

The discretized hotspots can also be visualized by setting source, i.e the slot in the SME object to hotspots

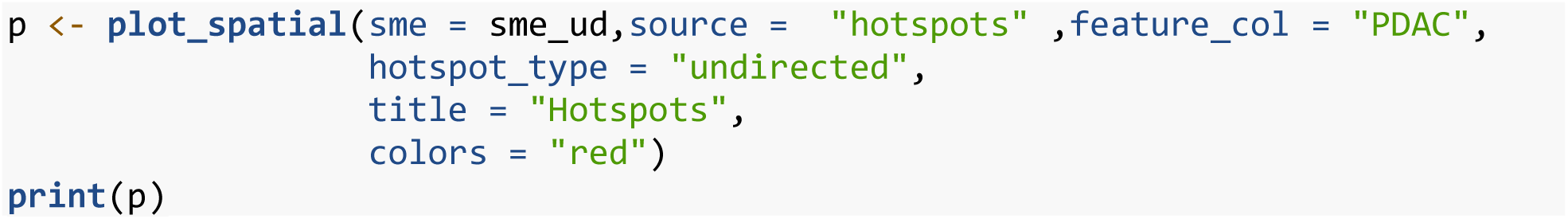

###### iii. Visualize cell interaction

Now we can visualize the cell type with the highest overlap score with PDAC, the cycling myeloid cells

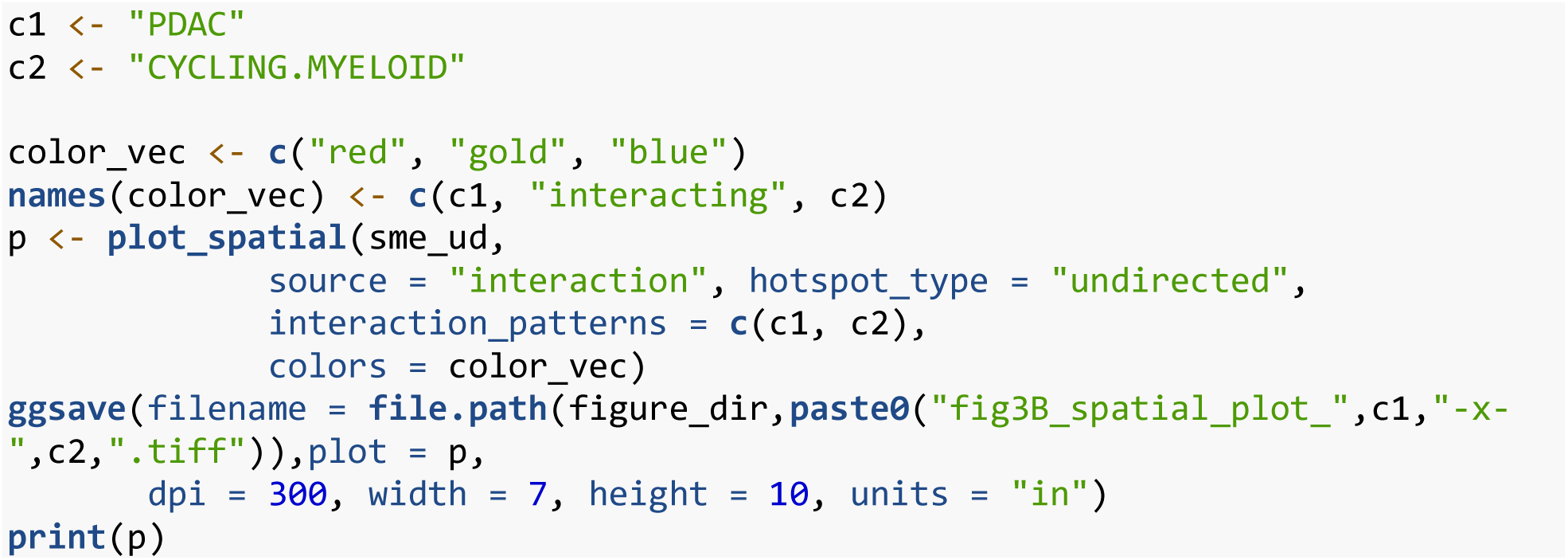

**Interpretation of Figure 3b: localized overlap regions.** The yellow represents where both cycling myeloid and PDAC colocalize. The blue and red represent where cycling myeloid only and PDAC only are present respectively for this interaction.

**NOTE** These are 55 micron spots meaning that there may be other cell types present. When we say only this cell type is present we are evaluating it in relation to the other cell type we are assessing. However, the fact that this is a hotspot means that the cell type is abundant relative to others.

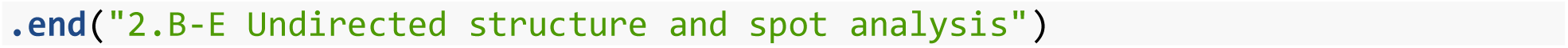

#### 3. Ranking Interacting Genes

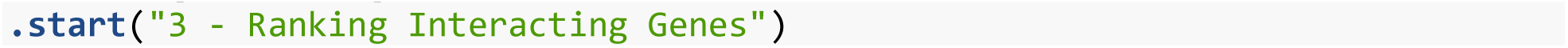

Next we want to assess the genes that may be potential drivers of non-response for the interactions highlighted above. The summary stats for these interacting genes for undirected SpaceMarkers can be accessed as follows:

##### A.i Interacting genes for a pair

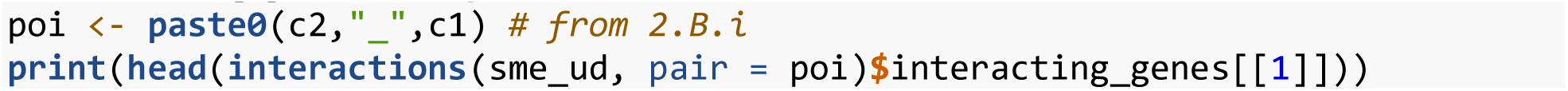

This tells us that the top 5 genes identified in spots of PDAC and cycling myeloid colocalization are HIST1H1B, CDK1, ANLN, MYBL2 and TYMS. The table is sorted by the SpaceMarkersMetric or what we refer to as the Interaction Marker score, which is obtained from the Dunn’s statistic as seen in Eq.1. These genes suggest that these myeloid cells are promoting a tumor supportive niche and promoting PDAC progression through the cell cycle.

##### A.ii. IMscores

To get more insights into other genes that may be contributing to this tumor supressive environment we can We can summarize and visualize the top IMscores across all putative interactiions for PDAC

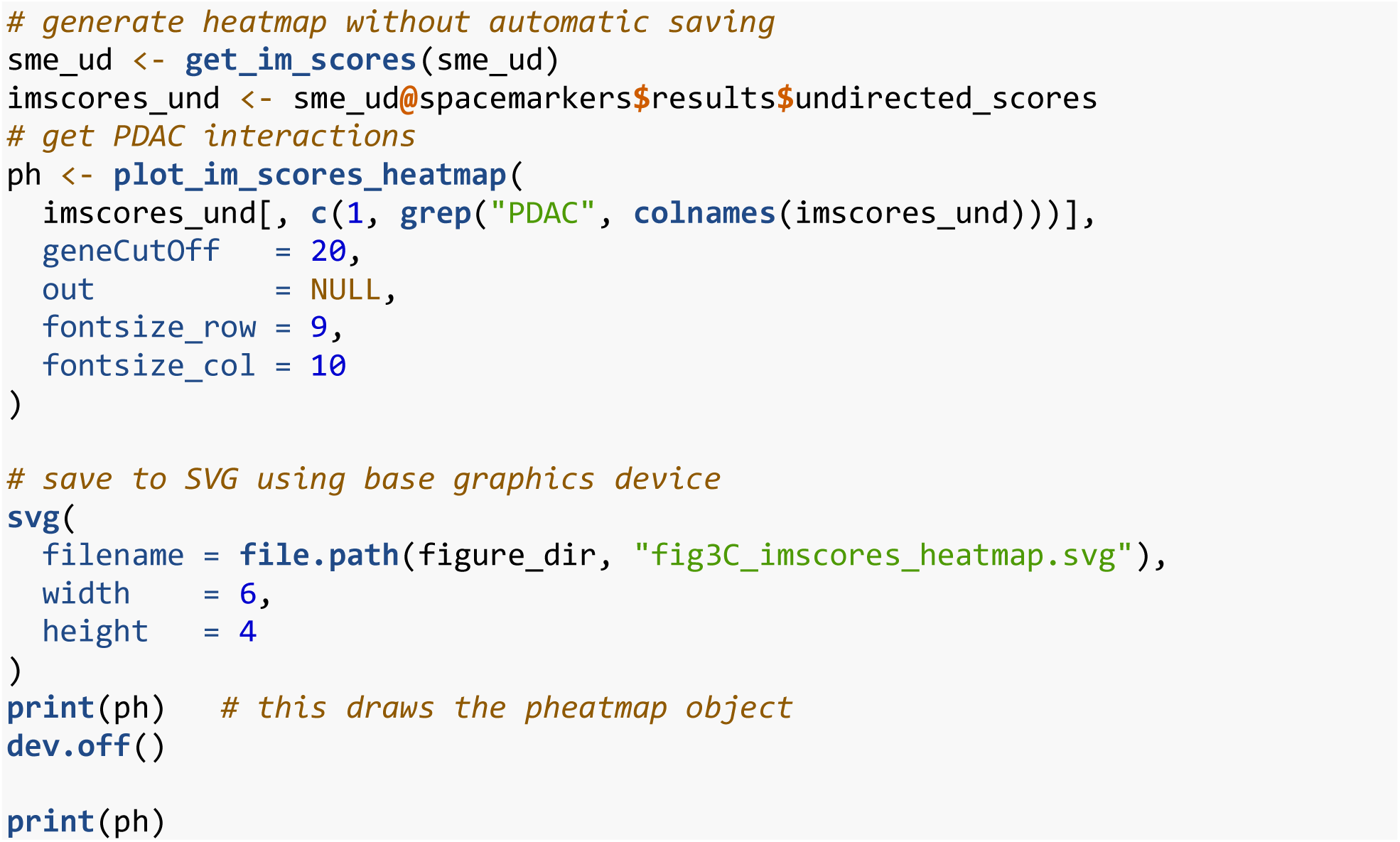

**Interpretation of Figure 3c: distinct interface-associated programs.** The heatmap separates several expression programs across PDAC overlap regions. PDAC-cycling myeloid and PDAC-cycling T/NK regions have high IMscores for cell-cycle-associated genes, including CDK1, ANLN, MKI67 and TPX2. In contrast, PDAC-myeloid regions show high scores for genes including SPP1, LGALS1, APOC1 and CD68, while PDAC-fibroblast regions show a distinct matrix-associated program including COL1A1, COL1A2 and FN1. This indicates that different spatial partners are associated with different molecular programs at PDAC interfaces. SPP1 enrichment is most evident in the PDAC-myeloid and has been shown to promote a mesenchymal cell fate for PDAC and is enriched in late stages of the disease.

##### 3.B Interacting gene expression

###### i. Define interacting spots

Across all the PDAC interactions, the PDAC-myeloid interaction produces the highest expressed genes at their interface. We can visualize the expression of these genes to confirm that the genes are indeed expressed at higher levels at the tumor-myeloid interacting region, relative to exclusive regions.

**? TROUBLESHOOTING** It is important to maintain the naming convention as seen in step 2.B.i. For example PDAC_MYELOID would throw an error if referenced from the SME object but MYELOID_PDAC will not.

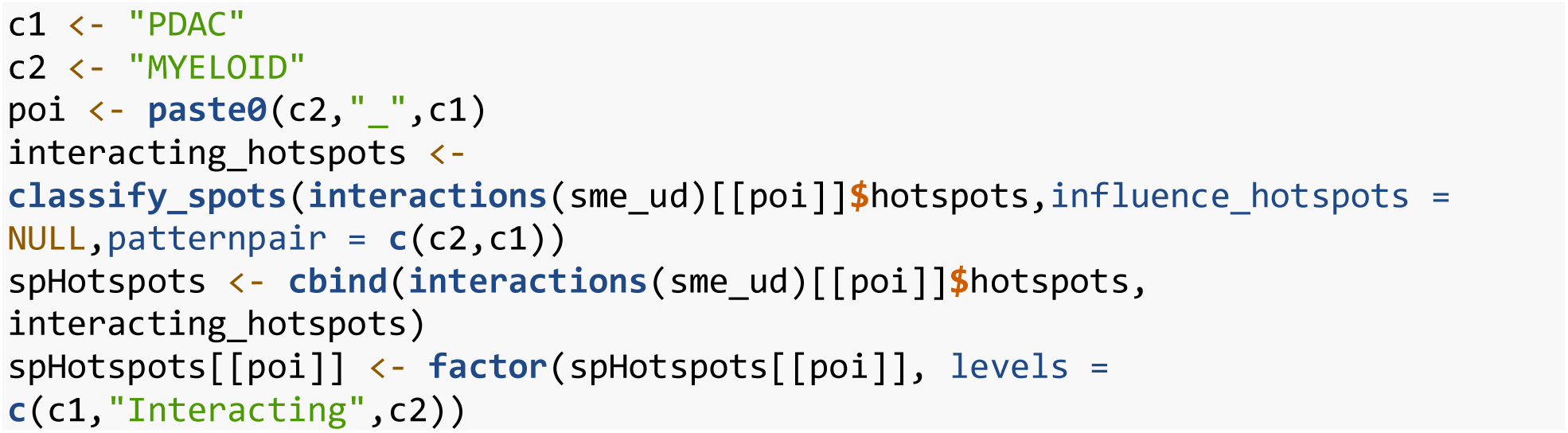

###### ii. Extract top genes

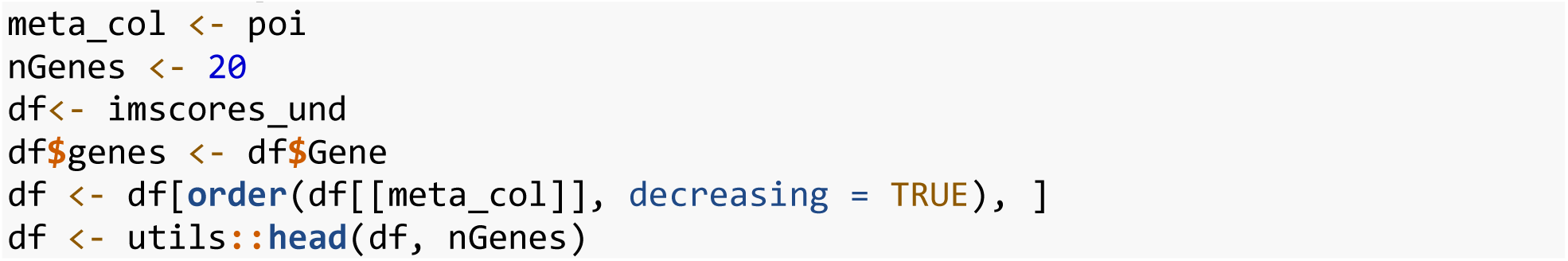

###### iii. Visualize Expression

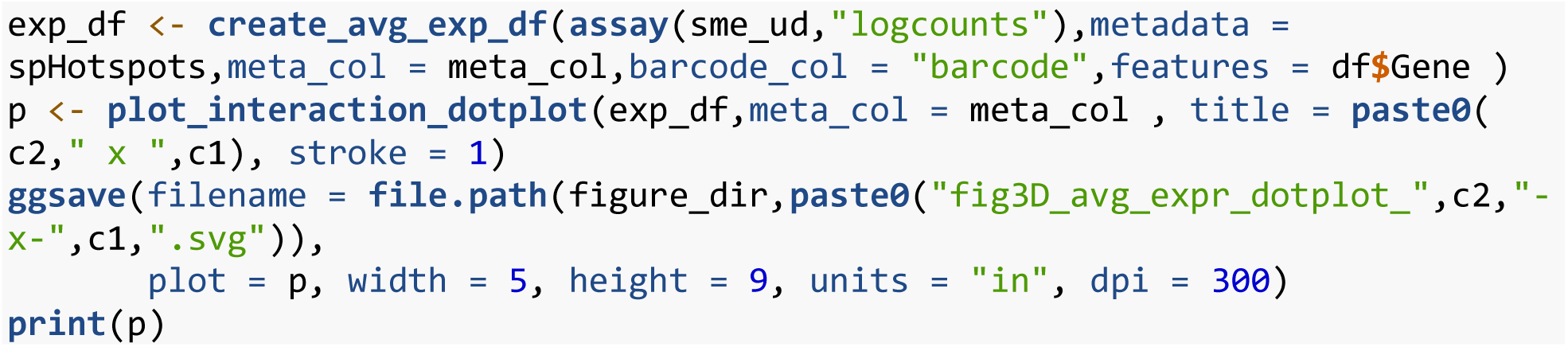

**Interpretation of Figure 3d: expression at the PDAC-myeloid interface.** SPP1 and LGALS1 show higher average expression in shared PDAC-myeloid hotspots than in either non-overlapping hotspot group, supporting their localization to the overlap region. Several myeloid-associated genes, including CD68 and TREM2, also show prominent expression there. The dot sizes indicate the percentage of expressing spots, while the colors show average expression. These observations complement the IMscore ranking, but mixed spot composition means they cannot assign the transcripts specifically to PDAC or myeloid cells. This panel concerns the myeloid interface, not the cycling myeloid interface.

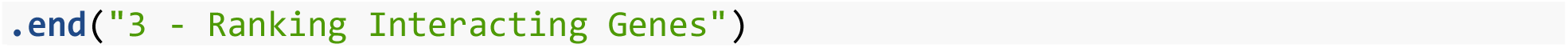

#### 4. Gene set enrichment analysis (GSEA)

Figure 3a-d highlights distinct molecular programs at PDAC overlap regions with cycling myeloid, myeloid and fibroblast patterns. We use the IMscores to rank genes for pathway enrichment analysis and compare these interfaces.

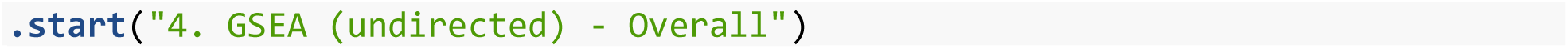

##### A. Load external pathway database

The gmt files of pathway databases such as Gene Ontology, Reactome or Hallmark can be loaded with clusterProfiler and converted to a list of pathways with corresponding genes.

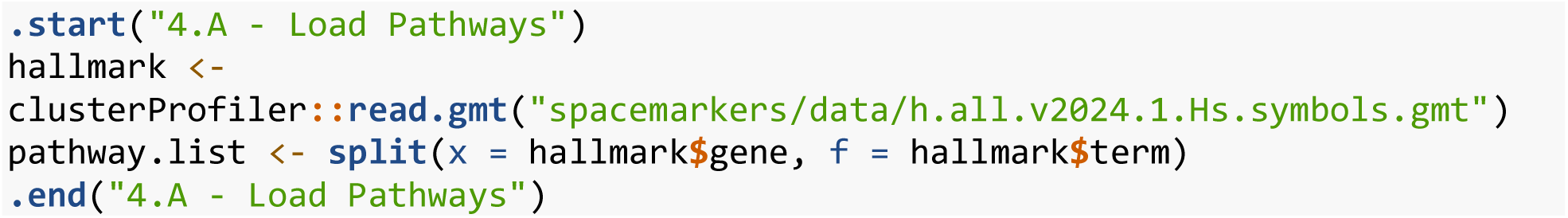

##### B. Find enriched pathways

The fgsea packaged is utilized in the get_enriched_pathways below to find gene sets with enrichment of interacting genes for specified cell type pairs.

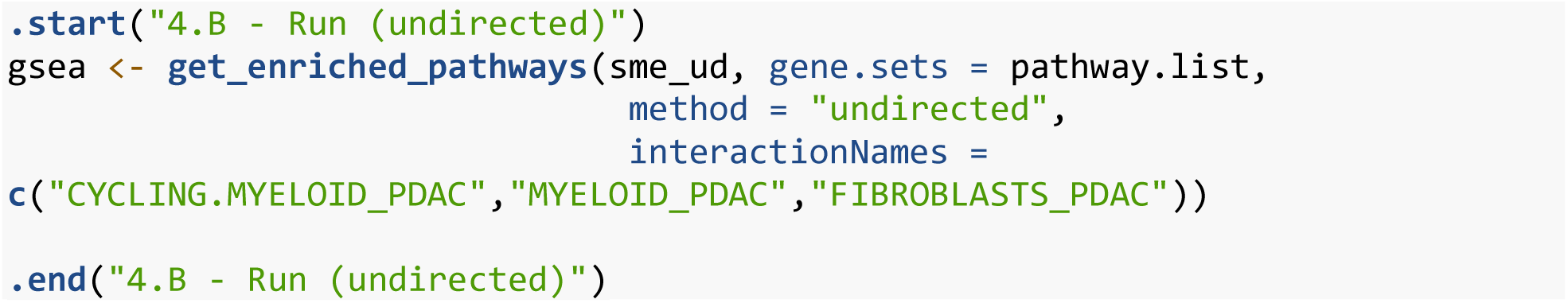

##### C. Visualize

The adjusted p-value along with the ratio of leading edge genes to the number of genes in the pathway can be visualized on a dot plot for multiple interactions.

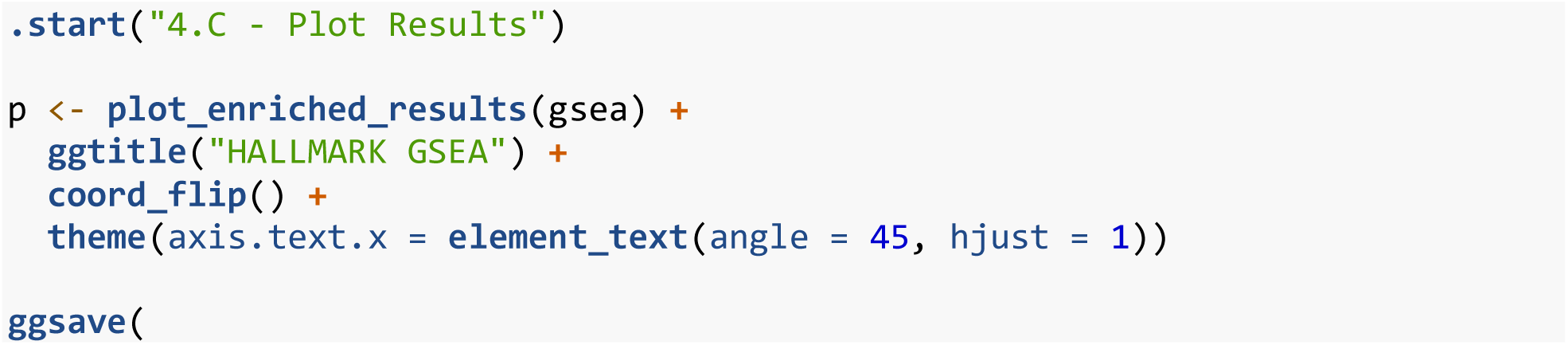
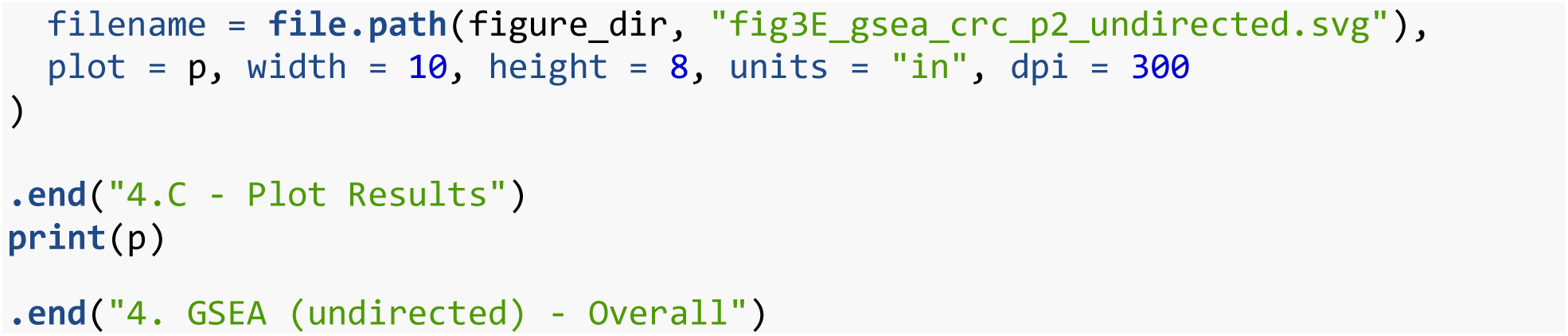

**Interpretation of Figure 3e: pathway patterns across interfaces.** The PDAC-cycling myeloid overlap shows low adjusted p-values for E2F targets and G2M checkpoint, consistent with the cell-cycle gene program in Figure 3c. Epithelial-mesenchymal transition, TNF-alpha signaling via NF-kappa-B, allograft rejection and hypoxia also show low adjusted p-values in this row. The PDAC-myeloid and PDAC-fibroblast rows have different pathway profiles, reinforcing that molecular programs vary with the spatial partner.

Taken together, Figure 3 identifies a localized, cell-cycle-associated program where PDAC and cycling myeloid patterns overlap, alongside a distinct SPP1/LGALS1-associated program at PDAC-myeloid interfaces. Undirected SpaceMarkers links molecular programs to spatial overlap but does not assign signaling direction. These findings apply to the tissue section analyzed; reproducibility and association with treatment response require comparisons across samples and response groups.

This completes undirected SpaceMarkers. Continue to **Procedure 2** for the directed (ligand-receptor) analysis on a VisiumHD sample.

### Timing Summary

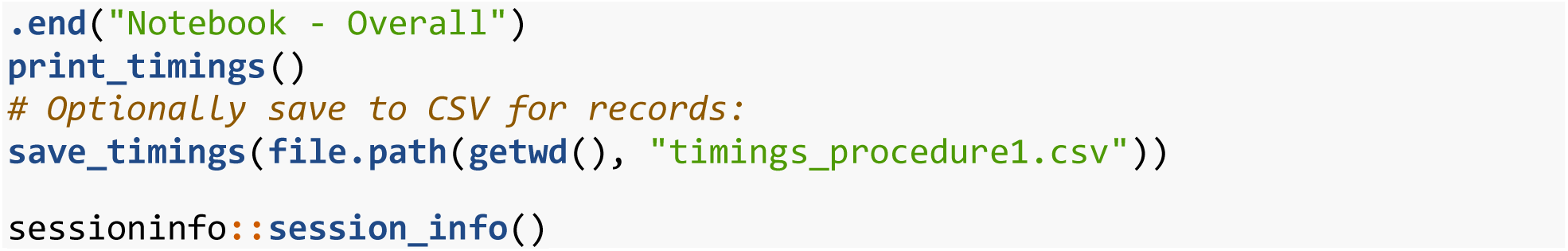

### Procedure 2: Directed SpaceMarkers

#### About this notebook

This is **Procedure 2** of a six-part SpaceMarkers protocol series (see Procedure 0 for the full series overview). Procedure 1 covered **undirected** SpaceMarkers, which only asks *whether* two cell types’ spatial patterns colocalize. Here we run **directed** SpaceMarkers, which additionally asks *which* cell type is producing the signal (the ligand) and *which* is receiving it (the receptor). This lets us orient interactions – e.g. PDAC_near_MYELOID versus MYELOID_near_PDAC – rather than only reporting that two cell types colocalize.

This notebook is self-contained: it constructs its own SpaceMarkersExperiment (SME) object from a fresh VisiumHD sample in Section 1, so it does not depend on the sme/sme_ud objects built in Procedure 1. Directed mode is used here because VisiumHD’s near-single-cell resolution and much higher spot count (∼100k bins) make explicit influence modeling both more informative and, by restricting to the ∼2,000 ligand-receptor genes rather than the whole genome, still computationally tractable.

After running this notebook once you can set eval_arg to FALSE to skip the time-intensive steps and read the saved output back from file instead.

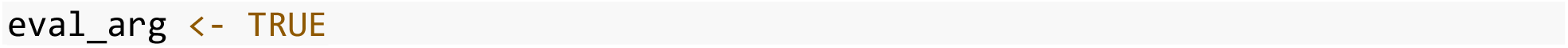

#### Load Package

The following packages can be used to better facilitate analyses with SpaceMarkers

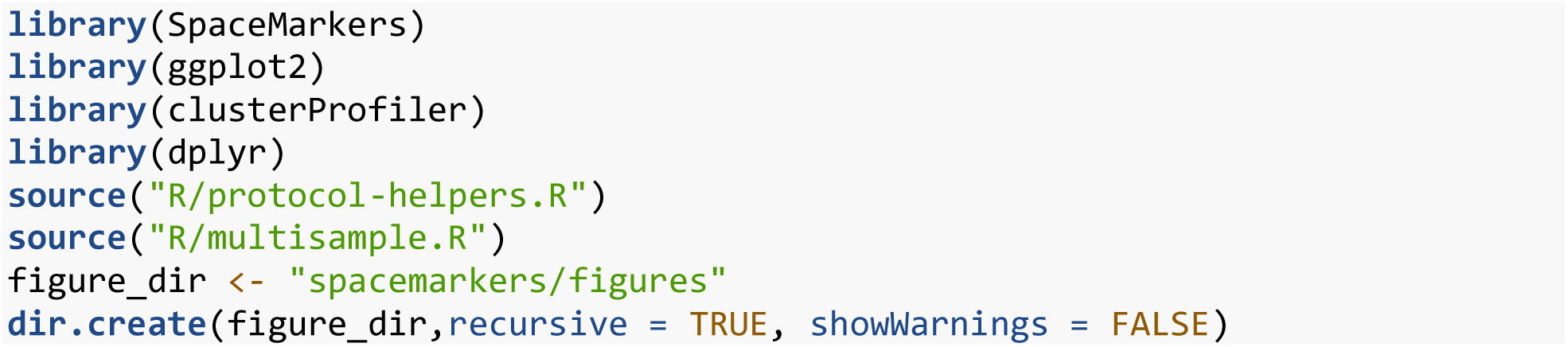

This next function allows us to time each step in the protocol and save it to a file

### Procedure 2

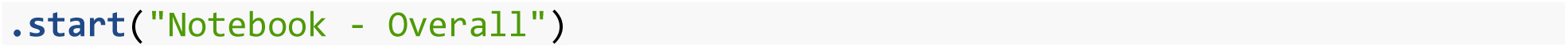

#### 1. SpaceMarkers Inputs (VisiumHD)

We start by constructing a fresh SME object from a Visium HD sample, using the same load10X() helper introduced in Procedure 1. Because Visium HD bins are much smaller than standard Visium spots, there are many more of them per sample, so good_gene_threshold is raised to keep only genes with reasonably non-zero coverage.

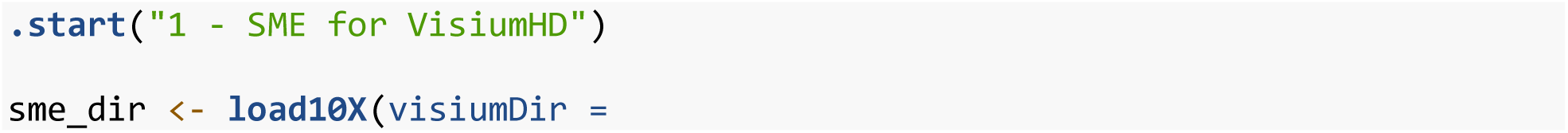
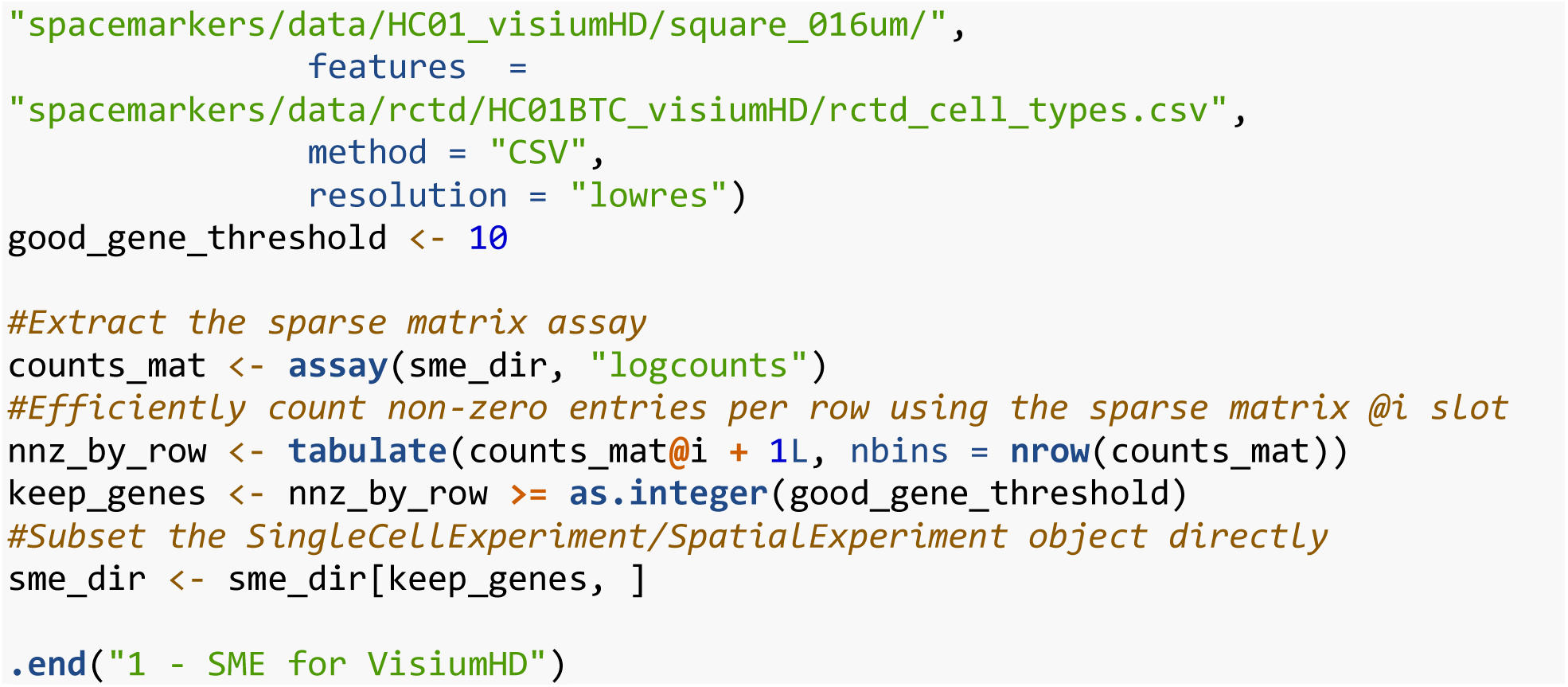

#### 2. Directed SpaceMarkers

In Directed SpaceMarkers the genes are restricted to ligands and receptors and we now identify which ligands go to a receptor on a given cell type. On the spot level we also explicitly quantify influence as this is important in inferring direction of which cell type is the ligand producing cell in an interaction (see the Overview of Protocol in the text).

Currently we use directed mode for VisiumHD as it is closer 2 single cell resolution and it is less computationally expensive operationg on ∼2000 ligands-receptors over > 100k bins over the whole genome

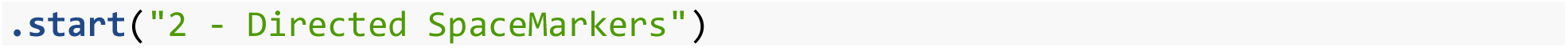

##### 2.A Obtain ligands and receptors

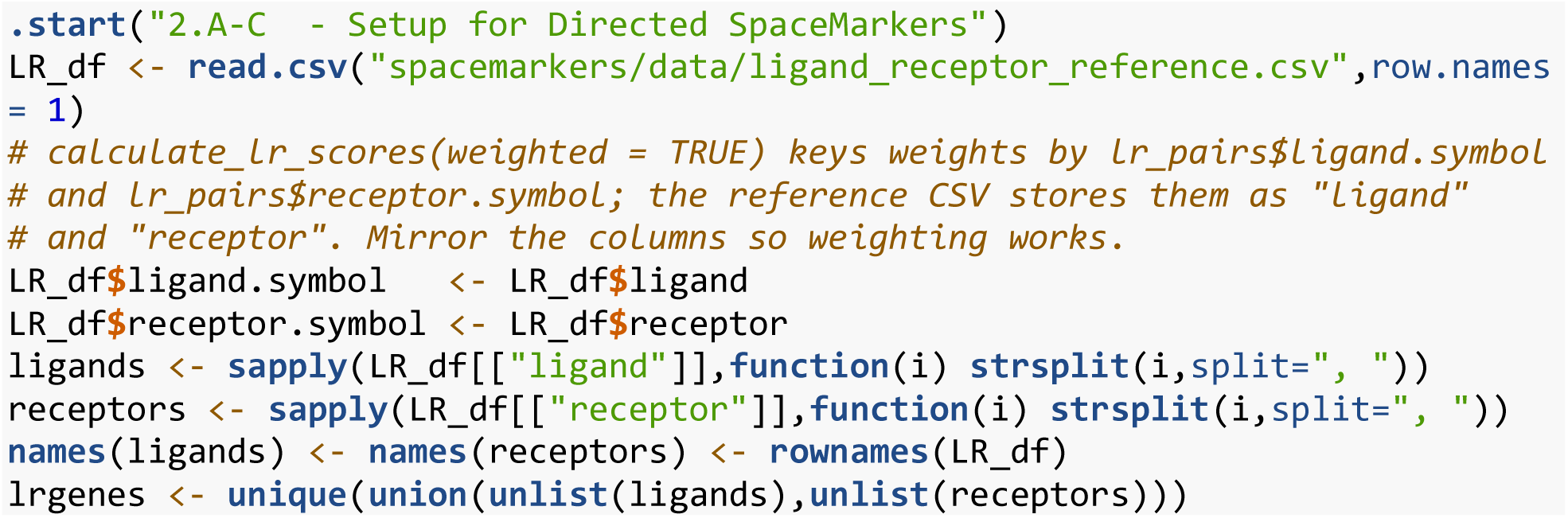

##### 2.B Subset to ligands and receptors

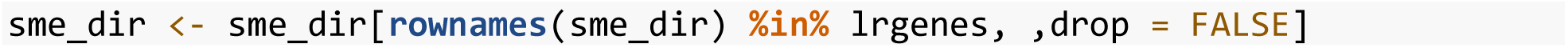

##### 2.C Extract interaction pairs

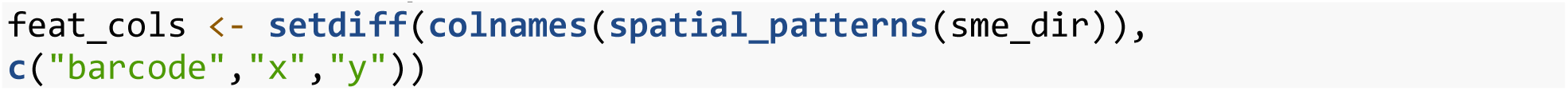
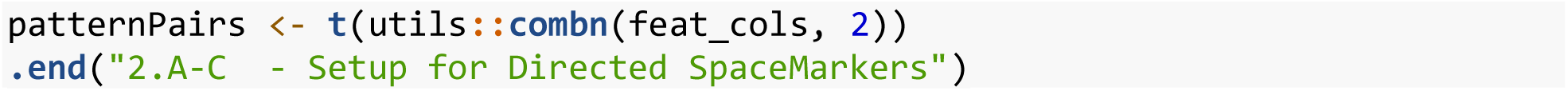

##### 2.D Run Directed SpaceMarkers

One line directed SpaceMarkers

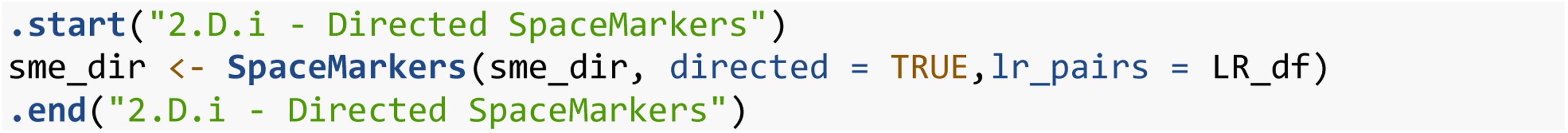

Here is the piped SME object version

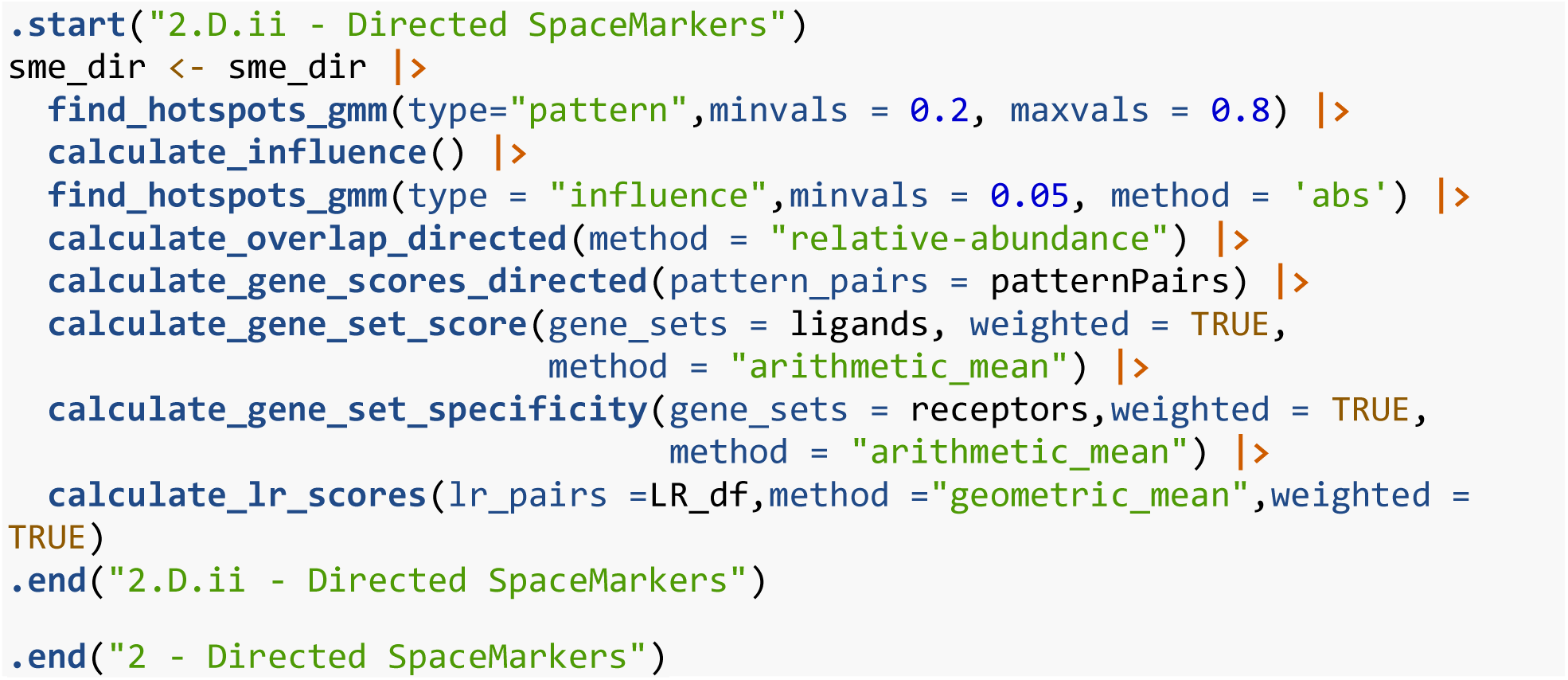

We will break down each of these steps in the following code

#### 3. Influence Hotspots

##### A. View influence map

The patterns are used with the spot coordinates to calculate a distributions of smoothed values for each cell type as described in Procedure 1, Section 2.C. The basis of calculating influence is the assumption that cell types only express certain genes when they are near other cell types, that is, produce ligands. Where as the corresponding receptor is expressed in spots where the interacting cell type is abundant relative to other spots where it is depleted.

Instead of generating hotspots based on NULL sampling from find_all_hotspots() we utilize a gaussian mixture model (GMM) to identify thresholds and classify pattern and influence hotspots with find_hotspots_gmm. If the GMM doesn’t converge on a reasonable value we recommend a minimum value of 0.1 for influence and 0.2 for pattern hotspots to avoid over-classification.

The type argument specifies which slot to apply the thresholds too. The method=‘abs’ takes directly from the pattern/influence values or the thresholds can be determined from the percentiles using method = ‘pct’.

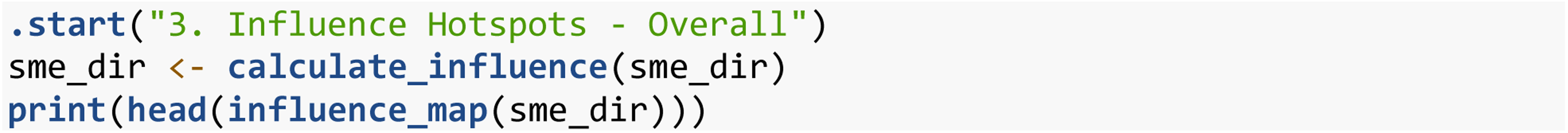

##### B View influence weights

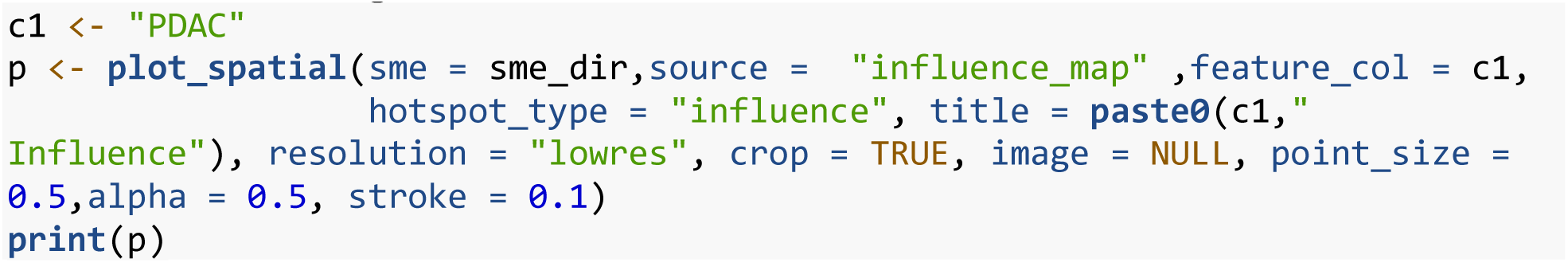

##### C.i Quantify overlap

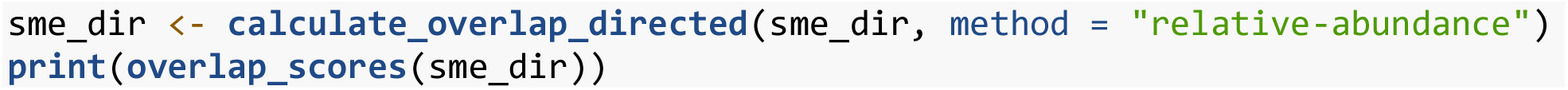

##### C.ii Visualize overlap quantification

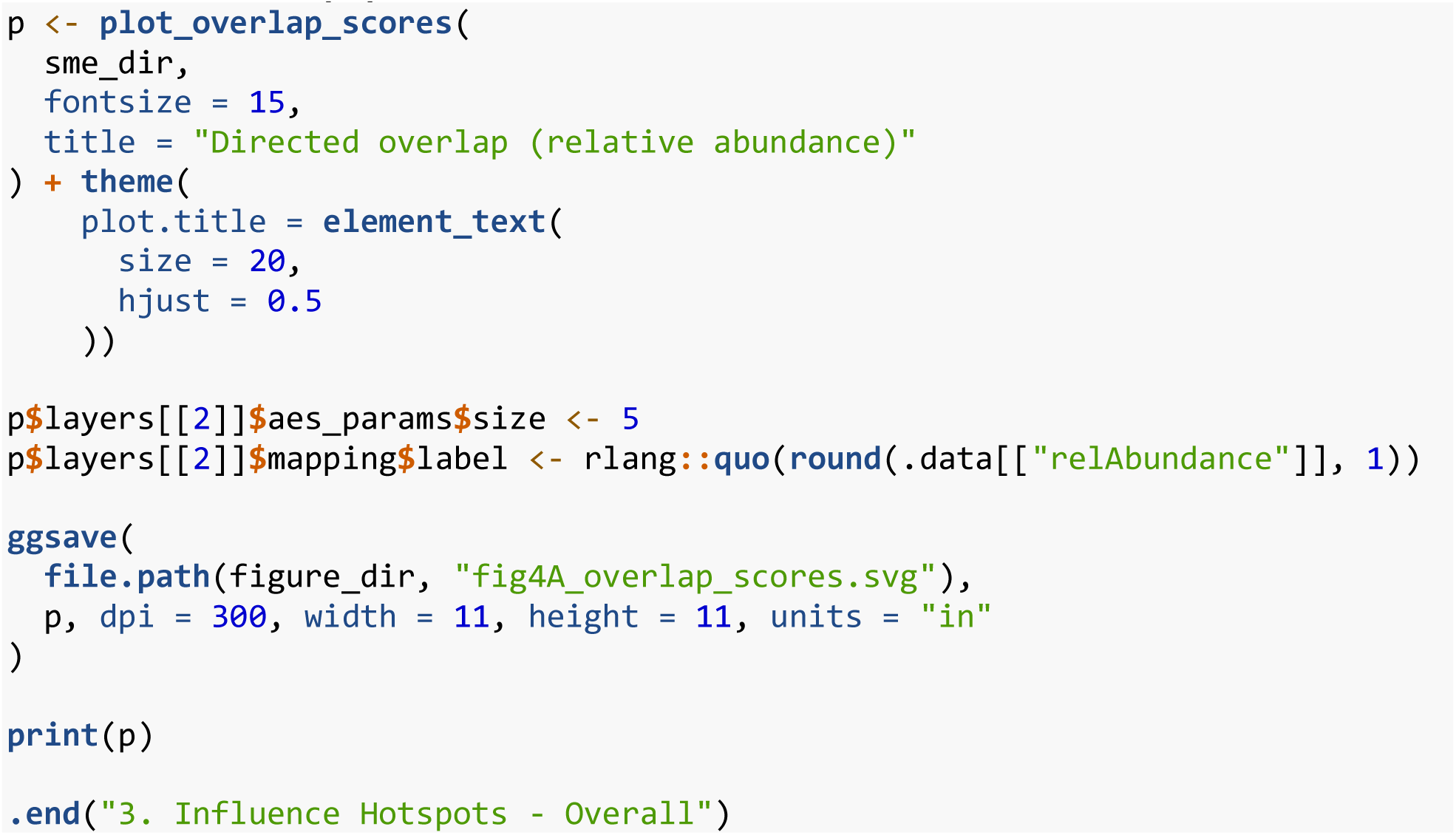

##### D. View influence hotspots

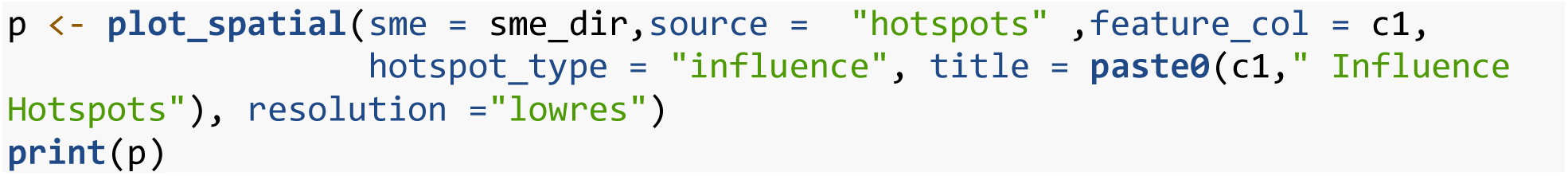

##### E. View GMM hotspots

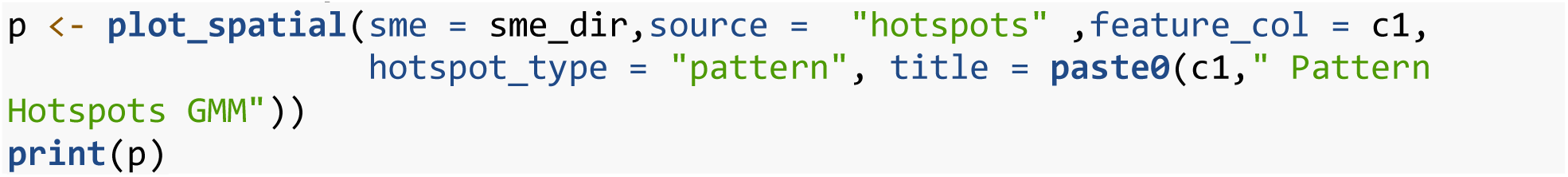

Notice the difference in sparsity between the hotspots and the influence where the influence hotspots cover the overall neighborhood of the cell type.

##### F Pattern and influence hotspot interaction

Here we will assess PDAC and cycling myeloid to be comparable to Procedure 1 but at a different cellular resolution

###### F.i Forward Direction

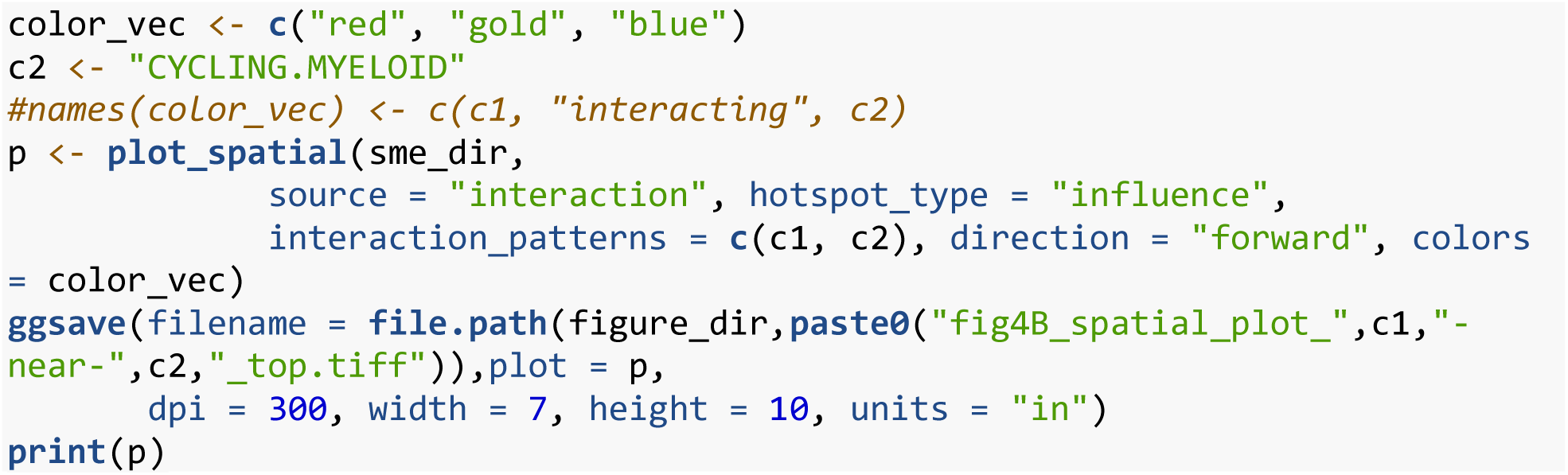

###### F. ii. Reverse Direction

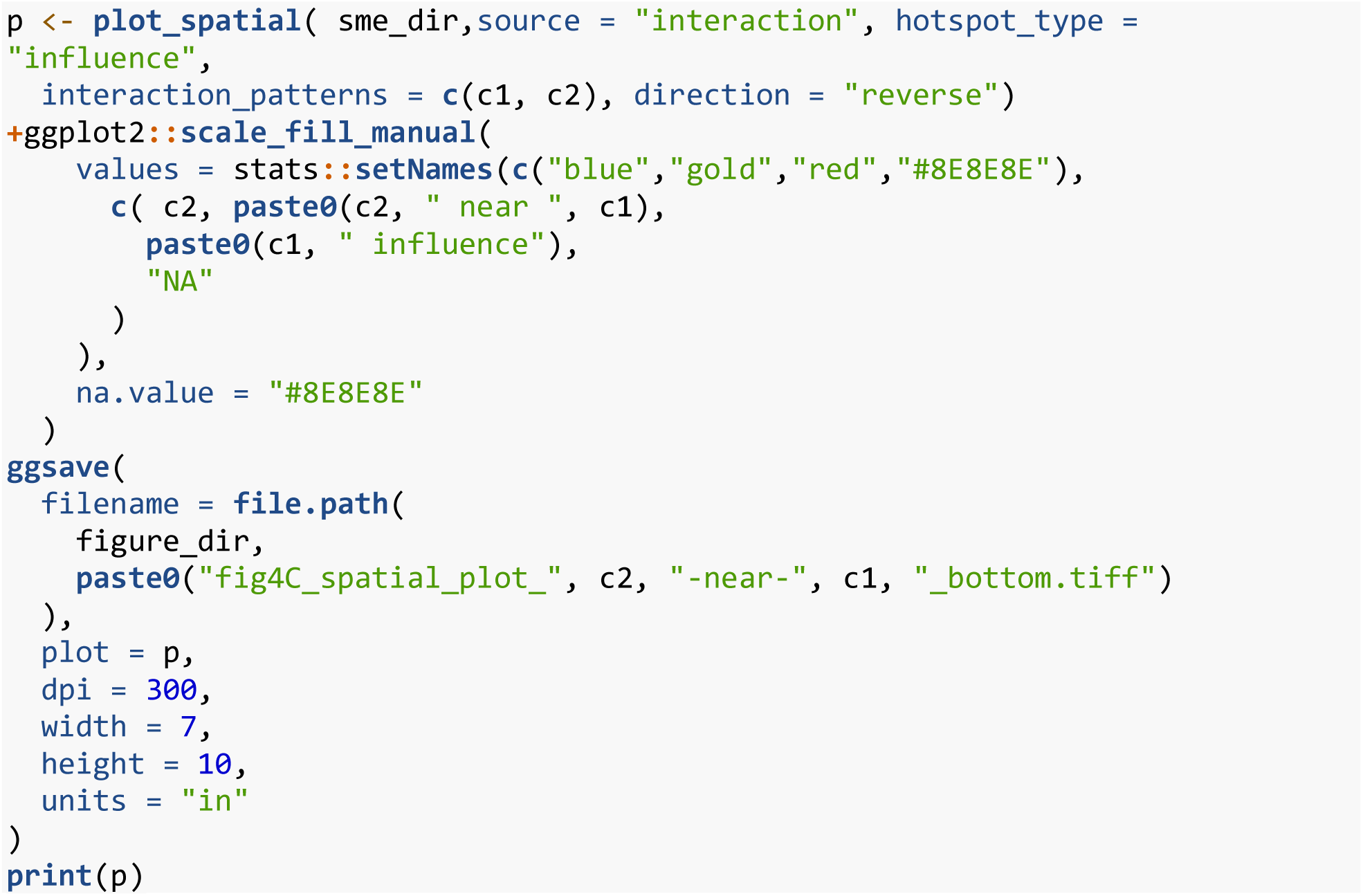

**Interpretation of Figure 4a,b: PDAC and cycling myeloid spatial proximity.** The directed relative-abundance heatmap and spatial maps show limited overlap between PDAC pattern hotspots and cycling myeloid influence hotspots, and between cycling myeloid pattern hotspots and PDAC influence hotspots. The interacting regions are localized rather than distributed throughout the PDAC-rich tissue. Limited overlap does not exclude candidate communication within these regions: directed SpaceMarkers can assess whether PDAC near cycling myeloid, or cycling myeloid near PDAC, differs from the corresponding cell type pattern hotspots outside the other population’s influence hotspots. These two spatial comparisons have different reference regions and should be interpreted separately. Spatial proximity itself does not establish which population sends or receives a molecular signal; the ligand-receptor analysis below assigns candidate signaling directions.

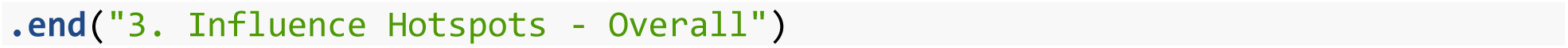

#### 4. Directed IMscores

The calculate_gene_scores_directed function does two major things:

1. Uses a t-test to statistically quantify the difference in gene expression between regions where a cell type’s pattern hotspots are near the influence hotspots of another cell type (celltype1_near_celltype2 hotspots) and spots that are exclusively celltype 1 pattern hotspots
2. Estimate the size of the difference in means of gene expression based on Cohen’s D between celltype1_near_celltype2 hotspots and celltype1 hotspots

The result is a dataframe that contains per gene p-values (nominal and adjusted) and Cohen’s D effect size estimates for each interaction pair.

**CRITICAL** You have to run calculate_gene_scores_directed() prior to

calculate_gene_set_score() for ligand scores

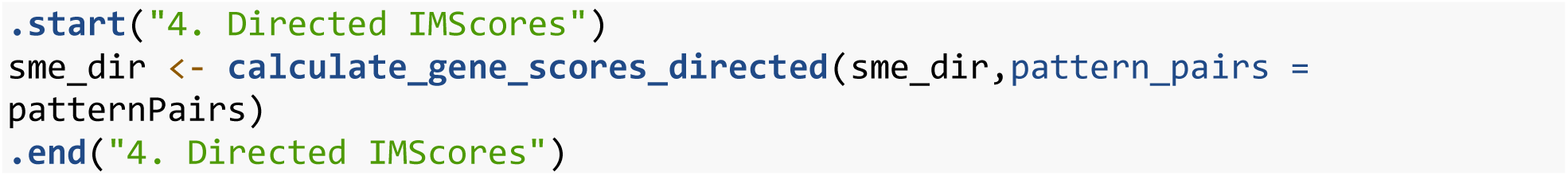

**PAUSE POINT** As before with undirected IMscores, saving the output at this point is advised

#### 5. Ligand Scores

The calculate_gene_set scores is then used to calculate ligand scores by taking the average effect size estimate of ligands in a given complex. Setting weighted to TRUE lowers the score for ligand genes that appear in multiple ligand complexes reducing bias to ligands over-represented in the data. The method can be arithmetic or geometric mean.

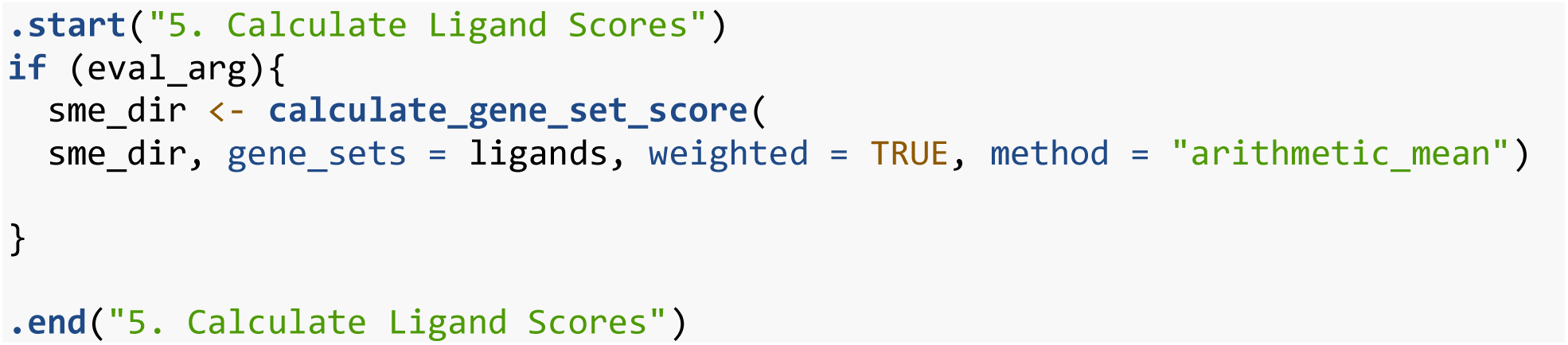

#### 6. Receptor Scores

The calculate_gene_set_specificity does the following internally:

1. A. LFC B. LFC normalize scores
2. A. Statistical difference between high and low bins B. Weight so that receptors that have significantly higher expression in t he cell type of interest score higher
3. The receptor score is the weight * the sigmoid normalized FC score. Note that this weight is different from the weight calculated by setting weighted to TRUE which accounts for when the same receptor gene is apart of multiple receptor complexes similar to Section 5 above.

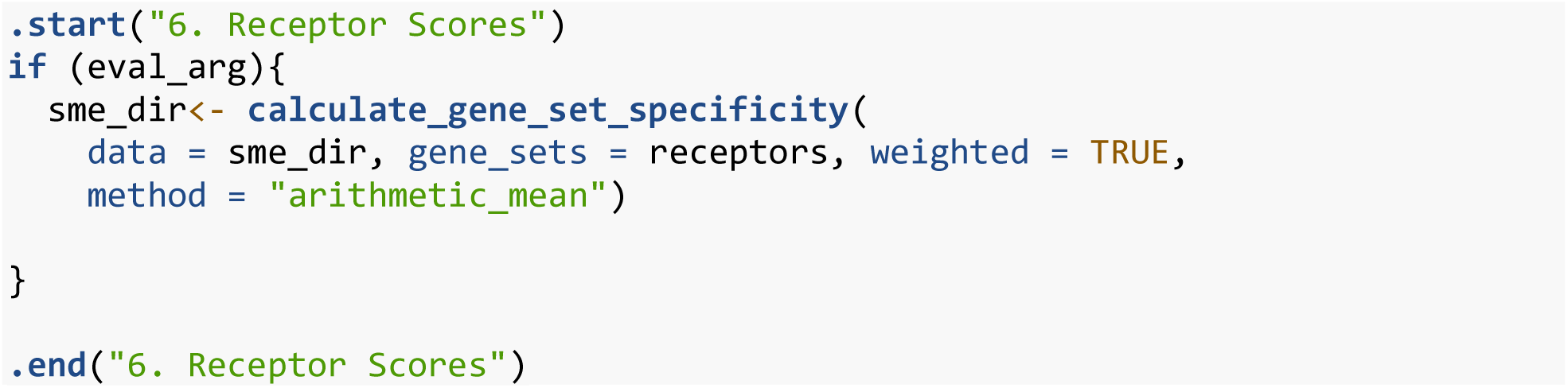

#### 7. L-R Scores

Finally the ligand-receptor (LRscores) are calulated as either the geometric mean or arithmetic mean of the ligand and recptor scores

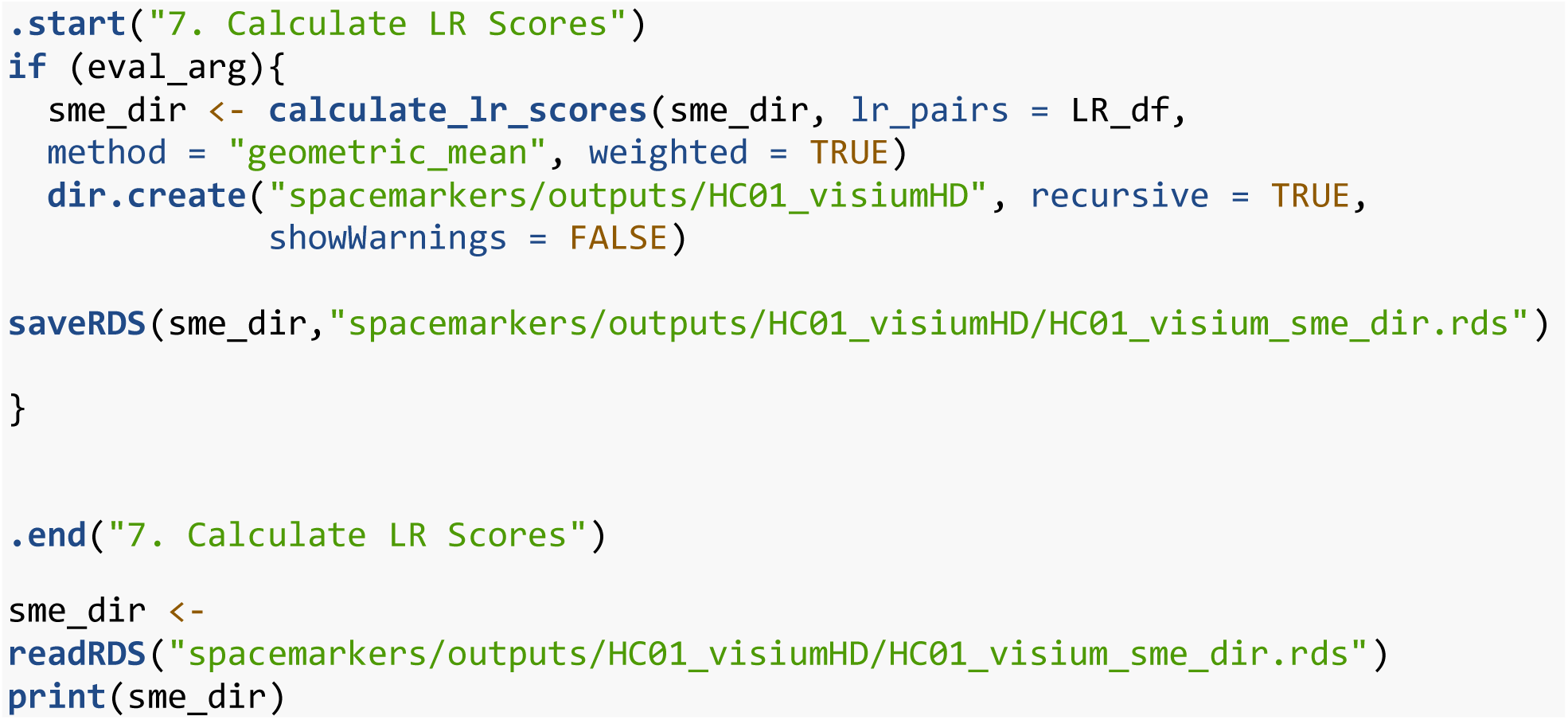

#### 8. Ranking Ligands and Receptors

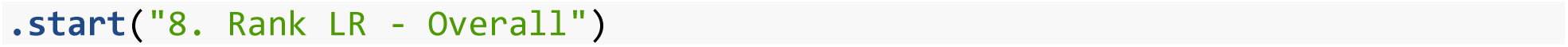

##### A. Create summary LR dataframe

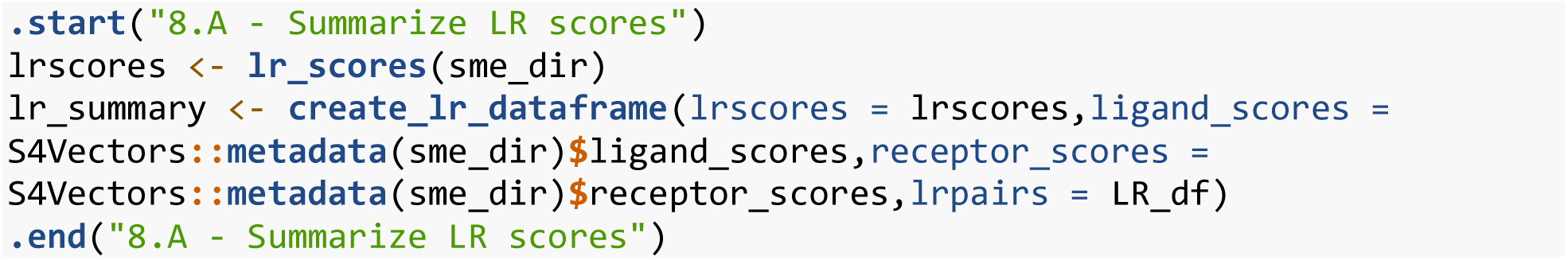

##### B. Top interactions

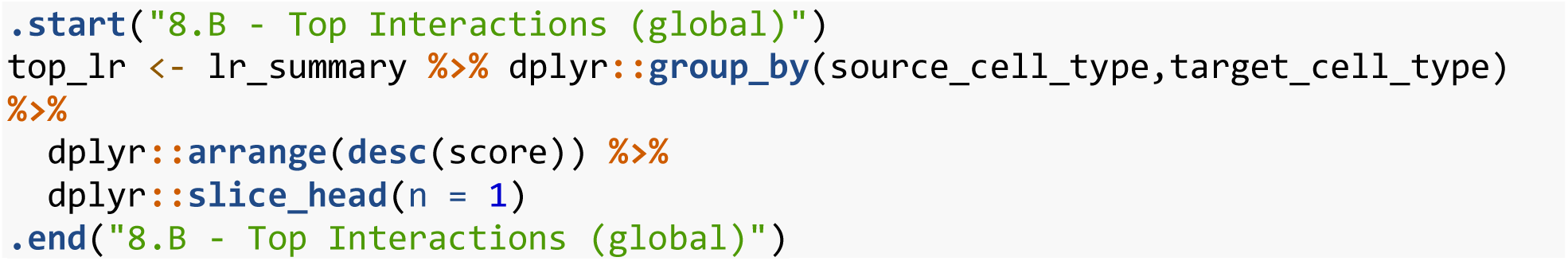

##### C. Circos (all)

###### i. Score Palette

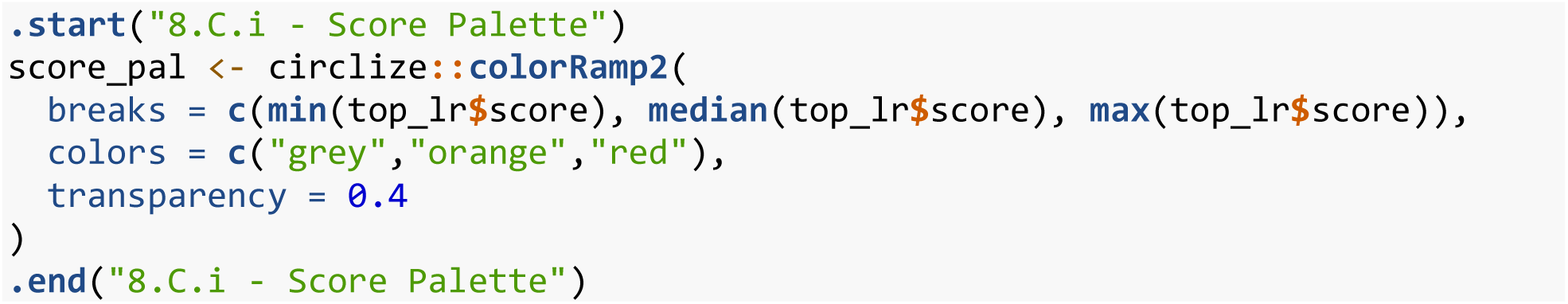

###### ii. Circos plots of multiple ligands-receptors

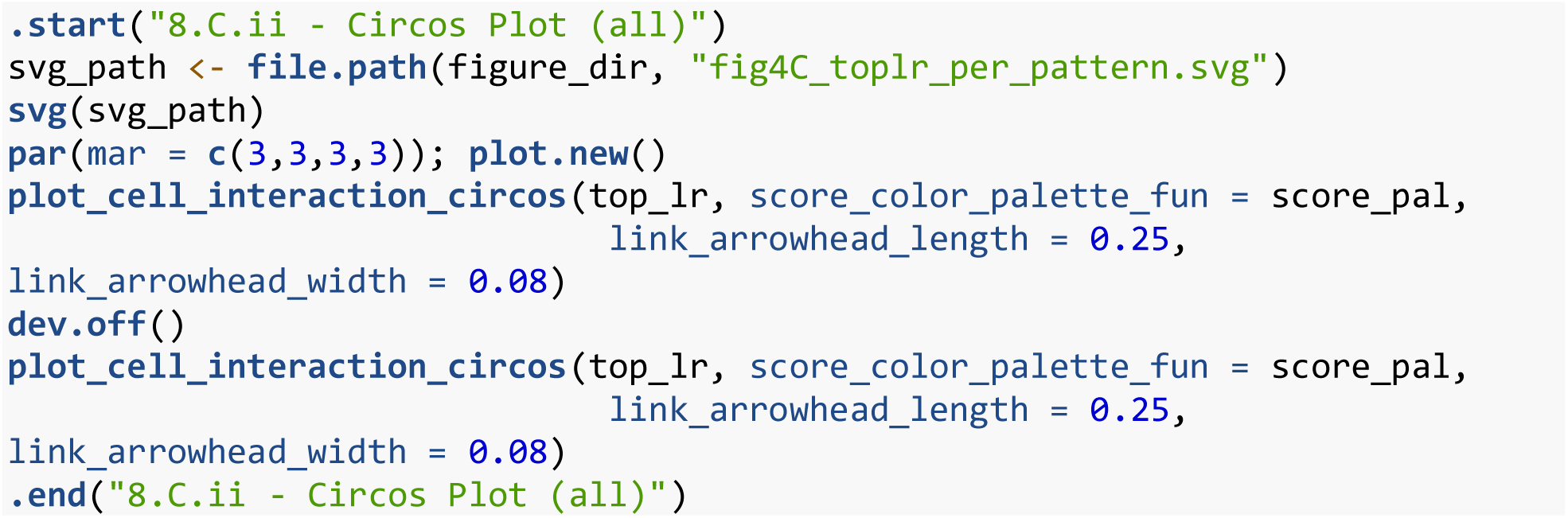

##### D. Source to Target subset

###### i. Subset to patterns of interest

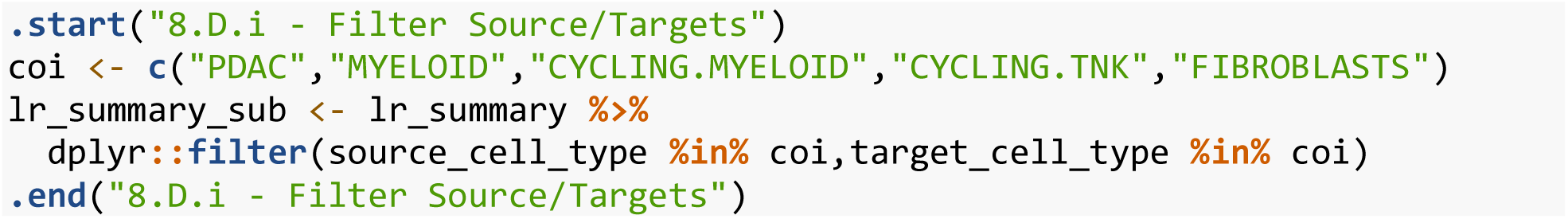

###### ii. Get top ligands-receptors

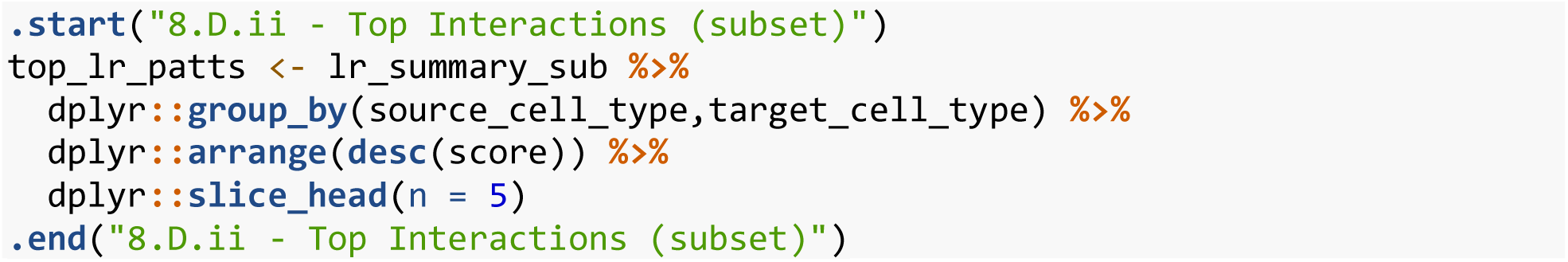

###### iii. Color Palette

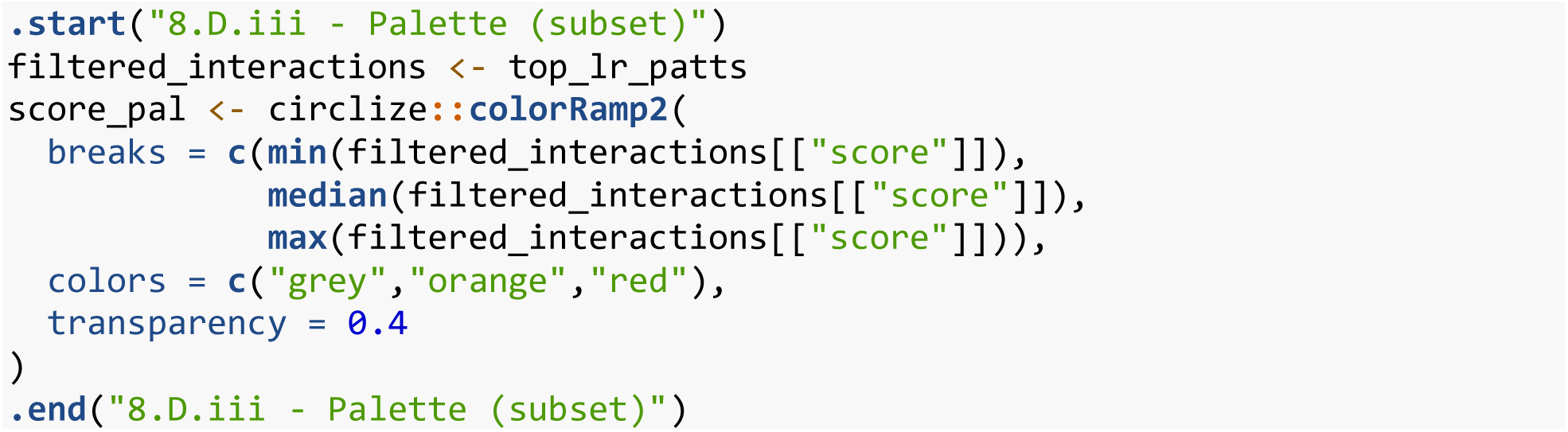

###### iv. Specify sources and targets

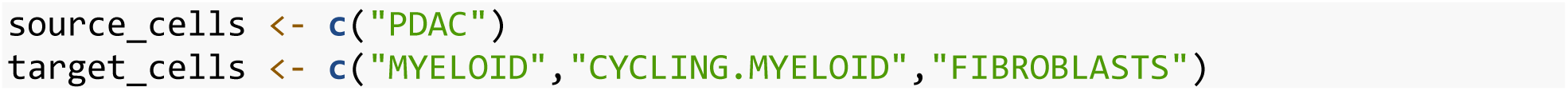

###### v. Source to target plot

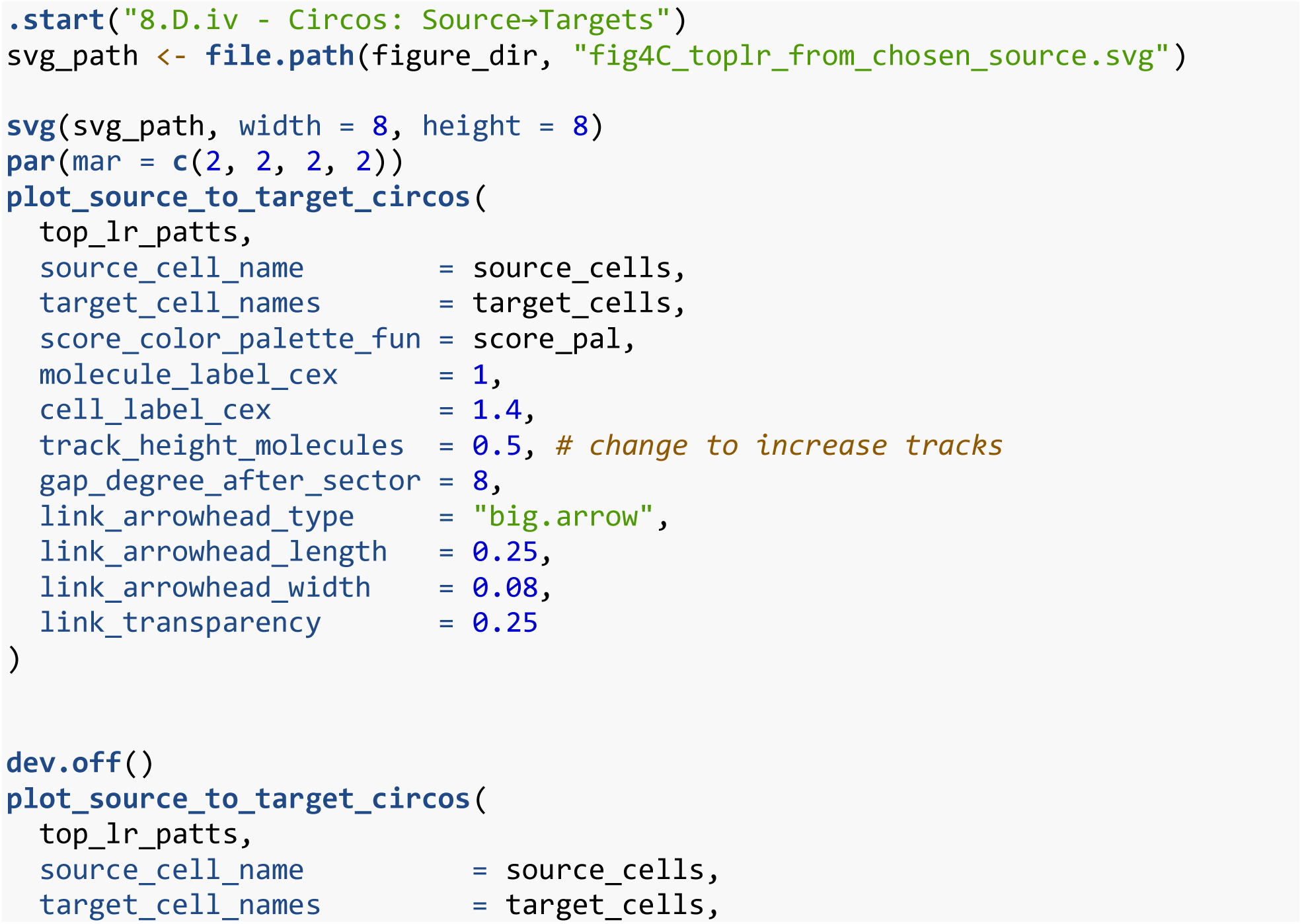

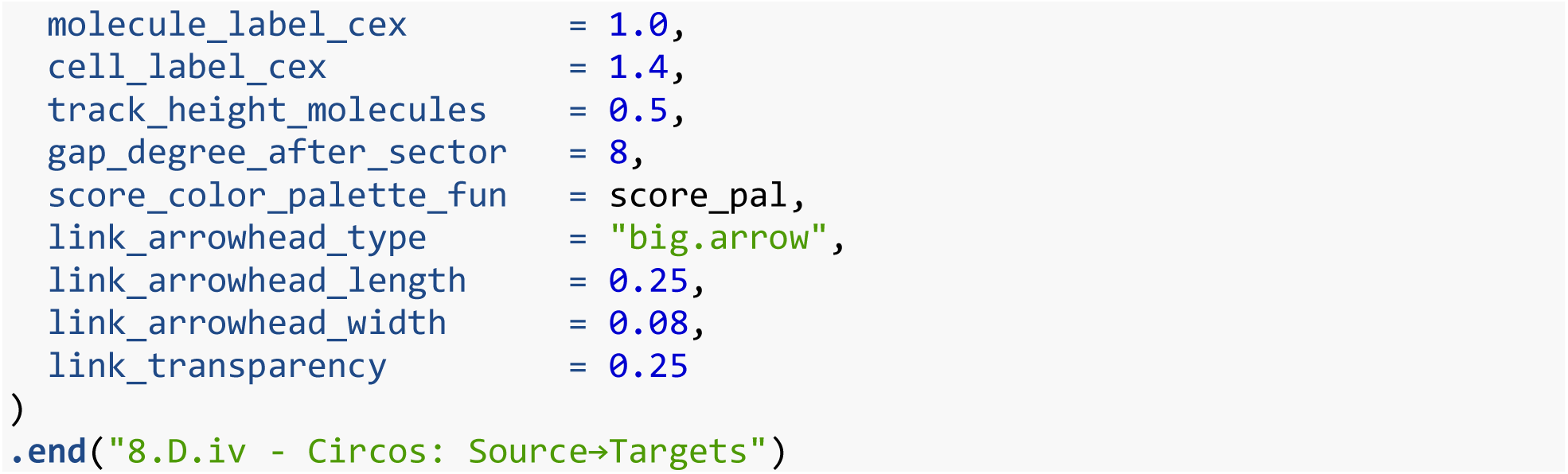

##### E. Target to Source

###### i. Re-arrange source and target

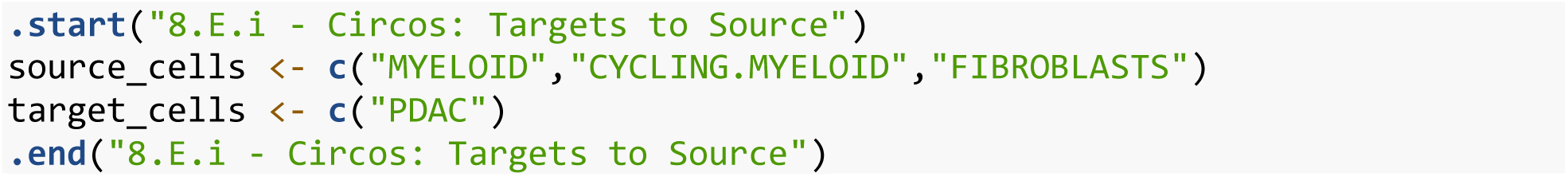

###### ii. Target from source

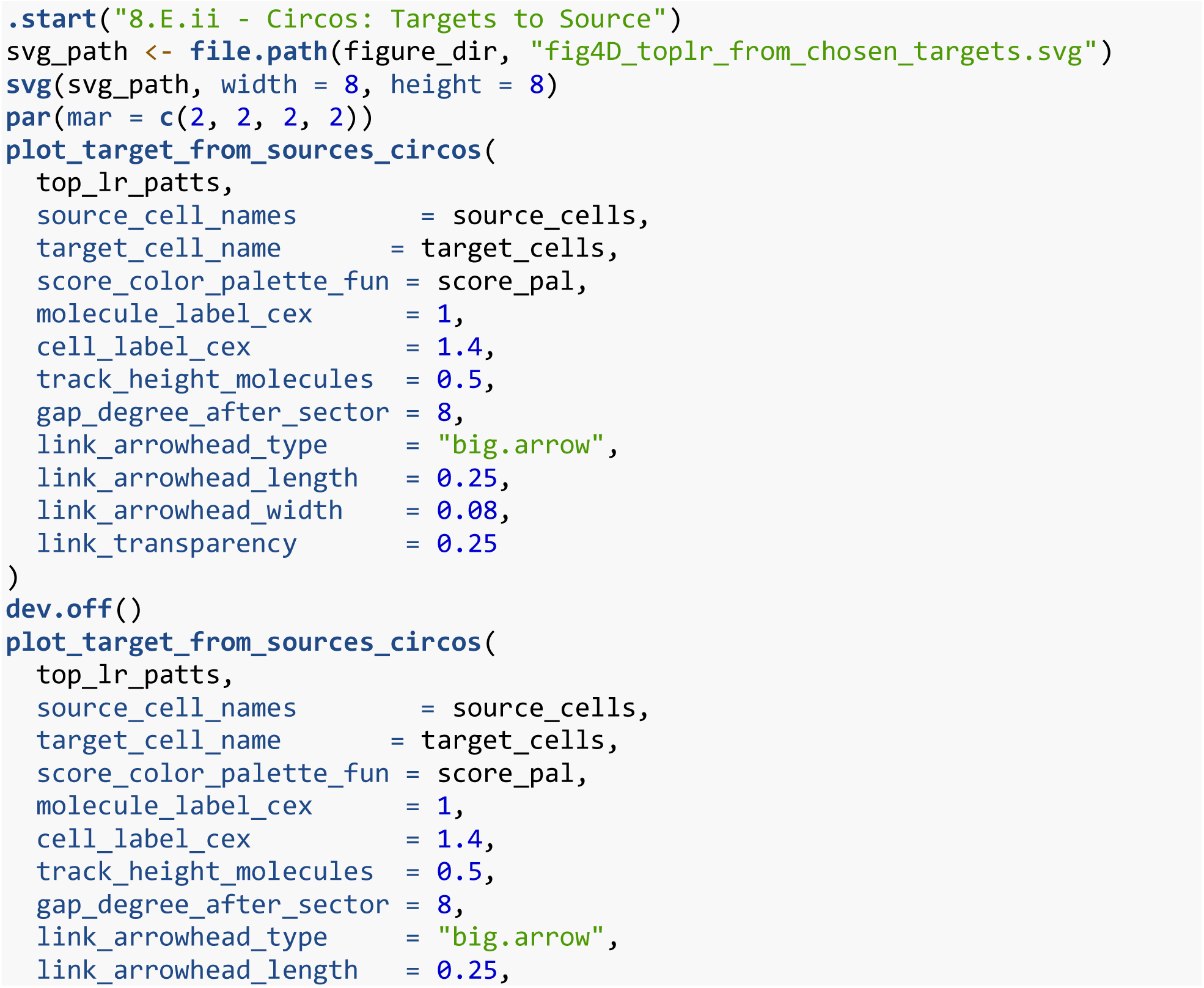
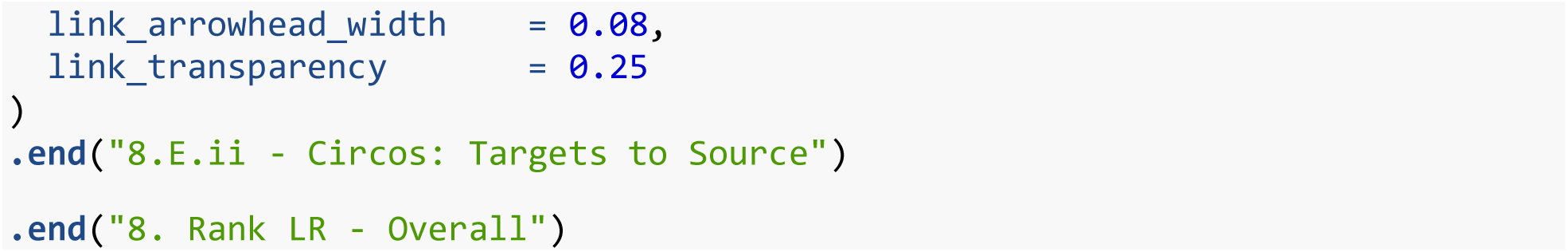

**Interpretation of Figure 4c,d: candidate communication in both directions.** The circos plots identify candidate ligand-receptor links from PDAC to cycling myeloid and from cycling myeloid to PDAC. In the PDAC-to-cycling-myeloid view, PDAC ligands include SPP1 and collagens (COL1A1/COL1A2), while cycling myeloid receptors include CD44 and several integrin complexes. In the reverse view, cycling myeloid ligands include SPP1, FN1 and CDH1, with candidate links to receptors on PDAC. Together, these patterns suggest that the localized interface may involve extracellular-matrix/adhesion-associated communication, with SPP1 represented in both directions. The two directions contain different ligand and receptor repertoires and need not reflect equivalent signaling.

#### 9. GSEA of ligands and receptors (directed)

Just as Procedure 1 used undirected IMscores to rank pathways enriched in colocalization regions, here we use the directed IMscores (Cohen’s D effect sizes from Section 4) to rank pathways enriched specifically in each directed celltype1_near_celltype2 interaction region.

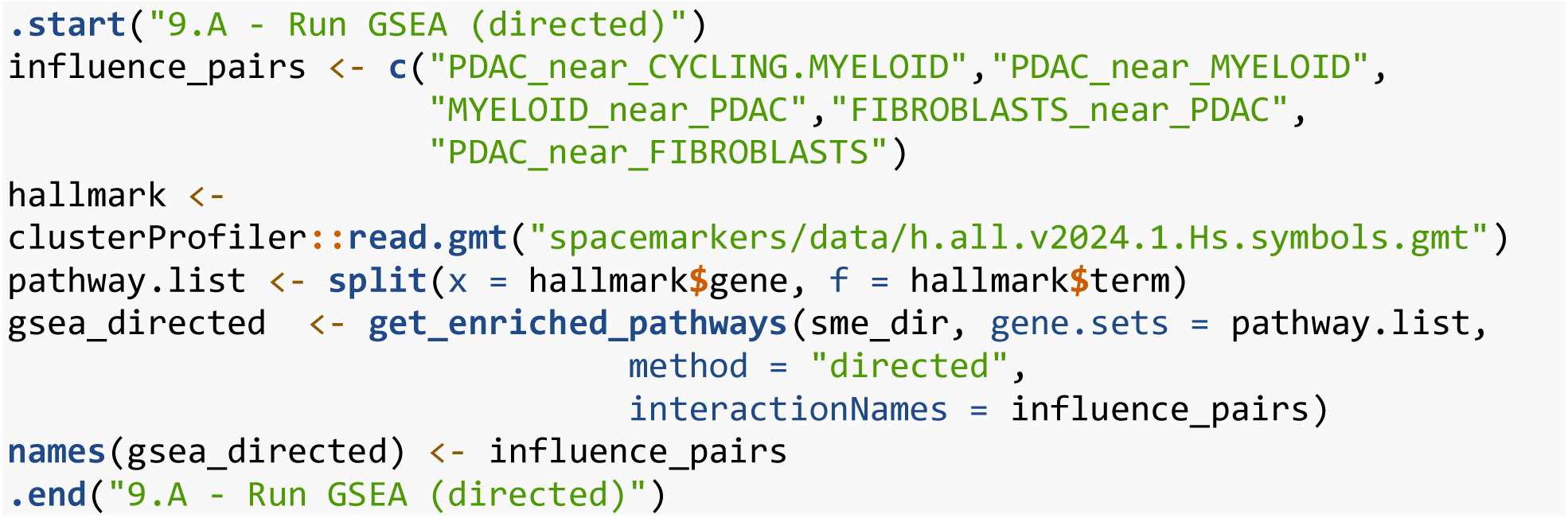

##### iii. Plot

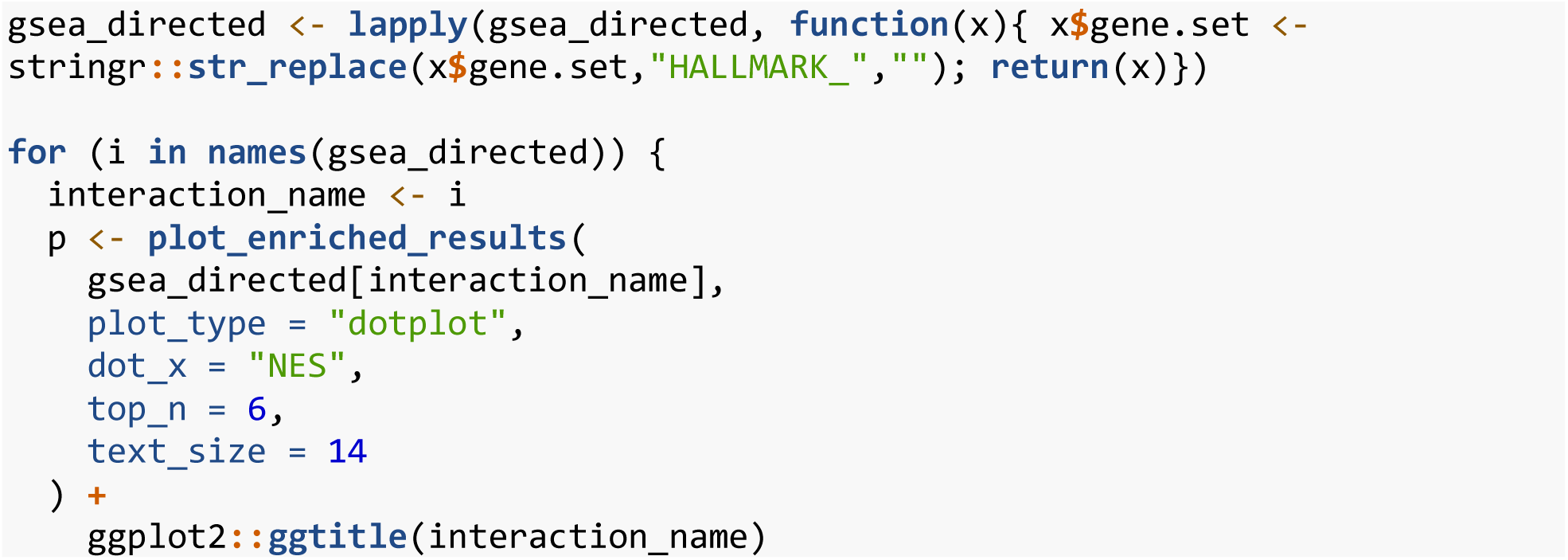
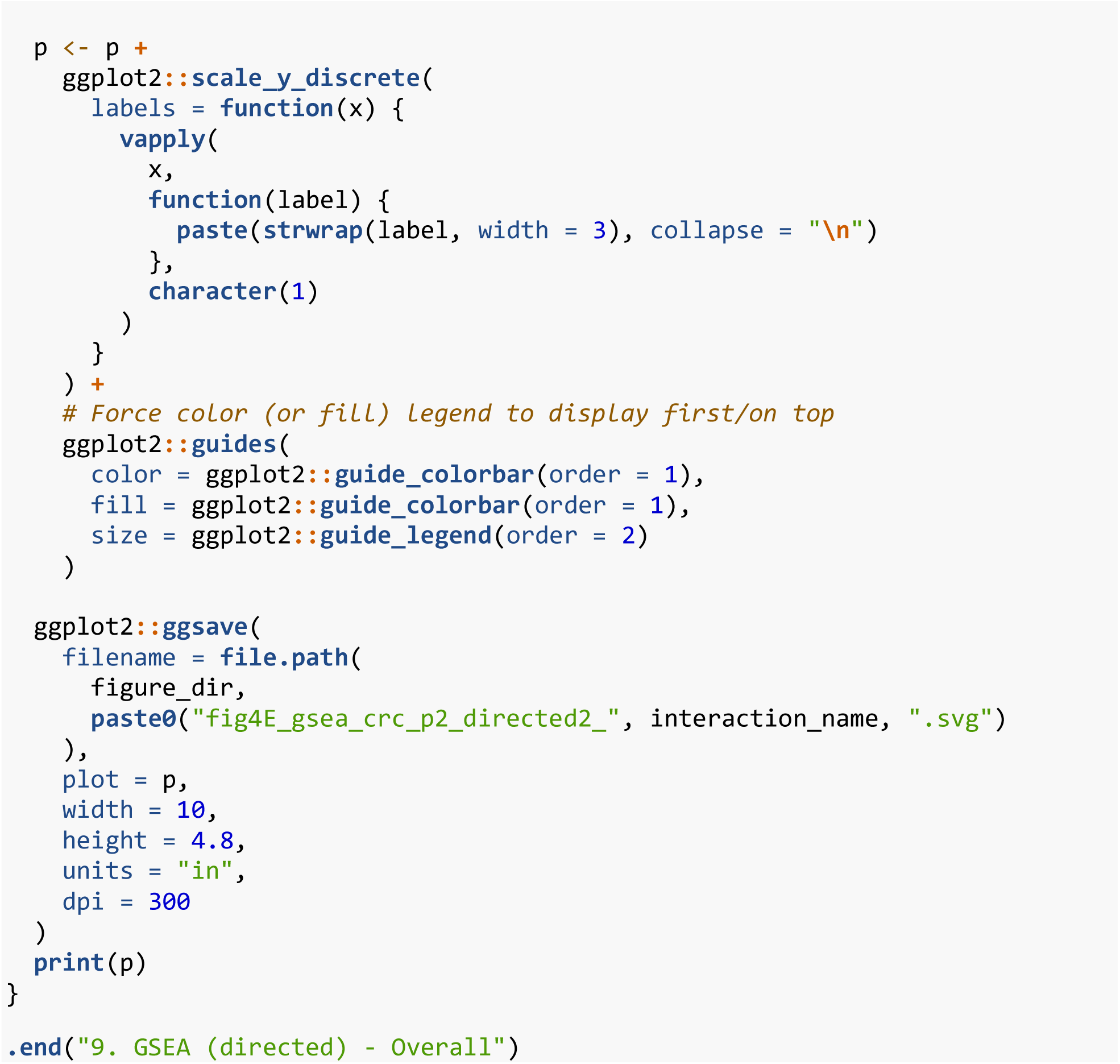

**Interpretation of Figure 4f: PDAC near cycling myeloid.** The GSEA panel for PDAC_near_CYCLING.MYELOID shows positive normalized enrichment scores for interferon-gamma response, allograft rejection, IL2-STAT5 signaling, IL6-JAK-STAT3 signaling and epithelial-mesenchymal transition, and a negative score for hypoxia. Positive scores indicate that the ligand/receptor genes belonging to these sets tend to occur toward the positive end of the directed IMscore ranking for PDAC near cycling myeloid, relative to PDAC pattern hotspots outside cycling myeloid influence hotspots. This suggests an immune-signaling- and EMT-associated expression pattern at this interface, rather than evidence that cycling myeloid cells cause these programs. The displayed adjusted-p-value colors indicate that these trends should not all be described as significant at a 0.05 threshold; consult the underlying GSEA results before making significance claims. Because the expression matrix was restricted to ligands and receptors, this panel summarizes the ligand/receptor component of each Hallmark set, not a transcriptome-wide assessment of pathway activation. It also describes the PDAC-side comparison only and does not establish the same pathway pattern in cycling myeloid near PDAC.

Taken together, Figure 4 supports a localized PDAC-cycling myeloid interface with candidate communication in both directions and associated expression trends on the PDAC side. These findings describe this matched PDAC non-responder tissue section; reproducibility across patients requires multi-sample analysis.

This completes directed SpaceMarkers on a single sample. Continue to **Procedure 3** to extend both the undirected and directed workflows across multiple samples/conditions.

### Timing Summary

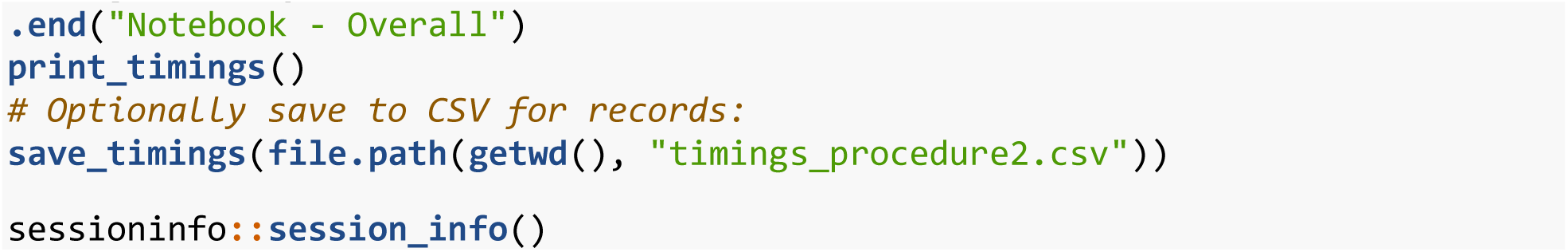

### Procedure 3: Directed SpaceMarkers at Single-Cell Resolution

#### About this notebook

This is **Procedure 3** of a six-part SpaceMarkers protocol series (see Procedure 0 for the full series overview and for other ways to construct a SpaceMarkersExperiment). In this procedure we demonstrate how to use SpaceMarkers with pre-defined cell type **annotations at single-cell resolution**, rather than the deconvolution weights used at bin resolution in Procedures 1-2. This notebook continues from SpaceMarkers_Procedure3_setup.Rmd, which produced pdac_obj_qc.rds - a quality-controlled, clustered, cell-type-annotated Seurat object built on the segmented single-cell representation of the same VisiumHD PDAC sample used in Procedure 2.

Directed SpaceMarkers needs two ingredients for every cell type: pattern hotspots (where is this cell type abundant) and influence hotspots (where is this cell type’s signal felt, including in neighboring cells/regions it doesn’t itself occupy). In Procedures 1-2, both come from calculate_influence(), which Gaussian-kernel-smooths each cell type’s continuous deconvolution weight across space. At single-cell resolution we don’t have deconvolution weights – instead we have hard cell-type labels, and we still need a way to turn a discrete label into a continuous influence that characterizes each cell type’s local neighborhood.

We handle this the same way as Procedures 1-2: by one-hot-encoding each cell’s label (1 for its own type, 0 for every other type) and passing that to calculate_influence() in place of a continuous deconvolution weight. The result, for every cell and every cell type, is a continuous, distance-weighted estimate of how much that cell type’s presence is felt at this cell’s location – the same influence_map(sme) structure used throughout Procedures 1-2, just built from one-hot labels instead of deconvolution weights.

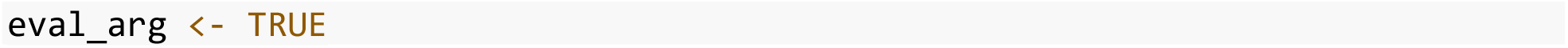

#### Load Package

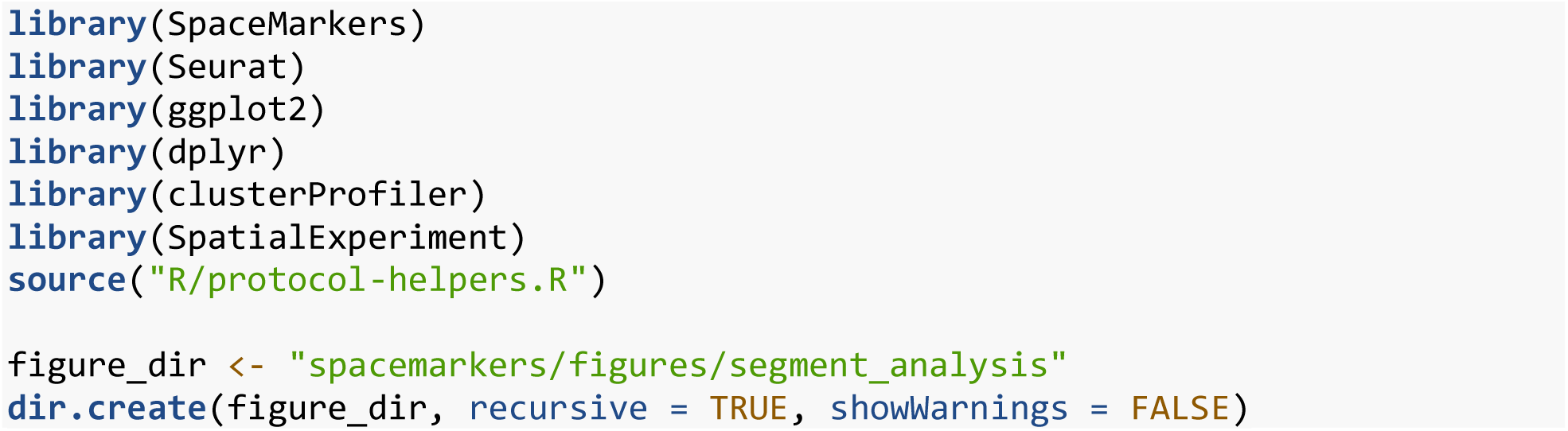

### Procedure 3

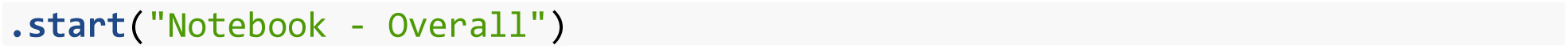

#### 1. Load the Segmented, Annotated Object

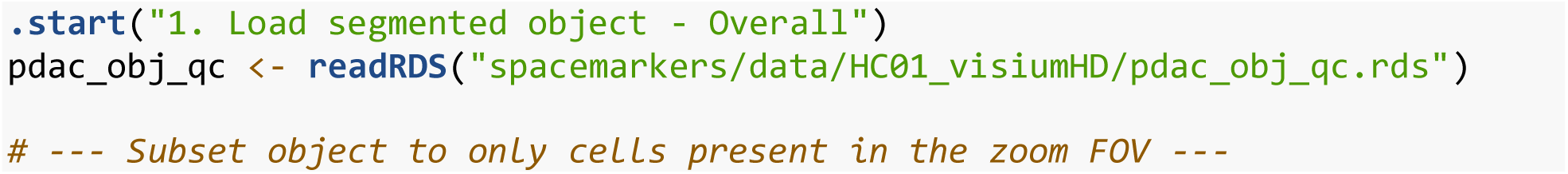

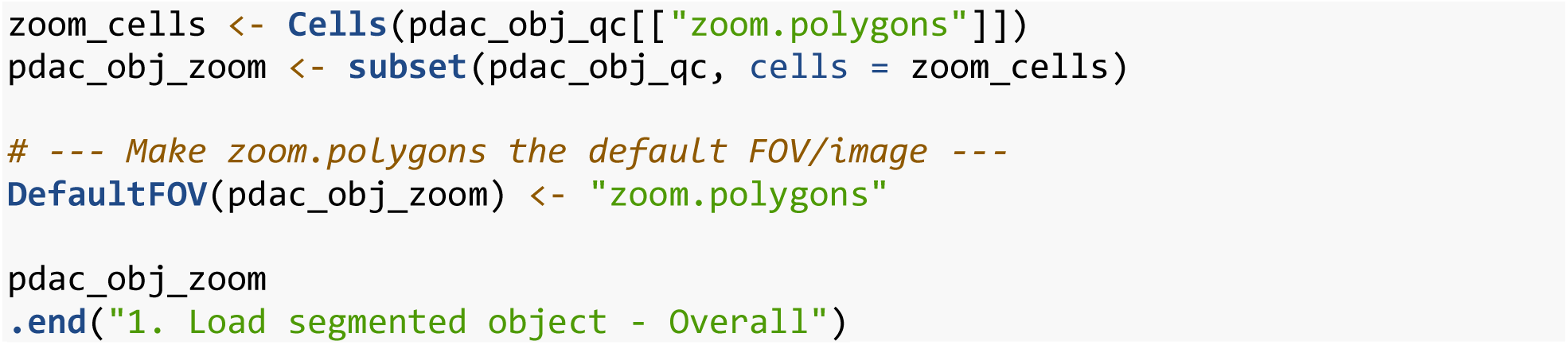

#### 2. Build a SpaceMarkersExperiment from Segmented Cells

##### A. Expression matrix, restricted to ligand-receptor genes

As in Procedure 2, we restrict to the ligand-receptor gene panel so the directed IMscore/ligand/receptor/LR steps below run on a like-for-like gene set.

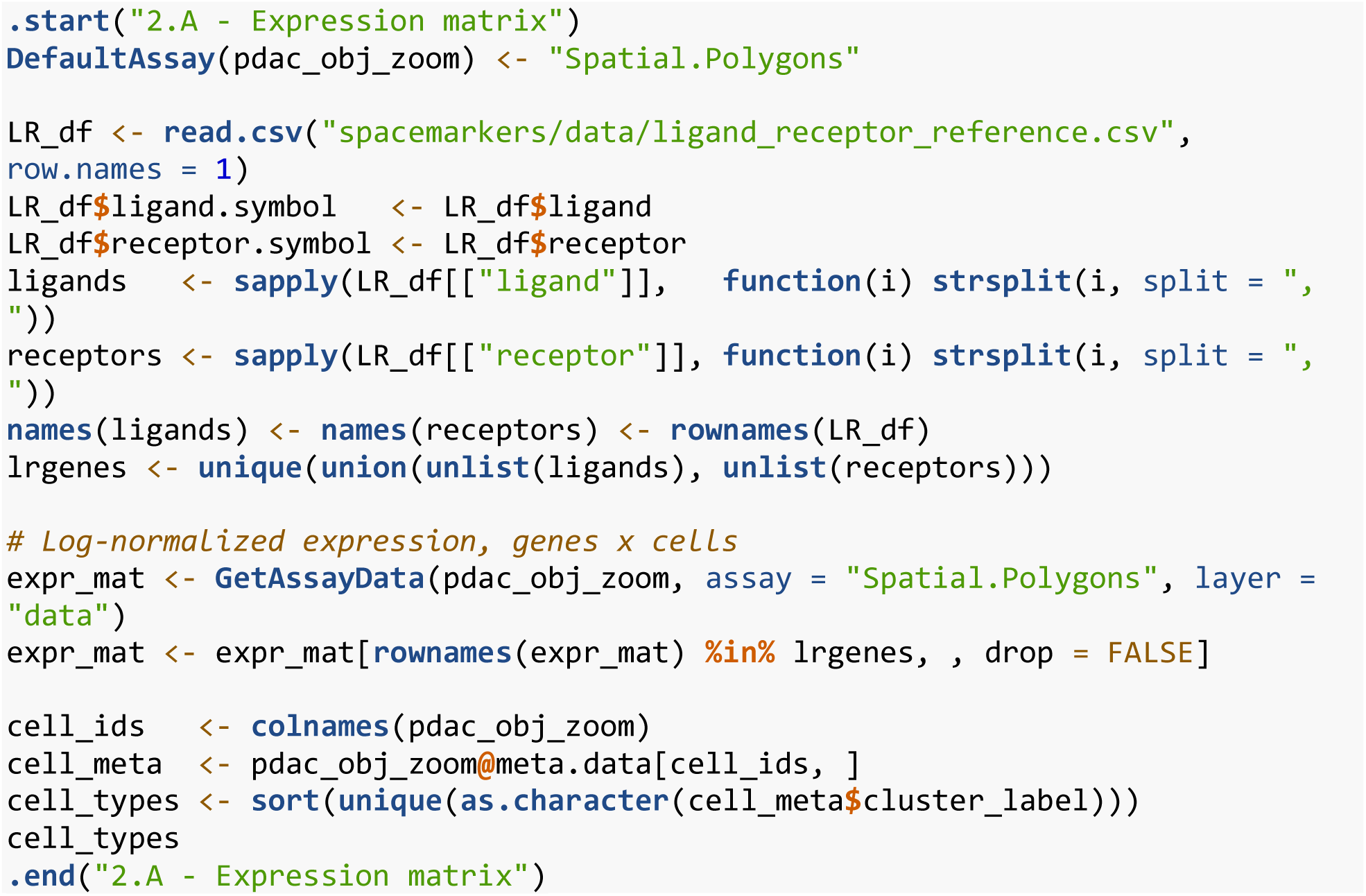

##### B. Pattern hotspots from cluster_label

We reshape cluster_label (the cell type annotation column from Louvain clustering) into the same wide barcode/y/x/<pattern> layout that find_hotspots_gmm() produces for continuous data (see the hotspots(sme)$pattern structure in Procedures 1-2). It is formatted as one column per cell type, holding that type’s own name where it’s the cell’s label and NA everywhere else.

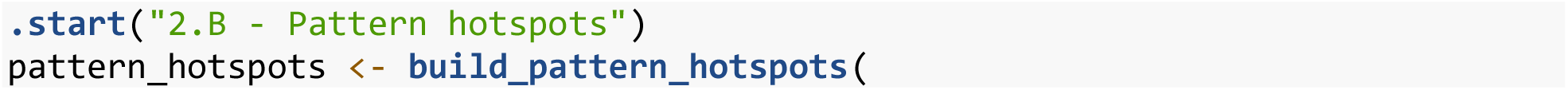
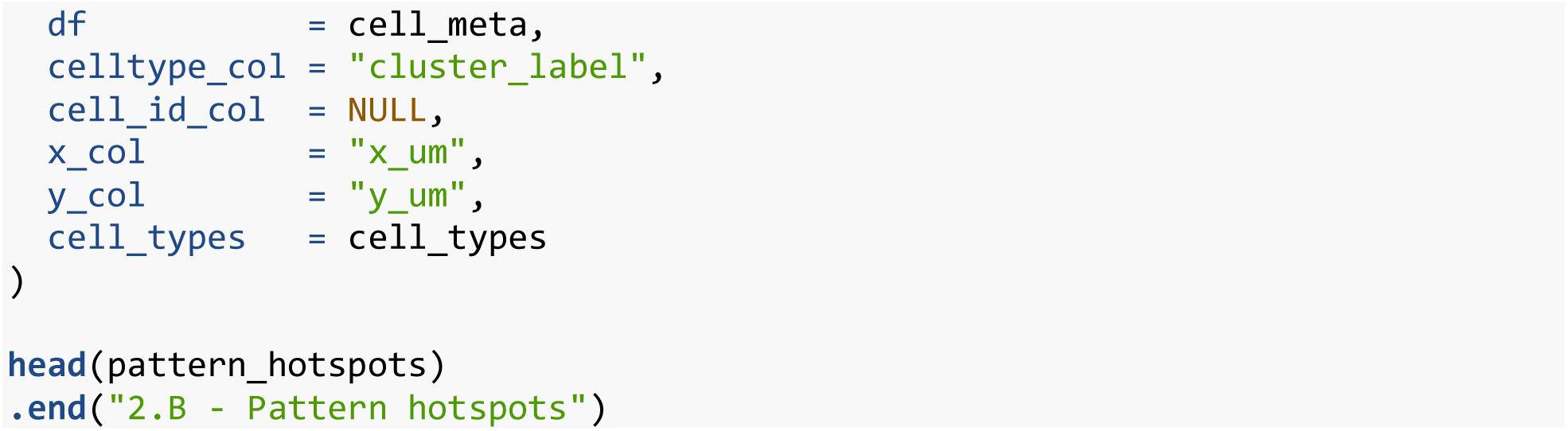

##### C. Assemble the SpaceMarkersExperiment

We build the SME directly from its raw components - expression matrix, per-cell metadata, and spatial coordinates.

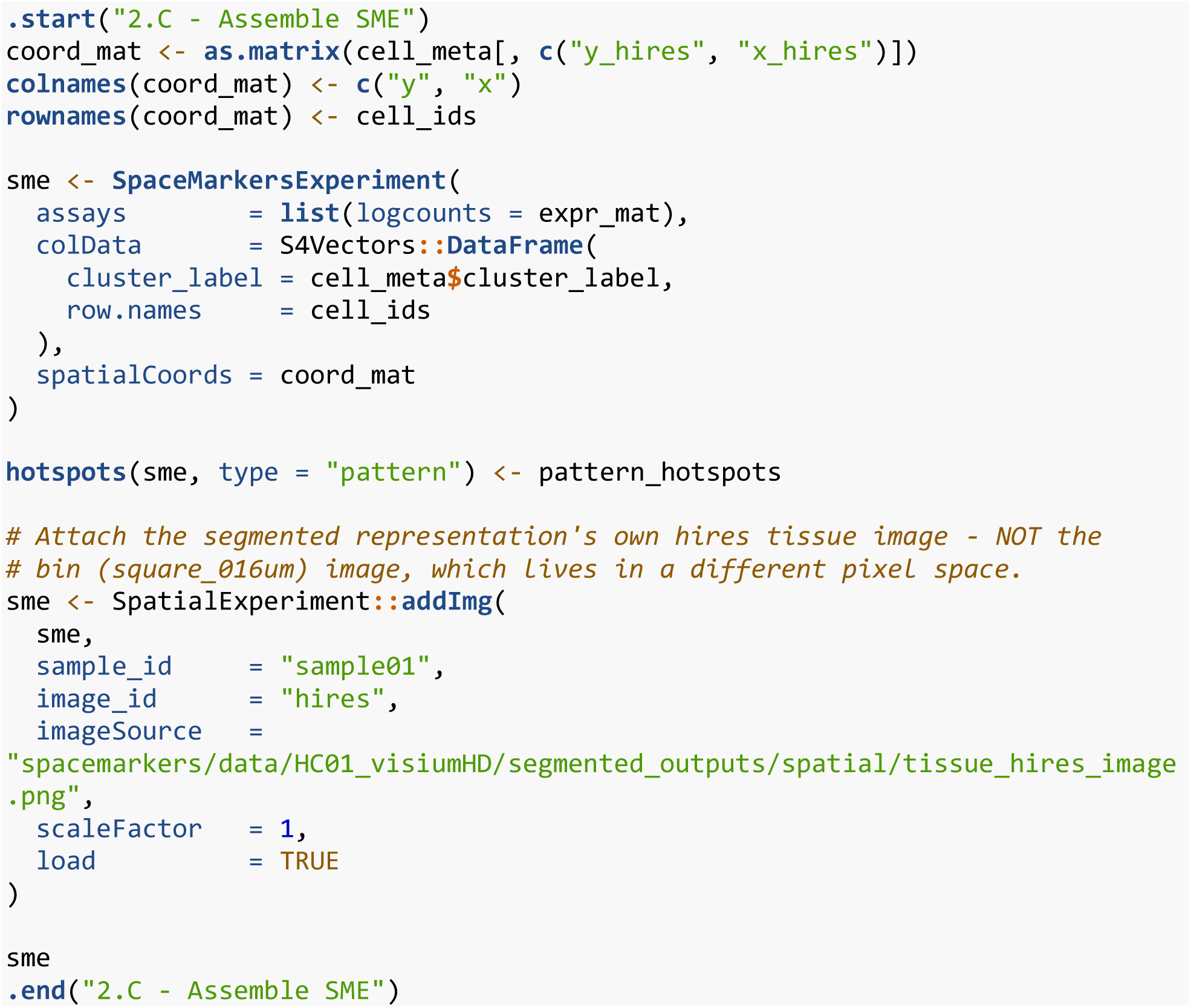

##### D. Visualize cell types

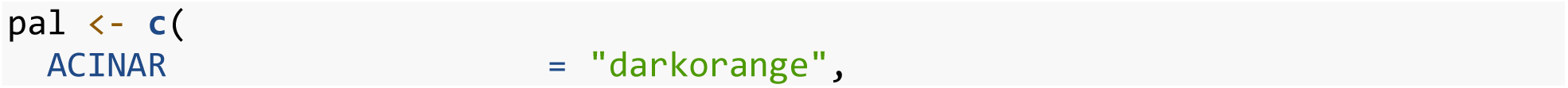
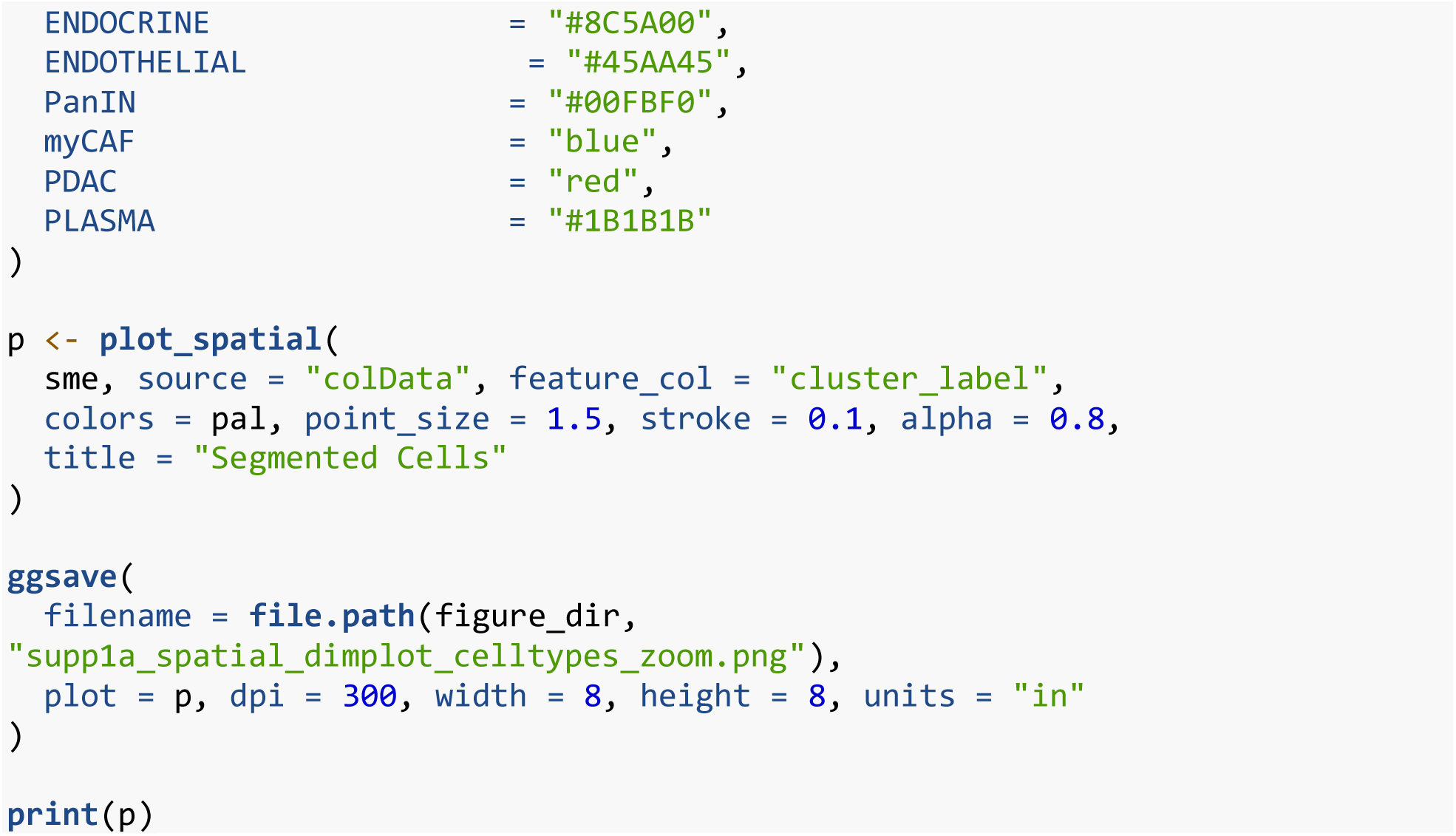

#### 3. Cellular Influence via calculate_influence()

##### A. Coordinate system and bandwidth

**NOTE** Where do x_um/y_um (and x_hires/y_hires) come from?

Both coordinate systems used in this notebook were derived from values already present in the segmented representation’s own segmented_outputs/spatial/scalefactors_json.json. To reproduce this on your own data:

- **microns_per_pixel** is the direct conversion factor between physical distance and full-resolution image pixels for a given representation. If your own data starts in pixel space multiply pixels by microns_per_pixel

- eg hires or lowres - to get microns. We use this for the influence calculation below.
- **tissue_hires_scalef** (also in scalefactors_json.json) scales full-resolution pixels down to the tissue_hires_image.png pixel grid: x_hires <- x_fullres * tissue_hires_scalef to match the image

calculate_influence()’s kernel bandwidth must be expressed in the same units as its input coordinates. We compute influence from x_um/y_um (physical microns) directly from pdac_obj_zoom@meta.data, independent of spatialCoords(sme), which holds hires-pixel coordinates instead, for image overlay with plot_spatial() (Section 2.C). Pixel scale differs between the bin and segmented representations of this sample, so microns remain a consistent, physically interpretable distance measure regardless of which representation produced them – unlike Procedures 1-2, we won’t be fixing a specific bandwidth value below, but working in a real physical unit still lets us interpret and sanity-check whatever bandwidth the function ends up selecting on its own, rather than that value being tied to an arbitrary, image-resolution-dependent pixel scale.

##### B. Passing optParams = NULL

calculate_influence()’s spPatterns method takes an optional optParams argument giving a fixed kernel bandwidth (sigmaOpt) per pattern. Here we pass optParams = NULL explicitly (its default – passing it explicitly doesn’t change behavior, it just documents the choice). Without a supplied bandwidth, the underlying spatstat.explore::Smooth() call falls back to spatstat’s own automatic bandwidth selection based on the spatial distribution of the points themselves, rather than a fixed value chosen ahead of time.

We use this data-driven default here rather than a fixed bandwidth, because a fixed value assumes we already know a meaningful neighborhood radius for this specific tissue and cell-type composition. That won’t generally be true across different VisiumHD samples and biological contexts, where the right neighborhood scale can vary with cell density, tissue architecture, and cell type – letting the bandwidth be estimated per sample is a more generalizable default when that information isn’t known up front.

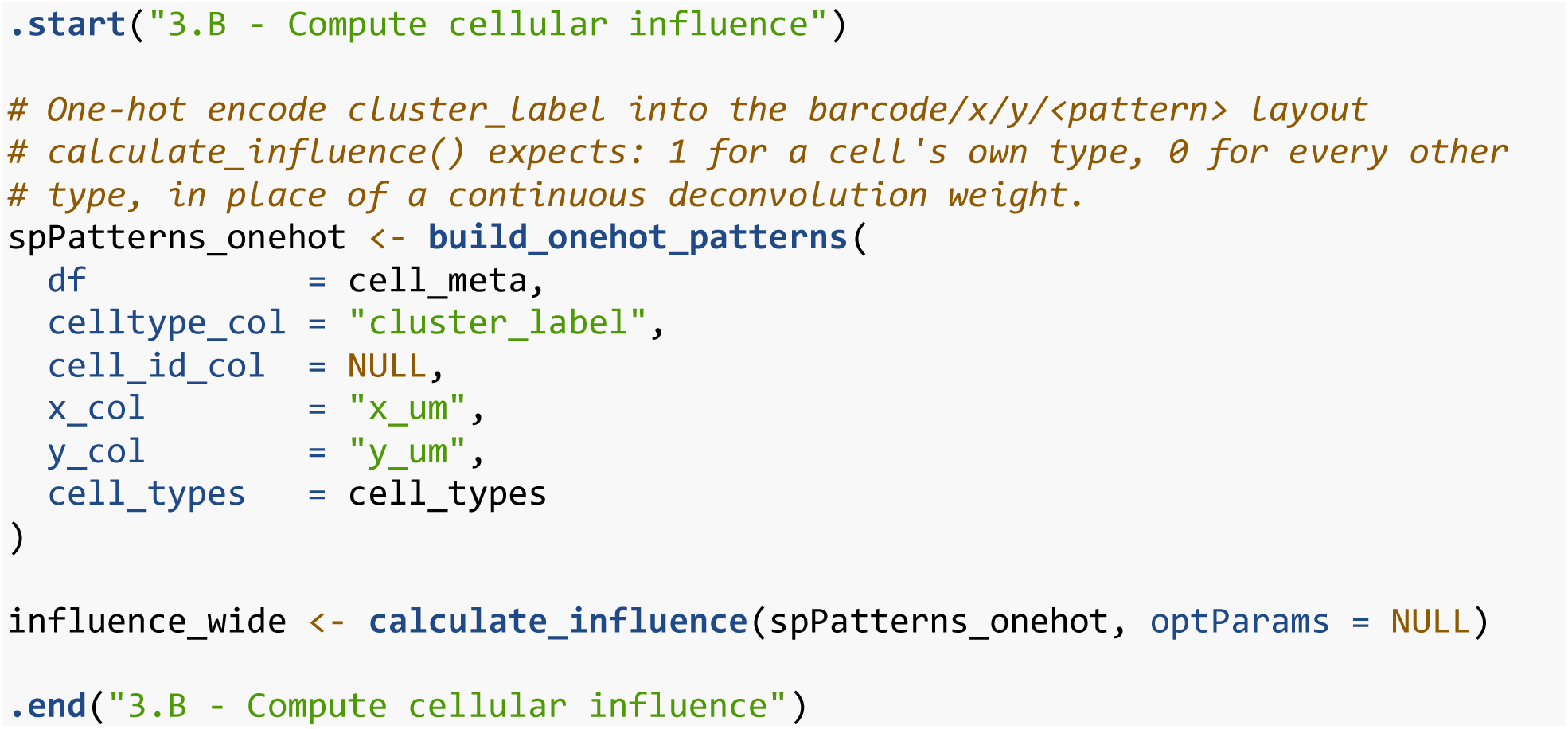

##### C. Understanding influence_wide

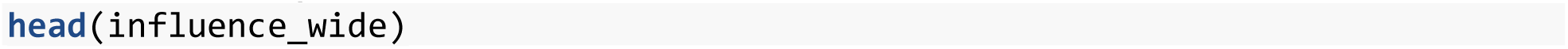

Each row is one cell (barcode), with one column per cell type holding a continuous, distance-weighted estimate of how much that cell type’s presence is felt at this cell’s location – higher where more of that cell type is nearby, decaying smoothly with distance rather than stopping abruptly at the border of the labeled cells. calculate_influence() already returns this in the exact barcode/x/y/<cell type> shape influence_map(sme) <- expects, so no reshaping is needed before attaching it.

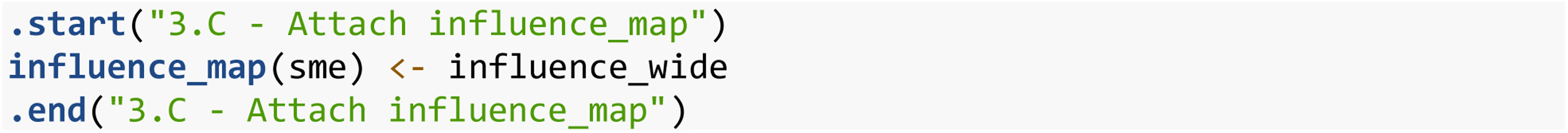

##### D. Visualize influence

source = “influence_map” reads feature_col straight from metadata(sme)$influence

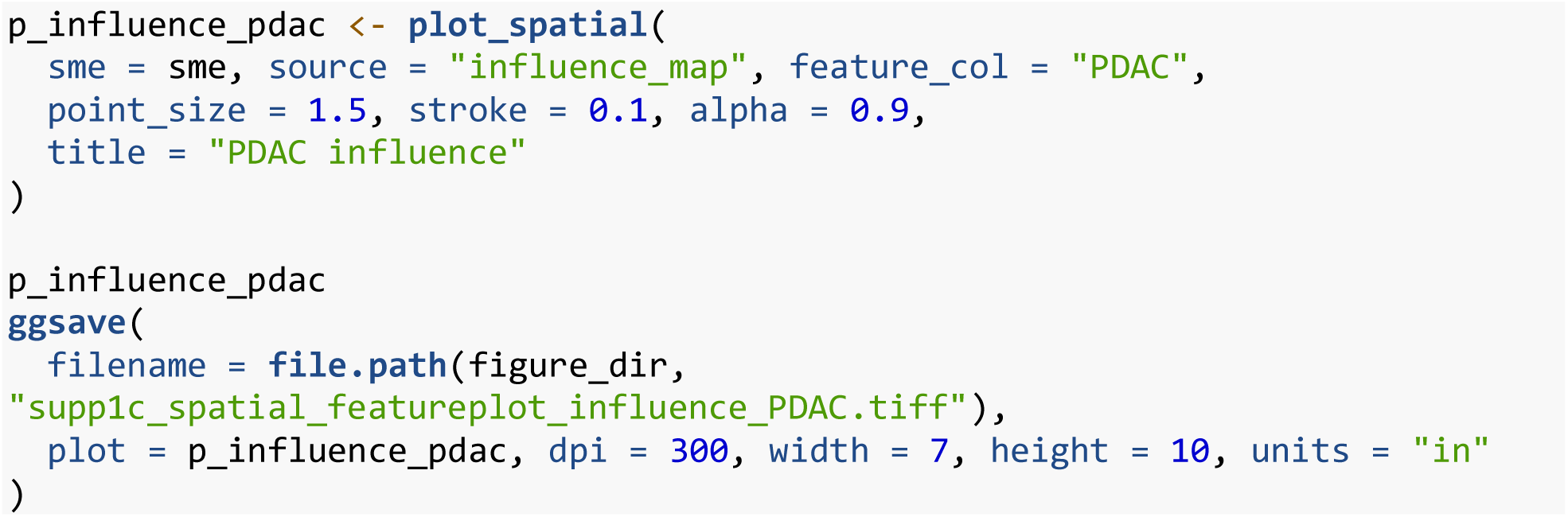

Compare this to the discrete PDAC column of hotspots(sme)$pattern from Section 2.B. PDAC influence extends continuously into non-PDAC cells nearby, rather than stopping abruptly at the border of the PDAC-labeled cells.

##### E. Threshold into influence hotspots

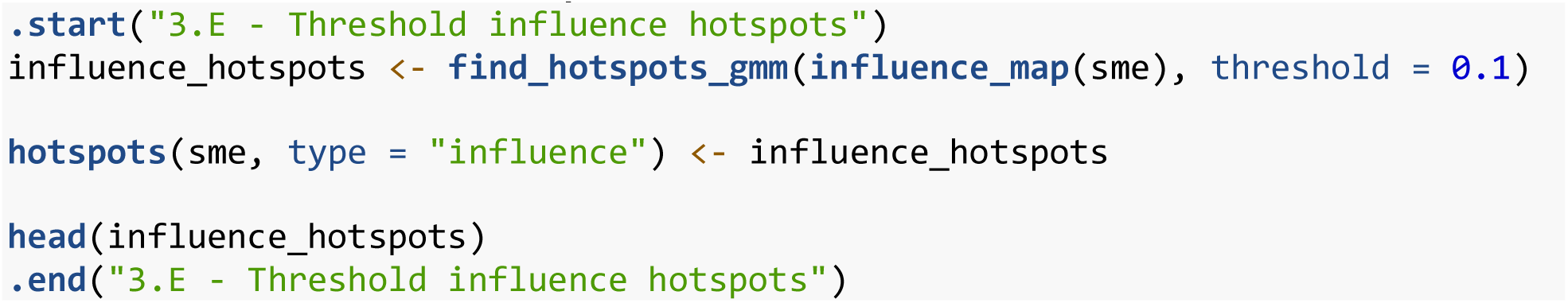

##### F. Visualize influence and pattern hotspots

source = “hotspots” reads feature_col from hotspots(sme, hotspot_type)

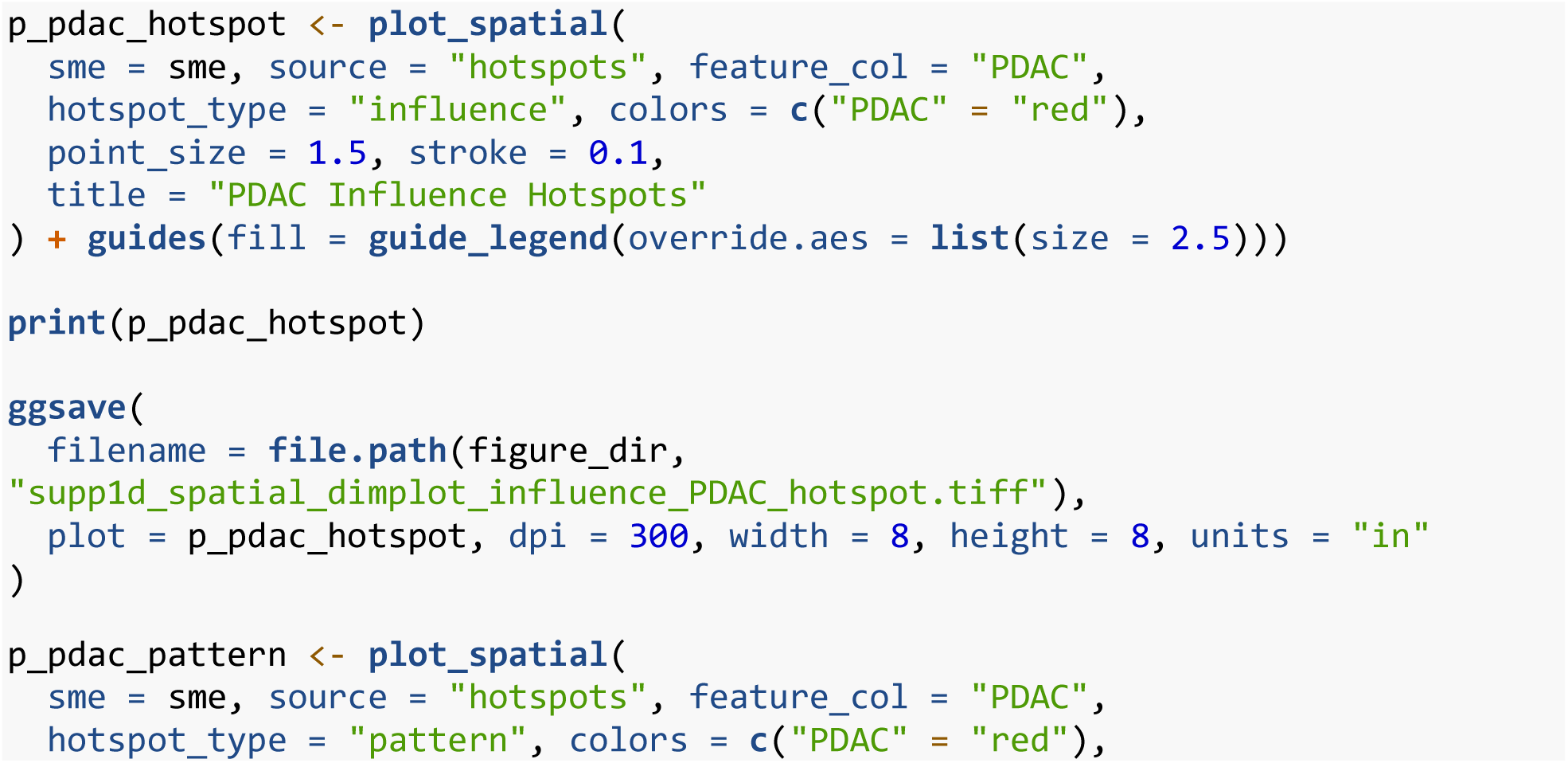
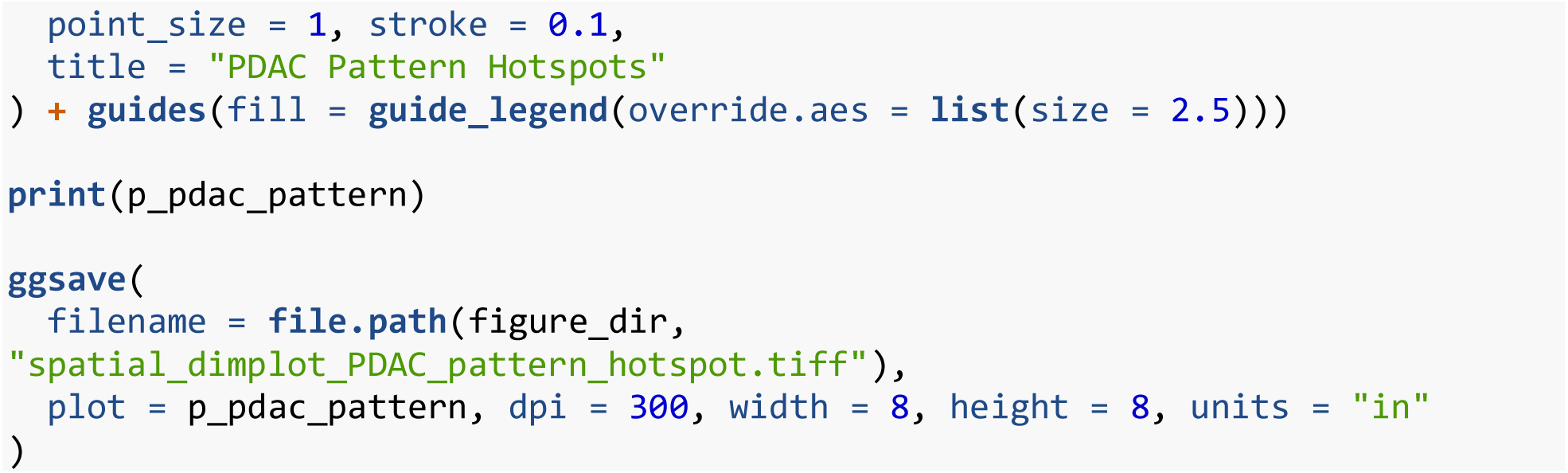

#### 4. Directed Overlap

With both pattern and influence hotspots on the SME, calculate_overlap_directed() runs exactly as it did on the bin-level SME in Procedure 2.

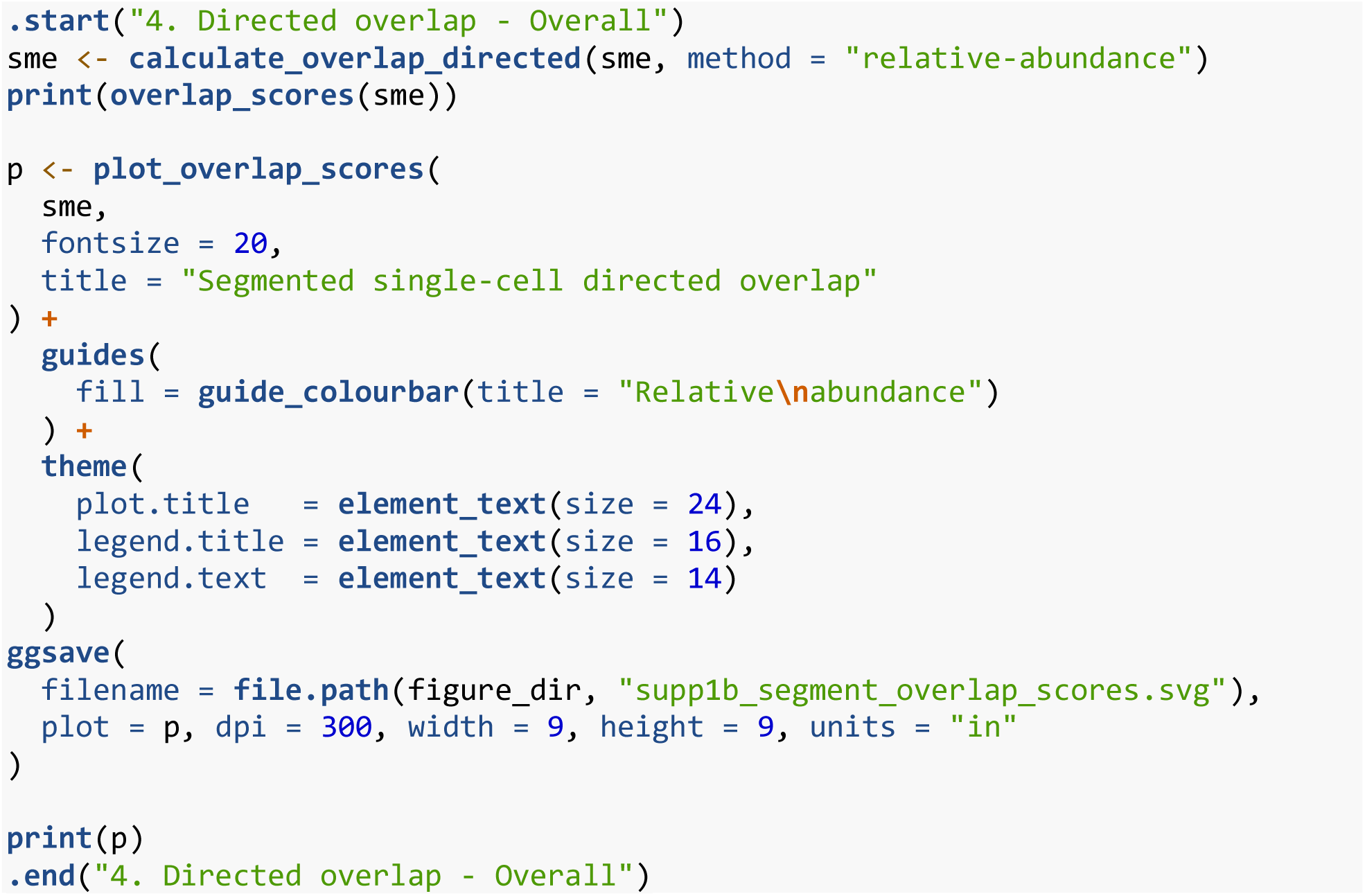

We’ll follow the PDAC/myCAF pair for the rest of this notebook: unlike CYCLING.MYELOID (only resolved at bin resolution), both PDAC and myCAF are clusters our single-cell annotation resolves.

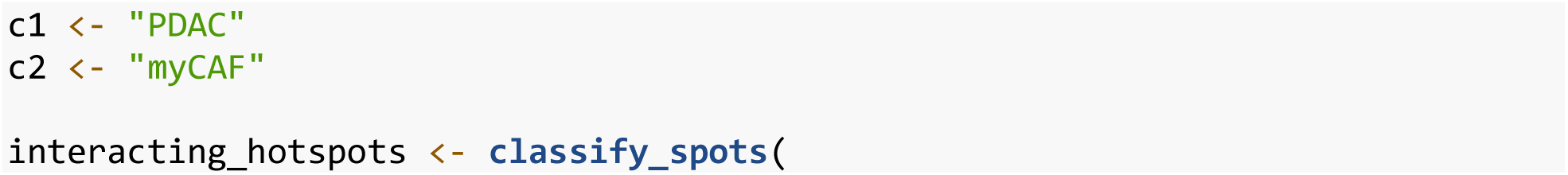
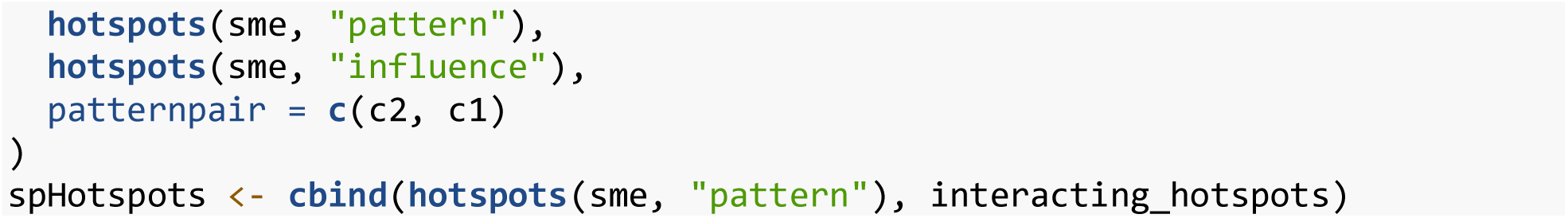

##### Forward direction

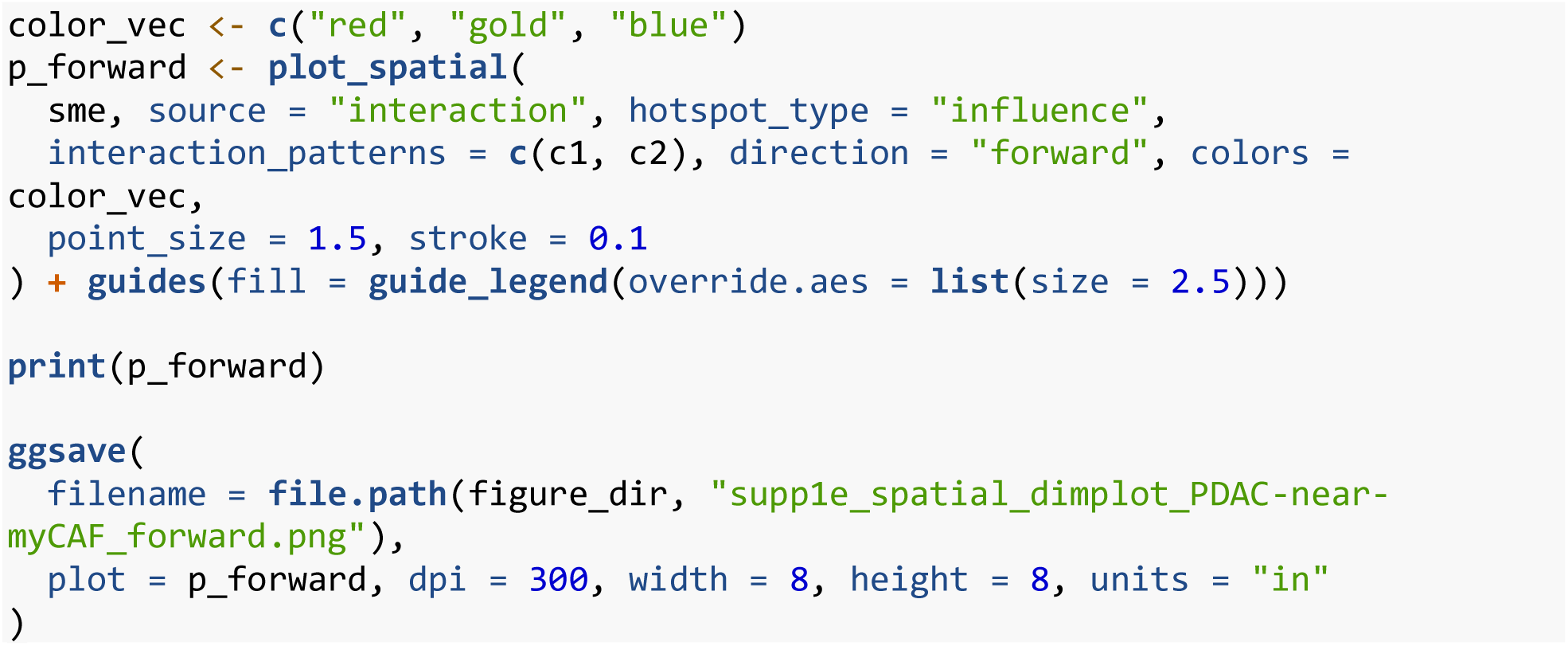

##### Reverse direction

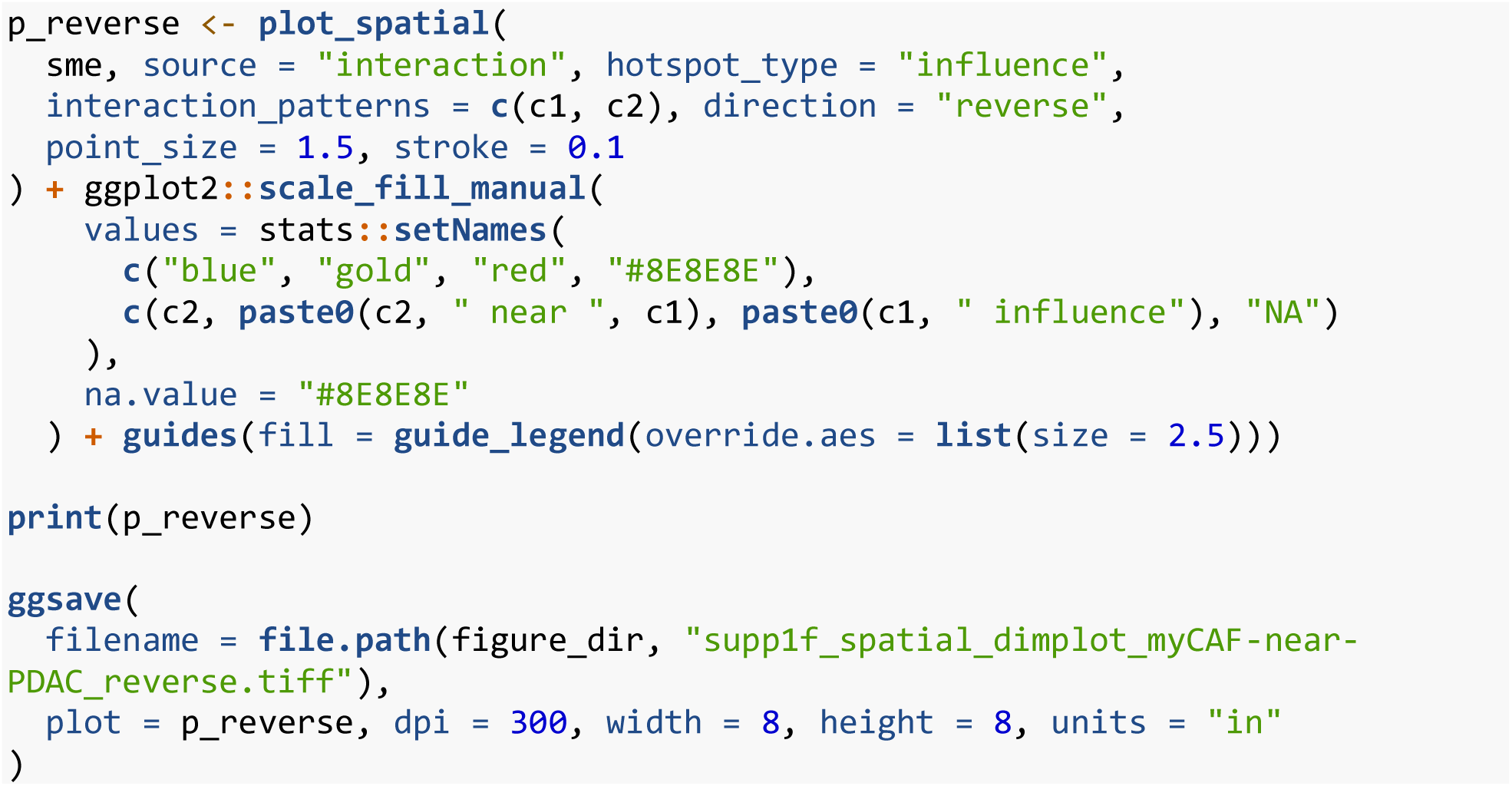

#### 5. Directed IMscores

As in Procedure 2, calculate_gene_scores_directed() t-tests and computes a Cohen’s D effect size for every gene, comparing celltype1_near_celltype2 hotspot regions against exclusive celltype1 hotspot regions, for every pattern pair. We compute all pairwise combinations of cell_types, as in Procedure 2.

**CRITICAL** You have to run calculate_gene_scores_directed() prior to calculate_gene_set_score() for ligand scores.

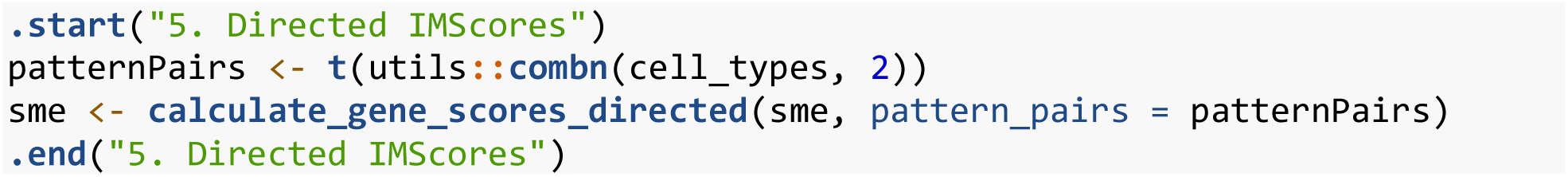

#### 6. Ligand Scores

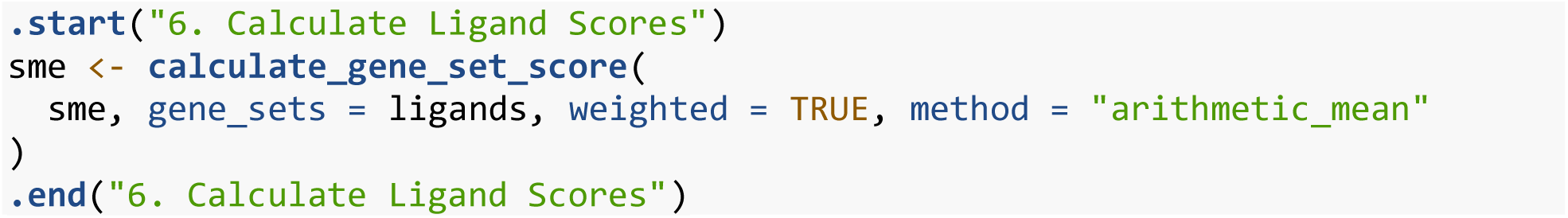

#### 7. Receptor Scores

calculate_gene_set_specificity() needs a *continuous* per-cell-type spatial pattern to bin cells into high/low expressors for each cell type (it takes the top/bottom quantiles of spPatterns[, ct] per cell type ct). In Procedures 1-2 that continuous input is the deconvolution-weight spatial_patterns(sme) slot; we never populated that slot here, since we have no deconvolution weights at single-cell resolution only hard cluster_label calls (Section 2.B) and calculate_influence()’s continuous influence estimates (Section 3). hotspots(sme, “pattern”) is a hard 0/1-style label per cell, unsuitable for quantile binning (Eq. 4), so we pass influence_map(sme) explicitly instead: it already has the exact barcode/y/x/<cell type> shape calculate_gene_set_specificity() expects.

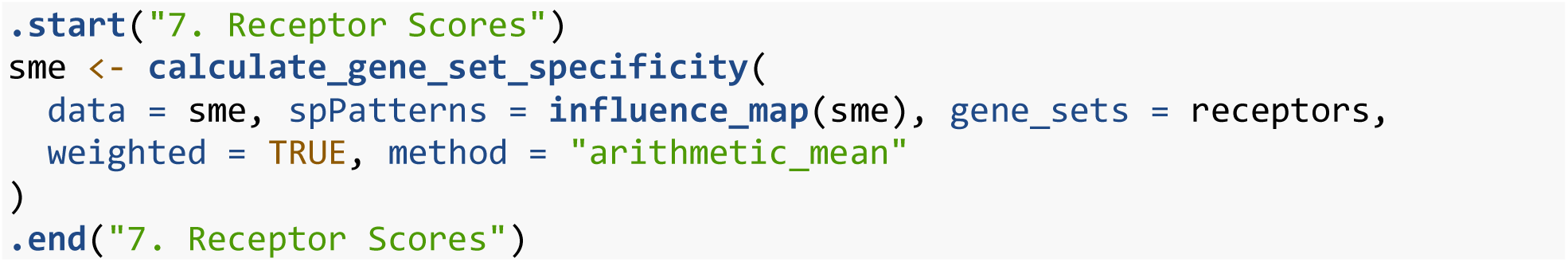

#### 8. L-R Scores

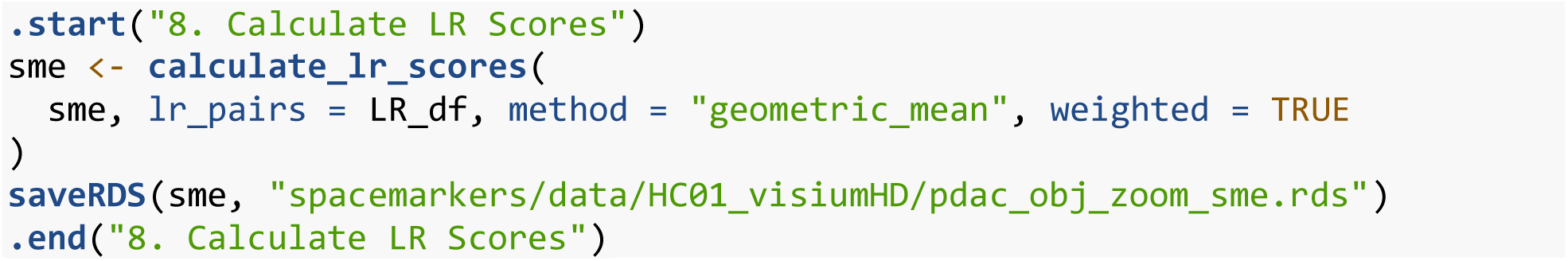

#### 9. Ranking Ligands and Receptors

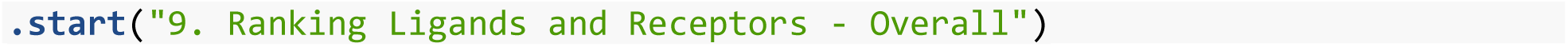

##### A. Create summary LR dataframe

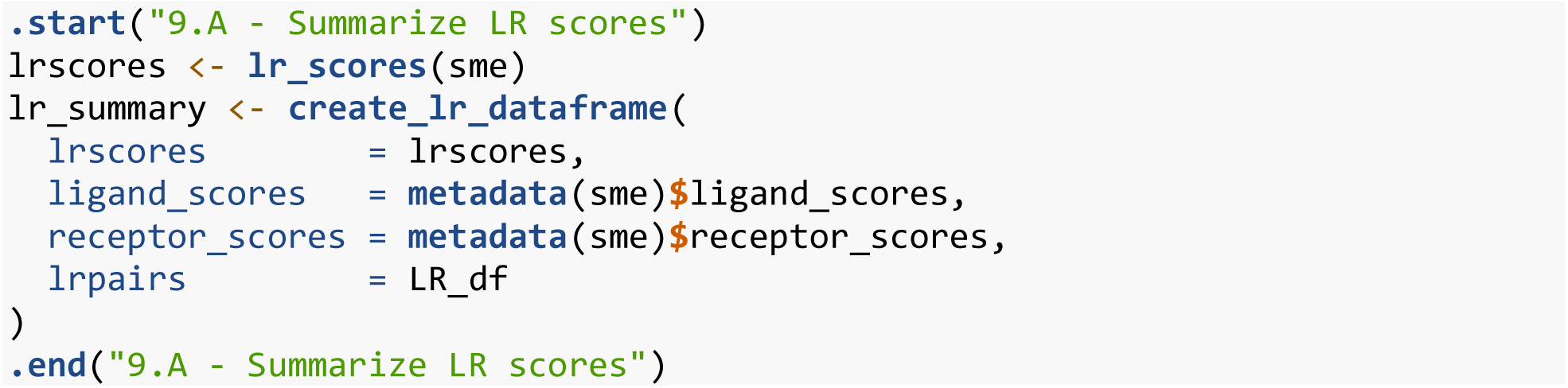

##### B. Top interactions and score palette

As in Procedure 2, take the top-scoring ligand-receptor pairs per source/target cell-type pair (here, the top 5), and build a shared palette from their range.

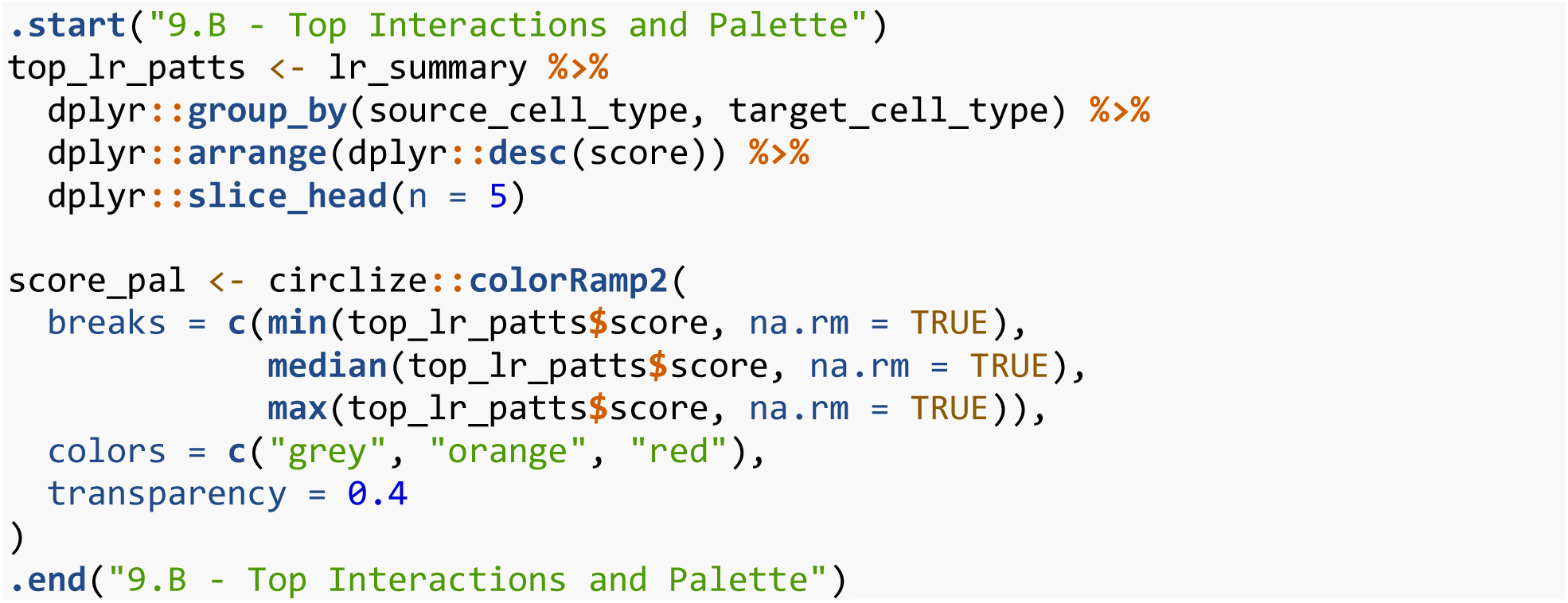

##### C. Circos: PDAC as Source

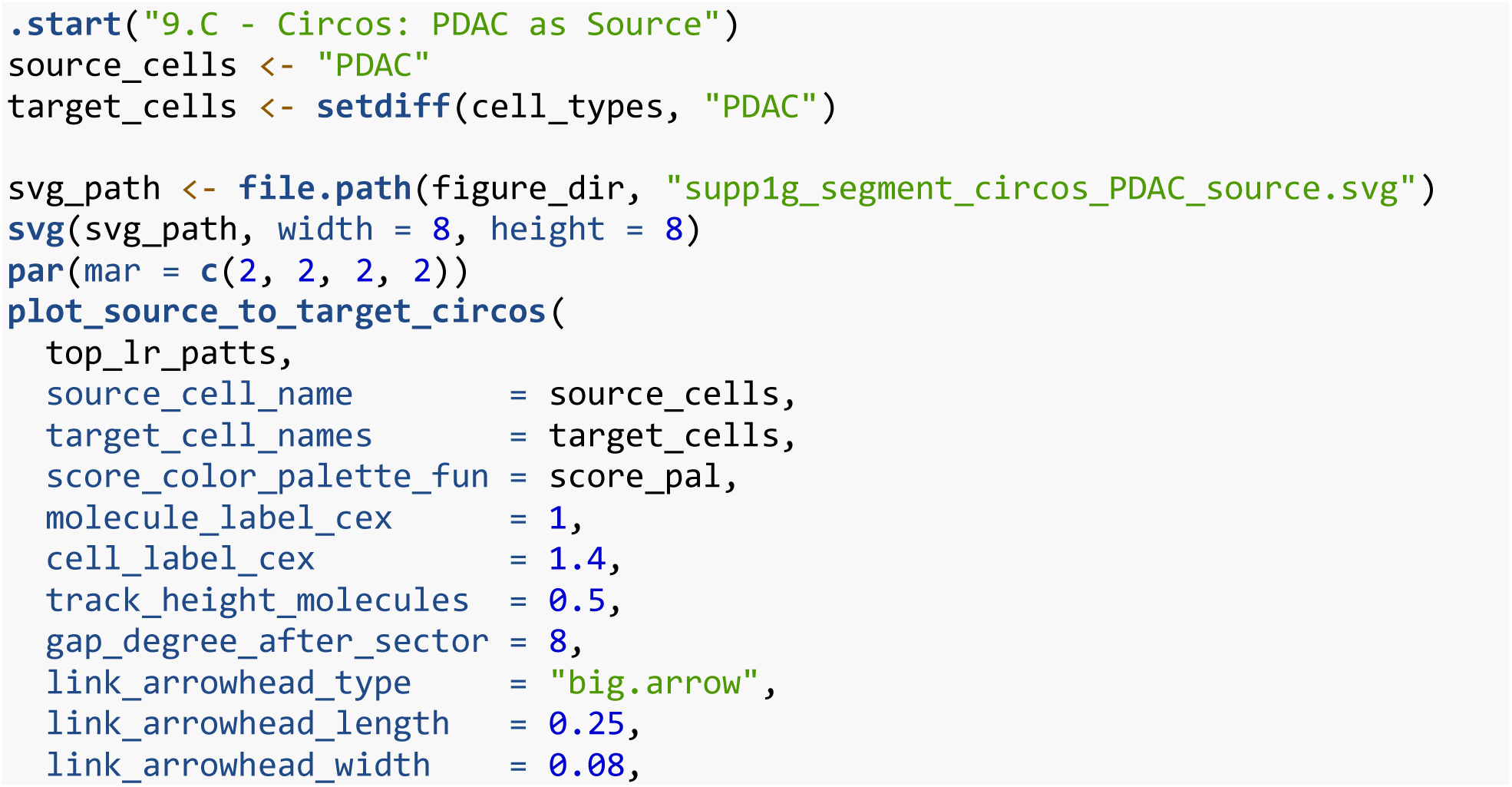
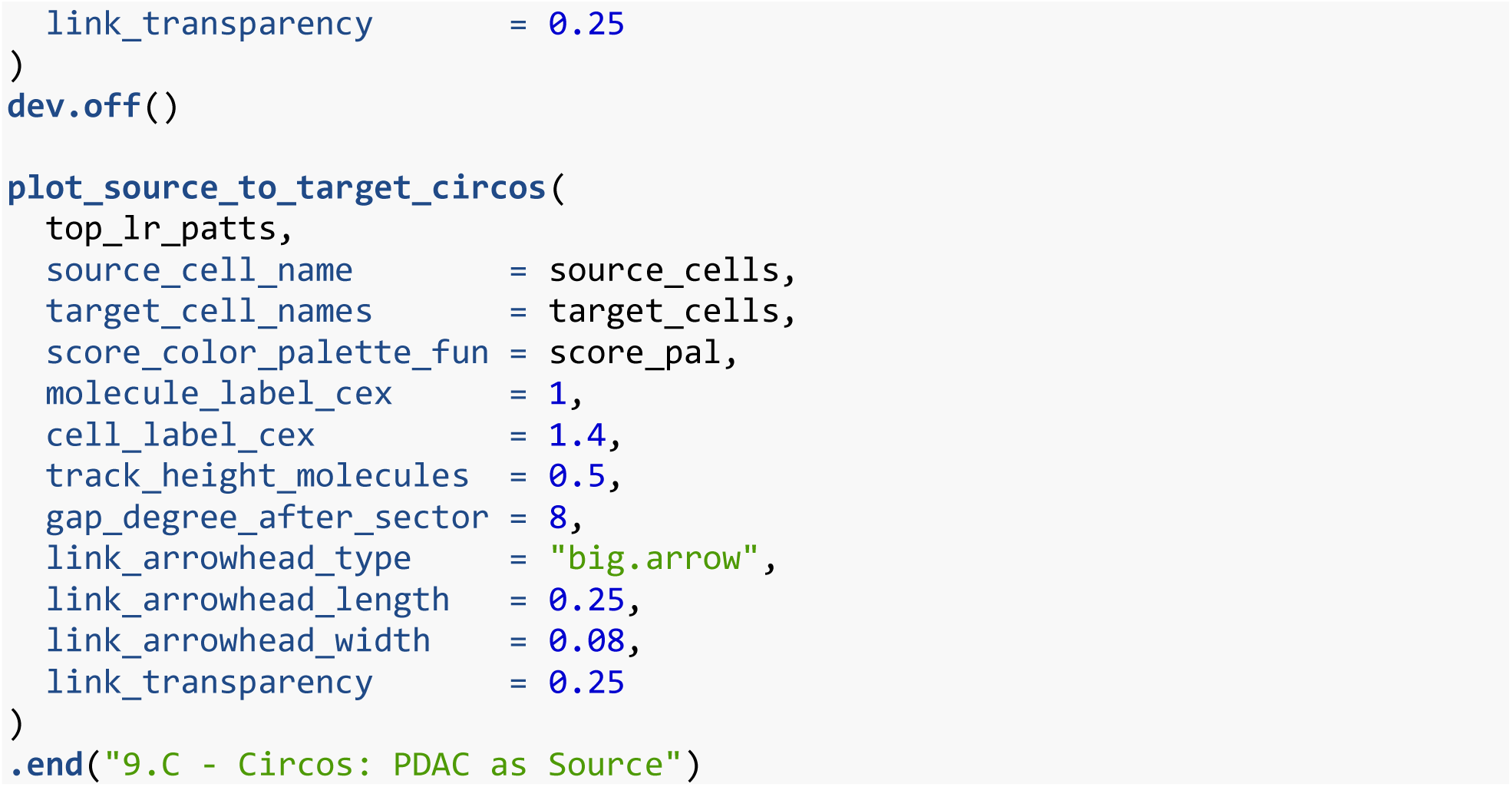

##### D. Circos: PDAC as Target

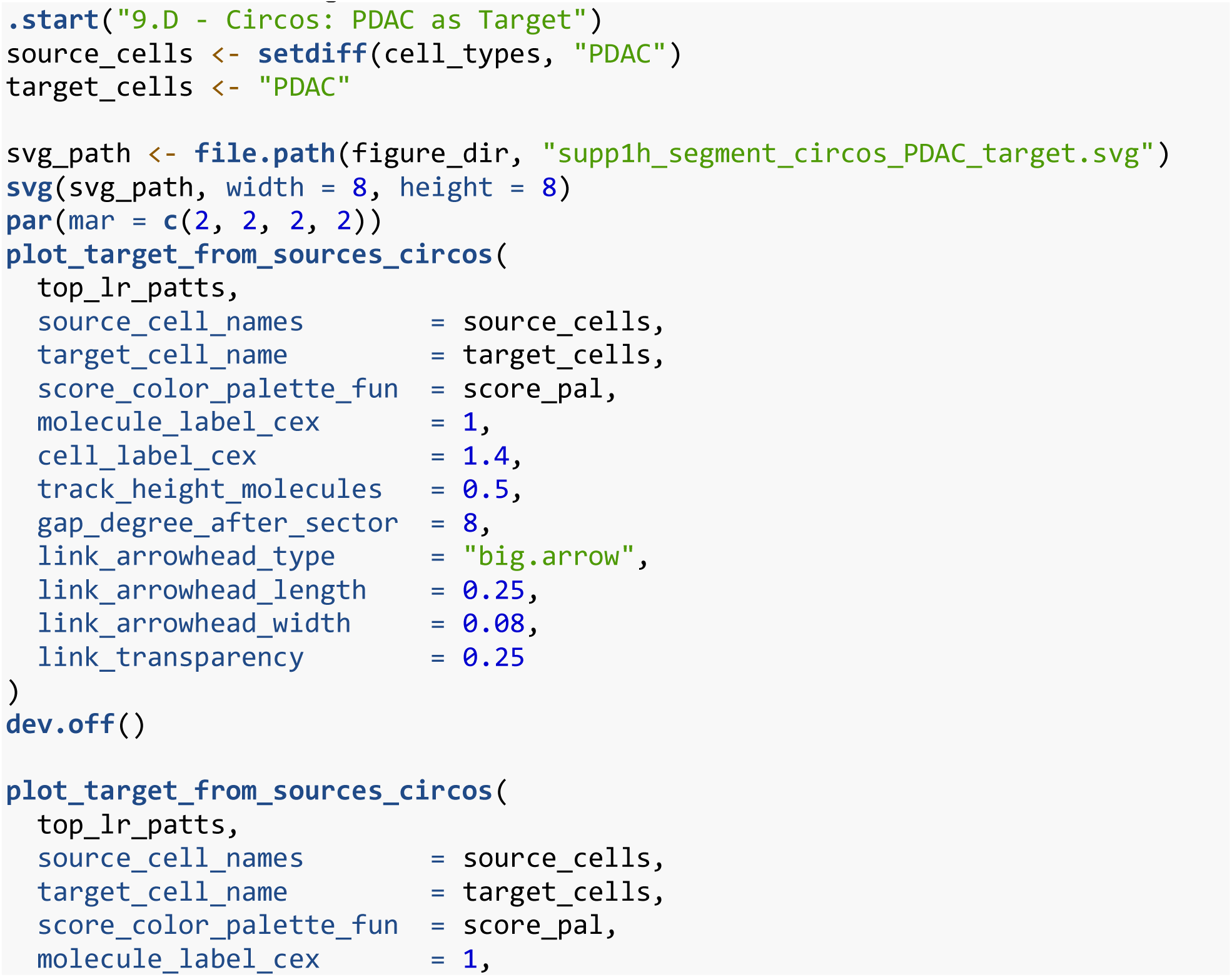
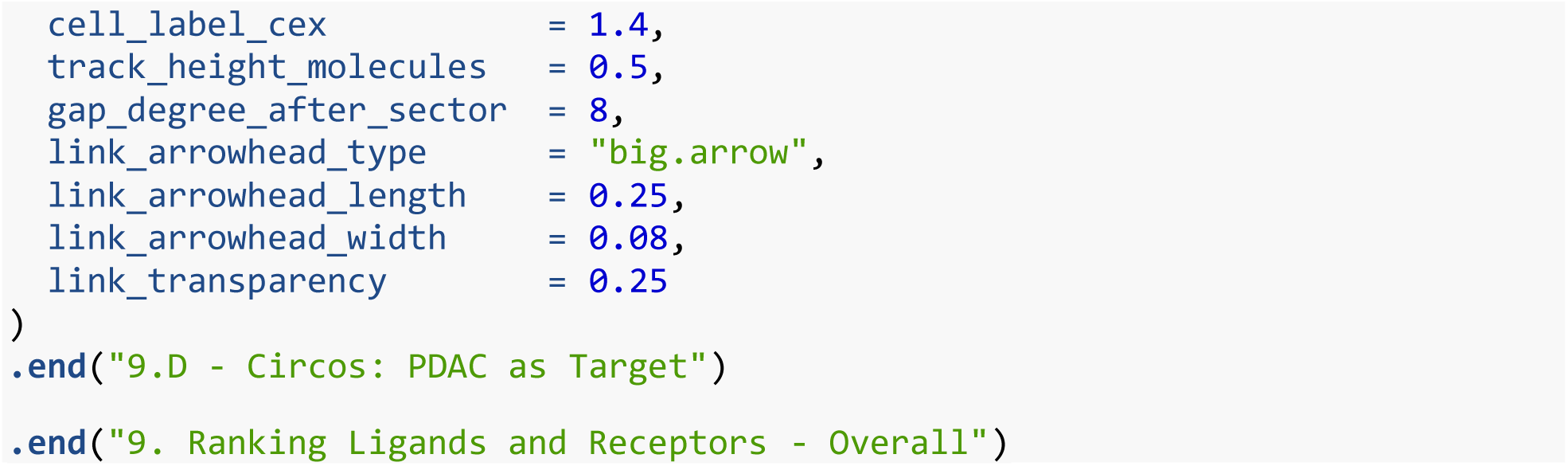

#### 10. Gene Set Enrichment Analysis (GSEA)

As in Procedure 2, the directed IMscores (Cohen’s D effect sizes from Section 5) rank genes for get_enriched_pathways(), run here for both directions of the PDAC/myCAF interaction.

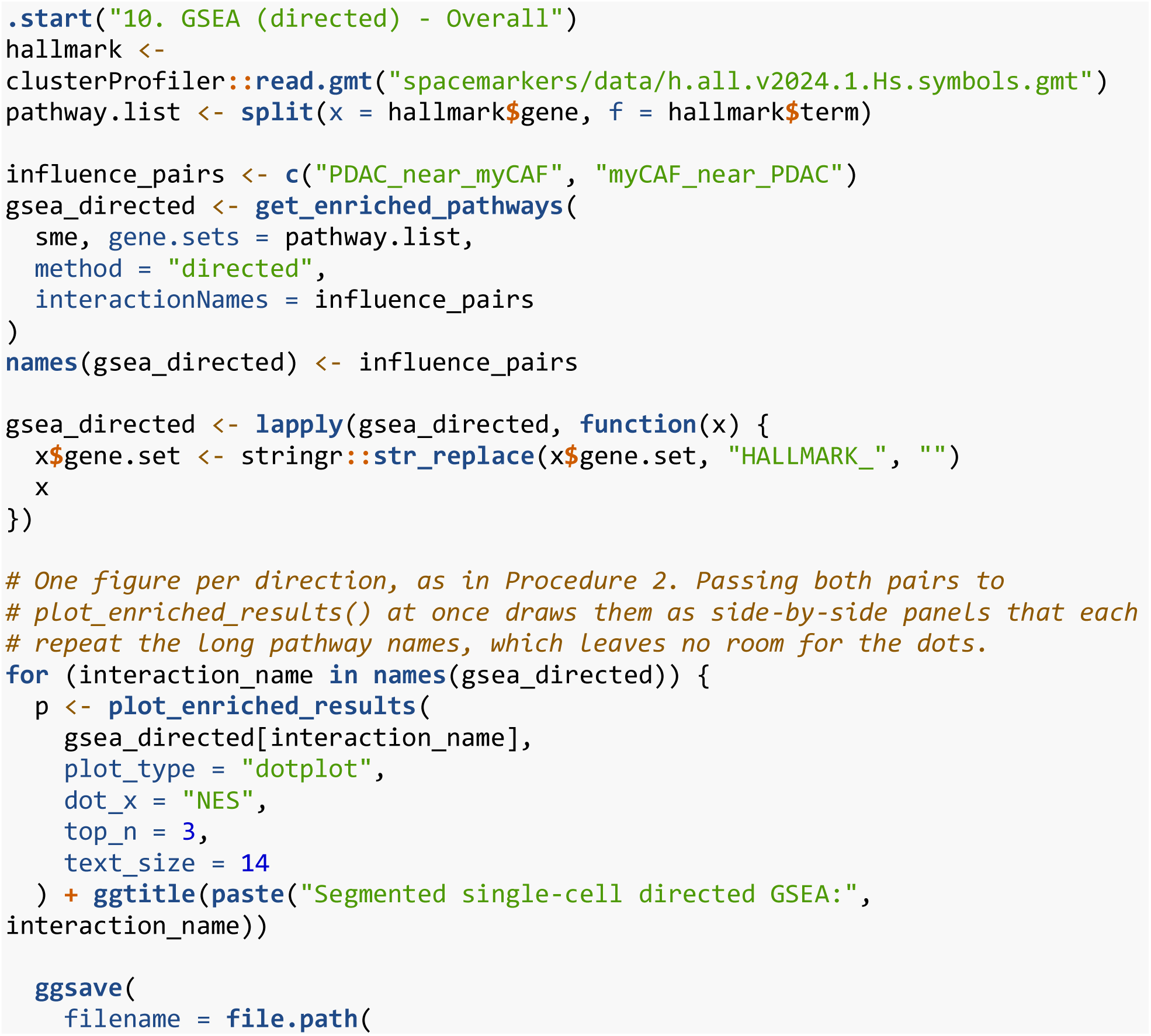
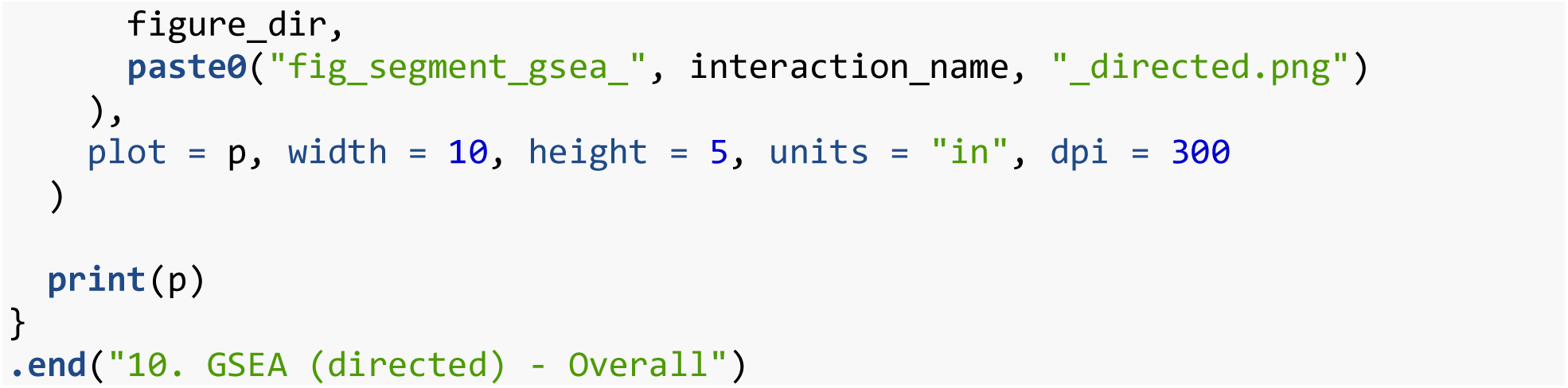

This completes single-cell-resolution directed SpaceMarkers on segmented data. Continue to **Procedure 4** to run the same pipeline through the SpaceMarkers Nextflow workflow, or to **Procedure 5** for the multi-sample extension of directed SpaceMarkers at bin resolution.

### Timing Summary

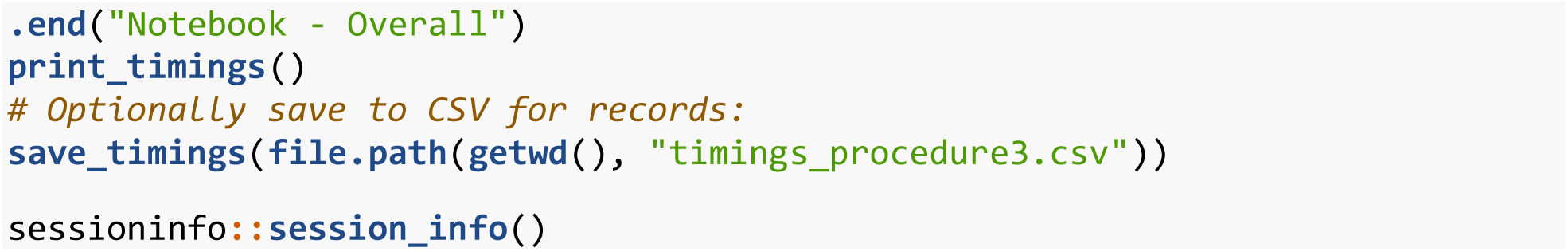

### Procedure 4: Nextflow Workflow About this notebook

This is **Procedure 4** of a six-part SpaceMarkers protocol series (see Procedure 0 for the full series overview). Procedures 1-3 ran SpaceMarkers interactively in R, one R function call at a time, for a single sample – useful for exploring parameters and generating figures, but tedious to reproduce or scale to many samples on a shared cluster. Procedure 5 then extends that same interactive approach across multiple samples. This notebook instead drives the *same* underlying SpaceMarkers steps through the project’s **Nextflow** workflow (nextflow/main.nf), which:

- reads a CSV **sample sheet** describing where each sample’s data lives,
- runs the full undirected/directed pipeline per sample inside containers (so results are reproducible regardless of the local R environment, OS, or package versions – and so this notebook works unchanged for any collaborator with Docker installed, not just the author’s machine), and
- writes its outputs to disk rather than to an in-memory R session, so they can be picked back up in Procedure 5 (e.g. the sme_list.rds file loaded near the start of Procedure 5) or with the multi-sample orchestration functions in R/multisample.R directly.

A single main.nf now handles standard Visium, VisiumHD, and AnnData (.h5ad) input alike – there is no separate HD-specific entrypoint anymore. It also auto-picks undirected vs. directed analysis per sample based on spot count (>= 10000 spots runs directed), unless overridden via --sm_directed true/--sm_directed false.

We first build and run a sample sheet for a single sample (mirroring the sme/sme_ud construction in Procedure 1), then build and run a multi-sample sheet covering the same five VisiumHD samples used in Procedure 5.

**NOTE** The file paths below are hard-coded to the author’s own machine. Before running this notebook, replace every spatial/features/--outdir path with the equivalent locations on your own system.

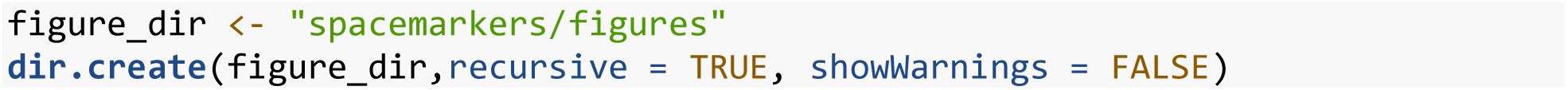

### Procedure

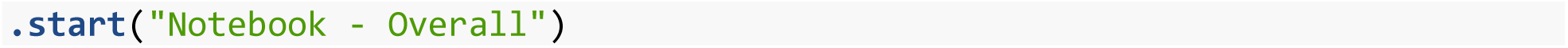

#### 1. Get sample sheet

The Nextflow workflow does not take raw file paths directly on the command line; instead it reads a small CSV **sample sheet** with one row per sample, giving each sample a name (sample), the path to its data – a Visium/ VisiumHD directory or an .h5ad file (spatial) – and the path to its cell-type/pattern annotation CSV (features).

##### 1.A Create sample sheet

Here we build a one-row sample sheet for the same Colorectal Cancer Visium sample used to demonstrate SME construction in Procedure 1, Section 1.A.

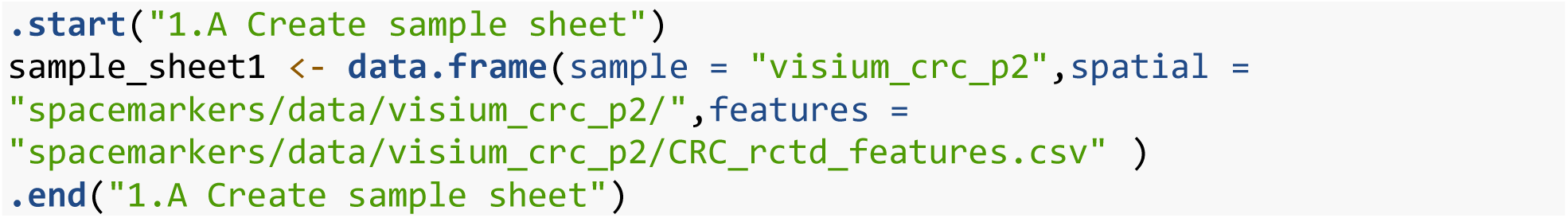

**PAUSE POINT** This version of the coordinates file has tissue_positions.csv in the spatial directory. Please download the probe_set.csv from the 10X Visium website and copy it to the spatial directory in visium_crc_p2. SpaceMarkers uses the probe_set.csv or .parquet file to determine which version of Visium is being used

##### 1.B Write sample sheet to file

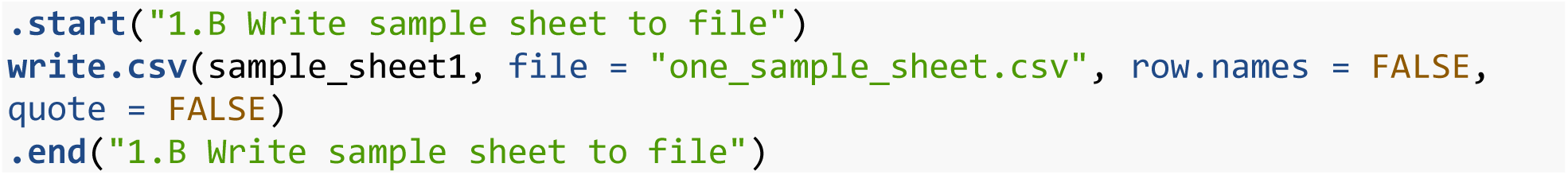

#### 2. Nextflow single sample run

With the sample sheet written to disk, we can now hand it to Nextflow. This section checks that the required dependencies (Java and Nextflow itself) are available, then runs the single-sample workflow (main.nf) against one_sample_sheet.csv.

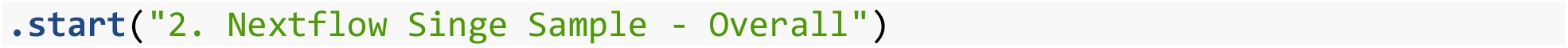

##### 2.A Check dependecies

**CRITICAL STEP** Note you need to make sure that java is installed on your system. You can do this from https://www.java.com/en/download/manual.jsp or brew install –cask <u>temurin@21</u> on MAC

**CRITICAL STEP** Docker must be installed *and running* before Section 2.B – the pipeline runs each step inside a container, so Nextflow will fail immediately otherwise.

**macOS setup:**

1. Download Docker Desktop: https://www.docker.com/products/docker-desktop/ (or brew install --cask docker in Terminal).
2. Open the downloaded file and drag Docker.app into Applications.
3. Launch Docker Desktop from Applications (first launch may ask you to grant some system permissions – accept them).
4. Wait for the whale icon in the menu bar to stop animating and show “Docker Desktop is running.”
5. Verify in Terminal: docker info should print without errors (this is what the code chunk below does).

**Linux setup (Ubuntu/Debian example):**

1. Install Docker Engine:

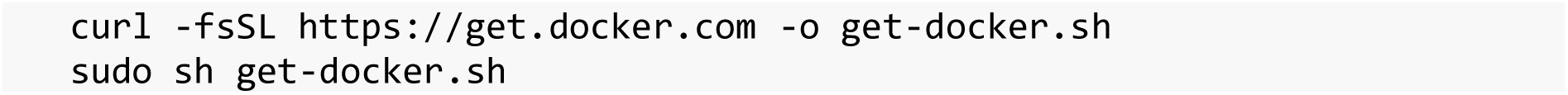
2. Let your user run docker without sudo: sudo usermod -aG docker $USER

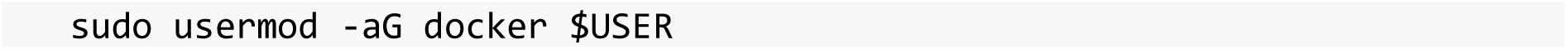

then log out and back in (or run newgrp docker in your current shell) for the group change to take effect.
3. Make sure the Docker service is running:

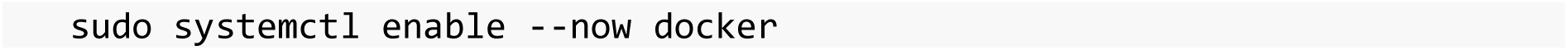
4. Verify: docker info should print without errors.

**CRITICAL STEP (Apple Silicon Macs)** This container image is published for amd64 only, so Docker runs it under emulation. If a run fails with something like wrong args for environment subassignment or N parallel job(s) did not deliver a result during the undirected/directed scoring step, that’s a forked worker not finishing in time inside the Docker Desktop VM – increase the VM’s resources: Docker Desktop > Settings > **Resources** (or **VM resources**) > raise **CPUs** to at least --max_cpus + 1-2, and **Memory** as high as your Mac can spare (16GB+ if available) > **Apply & Restart**. Also confirm **Settings > General > “Use Rosetta for x86_64/amd64 emulation on Apple Silicon”** is enabled.

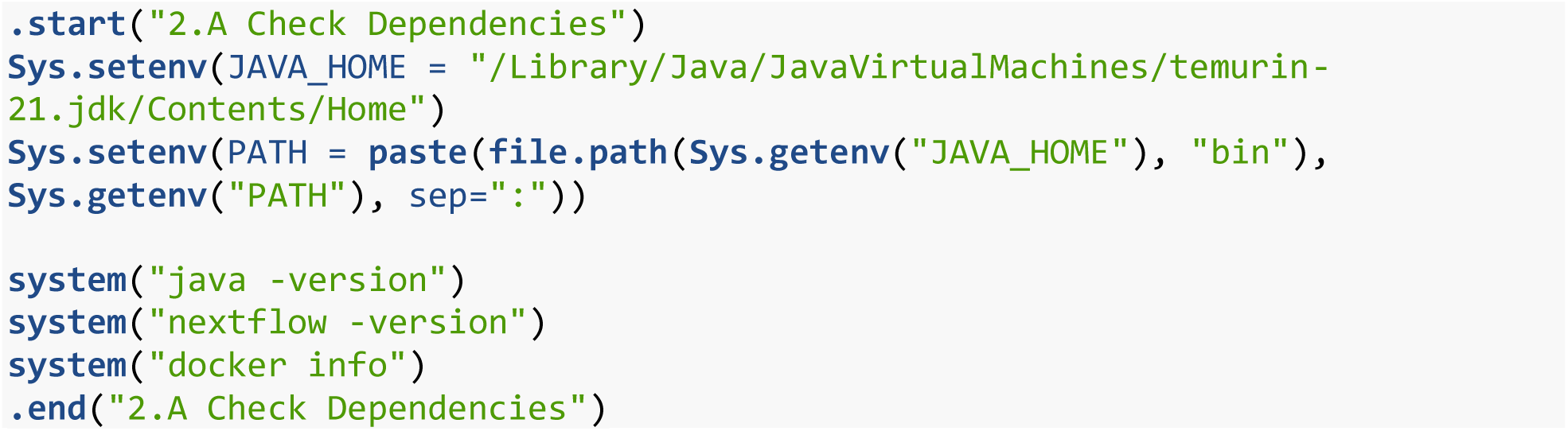

##### 2.B Download Main.nf

Download main.nf and copy to your working directory: https://github.com/DeshpandeLab/SpaceMarkers/tree/main/nextflow/main.nf

Here I downloaded the entire Main folder. We’re running the project’s main.nf/spacemarkers.R exactly as published, unmodified – the container it runs in already has everything it needs baked in, so there’s nothing local to install beyond Java, Nextflow, and Docker itself (Section 2.A).

The command below (and its system() wrapper in the next chunk) runs the Nextflow pipeline itself: --input points at the sample sheet from Step 1.B, --outdir is where per-sample SpaceMarkers outputs will be written, and -profile docker runs each pipeline step inside a container. -profile docker is required, not optional: the pipeline script loads the SpaceMarkers package from a path that only exists inside that container image, so it fails immediately outside of one.

-c docker_init.config layers in a few extra Nextflow settings without touching any file inside SpaceMarkers-main:

- docker.runOptions = ‘--init’ – good practice for any containerized R process using fork-based parallelism (BiocParallel::MulticoreParam), since a container’s main process otherwise runs as PID 1, which has nonstandard child-reaping behavior on Linux.
- trace.overwrite/timeline.overwrite/report.overwrite/dag.overwrite – without these, Nextflow refuses to rerun against an --outdir that already has a trace file from a previous run (blocks even -resume, since the check happens before resume logic ever runs).
- process { withName: ‘SPACEMARKERS’ { container = … } } – **pins the image Nextflow actually pulls for the SPACEMARKERS process**, overriding the digest hardcoded in the published main.nf. A bare process.container = ‘…’ is *not* enough here: it only sets the default container for processes that don’t already declare their own, and SPACEMARKERS declares one explicitly inline – only a withName selector, which has higher precedence than an inline directive, can actually override it. We’re using this to point at a newer image Dima rebuilt from current main (sha256:64e06f8b4c8a5e717a9c9364d68d7bb6d310cd04901139e2b99b25cc8366fadf), which fixes a load10X() bug in the originally published image: it used to keep spots present in expression/coordinates but absent from the features CSV, padding their pattern values with NA instead of dropping them, which crashed calculate_influence() downstream with “some mark values are NA in the point pattern X”. **This is Dima’s suggested interim fix** while he works out a way to track the latest build automatically; once main.nf itself points at a current image by default, this override can be removed.

Save the docker_init.config chunk below as a file once, alongside this notebook.

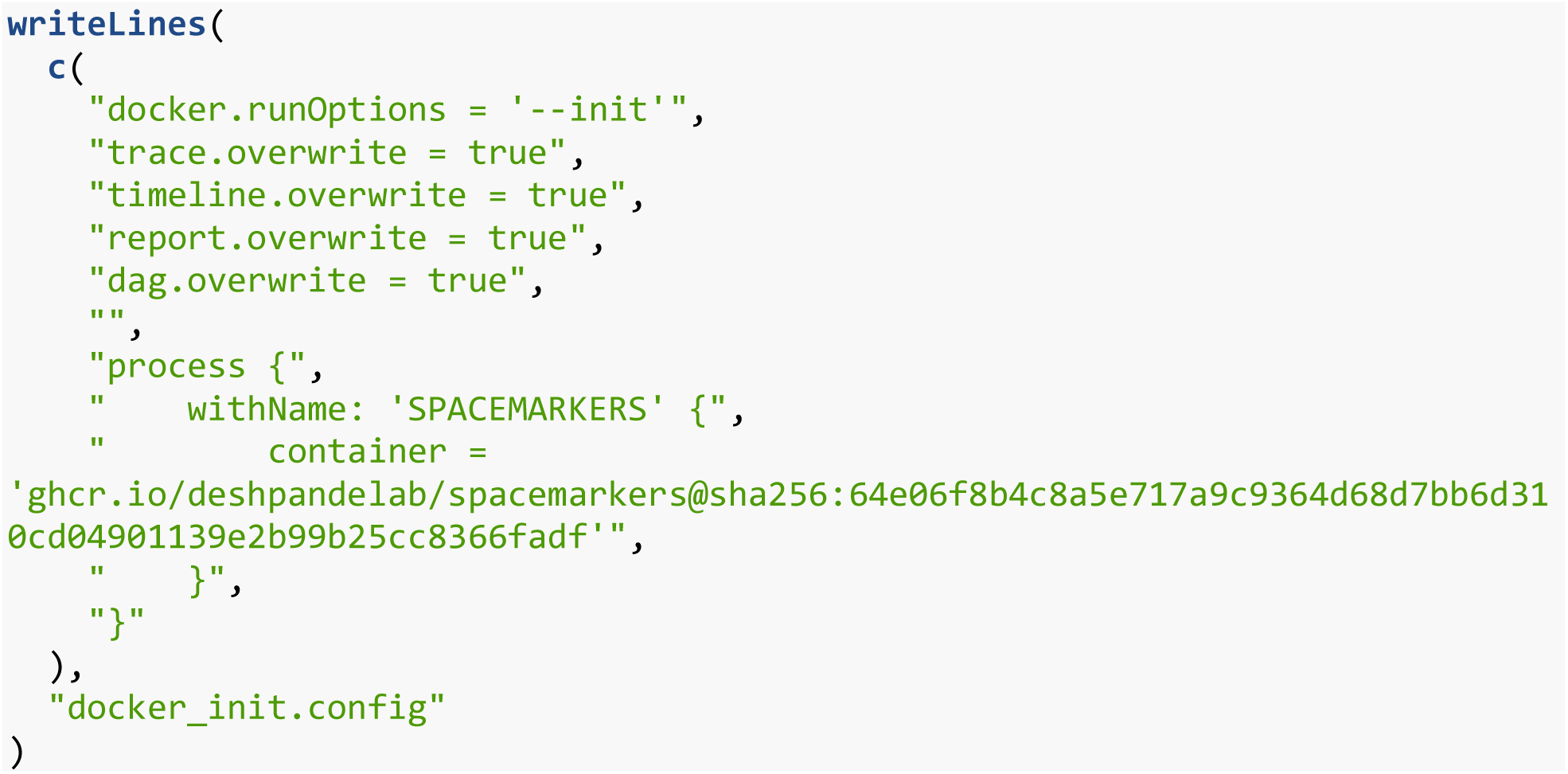

nextflow run SpaceMarkers-main/nextflow/main.nf –input one_sample_sheet.csv –outdir spacemarkers/outputs/visium_crc_p2/nextflow_outs -profile docker -c docker_init.config – max_memory 24GB –max_cpus 6

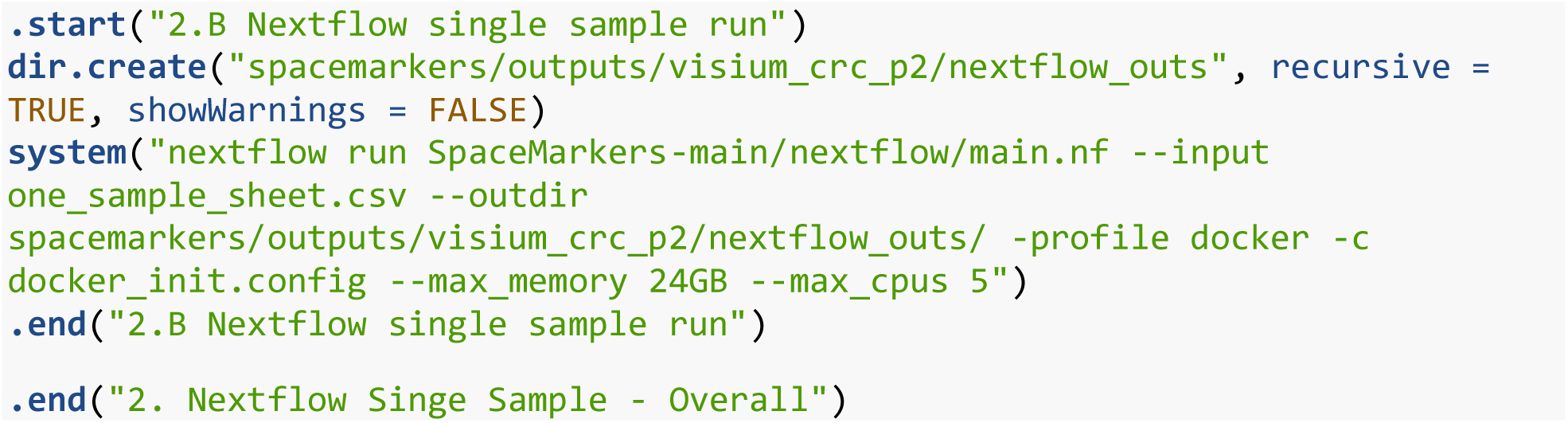

#### 3. Set-up multi-sample

Now we repeat the sample-sheet pattern from Section 1, but for all five VisiumHD samples used in the multi-sample analysis in Procedure 5 – three Tumor samples and two NAT samples. Each sample gets its own row with its data directory and RCTD cell-weight annotation file.

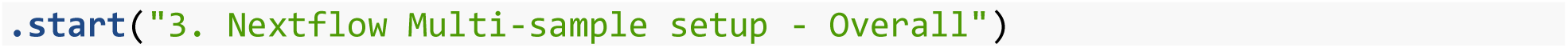

##### 3A. Sample names and paths

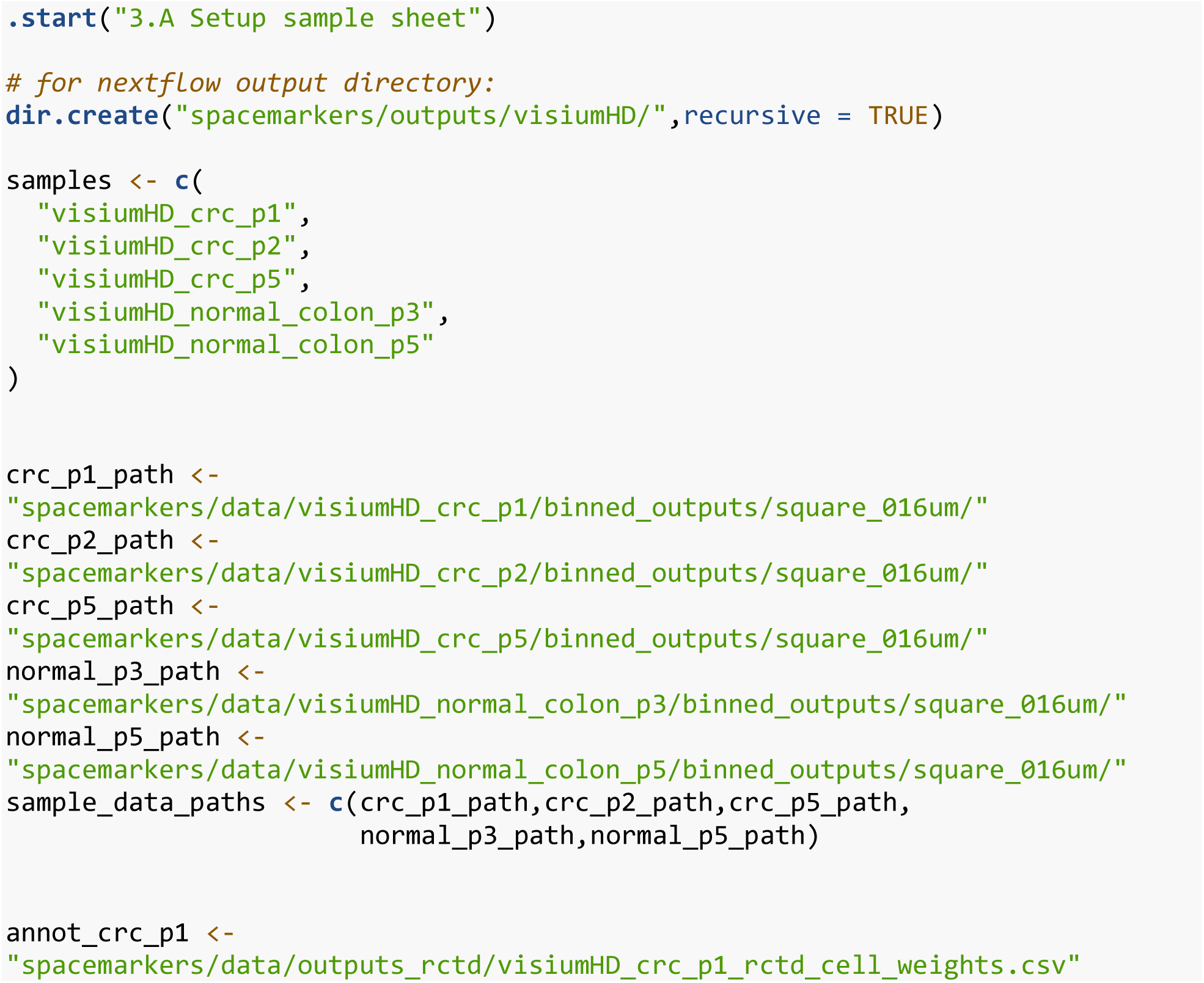
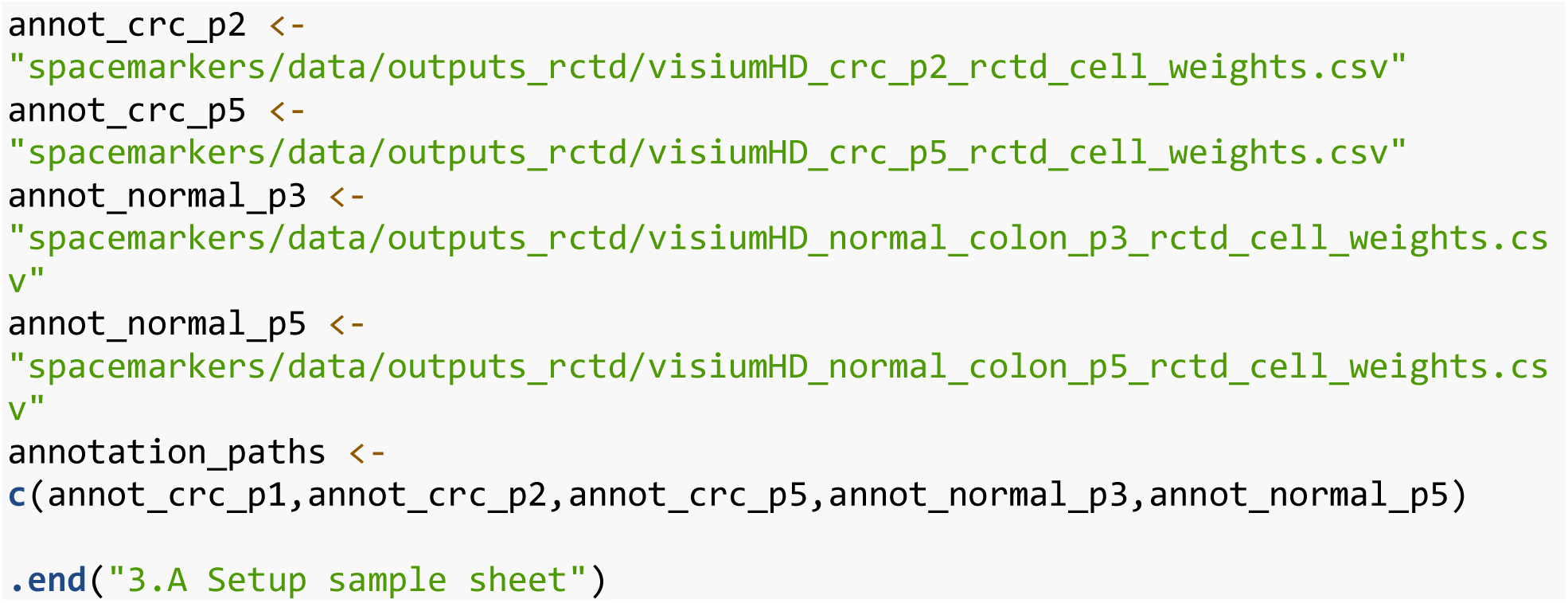

##### 3B. Create multi-sample sheet dataframe

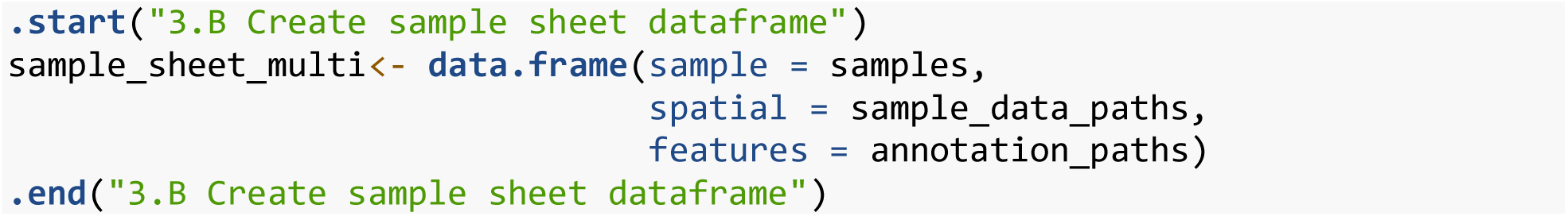

##### 3C. Save multi-sample sheet

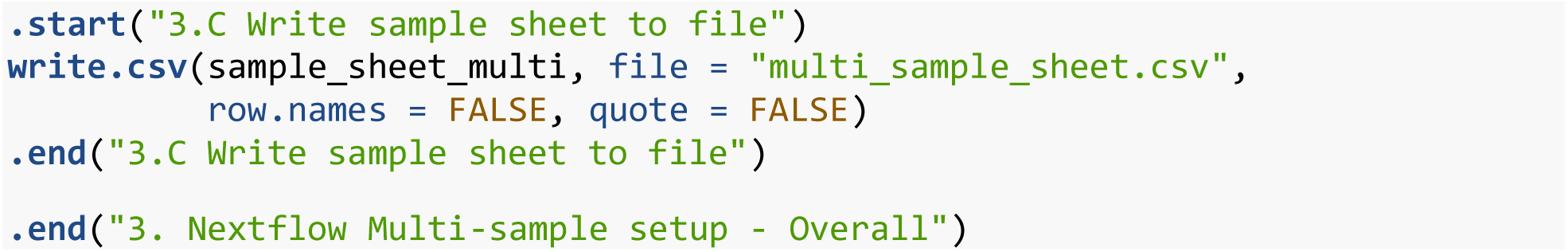

#### 4. Run multi-sample

Finally we hand the multi-sample sheet to the same main.nf entrypoint used in Section 2, which runs the same per-sample pipeline across all five samples, writing each sample’s output to its own subdirectory under --outdir. Because these are VisiumHD samples (tens of thousands of spots per sample), main.nf will automatically run each of them in directed mode rather than undirected, with no extra flags needed. This is the Nextflow equivalent of the lapply()-over-sme_list pattern used throughout Procedure 5.

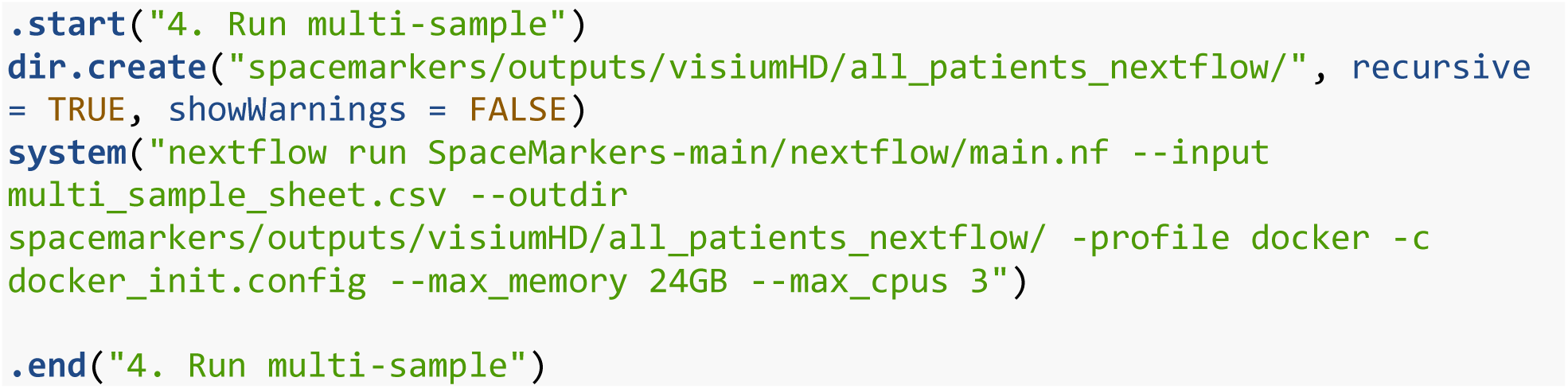

This completes the Nextflow workflow. Continue to **Procedure 5** for the same multi-sample analysis run interactively in R instead. The remaining chunks below summarize how long each step in this notebook took.

### Timing Summary

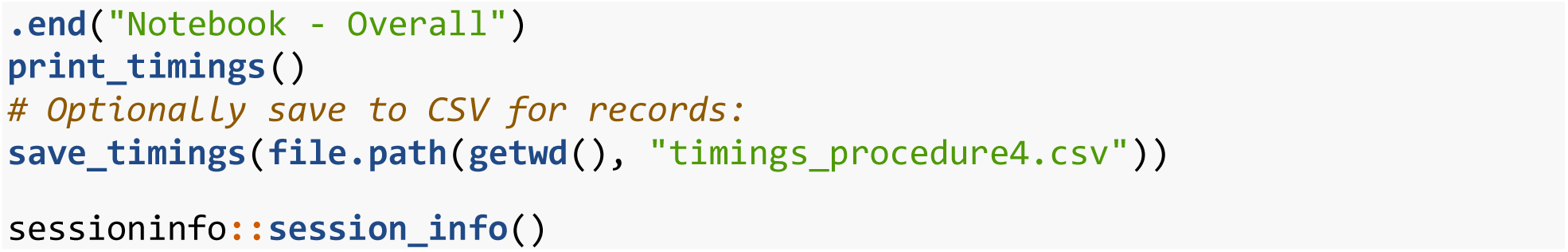

### Procedure 5: Multi-Sample Analysis

#### About this notebook

This is **Procedure 5**, the last of a six-part SpaceMarkers protocol series (see Procedure 0 for the full series overview). Procedures 1 and 2 ran undirected and directed SpaceMarkers, respectively, on a *single* sample each, and Procedure 3 ran directed SpaceMarkers at single-cell resolution on segmented VisiumHD data. Procedure 4 showed how to run that same single-sample pipeline through Nextflow instead of interactively. Here we extend the bin-level **directed** workflow across *multiple* VisiumHD samples spanning two conditions – colorectal cancer tumor tissue (“Tumor”) and normal adjacent tissue (“NAT”) – using the multi-sample orchestration functions in R/multisample.R. These functions run the same per-sample steps from Procedure 2 across a named list of samples, then summarize, rank, and visualize results at both the cell-cell-interaction level and the individual-gene level, across samples and conditions.

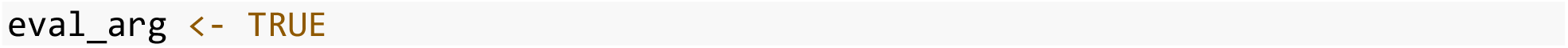

#### Load Package

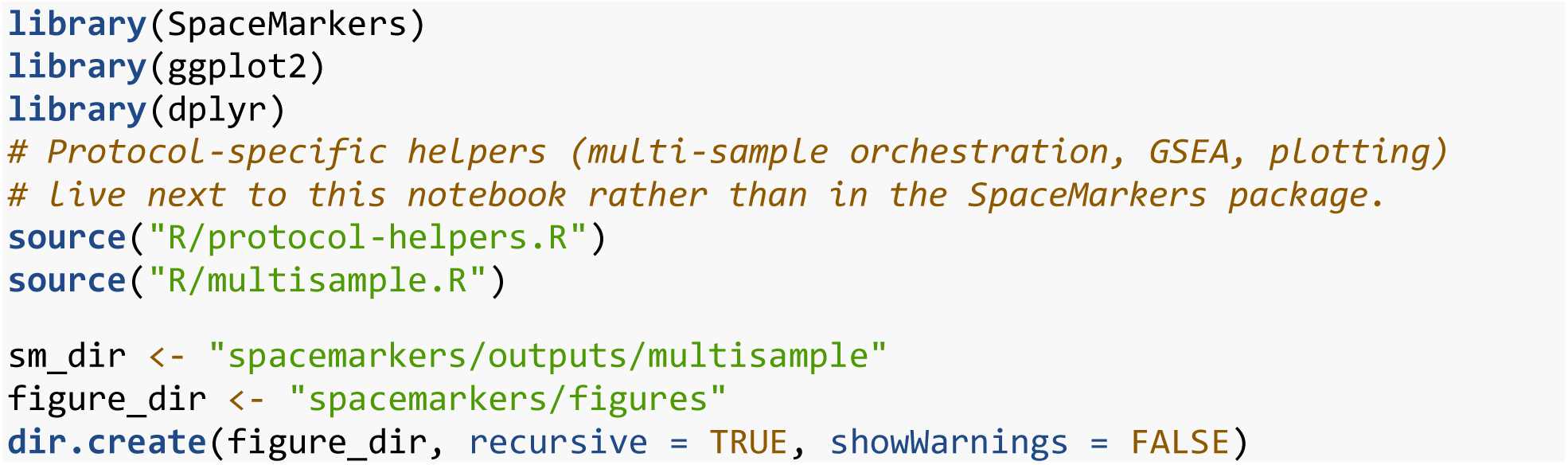

### Procedure

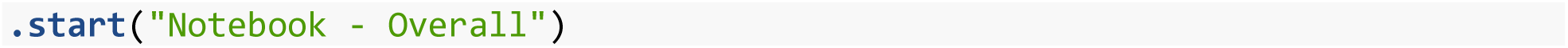

### Inputs

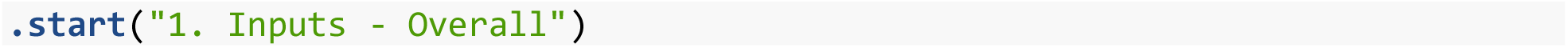

#### 1. Generate SpaceMarkersExperiment list obj

##### A. Counts and Coordinates

As seen in Procedure 1 and 2, we can create a SpaceMarkers Experiment object with multiple samples with the load10x function. As visium HD has many more spots the good_gene_threshold is set higher.

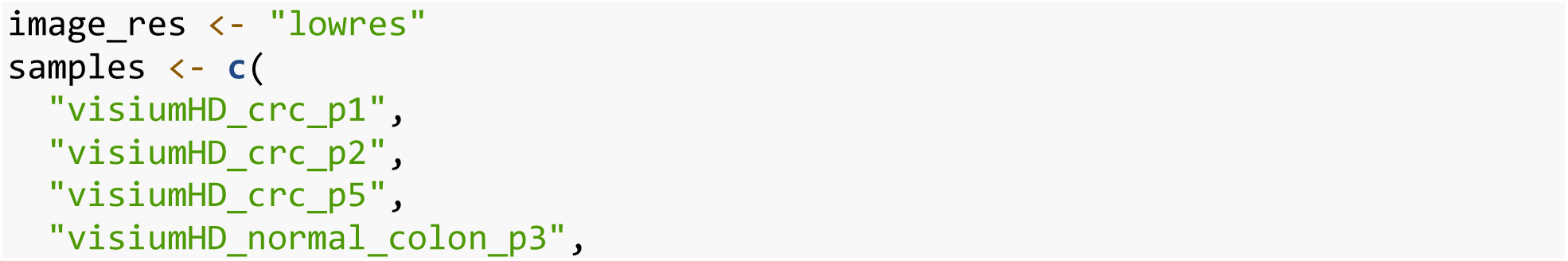
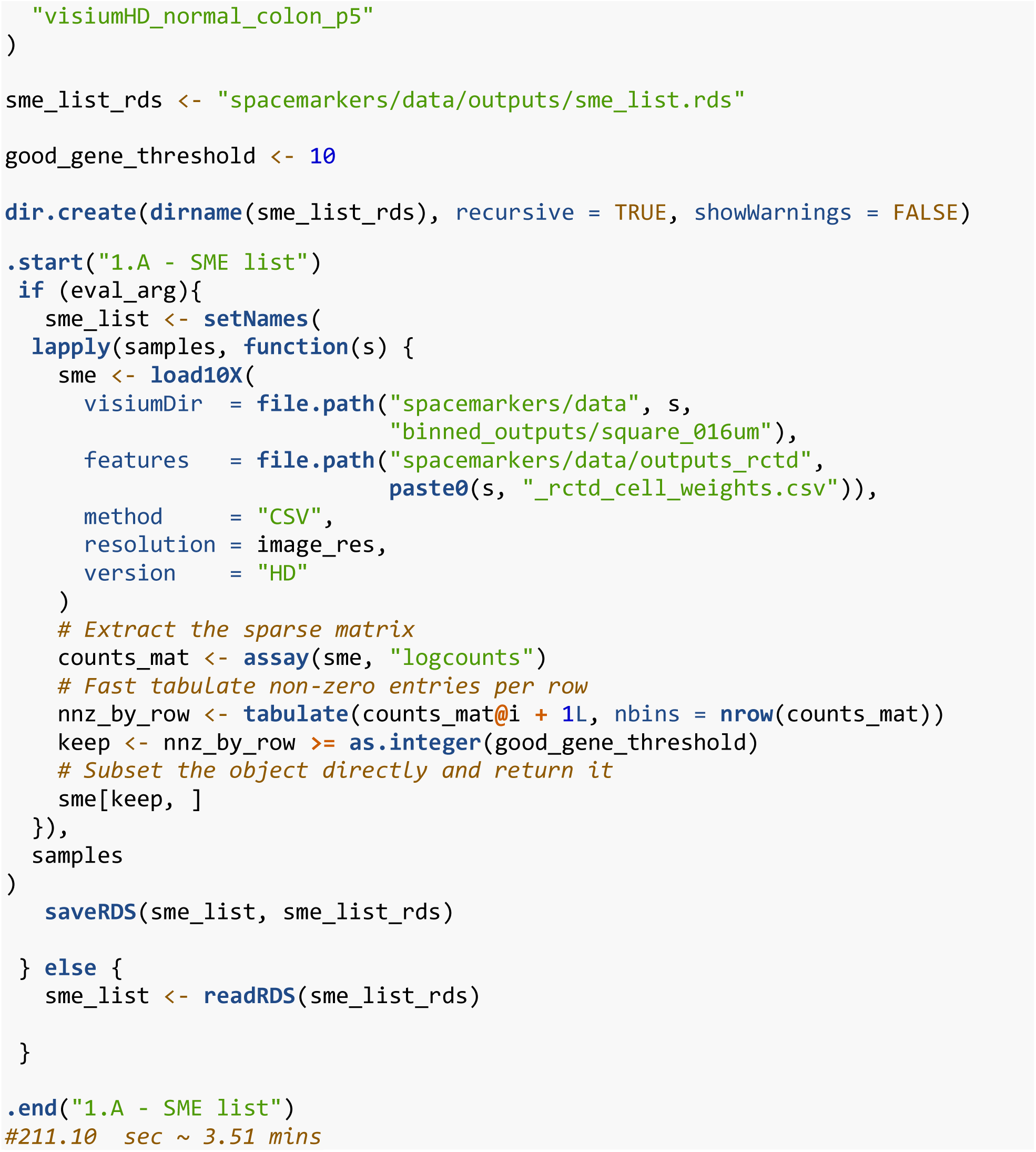

##### B. Filter

Genes are limited to ligands and receptors to more directly assess cell-cell communication. Furthermore, we filter spots that potentially have missing data from the weights

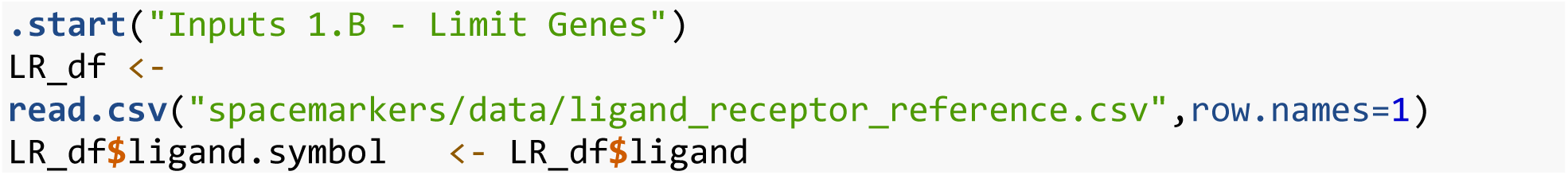

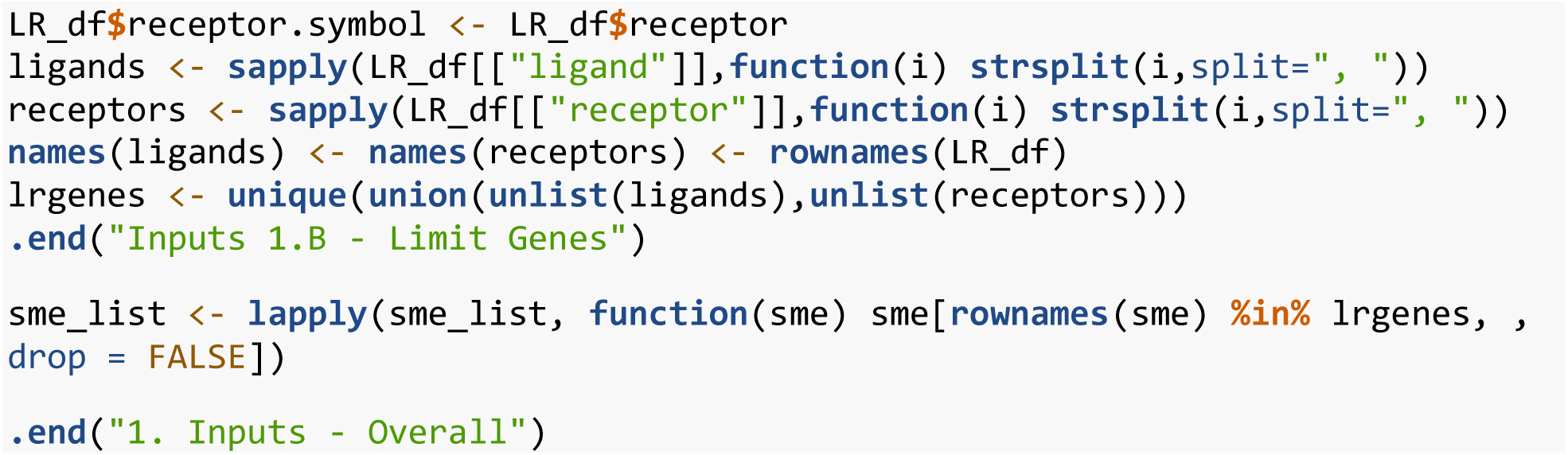

#### 2. Spatial pattern and spatial influence hotspots

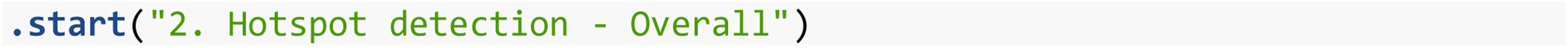

Just as in Procedure 2, we compute pattern and influence hotspots for each sample individually, then quantify the directed overlap between every pair of cell types. Wrapping this in lapply() over sme_list is the core idea behind every multi-sample function in this notebook: run the same single-sample step across all samples, then combine.

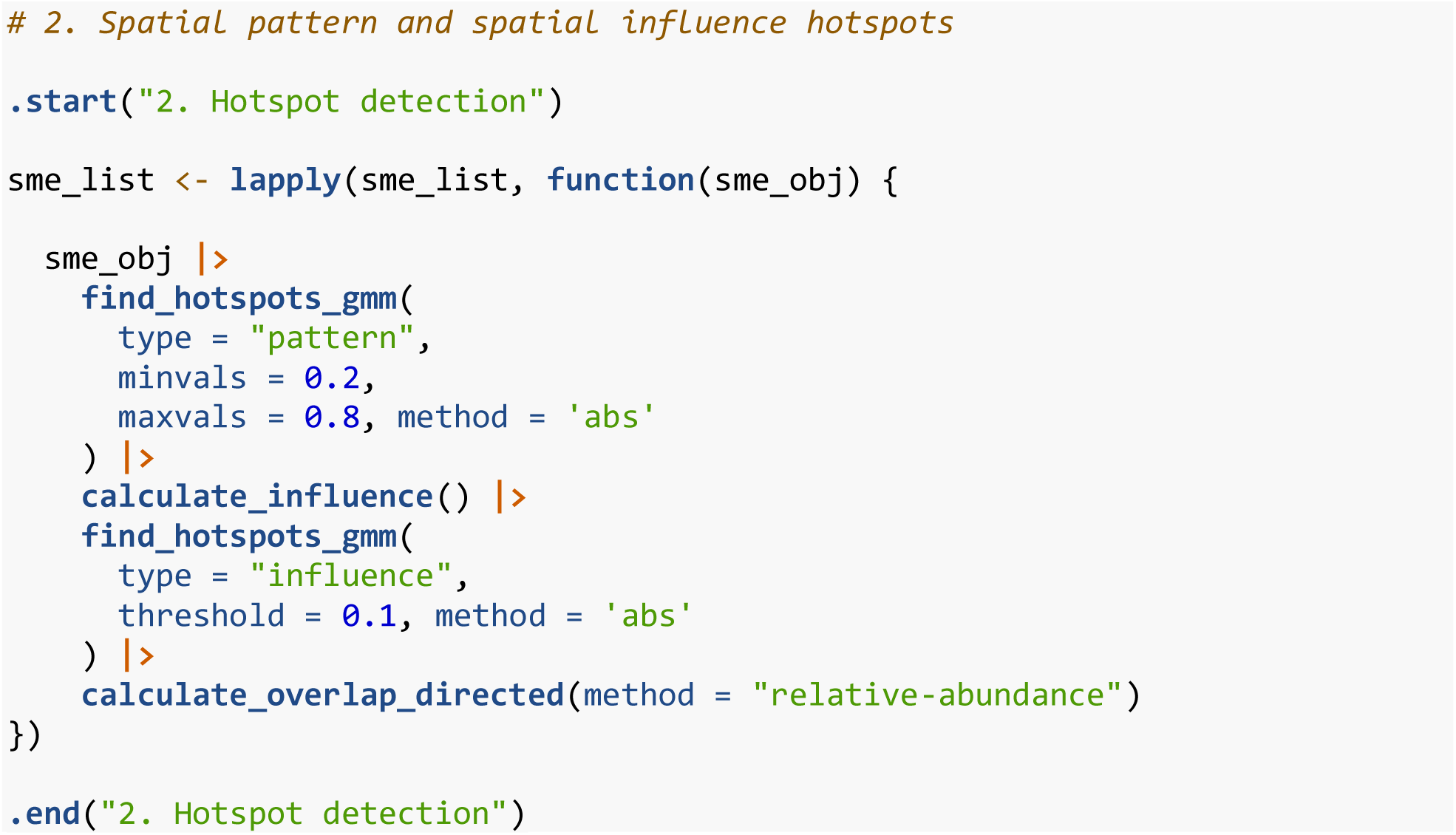

#### 3. Hotspot overlap analysis

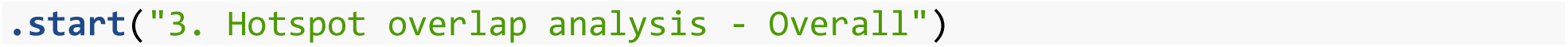

##### A. Calculate multi-sample overlaps

Compute the overlap score per cell type interaction per sample

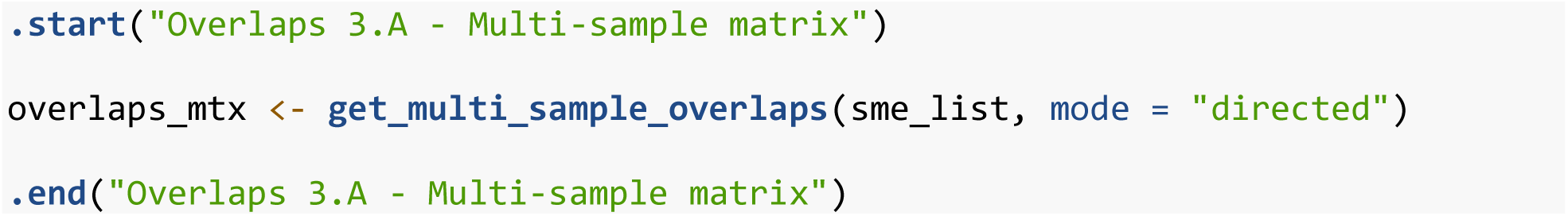

##### B. Quantify per condition overlaps

###### B.i. Summarize per sample overlaps

In this dataset some sample are from normal adjacent tissue (NAT) or colorectal cancer tissue (Tumor). We explicitly assign each sample to one of these conditions.

Here we calculate the median overlap scores across samples and estimate specificity by utilizing Shannon entropy.

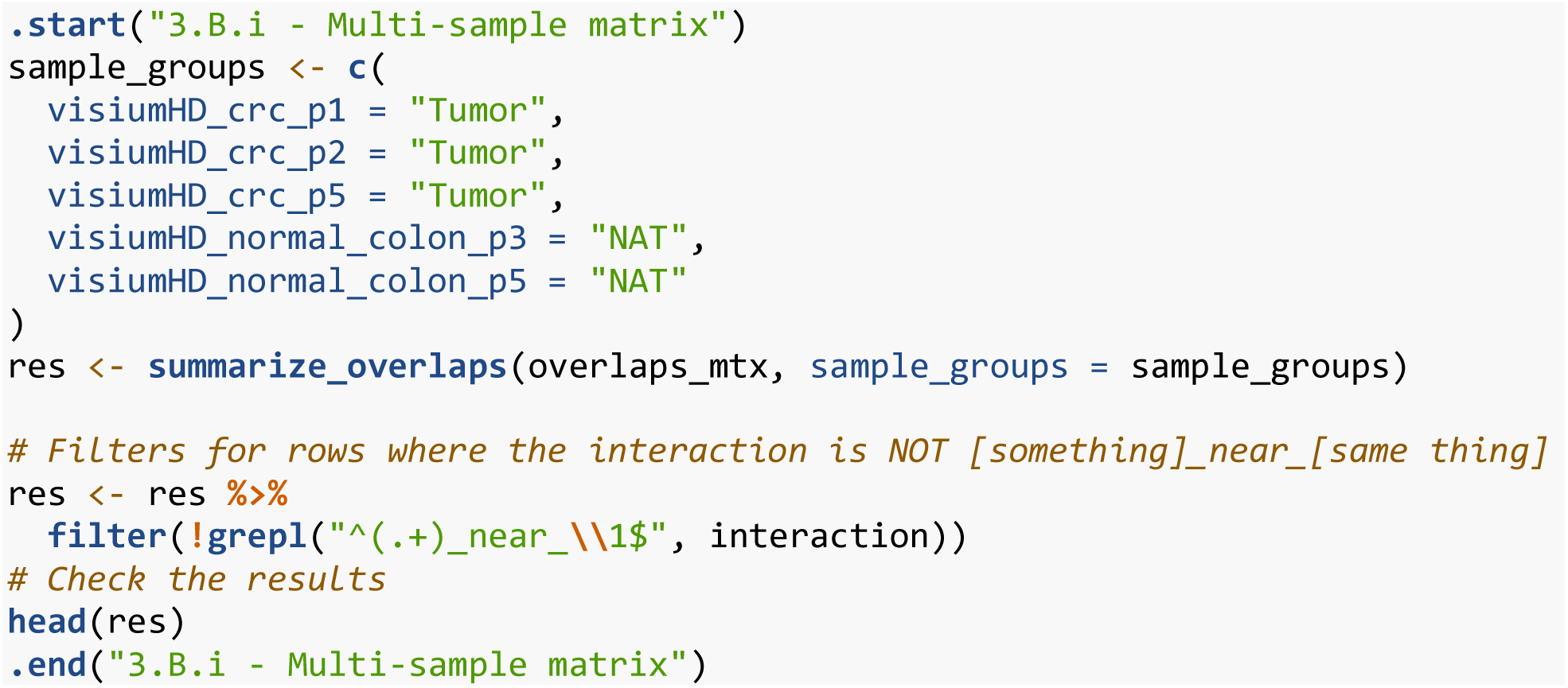

###### B.ii. Extract top interactions

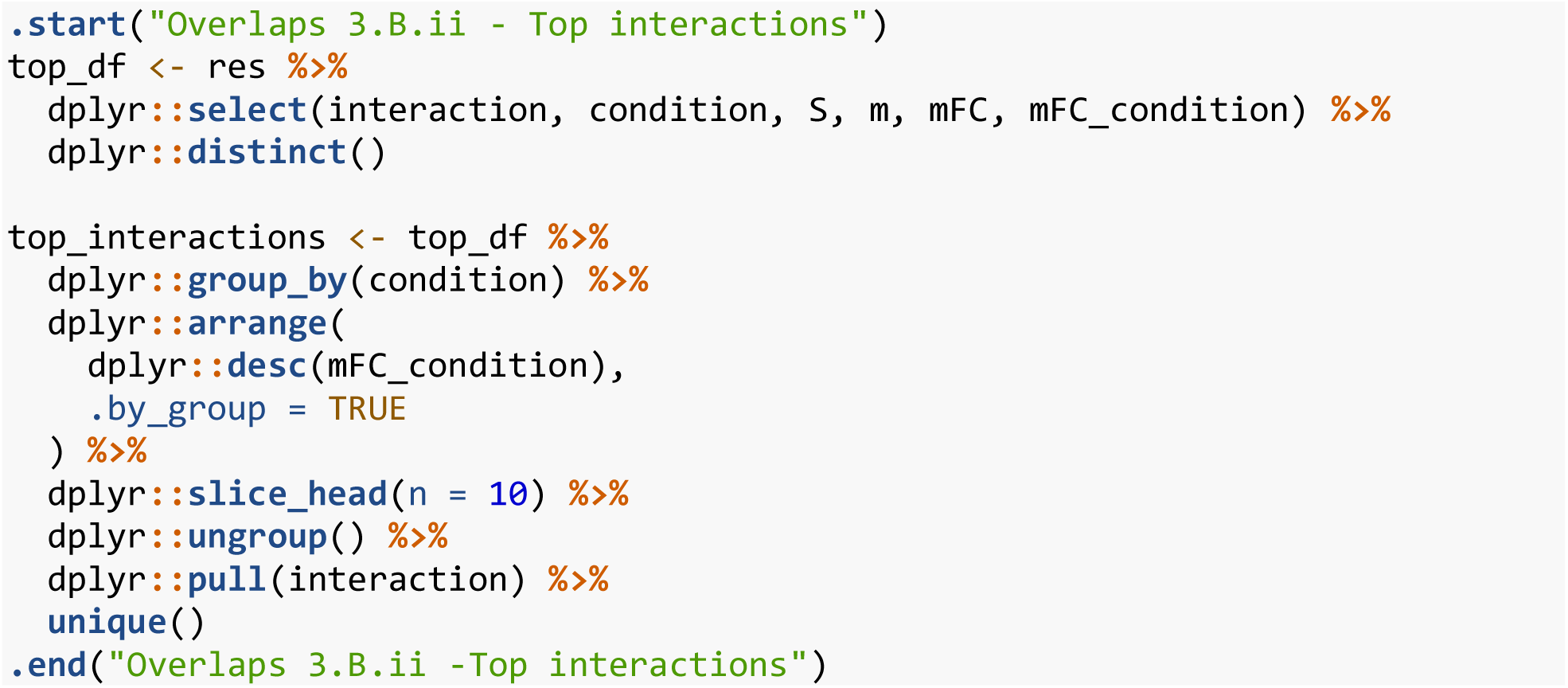

###### B.iii Visualize

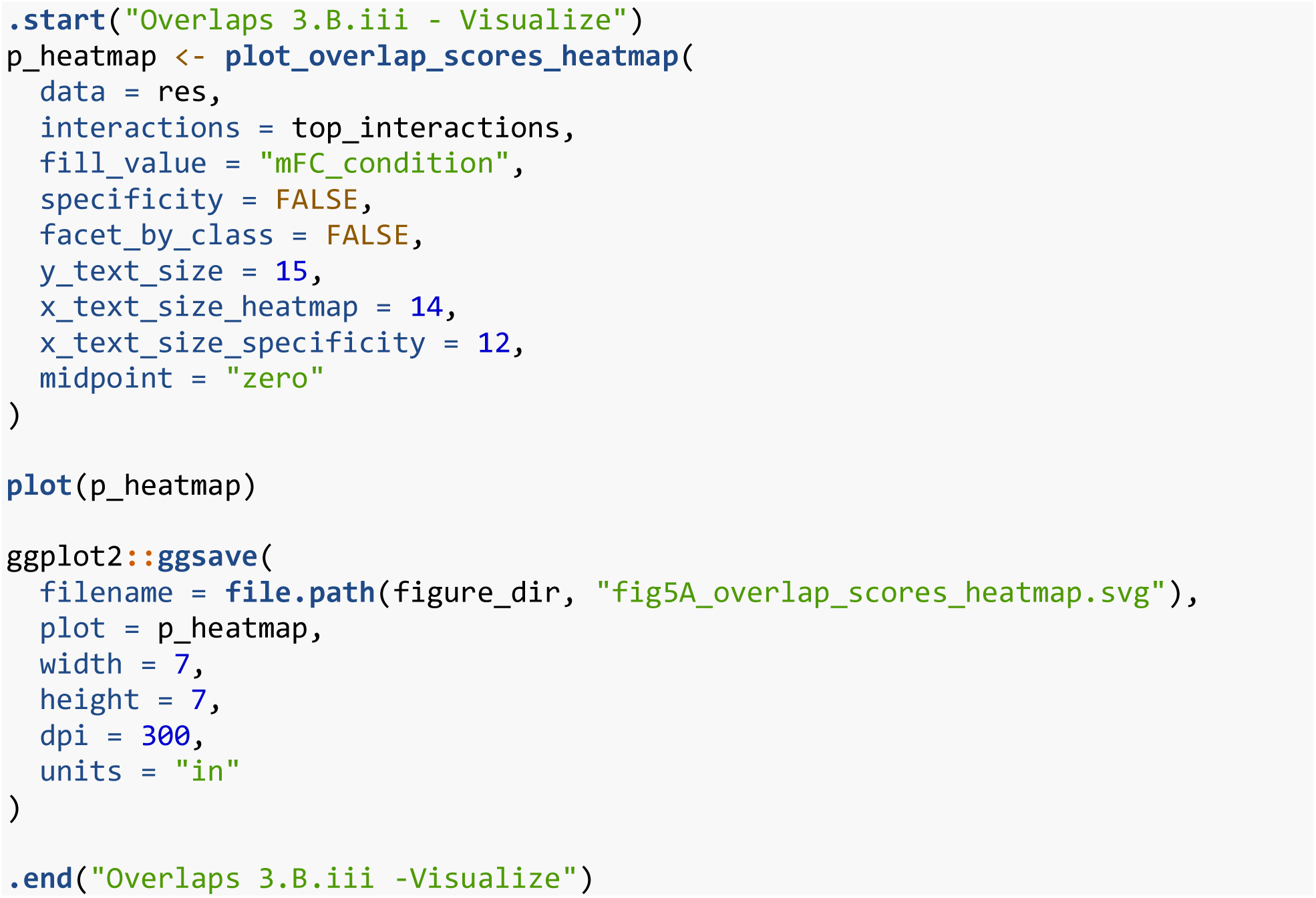

**Interpretation of Figure 5a: condition-associated spatial interactions.** The heatmap highlights directed spatial interactions that differ between Tumor and normal adjacent tissue (NAT). Plasma_near_Strom has the strongest visible Tumor-associated contrast, while Epi_near_Plasma and Epi_near_TNKILC are higher on the NAT side. Plasma_near_Strom refers to plasma pattern hotspots within stromal influence hotspots. Its reciprocal, Strom_near_Plasma, is a separate comparison and has a different contrast in the heatmap.

###### C.i Assess sample variation

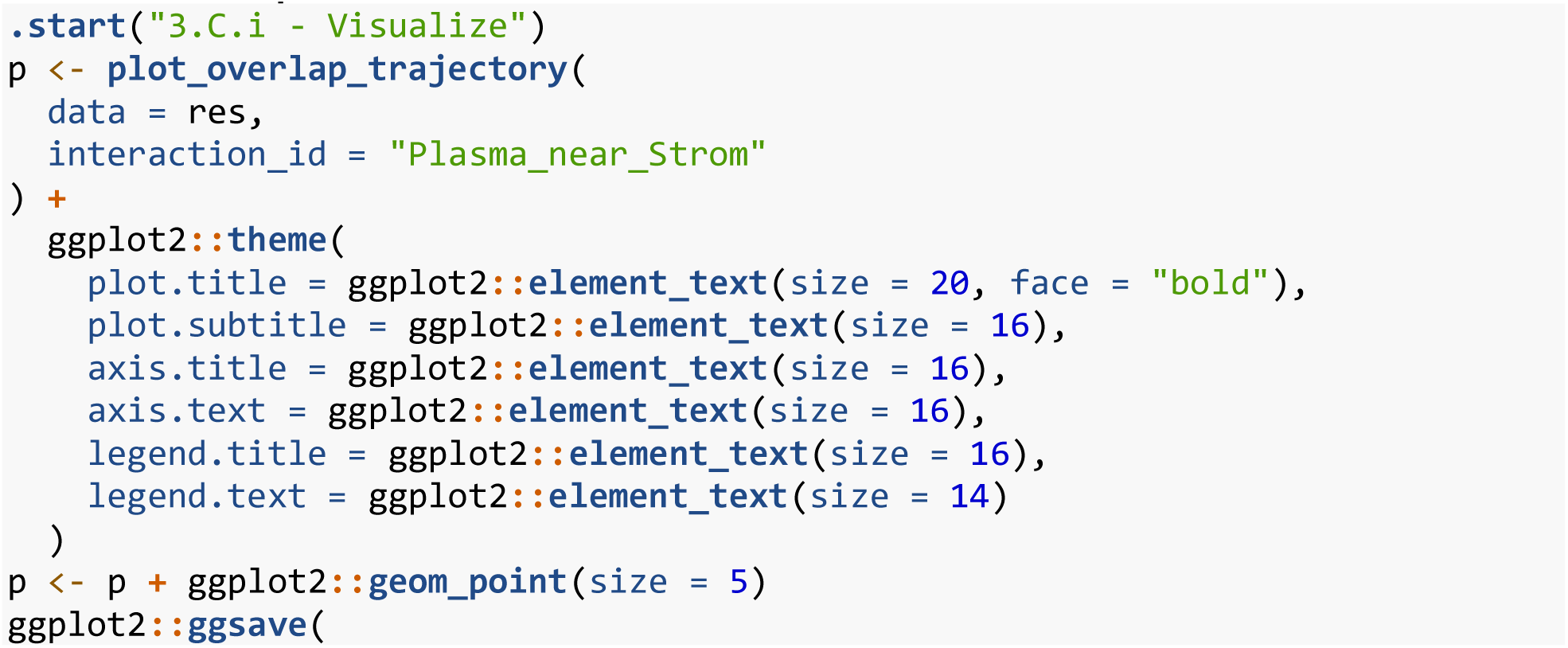
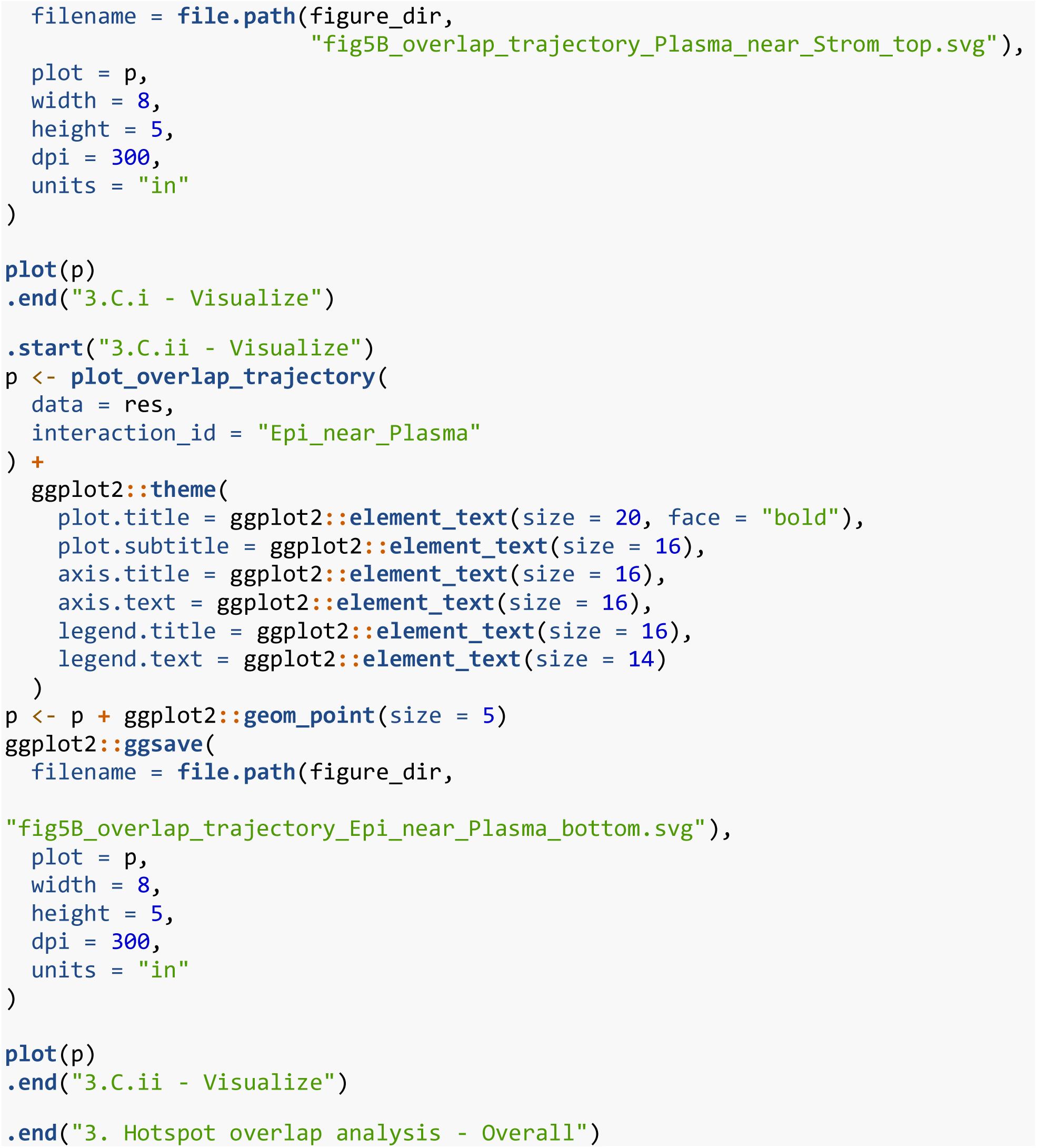

**Interpretation of Figure 5b: sample variation and specificity.** Plasma_near_Strom is higher in all three Tumor sections than in either NAT section, despite variation among Tumor samples. Its specificity score (S = 0.757) is consistent with a stronger concentration of this spatial interaction in one condition. In contrast, Epi_near_Plasma is higher in both NAT sections than in the Tumor sections but has a lower specificity score (S = 0.286), indicating a less condition-restricted distribution. Specificity summarizes concentration across conditions.

#### 4. Ranking Genes Across Conditions

This section ranks *genes* directly: rather than starting from a predefined list of ligand-receptor pairs, we rank any gene by its per-condition directed IMscore across samples, then quantify that gene’s expression specifically within the classified interaction region of each sample – so the resulting plot only shows expression where the two cell types are actually predicted to be interacting, not averaged across the whole tissue. Section 5 then takes a complementary, ligand-receptor-pair-centric view of the same underlying IMscores.

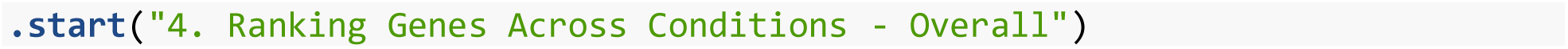

##### A. IMscores from multiple samples

run_imscores_one() dispatches calculate_gene_scores_directed() on each SME via S4 method, stores the result via directed_scores(sme) inside the object, and saves the updated sme_list and a timing summary to disk. After this call directed_scores(sme_list[[s]]) is non-NULL for every sample. This is the shared prerequisite for the rest of this section *and* for the ligand-receptor scoring in Section 5 – generate_sample_lr_scores() there reads directed_scores(sme) from each SME directly, so it does not need to be recomputed.

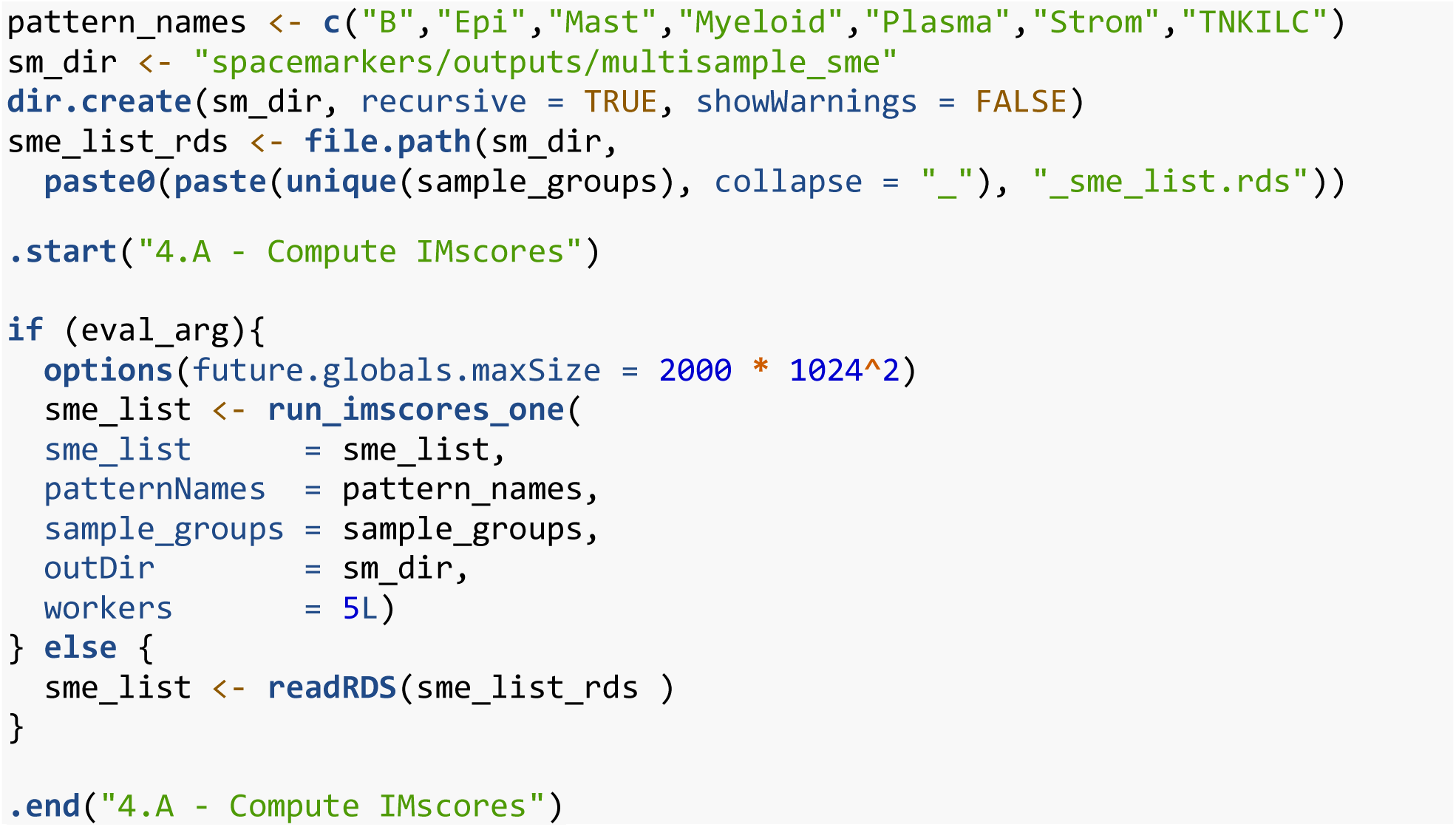

##### B. Multi-sample gene score table

get_multigene_scores() combines directed_scores() from every sample in sme_list into one long-format table (mirroring create_lr_dataframe_multi() in Section 5, but at the gene rather than ligand-receptor level), adding dataset, condition, median_score (median effect size per condition/cell_interaction/gene across samples), and logFC – a one-vs-rest log2 fold change that is positive when a gene’s score is enriched in its own condition relative to the rest.

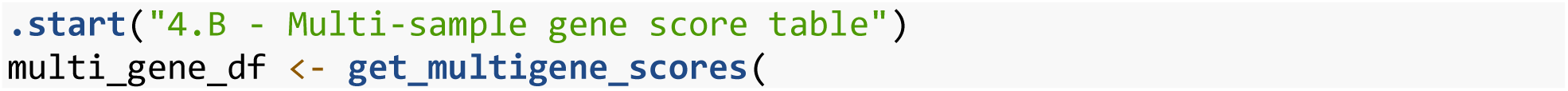
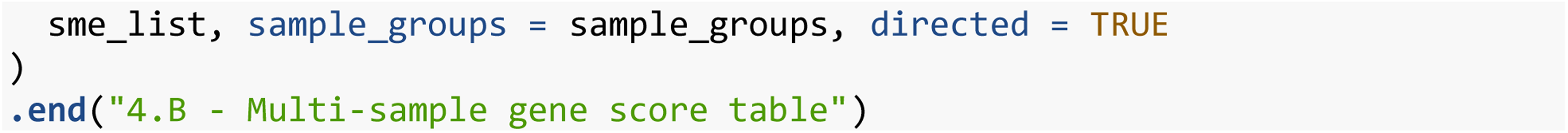

##### C. Rank genes per condition and interaction

get_top_gene_interactions() first drops genes that fail a p.adj significance filter, then keeps only genes enriched in their own condition (logFC > 0), then ranks the survivors by descending median effect size – independently for each condition/cell_interaction combination. Below we pull out the top 5 Tumor-enriched genes for the Plasma_near_Strom interaction and the top 5 NAT-enriched genes for the Epi_near_Plasma interaction.

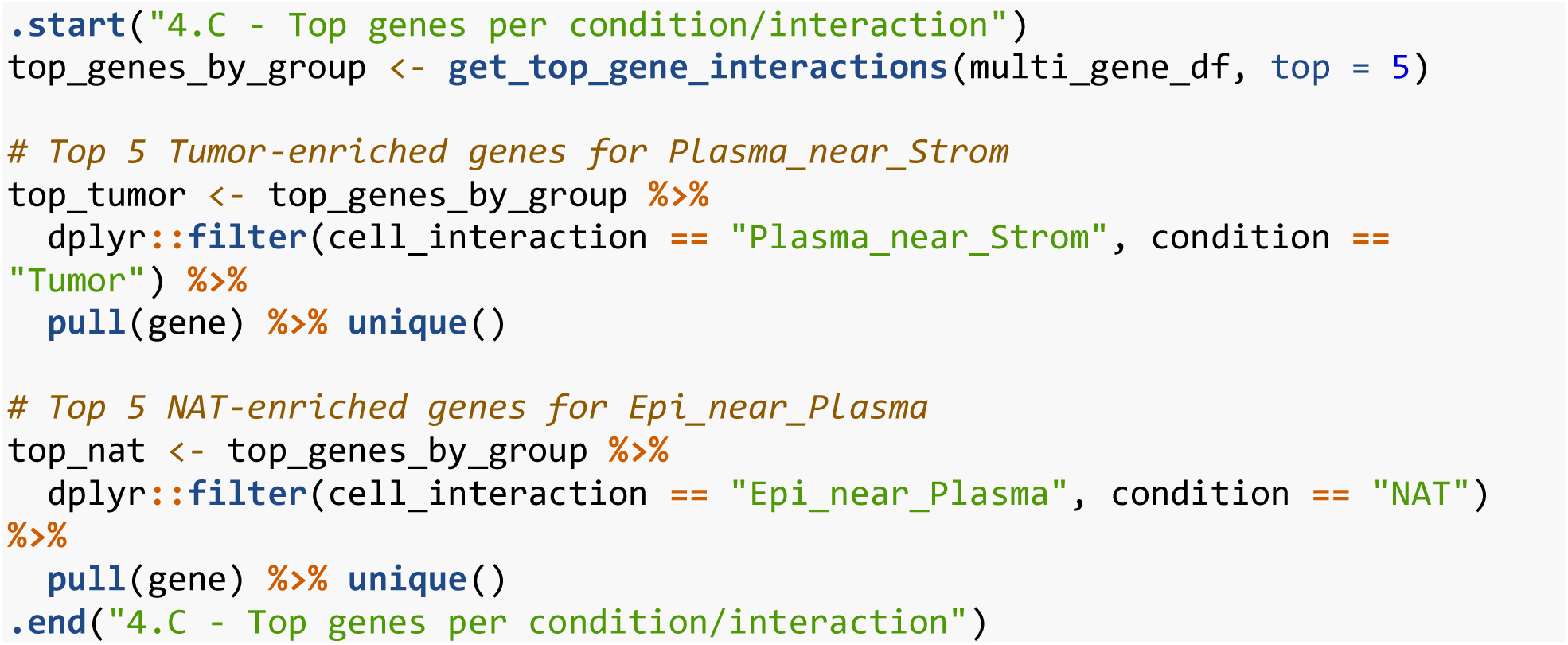

##### D. Quantify expression in the interacting region

get_interaction_expression_multi() classifies every sample’s spots into interaction regions – using both pattern and influence hotspots since directed = TRUE – and computes avg.expr/pct.expr for the requested genes restricted to the “Interacting” region only, joining the result back onto multi_gene_df.

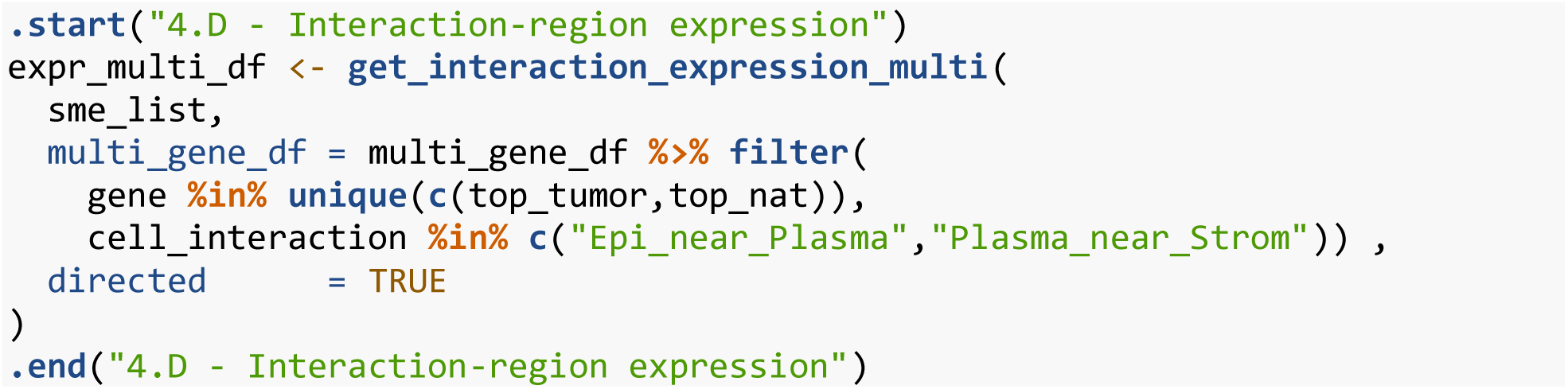

##### E. Visualize

plot_interaction_dotplot_multi() places dataset on the x-axis and gene on the y-axis (rather than interaction region on the x-axis, as in the single-sample dot plots of Procedures 1 and 2), since expression here is already restricted to one cell_interaction’s interacting region per sample. We save the Tumor/Plasma_near_Strom panel as the top half and the NAT/Epi_near_Plasma panel as the bottom half of Figure 4C.

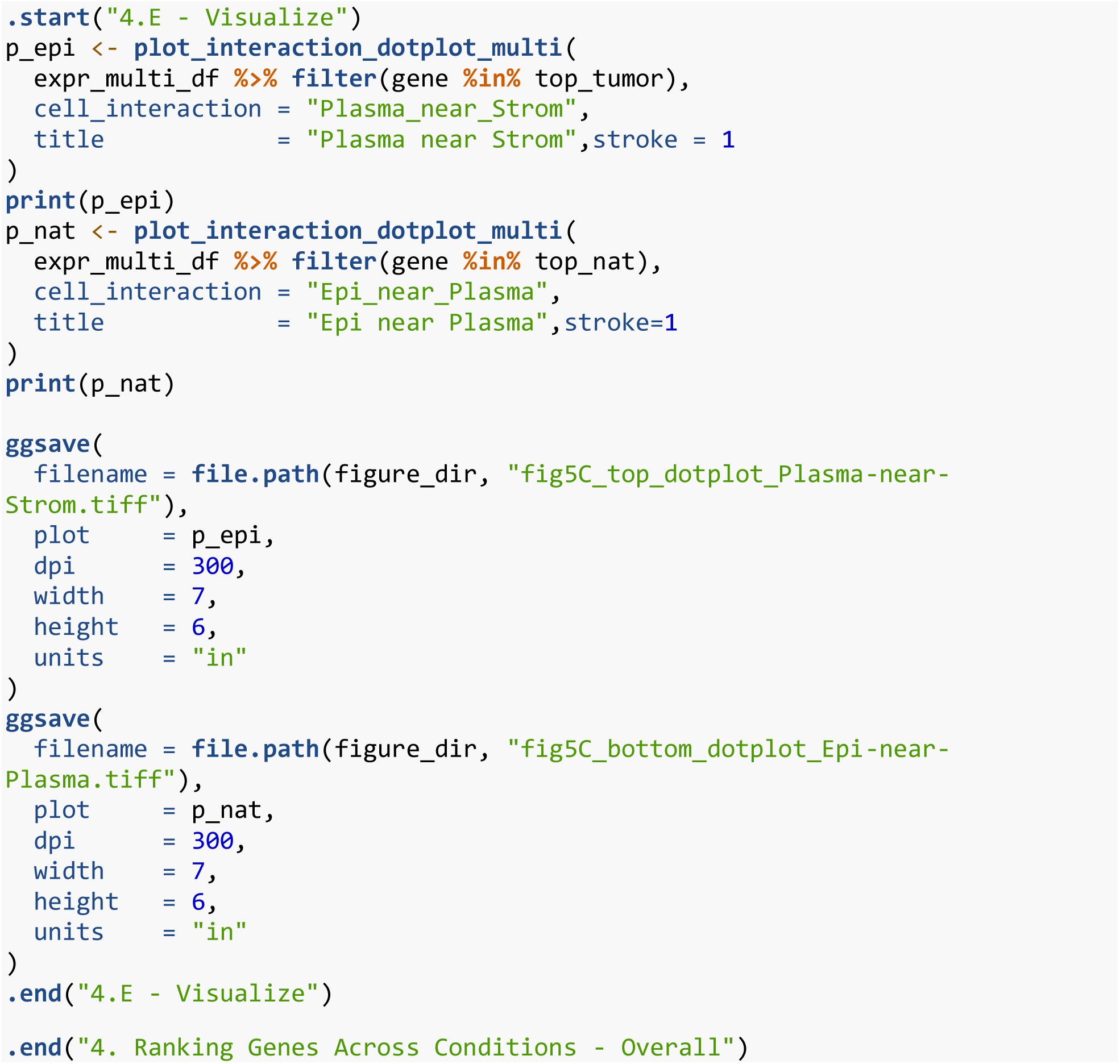

**Interpretation of Figure 5c: genes within the selected interaction regions.** The Tumor-selected Plasma_near_Strom genes include THY1, THBS2, TNC, INHBA and C3. THY1, THBS2 and TNC show more prominent expression in the Tumor interaction regions than in NAT, whereas C3 is expressed across both conditions and is especially prominent in the p5 Tumor section. Thus, selection by condition-associated IMscores does not imply that every selected gene is exclusive to that condition or has the same expression pattern in every sample.

For the NAT-selected Epi_near_Plasma interface, TNFSF13 and GAS6 show more prominent expression in NAT interaction regions, while COL3A1 and CD74 are expressed across both conditions. These panels connect interaction-score rankings to observed expression at the corresponding interfaces. Dot color shows average expression and dot size shows the percentage of expressing bins; the plots do not display IMscores or expression fold changes. A gene can have a condition-associated interaction score even when its absolute expression is substantial in the other condition, because its IMscore also depends on expression in the non-interacting reference regions.

#### 5. Ranking LR Interactions Across Conditions

Section 4 ranked genes directly. Here we take a complementary, ligand-receptor-pair-centric view of the same samples: rather than any gene, we restrict to predefined ligand-receptor pairs and combine each pair’s ligand and receptor scores into a single LR score per sample.

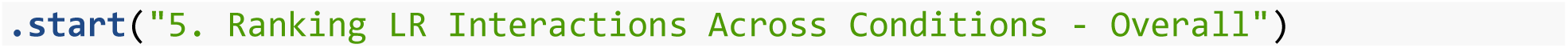

##### A. Calculate LR scores

###### A.i. Per sample calculation

The generate_sample_lr_scores is a wrapper function that runs calculate_gene_set_score (for ligand scores), calculate_gene_set_specificity (for receptor scores) and calculate_lr_scores (for ligand-receptor scores) in generate_sample_lr_scores and accepts a named list of SpaceMarkersExperiment objects.generate_sample_lr_scores() reads directed_scores(sme) from each SME directly — computed already in Section 4.A, so no separate IMscores list or recomputation is needed here. Results are stored back into each SME and the updated sme_list is returned.

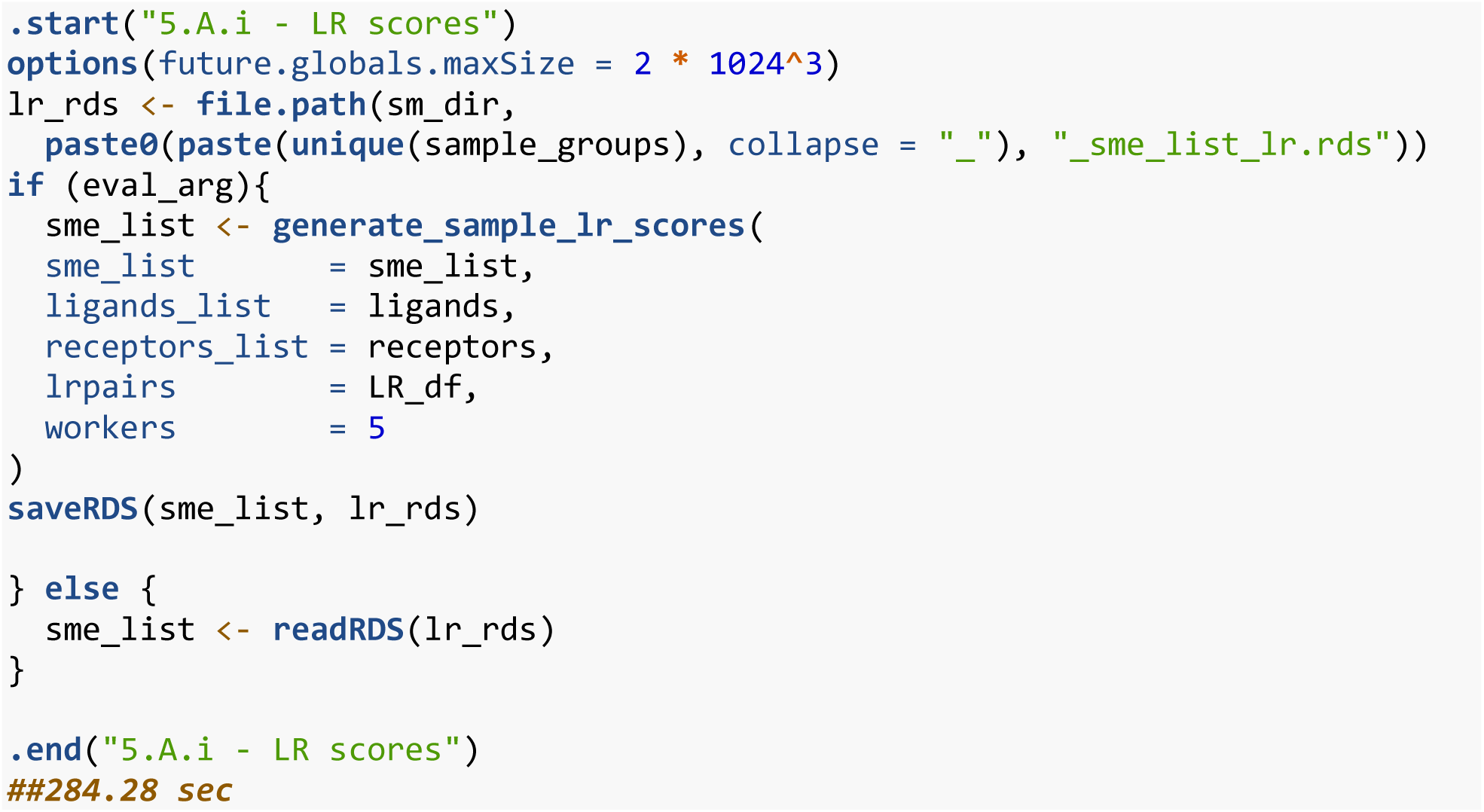

**PAUSE POINT** Given that each sample is ∼100k spots and ∼18k genes and there are 5 of them, it’s advised to save the outputs of 1.A, 4.A and 5.A.i then load them again as needed. Do this by going back to the top of the procedure and setting eval_arg = FALSE and re-running the notebook

###### A.ii. Create multi-sample LR dataframe

The lr_scores list can be summarized into a single dataframe with both sample and condition level data if sample_groups is supplied. The columns include source_cell_type, ligand, receptor, target_cell_type, source_to_target, interaction (ligand_receptor intereaction), ligand_score, receptor_score, score (L-R score), source_to_target, dataset and condition

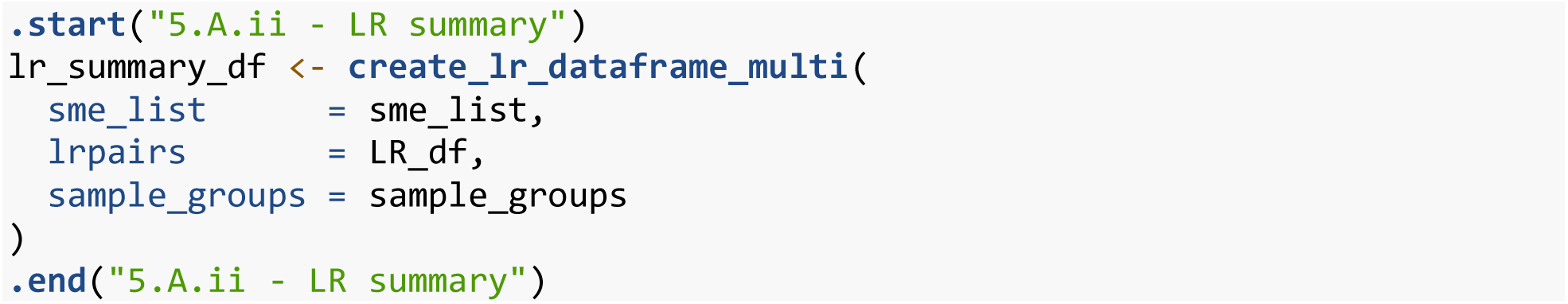

##### B. Get the top ligands and receptors

###### B.i. Condition relevant interactions

Subset to the top source_to_target per condition based on the bar plot in Fig.4. B. From this the top cell-cell interactions per condition can be extracted based on the median LR score

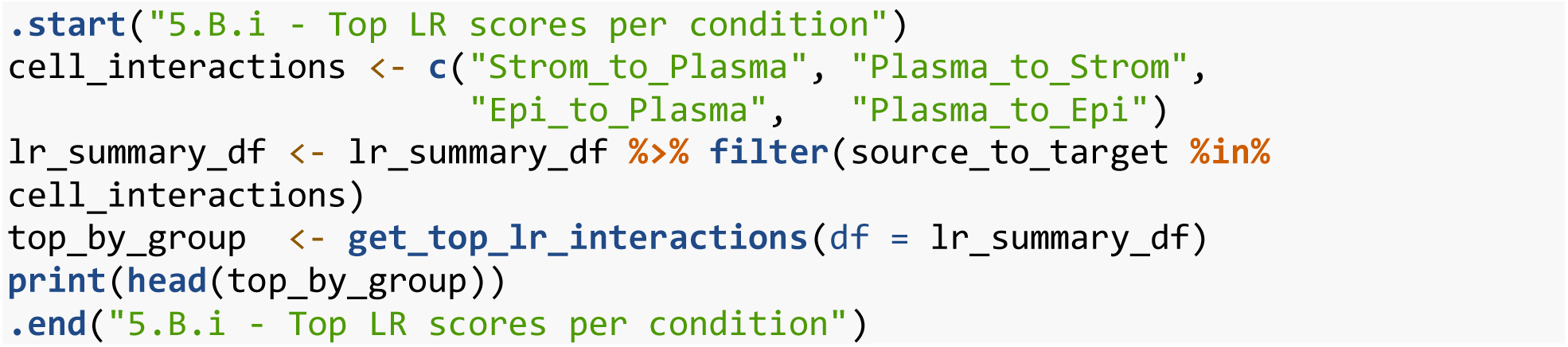

###### B.ii. Select group to analyze

Extract the top ligand-receptor pairs for these cell-cell interactions

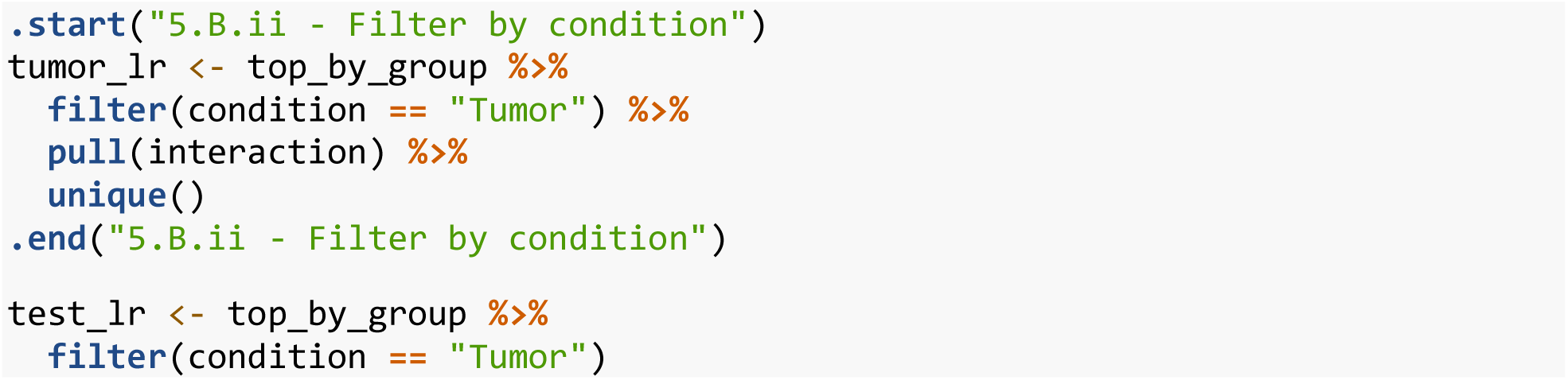

###### B.iii. Visualize

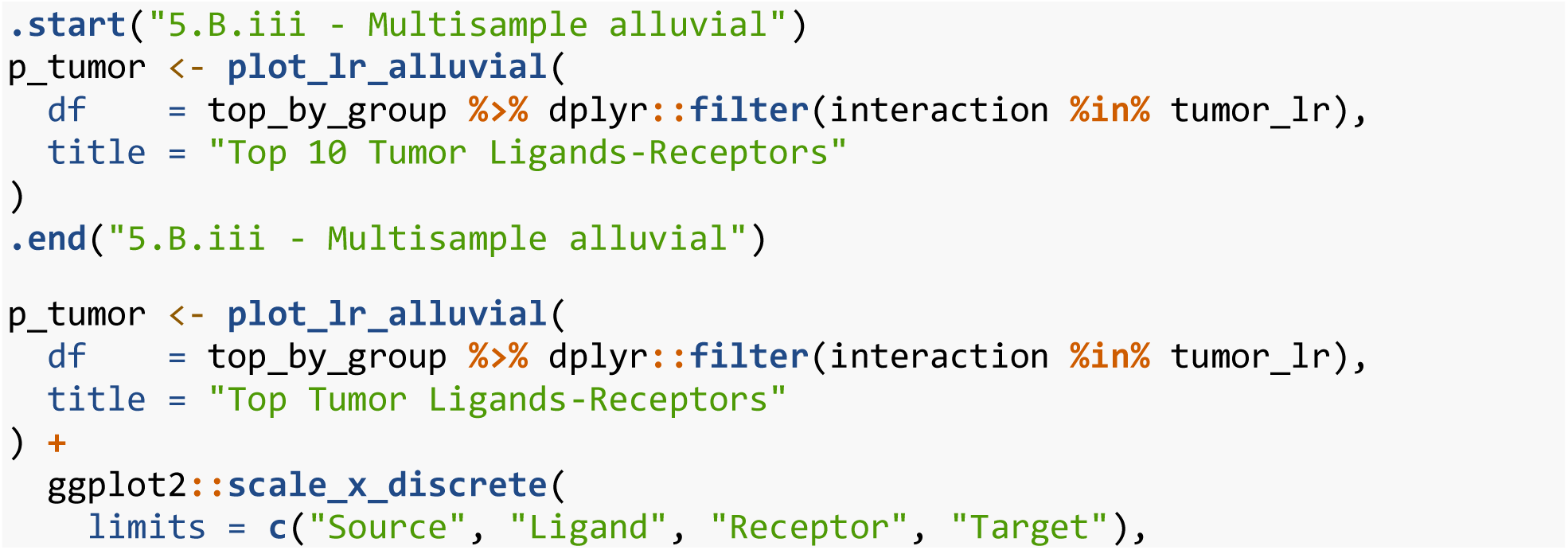

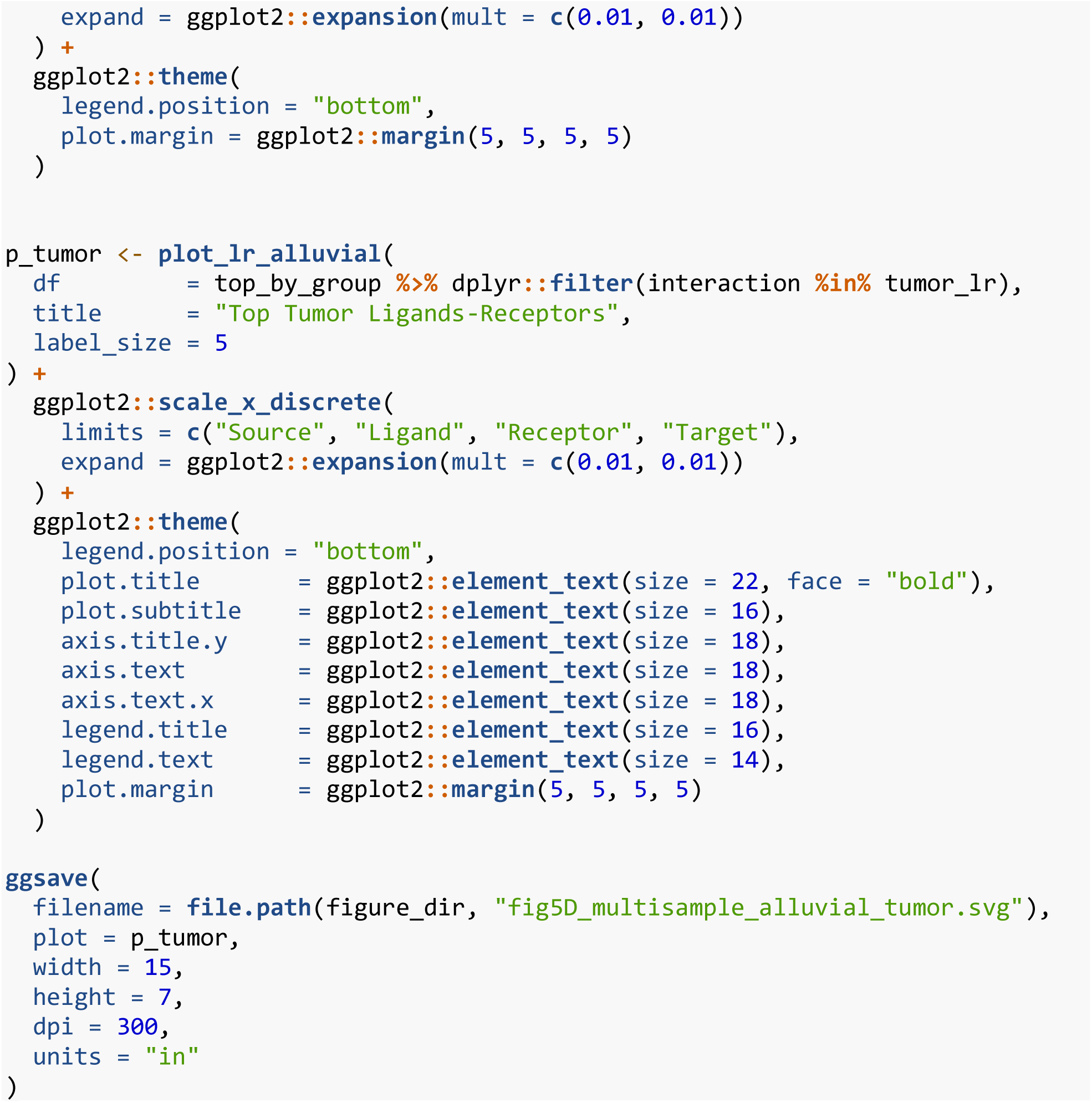

**Interpretation of Figure 5d: candidate ligand-receptor programs.** The alluvial plot organizes candidate links by source pattern, ligand, receptor and target pattern. Prominent displayed candidates include collagens (COL1A1, COL1A2 and COL6A3) and FN1 with integrin receptor complexes, together with candidates involving LGALS9, NECTIN3 and WNT5A. The displayed flow is predominantly from the Plasma source pattern, with Strom among its prominent targets, suggesting a matrix/adhesion-associated component of the candidate communication program.

##### C. Examine LR score variation across samples

Within any given condition, there is going to be sample variation for cell-cell interactions. The variation can be visualized at gene level by plotting the ligand and receptor scores for ligand-receptor pair and overlaying condition information

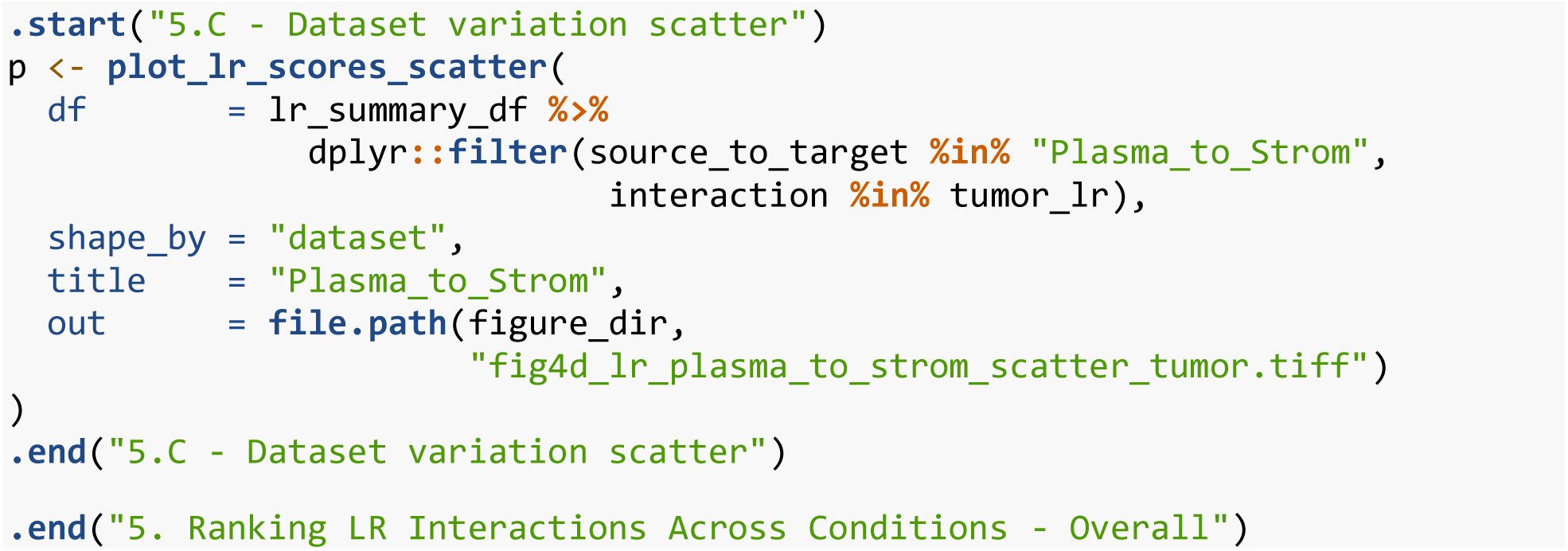

**Overall interpretation of Figure 5.** Figure 5 connects three complementary levels of evidence: condition-associated spatial proximity, interface-associated gene scores and expression, and candidate ligand-receptor links. The strongest displayed spatial separation is Plasma_near_Strom in Tumor, accompanied by matrix-associated expression and LR candidates, while Epi_near_Plasma favors NAT with lower specificity. Together these results prioritize condition-associated interfaces for further study.

This completes the multi-sample analysis, and the six-part SpaceMarkers protocol series. See **Procedure 4** for how this same multi-sample pipeline can instead be run through Nextflow rather than interactively in R.

### Timing Summary

Overall and per-subsection timings recorded during this run.

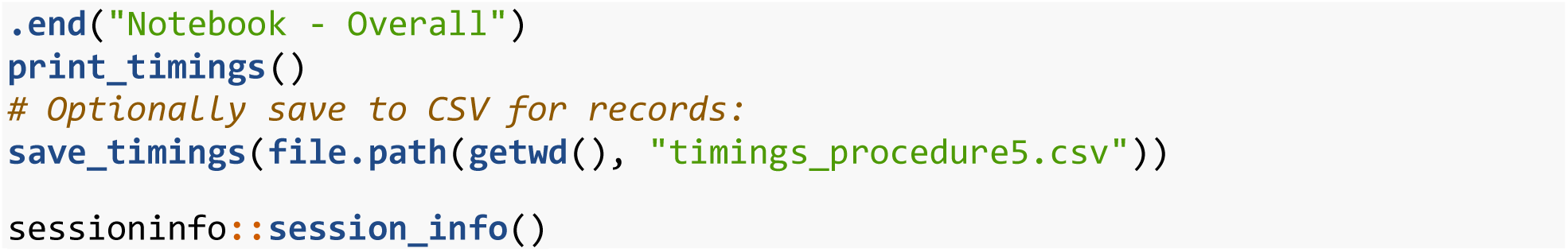

## TROUBLESHOOTING

See Table 1

**Table 1.**
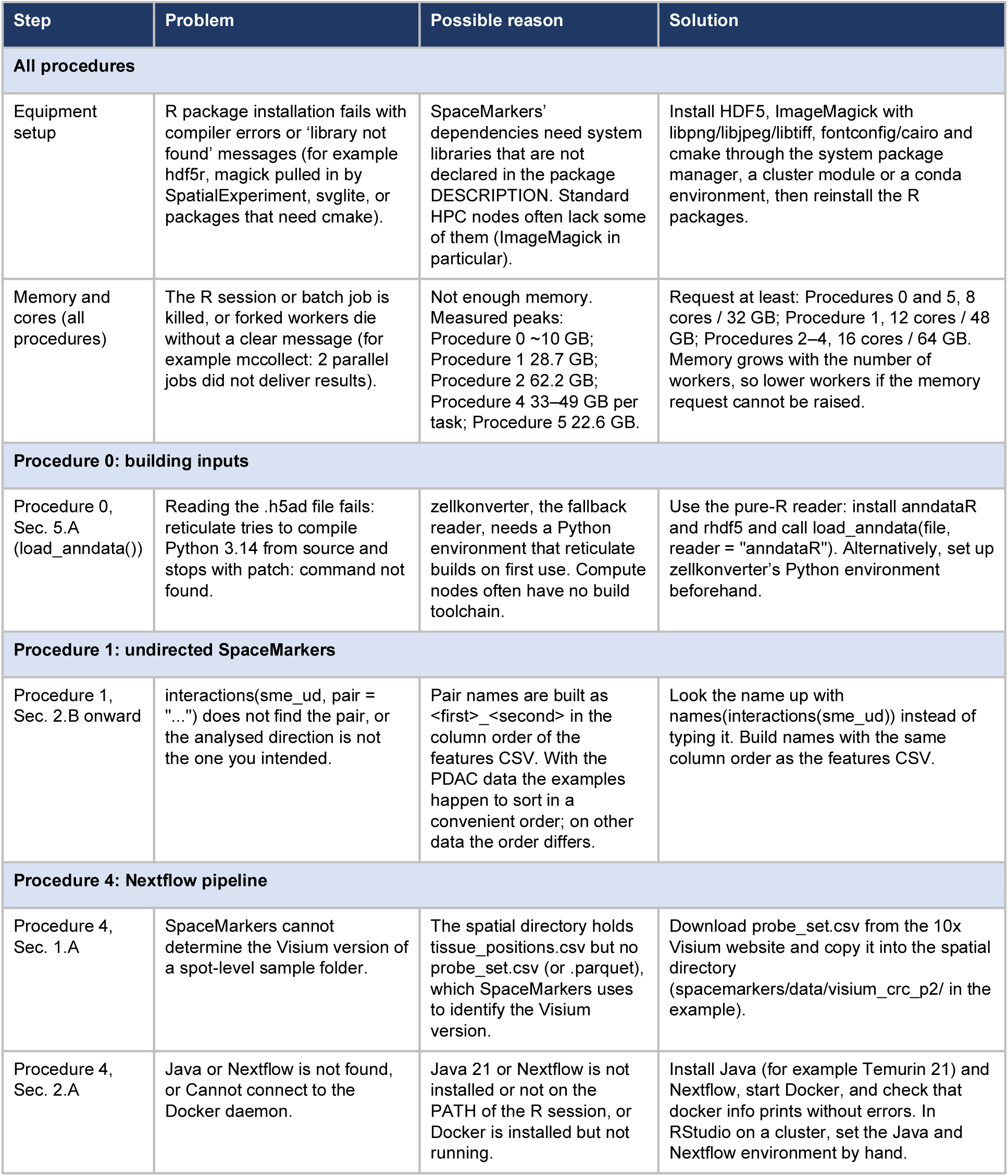
Potential issues/errors that may arise and potential solutions.

| **Step** | **Problem** | **Possible reason** | **Solution** |
|---|---|---|---|
| **All procedures** |  |  |  |
| Equipment setup | R package installation fails with compiler errors or ‘library not found’ messages (for example hdf5r, magick pulled in by SpatialExperiment, svglite, or packages that need cmake). | SpaceMarkers’ dependencies need system libraries that are not declared in the package DESCRIPTION. Standard HPC nodes often lack some of them (ImageMagick in particular). | Install HDF5, ImageMagick with libpng/libjpeg/libtiff, fontconfig/cairo and cmake through the system package manager, a cluster module or a conda environment, then reinstall the R packages. |
| Memory and cores (all procedures) | The R session or batch job is killed, or forked workers die without a clear message (for example mccollect: 2 parallel jobs did not deliver results). | Not enough memory. Measured peaks: Procedure 0 ~10 GB; Procedure 1 28.7 GB; Procedure 2 62.2 GB; Procedure 4 33–49 GB per task; Procedure 5 22.6 GB. | Request at least: Procedures 0 and 5, 8 cores / 32 GB; Procedure 1, 12 cores / 48 GB; Procedures 2–4, 16 cores / 64 GB. Memory grows with the number of workers, so lower workers if the memory request cannot be raised. |
| **Procedure 0: building inputs** |  |  |  |
| Procedure 0, Sec. 5.A (load_anndata()) | Reading the .h5ad file fails: reticulate tries to compile Python 3.14 from source and stops with patch: command not found. | zellkonverter, the fallback reader, needs a Python environment that reticulate builds on first use. Compute nodes often have no build toolchain. | Use the pure-R reader: install anndataR and rhdf5 and call load_anndata(file, reader = "anndataR"). Alternatively, set up zellkonverter’s Python environment beforehand. |
| **Procedure 1: undirected SpaceMarkers** |  |  |  |
| Procedure 1, Sec. 2.B onward | interactions(sme_ud, pair = "...") does not find the pair, or the analysed direction is not the one you intended. | Pair names are built as <first>_<second> in the column order of the features CSV. With the PDAC data the examples happen to sort in a convenient order; on other data the order differs. | Look the name up with names(interactions(sme_ud)) instead of typing it. Build names with the same column order as the features CSV. |
| **Procedure 4: Nextflow pipeline** |  |  |  |
| Procedure 4, Sec. 1.A | SpaceMarkers cannot determine the Visium version of a spot-level sample folder. | The spatial directory holds tissue_positions.csv but no probe_set.csv (or .parquet), which SpaceMarkers uses to identify the Visium version. | Download probe_set.csv from the 10x Visium website and copy it into the spatial directory (spacemarkers/data/visium_crc_p2/ in the example). |
| Procedure 4, Sec. 2.A | Java or Nextflow is not found, or Cannot connect to the Docker daemon. | Java 21 or Nextflow is not installed or not on the PATH of the R session, or Docker is installed but not running. | Install Java (for example Temurin 21) and Nextflow, start Docker, and check that docker info prints without errors. In RStudio on a cluster, set the Java and Nextflow environment by hand. |

## TIMING

### Procedure 1 - Undirected single-sample Visium analysis: approximately 12.7 min using the modular piped workflow with five cores

Timings include the CRC input-construction example and the PDAC Visium analysis. The total above counts the following nonredundant components: Step 1 SME construction and filtering (approximately 6.1 s), the modular piped workflow in Step 2.A.ii (approximately 12.4 min on 5 cores), Steps 2.B-E result inspection and visualization after excluding repeated hotspot detection (approximately 1.2 s), Step 3 interaction-gene ranking (approximately 5.3 s), and Step 4 GSEA and plotting (approximately 3.3 s).

The alternative one-call SpaceMarkers(sme, directed = FALSE) workflow in Step 2.A.i required approximately 29.4 min. The modular workflow is faster because its pairwise interacting-gene calculation explicitly uses five workers, whereas the one-call wrapper uses its default one worker configuration. The approximately 1.9-min hotspot call in Step 2.C.i is also excluded because it repeats hotspot detection already performed in Step 2.A. ii.

### Procedure 2 - Directed single-sample binned VisiumHD analysis: approximately 7.2 min for one nonredundant end-to-end analysis

Timings were recorded for a VisiumHD PDAC sample treated with neoadjuvant chemotherapy analyzed at 16-micron bin resolution and restricted to LR genes. The canonical total includes Step 1 for SME construction and filtering (approximately 5.4 s), Steps 2. A-C setup (less than 0.3 s), one modular piped execution in Step 2.D.ii (approximately 6.9 min), Step 8 LR summarization and Circos visualization (approximately 6.9 s), and Step 9 directed GSEA (approximately 1.6 s). The alternative one-call execution in Step 2.D.i also required approximately 6.9 min and is excluded.

Steps 3-7 are an explanatory stepwise repetition of calculations already performed in Step 2.D and are therefore excluded from the canonical total. Their component timings were approximately 32.0 s for influence, hotspots, and overlap; 4.4 min for directed gene scoring; 42.3 s for ligand scoring; 58.6 s for receptor scoring; and 23.4 s for combined LR scoring.

### Procedure 3 - Directed segmented single-cell VisiumHD analysis: approximately 1.5 min of timed computation

Step 1 loading the segmented object: approximately 16.0 s; Step 2 expression extraction, pattern-hotspot definition, and SME assembly: approximately 4.1 s; Step 3 Gaussian-kernel influence smoothing, influence-map attachment, and influence-hotspot thresholding: approximately 5.8 s; Step 4 directed overlap: approximately 2.4 s; Steps 5-8 gene, ligand, receptor, and LR scoring: approximately 58.3 s; Step 9 LR ranking and Circos visualization: approximately 3.2 s; and Step 10 directed GSEA: approximately 0.9 s. The complete-notebook measurement was approximately 1.7 min.

### Procedure 4 - Nextflow execution: approximately 7.3 min for the single-sample workflow or 1 hr and 5 min for the multi-sample workflow

Steps 1-2 single-sample setup of undirected SpaceMarkers on a standard Visium sample and execution with main.nf required approximately 7.3 min with 5 workers, of which sample-sheet construction required and checking dependencies took 1.41 s. Steps 3-5 multi-sample setup, and output listing required approximately 1 hr and 4 mins on 3 workers for 5 samples of VisiumHD. The entire containerized workflow took approximately 1 hr and 12 mins. Nextflow wall-clock times depend on available compute resources, container start-up and caching, and filesystem performance.

### Procedure 5 - Directed multi-sample CRC/NAT analysis: approximately 24 min for the complete workflow

Timings were recorded using three CRC tumor samples and two NAT samples, each analyzed at 16-micron bin resolution and restricted to LR genes. Step 1 input construction and filtering: approximately 3.6 min; Step 2 per-sample hotspot detection: approximately 53.1 s; Step 3 overlap aggregation and visualization: approximately 1.6 s; Step 4 cross-sample gene scoring and ranking: approximately 15.2 min; and Step 5 multi-sample LR scoring, ranking, and visualization: approximately 4.3 min. Steps 4 and 5 are the dominant costs. Saving intermediate SME lists after each of these at the PAUSE POINTS after Steps 1.A, 4.A, and 5.A.i avoids unnecessary re-computation.

## ANTICIPATED RESULTS

SpaceMarkers produces outputs at the spatial-location and molecular levels. Procedures 1-5 store spatial patterns, influence maps, hotspots, overlap scores, gene statistics, and LR scores within SME objects In Procedure 1, find_all_hotspots() identifies locations enriched for each spatial pattern, and calculate_overlap_undirected() quantifies pairwise colocalization. The resulting overlap heatmap should show a range of weak and strong spatial associations across cell-type pairs (Fig. 3a). For the selected PDAC-cycling myeloid pair, plot_spatial(source = “interaction”) separates PDAC-only, cycling-myeloid-only, and shared interaction regions on the tissue (Fig. 3b). Undirected IMscores then prioritize genes that are consistently more highly expressed in the shared region than in both exclusive regions. The cross-interaction heatmap and pair-specific dot plot display the leading boundary-associated genes (Fig. 3c-d), and GSEA of the IMscore-ranked genes identifies pathways enriched or depleted at PDAC interactions with fibroblast, myeloid, and cycling myeloid patterns (Fig. 3e).

Procedure 2 adds directionality to the binned VisiumHD analysis. calculate_overlap_directed() returns an asymmetric relative-abundance matrix in which each ordered cell-type pair represents a target-pattern hotspot inside a source-pattern influence region (Fig. 4a). Reciprocal spatial plots should distinguish PDAC near cycling myeloid from cycling myeloid near PDAC (Fig. 4b). Directed gene scores quantify interface-associated expression changes with effect sizes and significance estimates, while ligand, receptor, and combined LR scores rank candidate signaling mechanisms. Circos plots summarize outgoing signals from PDAC to immune and stromal targets, and the reciprocal signals converging on PDAC (Fig. 4c-d). Directed GSEA identifies pathways enriched when PDAC is the target of myeloid, cycling myeloid, or fibroblast influence (Fig. 4e-g).

Procedure 3 should recover the same classes of directed outputs from segmented cells while localizing them at single-cell resolution. The expected sequence is a cell-type annotation map (Supplementary Fig. 1a), an asymmetric relative-abundance matrix (Supplementary Fig. 1b), a map of smoothed PDAC influence and associated influence hotspots (Supplementary Fig. 1c-d), reciprocal PDAC-near-myCAF and myCAF-near-PDAC interaction regions (Supplementary Fig. 1e-f), and LR interaction plots for both directions (Supplementary Fig. 1 g-h). These results demonstrate that the directed framework can operate on either binned cell-type fractions or discrete cell labels.

In Procedure 5, the per-sample directed overlaps should yield condition-level patterns that are shared, CRC-enriched, NAT-enriched, or variable across donors. The heatmap displays condition-centered log2 changes in median relative abundance (Fig. 5a), while sample-condition analyses for high-specificity interactions show whether enrichment is reproducible within a condition (Fig. 5b). Cross-sample gene ranking highlights condition-associated expression within selected interaction regions (Fig. 5c), and the alluvial plot connects the leading tumor-associated source cells, ligands, receptors, and target cells (Fig. 5d). Procedure 4 should produce the corresponding SpaceMarkers objects and score files for the single- and multi-sample inputs; listing the output directories verifies completion before these files are returned to the visualization and interpretation workflows in Procedures 1-3 and 5.

## Author contributions

OS developed and implemented the software, designed the analysis, performed the analyses, generated the figures, and wrote the manuscript. DL implemented the Nextflow pipeline, contributed to software development and testing, and wrote the manuscript. EJF and AD conceived and supervised the study, contributed to software development and figure generation, and wrote and revised the manuscript. LTK, MW, and LDW contributed the pancreatic cancer samples and generated the Visium SD and HD data. AF contributed to development of the statistical procedure. MO critically reviewed and edited the manuscript. All authors reviewed, edited, and approved the final manuscript.

## Data Availability

The colorectal cancer Visium and VisiumHD data used in these examples are publicly available on the website https://www.10xgenomics.com/platforms/visium/product-family/dataset-human-crc. The remaining data will be made publicly available upon manuscript publication.

## Code Availability

All the code for these procedures can be found on github: https://github.com/DeshpandeLab/SpaceMarkers_Protocol/

## Acknowledgements

This work was supported by Break Through Cancer. AD, EJF, LTK, and LDW received additional support from the Lustgarten Foundation. OS was supported by the Vivien Thomas Scholars Initiative at Johns Hopkins University. Denis Wirtz was supported by the National Cancer Institute (NCI) of the National Institutes of Health (NIH) under award number U54CA268083. AF was supported by the Sidney Kimmel Comprehensive Cancer Center at Johns Hopkins Cancer Center Support Grant (P30 CA006973) from the NCI/NIH. This work was carried out at the Advanced Research Computing at Hopkins (ARCH) core facility (rockfish.jhu.edu), which is supported by the National Science Foundation (NSF) grant number OAC1920103. The content is solely the responsibility of the authors and does not necessarily represent the official views of the National Institutes of Health.

## Supplemental Information

Document S1. Supplementary Figures 1-2

**Supp.1: Directed SpaceMarkers with single-cell resolved segmented cells. a,** Cell type annotation from Louvain clustering and differential gene expression**. b,** Relative abundance for all pairwise interactions **c**, PDAC cell type influence derived from gaussian kernel smoothing in FunCN **d,** PDAC influence hotspots**. e,** PDAC near CAF spatial colocalization **f,** CAF near PDAC spatial colocalization**. g,** Ligand-receptor interactions for PDAC near CAF**. h,** Ligand-receptor interactions for CAF near PDAC.

**Supp. 2: Overlap scores distinguish different extents of colocalization between cell types.** Fibroblasts hotspot **a,** low. **b,** medium and **c,** high colocalization between B-cells, pericytes and acinar cells respectively indicated by the Szymkiewicz-Simpson metric.

