## Supplementary figures and images for "SpaceMarkers 2: Tissue based cell-cell communication inference from spatial transcriptomic data"

### Document S1

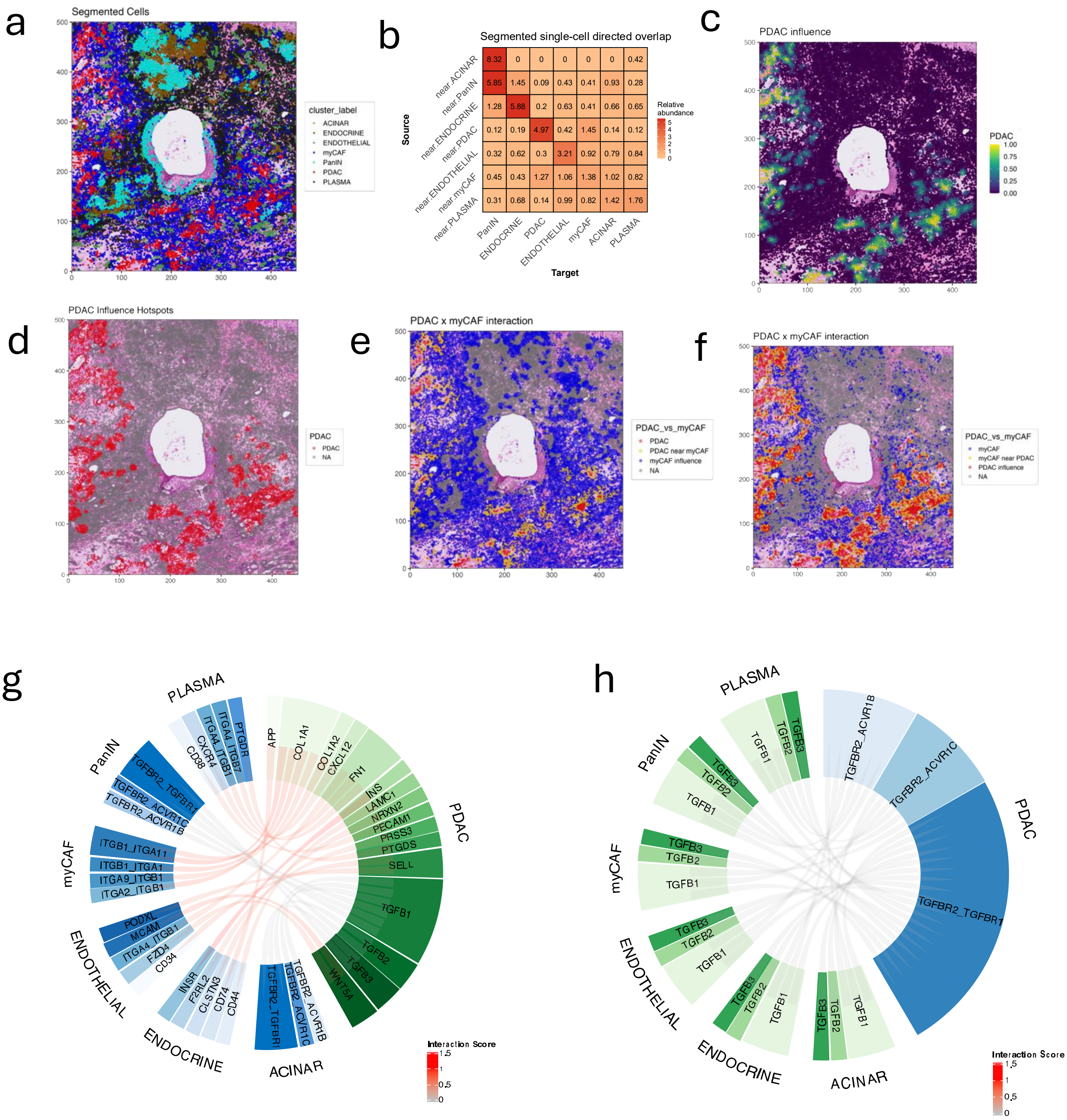


**Supp. 1**

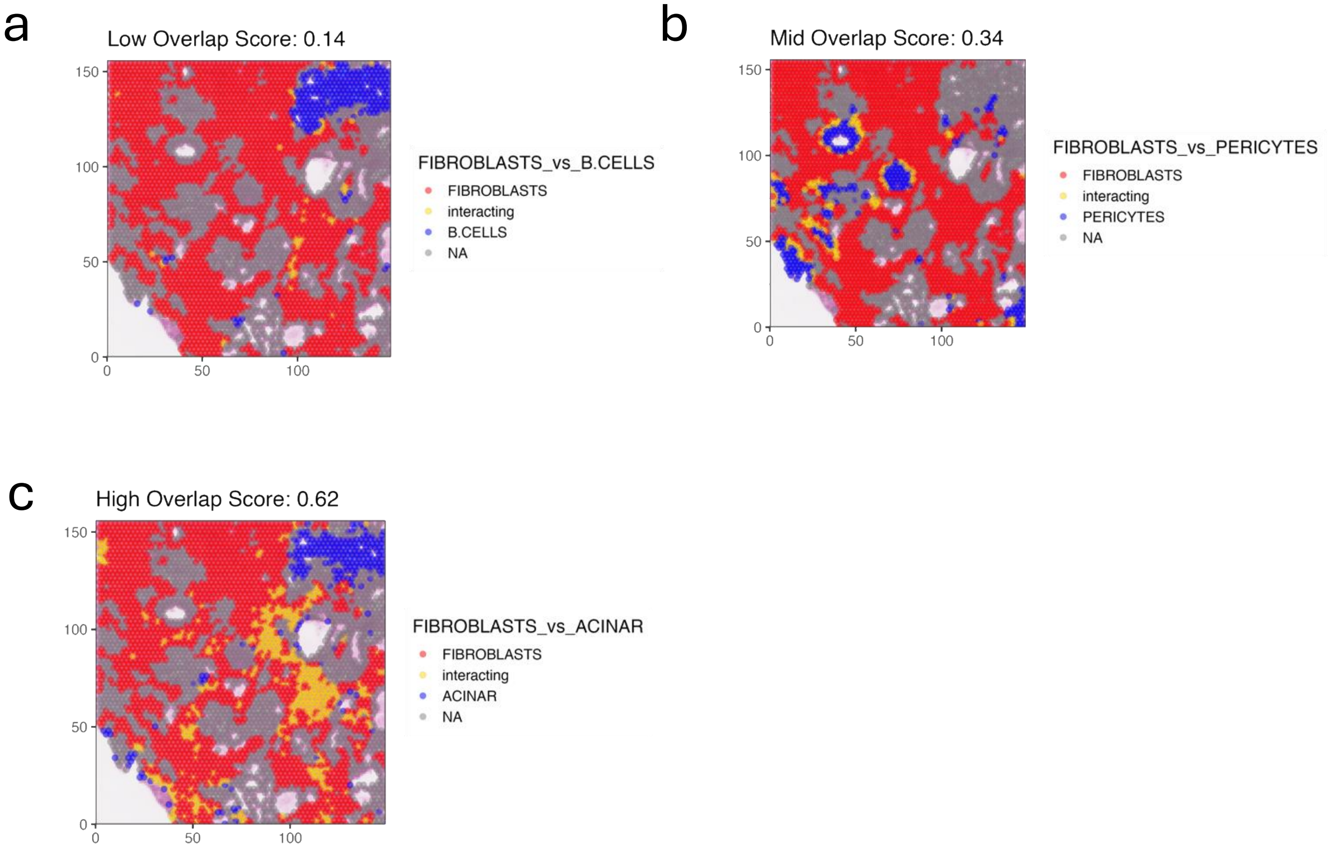

a
Low Overlap Score: 0.14
150
100
50
0
0
50
100
FIBROBLASTS_vs_B.CELLS
FIBROBLASTS
interacting
B.CELLS
NA
b
Mid Overlap Score: 0.34
150
100
50
0
0
50
100
FIBROBLASTS_vs_PERICYTES
FIBROBLASTS
interacting
PERICYTES
NA
c
High Overlap Score: 0.62
150
100
50
0
0
50
100
FIBROBLASTS_vs_ACINAR
FIBROBLASTS
interacting
ACINAR
NA


**Supp. 2**
